# empiROAR: a next-generation toolkit for biobank-scale genetic studies

**DOI:** 10.64898/2026.12.11.773385

**Authors:** David Jakubosky, Ricardo Avila, Gregory McInnes, Eric Bartell, Zachary Romer, Gabe Stepanovich, Narayan Karra, Shannon Bruse, Brian Cajes, Omri Gottesman

## Abstract

Large-scale biobanks offer unprecedented opportunities for genetic discovery and therapeutic target identification. However, as their size and diversity increase, so do computational costs. Biobank-scale genome-wide association studies (GWAS) must account for population structure, relatedness and case-control imbalance, while diverse cohorts require separate GWAS within ancestry groups followed by meta-analysis, often in pay-per-use cloud environments. We introduce empiROAR, an open-source toolkit for end-to-end genetic analyses spanning genotype quality control, whole-genome regression, association testing, meta-analysis and fine-mapping. empiROAR’s unified architecture leverages ROAR, a highly compressed format encoding genotypes as Roaring bitmaps, optimized for cloud streaming and sparse operations. With performance that substantially exceeds state-of-the-art tools across common genetic operations and association testing, empiROAR enables ancestry-stratified GWAS and meta-analysis in a single pass. We apply empiROAR to whole-genome sequencing data from 504,425 All of Us participants and 4,189 binary traits, generating over one trillion associations at less than one-twentieth the cost of comparable analyses.

## Introduction

Large-scale biobanks link genomic and phenotypic data from hundreds of thousands of individuals, enabling association studies of millions of variants and thousands of phenotypes.^1,2^ These resources continue to grow, with planned enrollment exceeding one million participants in some biobanks^3^ and whole-genome sequencing (WGS) producing variant catalogs of more than one billion variants.^4,5^ While the UK Biobank (UKB), FinnGen, and Biobank Japan have primarily facilitated studies in individual genetic ancestry groups,^6,7,8^ the Million Veteran Program (MVP), All of Us (AoU), and Our Future Health enable the study of diverse populations.^2,3,4^

Biobank genetic studies have provided valuable insights into human health and disease.^1,6^ The increased power to identify genetic associations, particularly for rare loss-of-function variants that can be used to model pharmacological modulation, has facilitated identification of potential therapeutic targets.^1,9,10,11^ However, computational requirements have scaled together with these resources,^12^ and biobanks such as UKB and AoU now restrict analyses of individual-level data to secure, pay-for-use cloud trusted research environments (TREs). Computational demands therefore translate directly into costs that can limit research scope.^12^

Realizing the potential of biobanks requires efficient tools designed for cloud TREs. PLINK established a foundational toolkit and the binary BED genotype format;^13^ PLINK1.9 exploited bit-level parallelism in modern CPUs,^14^ and PLINK2 introduced the PGEN format, whose sparse representation of rare variants reduced storage requirements and enabled further optimizations.^12^ Hail combined a partitioned data format with distributed computation on clusters and cloud platforms;^15^ its MatrixTable integrates variant, genotype and sample-level information in one object accessed through Python.^16^

Calibrated genome-wide association studies (GWAS) at biobank scale also require methods that account for population structure, relatedness, and case-control imbalance.^17,18^ Whole-genome regression (WGR) and mixed-model approaches condition on genome-wide genetic effects, improving power and allowing inclusion of related participants.^17,19,20^ BOLT-LMM and LEMMA introduced WGR methods for quantitative traits.^17,21^ fastGWA improved efficiency with a linear mixed model (LMM) based on a sparse genetic relationship matrix (GRM).^19^ SAIGE and fastGWA-GLMM provided GRM-based approaches for binary traits with imbalanced case-control ratios.^18,22^ REGENIE introduced an efficient WGR approach for quantitative and binary traits, using stacked ridge regression and sharing computation across phenotypes.^20^ For binary traits, SAIGE, fastGWA-GLMM and REGENIE apply saddlepoint approximation (SPA) or Firth correction only to variants whose fast score-test P values meet a predefined threshold,^18,20,22^ reserving expensive calculations for tests likely to benefit.

Biobanks enable association studies of thousands of phenotypes in one cohort, using linked electronic health records (EHRs) and other phenotypic data.^2,6^ However, GWAS across thousands of phenotypes and tens of millions of variants remains challenging and costly,^12,20^ particularly in multi-ancestry biobanks, where ancestry-stratified GWAS and meta-analysis must be coordinated across phenotypes, chromosomes, and ancestral populations.^2,23^ These workflows can require terabytes of genetic data in multiple formats,^12^ and in cloud TREs, storing intermediate datasets and repeatedly transferring data to virtual machines (VMs) can incur significant costs. Researchers may therefore restrict the phenotypes or ancestry groups analyzed, leaving data unused, especially from historically under-represented non-European-ancestry participants.^24^ Biobank-scale phenome-wide association studies (PheWAS) have also generally been one-time or infrequently updated releases,^2,23,25^ although repeating analyses as data and study designs evolve is valuable. A toolkit for efficient, scalable, multi-ancestry analyses in cloud TREs is therefore needed.

Here, we introduce empiROAR, an open-source toolkit written in Rust for efficient, end-to-end biobank-scale genetic studies in cloud-based TREs. empiROAR uses ROAR (Roaring-Optimized Allele Representation), a Hive-partitioned format that represents genotypes as Roaring bitmaps,^26^ enabling sparse computation, direct access to variant carriers, and streaming from cloud storage. empiROAR integrates genetic data processing and quality control (QC), WGR-based GWAS, meta-analysis, and downstream analyses; with a Python API that reduces format conversions and intermediate datasets. It includes an optimized implementation of the REGENIE WGR approach,^20^ extended to test multiple phenotypes and ancestry groups in a single pass with integrated meta-analysis.

We benchmark empiROAR against PLINK and Hail for storage, data access, and common genetic operations, and against REGENIE, SAIGE, and fastGWA/fastGWA-GLMM for GWAS; measuring tool runtime and total cost, including data staging. empiROAR matches or exceeds PLINK2/PGEN on operations including linkage disequilibrium (LD) calculation and principal component analysis (PCA), is typically an order of magnitude faster than Hail, and accelerates association testing relative to every method tested.

Applying empiROAR to the AoU CDRv9 release,^27^ we perform ancestry-stratified GWAS of up to 120 million WGS variants and 4,189 phecode and phecodeX-defined binary traits^28,29,30^ in up to 504,425 participants, with meta-analysis of 3,409 traits, generating more than one trillion association results at an estimated compute cost of $2,917. Compared with the prior AoU CDRv8 release, more traits were testable across multiple genetic similarity groups, and many loci reached genome-wide significance only in CDRv9.

empiROAR is available at https://github.com/empirico-oss/empiroar, with documentation and example workflows at https://empiroar.io. Summary statistics from our AoU CDRv9 PheWAS are freely available to researchers with AoU Controlled Tier access through the Researcher Workbench (access instructions at https://empiroar.io/data).

## Results

### ROAR representation and the empiROAR toolkit

We developed ROAR, a Hive-partitioned Parquet format that stores genotype carrier sets as compressed Roaring bitmaps (Fig. 1a). Heterozygous and homozygous minor-allele carrier sets are stored separately, while homozygous major-allele genotypes are implicit, enabling sparse computation directly over variant carriers. Roaring bitmaps use adaptive containers (sparse arrays, bitmaps, or runs) suited to different allele frequencies and carrier distributions.^31^ In this design, ordering samples (such as by genetic ancestry) allows selective decoding of containers relevant to a sample set (Supplementary Note 1). In the AoU exome subset (derived from WGS; 47,289,211 variants, 535,662 participants), ROAR had the smallest storage footprint (77.4 GB), 44.7%, 91.7% and 98.8% smaller than PGEN (139.9 GB), the multiallelic Hail MatrixTable (936 GB) and BED (6.34 TB), respectively (Fig. 1d).

**Figure 1.**
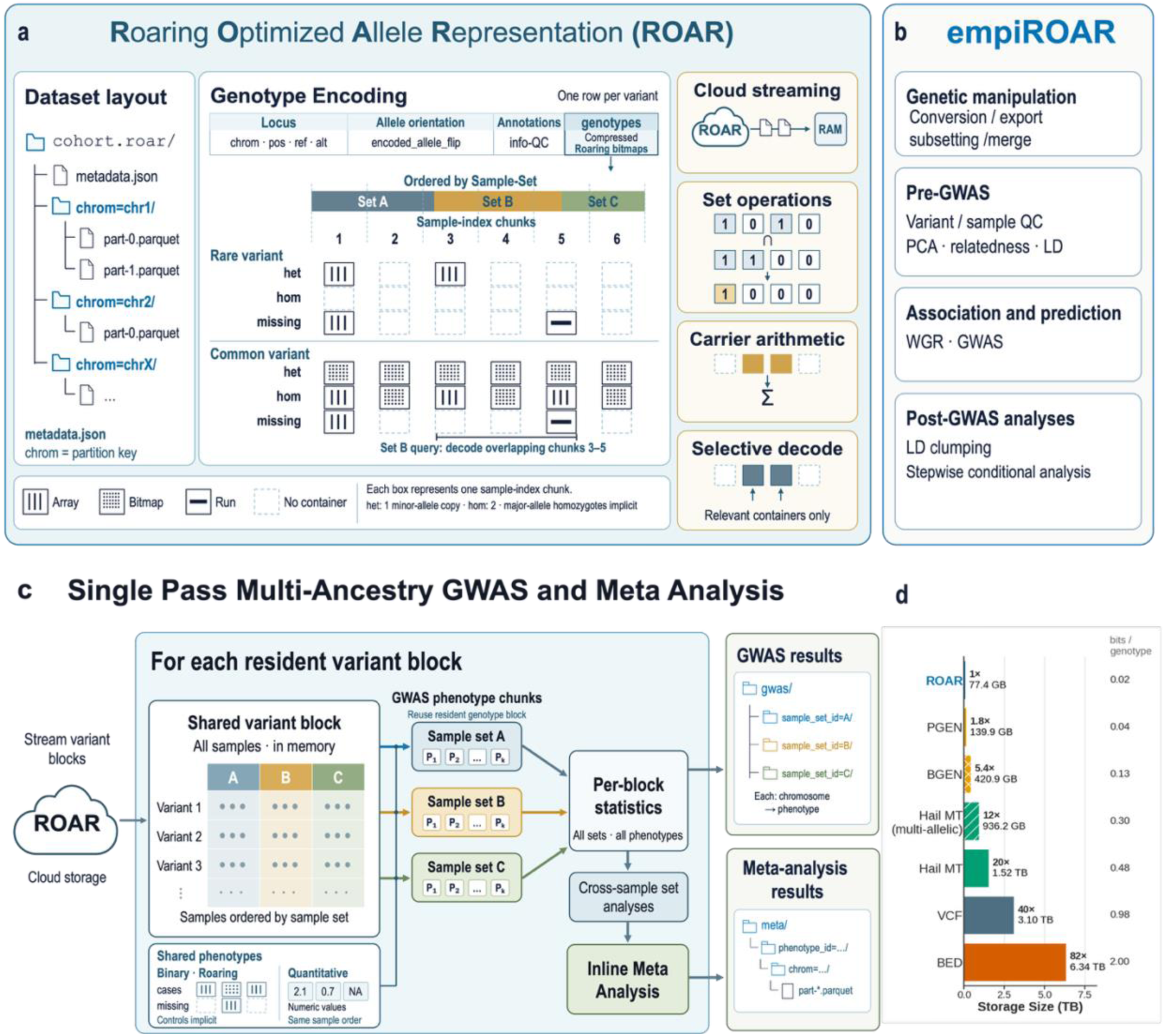
ROAR representation and empiROAR genetic toolkit overview. **(a)** Overview of the ROAR representation. ROAR files are partitioned Parquet files, allowing efficient cloud streaming and access patterns via partition and row group information. Minor-allele carriers are represented as compressed Roaring bitmaps whose container type depends on how many samples need to be represented. Array containers are used for sparse information and bitmaps for dense information (more than 4,096 members). Heterozygous, homozygous, and missing samples are in separate containers that are arranged in chunks of 65,536 samples, allowing carrier-specific operations to be conducted naturally. Rare variants are typically represented by arrays, while common variants may contain both array and bitmap representations of the data depending on sample chunk. Containers are only represented when samples in that chunk have at least one observation. **(b)** Overview of the basic functions of the empiROAR toolkit, which span genetic data manipulation, QC tasks, association analyses and downstream analyses such as LD clumping and fine-mapping. **(c)** empiROAR workflow for multi-ancestry GWAS and meta-analysis. Unlike other tools, empiROAR performs ancestry-specific GWAS in a single pass over genotypes and then performs cross-sample-set analyses, such as inverse-variance-weighted (IVW) meta-analysis, combining summary statistics across groups when valid (Methods). **(d)** Storage size of ROAR compared to other formats in AoU exome data from 535,662 individuals. Hail matrix tables include other metadata besides genotype calls, removing all metadata results in ∼430GB for the Hail MT.

empiROAR integrates genetic data manipulation, processing and QC (such as allele frequency and LD calculations, PCA and relatedness), WGR-based GWAS and meta-analysis, and downstream analyses (such as fine-mapping) within one data architecture shared by all functions (Fig. 1b; Supplementary Fig. 1). A Python API provides efficient streaming and sample-subset retrieval, reducing staging and preprocessing for sample-set-specific analyses. empiROAR’s optimized implementation of REGENIE’s WGR and GWAS approaches^20^ holds streamed genotype blocks in memory and reuses them across phenotypes and sample sets, with integrated meta-analysis of ancestry-specific results within the same pass (Fig. 1c), simplifying multi-ancestry GWAS workflows (Supplementary Fig. 2). We benchmarked empiROAR at three scales: a simulated cohort of 444,000 individuals (storage, data access and basic association tests); over 500,000 AoU CDRv9 participants in six genetic similarity groups (QC, LD, PCA and GWAS of 16 traits); and a PheWAS of 4,189 binary traits.

### Storage requirements and data access performance

We assessed data access using a simulated dataset of 444,000 samples and 572,712 variants, reflecting the cohort size and allele-frequency composition of the UKB WGS dataset^5^ (Methods and Extended Data Fig. 1a). Streaming directly from cloud storage, empiROAR matched or exceeded staged PLINK2/PGEN for regional, sample-subset and single-variant queries, and outperformed Hail for regional and sample-subset queries; for randomly distributed variants, PLINK2 with PGEN or BED was faster and Hail comparable (Extended Data Fig. 1b,c). With contiguous sample ordering, empiROAR extracted sample sets approximately 6x faster than PLINK2/PGEN or BED with data already local, and 23x faster than Hail when streaming from S3 (Extended Data Fig. 1c). Contiguous sample ordering also accelerated sample and variant QC (Supplementary Fig. 3; peak memory in Supplementary Fig. 4).

### Basic association testing in simulated data

In the same simulated cohort, we compared empiROAR with PLINK and Hail on 434,113 chromosome 22 variants using eight binary and eight quantitative traits, adjusting for ten principal components without polygenic offsets or mixed models (Methods and Supplementary Table 12). empiROAR was approximately 5x faster than PLINK1.9 for Fisher’s exact tests (unavailable in PLINK2). Logistic score testing took 3.5 minutes with empiROAR and 25.2 minutes with Hail, which used 65 times as many vCPU-hours. empiROAR’s score test with Firth fallback took 7.9 minutes, approximately 20x faster than PLINK2’s logistic regression with Firth fallback (2.6 hours), while Hail’s Wald and likelihood-ratio tests each took about 12 hours on a 144-vCPU cluster (Extended Data Fig. 2a). For covariate-adjusted linear regression, empiROAR and PLINK2, which also exploits sparse genotypes,^12^ had similar single-trait runtimes. Across eight simulated traits, each missing a different 1% of participants, empiROAR’s batched analysis was approximately 5x faster than PLINK2 (Extended Data Fig. 2b).

### empiROAR benchmarks on the All of Us CDRv9 release

We benchmarked empiROAR in the AoU Researcher Workbench using CDRv9 WGS and phenotypic data from up to 509,364 participants after centroid pruning. We defined six groups by genetic similarity to the 1000 Genomes Project and Human Genome Diversity Project reference panels (Methods), referred to, following AoU terminology, as AFR-like, AMR-like, EAS-like, EUR-like, MID-like and SAS-like.^27^ Genetic ancestry is continuous, and most human genetic variation occurs within populations;^32^ these labels describe only genetic similarity to the reference panels, not discrete biological populations or social identity.^33^ As in prior MVP, UKB and AoU analyses, we tested each genetic similarity group separately to reduce confounding from population stratification.^2,23,34^

#### General genetic quality control and operations

We benchmarked five operations used to prepare data for GWAS: variant QC, sample QC, windowed LD estimation and LD pruning on chromosome 21 sequence data from EUR-like participants, and PCA on an LD-pruned array panel from AMR-like participants (Methods and Supplementary Table 11). Streaming genotypes from cloud storage on a single 16-vCPU machine, empiROAR matched or exceeded PLINK2 in end-to-end performance across all five operations when PGEN staging was included. Hail, on a 192-vCPU cluster, required the most compute, including 97x and 287x more vCPU-hours for variant and sample QC, respectively (Fig. 2a–e). Including PGEN staging, empiROAR was 4.8x and 3.6x faster than PLINK2 for variant and sample QC, respectively (Fig. 2a,b), and can compute variant QC for multiple sample sets in one pass (Supplementary Fig. 5). Supplementary Fig. 6 shows peak memory for all five operations.

**Figure 2.**
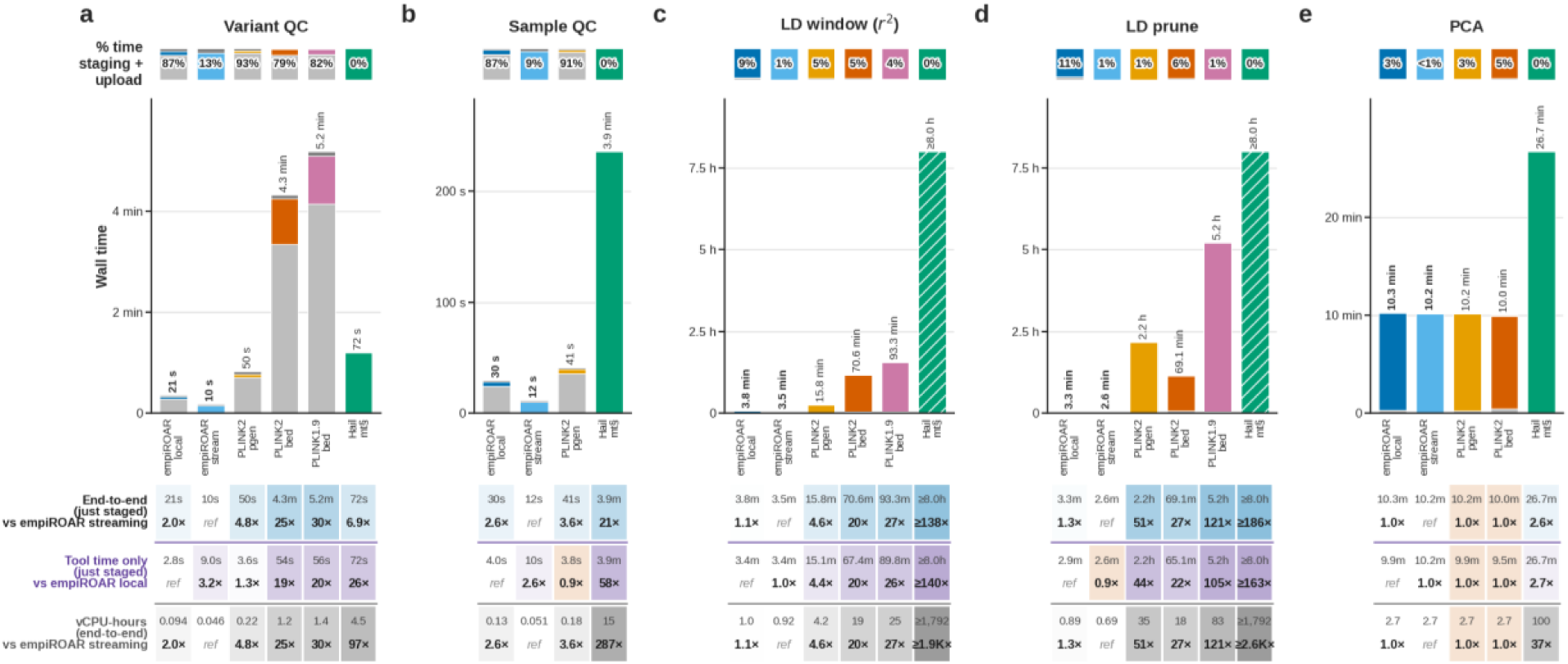
General genetic data operations in empiROAR. **(a)** Variant QC analysis. **(b)** Sample QC analysis. **(c)** LD window analysis (r^2^ threshold 0.5, 250-kb window). **(d)** LD prune (r^2^ threshold 0.5, 250-kb window). **(e)** PCA comparing empiROAR, Hail, and PLINK. Below each plot are the full end-to-end job time, including staging (blue), tool runtime alone (purple) and vCPU-hours per job (gray). Hail analyses were run on a compute cluster (12 workers with 16 vCPUs each), so efficiency is more fairly compared using vCPU-hours.

The largest gains over PLINK2 were in LD calculation, for which empiROAR avoids unnecessary pairwise *r*^2^ calculations and multithreads LD pruning within a chromosome (Methods and Supplementary Note 2). Windowed LD estimation (r^2^ threshold 0.5, 250-kb window) was 4.6x faster than PLINK2/PGEN and at least 138x faster than Hail (Fig. 2c), and LD pruning was 51x faster than PLINK2/PGEN (Fig. 2d). Hail did not complete either benchmark within an 8-hour window, using at least 1,900x more vCPU-hours.

#### Association testing

For the GWAS benchmark in approximately 504,000 participants, we selected eight binary traits spanning a range of case frequencies, and eight quantitative traits that differed in measurement availability (Methods, Fig. 3b and Extended Data Tables 1 and 2). Binary traits were defined using phecode v1.2^28,29^ applied to participant EHRs, with trait-specific control exclusions as in MVP and FinnGen PheWAS.^2,35^ We benchmarked genome-wide and exome-wide association testing separately, using VEP annotations to define the exome subset. After applying the minor allele count (MAC > 5) and genotype missingness (<1%) thresholds within each group, 71.9 million genome-wide and 10.1 million exome-wide variants qualified in at least one group (Extended Data Table 3). All four methods perform GWAS in two steps, which we benchmarked separately: fitting a model for each trait to account for relatedness, then testing each variant.

**Figure 3.**
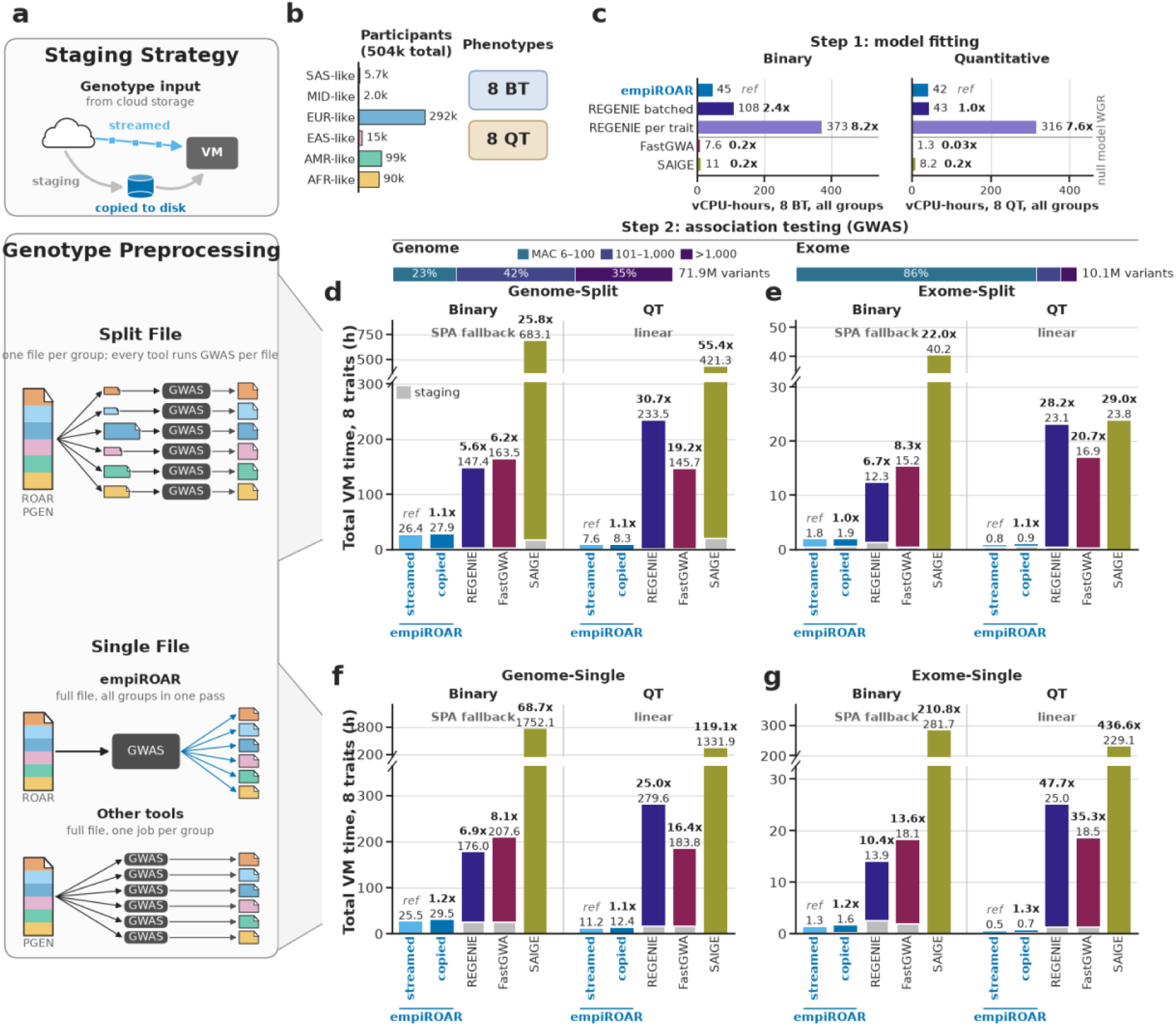
Performance of biobank-scale GWAS across genetic similarity groups. (**a**) Overview of data staging, streaming, and genotype preprocessing strategies. Streaming was evaluated only for empiROAR; all other tools were evaluated using genotype data staged from cloud storage to local disk. Analyses used either separate genotype datasets for each genetic similarity group or a shared dataset containing all participants, with sample subsetting performed during analysis. (**b**) Numbers of AoU participants with WGS across genetic similarity groups (approximately 504,000 in total). Eight binary and eight quantitative traits were derived from available electronic health records and laboratory measurements. (**c**) Step 1 model-fitting cost in vCPU-hours for binary and quantitative traits. The REGENIE bars distinguish batched and separate trait fits. REGENIE and empiROAR perform whole-genome regression, while SAIGE and fastGWA/fastGWA-GLMM fit null mixed models. (**d–e**) Total VM-hours for association testing using genotype datasets split by genetic similarity group, for genome-wide and exome-wide analyses, respectively. (**f–g**) Corresponding GWAS performance using a shared genotype dataset, with each tool selecting the samples for each group during analysis. SAIGE totals were measured across the autosomes for the split genome files (d) and projected from chromosome 1 for the other layouts (e–g). Stacked bars above (d) and (e) show the MAC distribution for 71.9 million genome-wide and 10.1 million exome-wide autosomal variants. For these bars, each variant is counted once using its largest within-group MAC (>5) and its missingness across all participants (<1%). Extended Data Table 3 reports the union after applying both filters within each group.

#### Model fitting

In step 1, empiROAR and REGENIE use WGR to generate leave-one-chromosome-out polygenic predictions, while SAIGE and fastGWA fit a null mixed model for each phenotype using a sparse GRM. Across eight traits and six genetic similarity groups, quantitative-trait model fitting required 8.2 vCPU-hours with SAIGE, 1.3 with fastGWA, 42 with empiROAR and 43 with REGENIE. For binary traits, fastGWA-GLMM used the fewest vCPU-hours (7.6), followed by SAIGE (11), empiROAR (45) and REGENIE (108), with the WGR traits fitted in batches. Fitting each trait in a separate REGENIE job took 373 vCPU-hours for binary traits and 316 for quantitative traits (Fig. 3c). With matched settings, WGR predictions from empiROAR’s batched independent fits and REGENIE’s per-trait fits were highly concordant, except for binary traits in the SAS-like and MID-like groups, where REGENIE used leave-one-out cross-validation (**Supplementary Figs. 21–22**).

empiROAR and REGENIE had similar runtimes for batched WGR for quantitative traits (REGENIE took 0.9–1.4x as long as empiROAR with shared Gram correction). For binary traits in the four largest groups, REGENIE took 2.3–2.8x as long. When sample overlap is limited, batching in REGENIE requires imputing missing phenotypes or restricting analysis to participants observed for every trait. The choice of fitting mode affected polygenic predictions and downstream association P values, most clearly for quantitative traits with limited measurement coverage (Supplementary Figs. 21–23, 40 and 41). We therefore favor fitting such traits separately in REGENIE, whereas empiROAR can batch them using only the observed phenotypes for each trait (**Supplementary Note 1**). With each trait fitted separately, empiROAR was 2.9x and 3.3x faster than REGENIE for binary and quantitative traits, respectively, across all six groups (**Supplementary Figs. 17–20 and Supplementary Tables 8 and 9**).

#### Single-trait GWAS in EUR-like participants

For binary traits, association-testing time depends on the speed of the score test, which is applied to every variant, and how often variants require correction. Analyzing the eight binary traits individually in EUR-like participants, we timed score testing on all input variants and SPA^36^ and Firth regression^37^ on the same variants selected for correction. The largest difference was in score testing, for which empiROAR computes the statistic directly from carrier and missing-call indices. REGENIE and SAIGE used 27.5× and 36× as much tool time per variant as streamed empiROAR, respectively (Table 1 and Extended Data Fig. 3a). On variants selected for correction, REGENIE used approximately 4.5× as much tool time as streamed empiROAR for SPA and 1.9× as much for Firth regression (Table 1). Including job overhead, REGENIE used 5.6–7.4× as many VM-hours per trait for SPA (Extended Data Fig. 3c). In combined runs, the advantage depended on how many variants required correction (Supplementary Figs. 24 and 25).

**Table 1.**
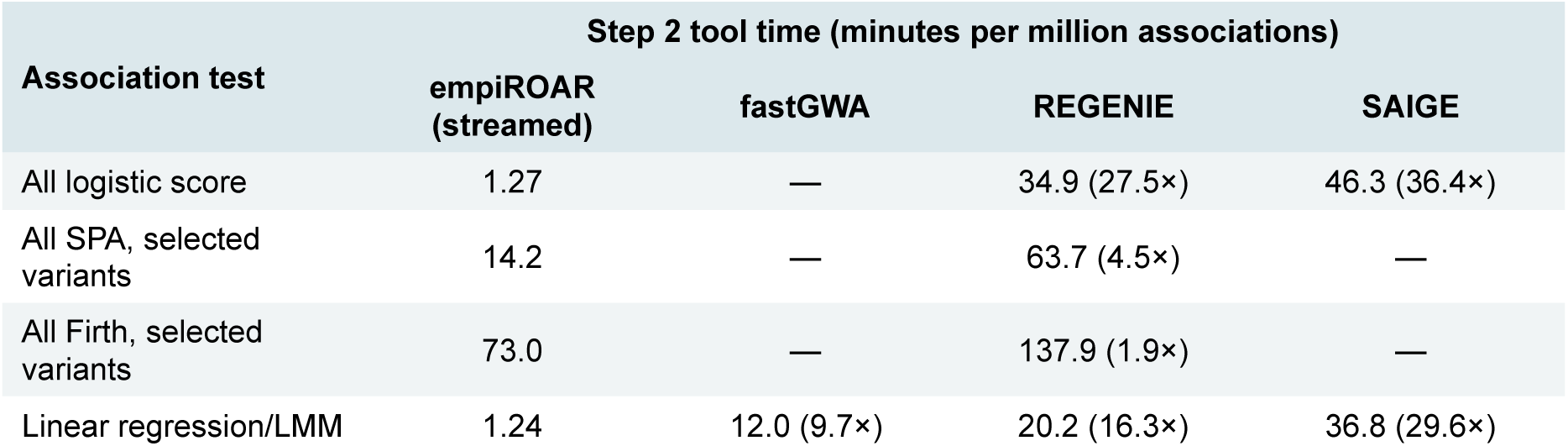
Single-trait association-testing time in EUR-like All of Us participants. Association times are measured for tool runtime pooled across eight traits of each type, and then converted to the time per million associations. These runs exclude model fitting and all job overhead. Score and quantitative-trait analyses used 52.45 million input variants per trait (genomes MAC > 5). SPA and Firth used the same 2.69–3.02 million selected variants within each binary trait, which were variants that would have been selected for correction in a typical GWAS run. Parentheses give time relative to streamed empiROAR. For quantitative traits, empiROAR and REGENIE used linear regression, and fastGWA and SAIGE used linear mixed models. A dash indicates an unreported comparison because we could not configure the tool to run only that test type.

For quantitative traits, empiROAR uses carrier indices to compute the genotype cross-products for covariate-adjusted linear regression. Streamed empiROAR took 1.24 minutes per million tests across eight traits, and fastGWA, REGENIE and SAIGE took 9.7x, 16.3x and 29.6x longer, respectively (Table 1 and Supplementary Fig. 26; P values and calibration in Supplementary Figs. 38 and 39).

In synthetic cohorts of 250,000 to 2,000,000 samples, generated by duplicating and subsampling the EUR-like cohort, we analyzed five binary traits and one quantitative trait individually. At 2,000,000 samples, REGENIE took 1.5x longer than empiROAR to fit WGR models for the binary traits (Supplementary Fig. 35). For chromosome 1 association testing with SPA, empiROAR’s improvement over REGENIE widened from 20x at 250,000 samples to 27x at 2,000,000 samples (1.97 versus 53.66 hours). At 2,000,000 samples, fastGWA-GLMM and SAIGE took 20x and 63x longer than empiROAR with SPA, respectively, and REGENIE took 8.6x longer with Firth fallback (Supplementary Fig. 36). The SPA advantage was smaller for more common traits: 12x for hyperlipidemia (34.1% cases) versus 94x for dementia (0.9% cases) (Supplementary Fig. 37).

#### Association testing across six genetic similarity groups

In a biobank PheWAS, many traits are tested against the same genotypes, often separately for each genetic similarity group, using either per-group genotype files or a single cohort file from which participants are selected during testing (Fig. 3a). We compared both approaches across the 16 traits and six groups, genome-wide and exome-wide. In the cohort-wide MAC distributions, 86% of exome variants had MAC 6–100, compared with 23% of genome-wide variants. For these variants, empiROAR computes statistics from relatively few carrier indices (Fig. 3d,e).

With group-specific files and SPA fallback for binary traits, REGENIE required 5.6x and 6.7x as many VM-hours as streamed empiROAR genome-wide and exome-wide, respectively, and fastGWA-GLMM with joint covariate adjustment required 6.2x and 8.3x as many. For quantitative traits, fastGWA required 19.2x and 20.7x as many. For binary traits, SAIGE used 25.8x as many VM-hours genome-wide and, projected from chromosome 1, 22x exome-wide (Fig. 3d,e; concordance across variant sets, tools and groups in Supplementary Figs. 27–34).

With a single cohort file, REGENIE, fastGWA and SAIGE selected participants separately for each genetic similarity group, whereas empiROAR read each genotype block once to test multiple traits across all six groups. For genome-wide binary trait GWAS with SPA fallback, a single file increased total VM-hours relative to split files by 19% for REGENIE and 27% for fastGWA-GLMM. For SAIGE, the projected single-file total was 2.6x the measured split-file total. Streamed empiROAR used 25.5 VM-hours with a single file and 26.4 with split files (Fig. 3d,f). Streaming genotypes from cloud storage generally used fewer VM-hours than copying them to the VM (Fig. 3d–g). Across the four genotype layouts, testing the eight quantitative traits sequentially in REGENIE used 25.0–47.7× as many VM-hours as batched, streamed empiROAR (Fig. 3d–g). Batching the traits in REGENIE reduced this difference to 7.7–14.1× (Supplementary Fig. 50). We used sequential REGENIE runs for the main comparison because the traits differed in which participants had measurements, and batched REGENIE mean-imputed missing phenotypes in step 1.

Lowering the SPA score-test threshold from P < 0.05 to P < 0.005 in EUR-like participants reduced the proportion of genome-wide variant–trait pairs requiring correction from 5.42% to 0.84% (Extended Data Fig. 4i), leaving more pairs that needed only the score test, where empiROAR’s advantage is largest (Table 1). In EUR-like split-file analyses, REGENIE (PGEN) used 5.4x as many VM-hours as streamed empiROAR with SPA fallback at the higher threshold and 7.3x at the lower threshold. For Firth fallback, the difference increased from 3.4x to 5.9x (Extended Data Fig. 4a,g; exome runtime and peak memory in Extended Data Figs. 5–7).

### Phenome-wide association analysis in All of Us CDRv9

We applied empiROAR to AoU CDRv9, testing 4,189 binary traits for association with up to 120 million WGS variants in up to 504,425 participants (Methods). To facilitate comparison and combined analyses with published biobank PheWAS, we defined cases and controls using phecode v1.2 and phecodeX (Methods); phecode v1.2 specifies trait-specific control exclusions, while phecodeX distinguishes more traits within several disease categories.^28,29,30^ Traits were eligible for analysis if they met a threshold of more than 50 cases in at least one genetic similarity group (Fig. 4a), including 1,762 phecode v1.2 traits and 2,427 phecodeX traits (Supplementary Data 1, phecode_1.2 and phecodeX worksheets). Across these traits, we performed 927.6 billion group-specific association tests and 79.7 billion meta-analysis tests, generating meta-analysis results for 3,409 traits (Supplementary Table 7).

**Figure 4.**
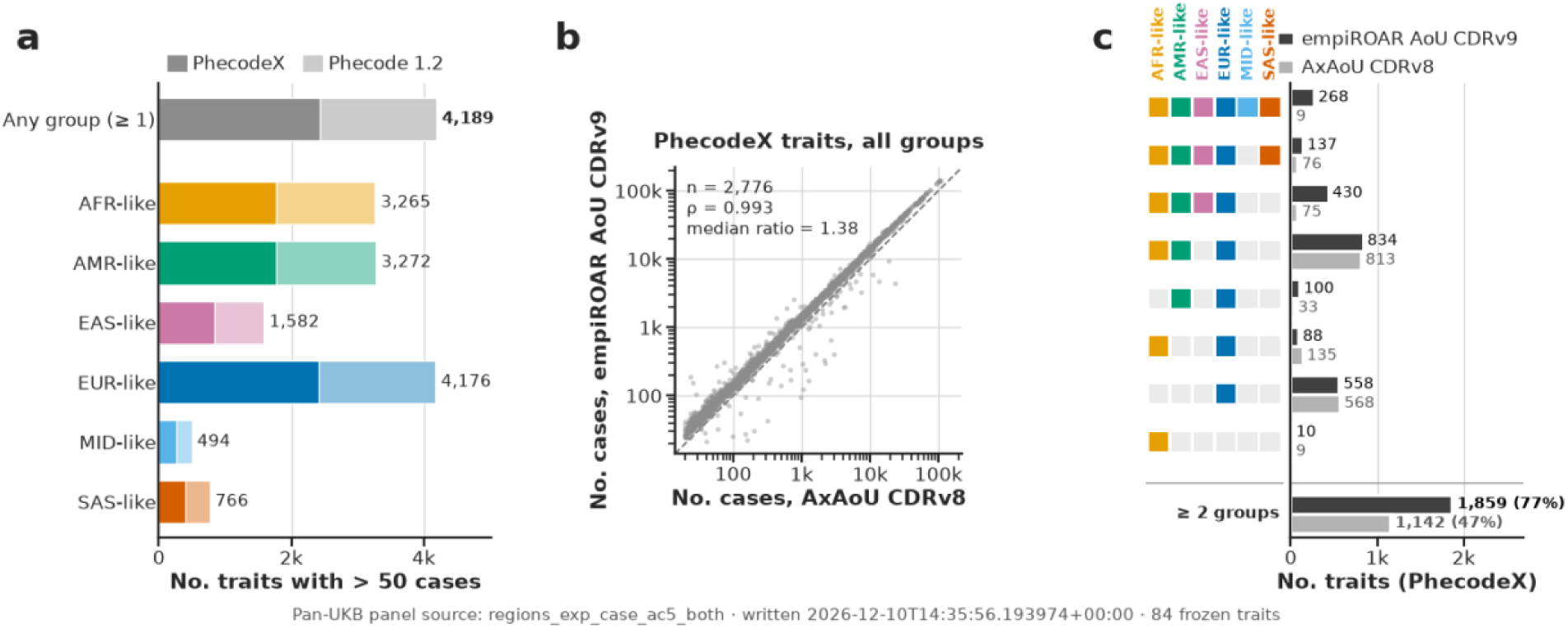
Phecode trait coverage and case counts across genetic similarity groups in All of Us. **(a)** Number of phecode v1.2 and phecodeX traits with more than 50 cases in at least one genetic similarity group (top bar) and within each group. **(b)** Case counts for matched phecodeX traits in the empiROAR CDRv9 analysis and the AxAoU CDRv8 study. Each point represents one of 2,776 matched traits with more than 20 cases in both releases. The diagonal indicates equal case counts. **(c)** phecodeX traits by group combination, using eligibility (more than 50 cases) for CDRv9 and the published list of analyses for AxAoU CDRv8. Colored squares identify groups in each displayed combination. The bottom bars sum over all combinations with at least two groups. Both percentages use the 2,427 phecodeX traits eligible in at least one CDRv9 group as the denominator.

The All by All of Us study (AxAoU) used a SAIGE-based pipeline orchestrated with Hail to analyze 3,602 phenotypes in 392,030 AoU CDRv8 participants, generating 1.33 trillion associations (876 billion group-specific single-variant and 455 billion inverse-variance-weighted meta-analysis associations) across six genetic similarity groups.^34^ After centroid pruning, CDRv9 included 30% more participants with WGS than AxAoU CDRv8 (Extended Data Fig. 8b), and across 2,776 matched phecodeX traits with more than 20 cases in both releases, the median CDRv9-to-CDRv8 case-count ratio was 1.38 (Fig. 4b). Of the 2,427 phecodeX traits with more than 50 cases in one or more CDRv9 groups, 1,859 (77%) met this threshold in at least two groups. AxAoU, which used a 200-case threshold, analyzed 1,142 phecodeX traits in at least two groups, or 47% of the 2,427 traits eligible in CDRv9 (Fig. 4c). Extended Data Fig. 9 shows variant-level concordance with AxAoU for the independent phecodeX panel.

AxAoU reported compute and costs for a similar multi-sample-set pipeline with meta-analysis, run on the same cloud TRE and sharing most participants. Our empiROAR CDRv9 PheWAS used 147,231 CPU-hours, including 38,622 for WGR and 108,609 for single-pass GWAS with integrated meta-analysis (Supplementary Fig. 42), compared with 1.67 million CPU-hours for the combined AxAoU CDRv8 ACAF and exome analyses. At spot prices, the full empiROAR workflow cost $3.15 per billion group-specific results recorded in job logs, compared with $67.77 for the AxAoU genome-wide and exome-wide analyses combined (Extended Data Fig. 10c). In total, the full empiROAR CDRv9 PheWAS cost an estimated $2,917. At AxAoU’s reported price per CPU-hour, the sample-size-adjusted projection for Hail–SAIGE on the CDRv9 workload was $73,411, approximately 25x the empiROAR cost. The projection excludes genotype preprocessing and partitioning (Supplementary Figs. 42 and 43 and Supplementary Note 5).

### Locus discovery and concordance with All of Us CDRv8 and UK Biobank

Of the 4,189 binary traits analyzed, 3,820 passed QC in at least one analysis and 2,754 had at least one genome-wide significant locus after QC. After accounting for redundancy between phecode v1.2 and phecodeX traits, we defined a representative set comprising 1,542 traits and 7,657 loci (Fig. 5a). The EUR-like group yielded the most loci of any single group (Fig. 5b). Overall, 57% of loci reached genome-wide significance in the meta-analysis, and approximately 31% only in the meta-analysis. The proportion significant in the meta-analysis was 30% for rare lead variants (MAF <1%), 69% for low-frequency variants (1% to <5%) and 78% for common variants (≥5%) (Fig. 5c). Locus counts ranged from 43 for neonatal traits to 1,242 for endocrine and metabolic traits (Fig. 5d).

**Figure 5.**
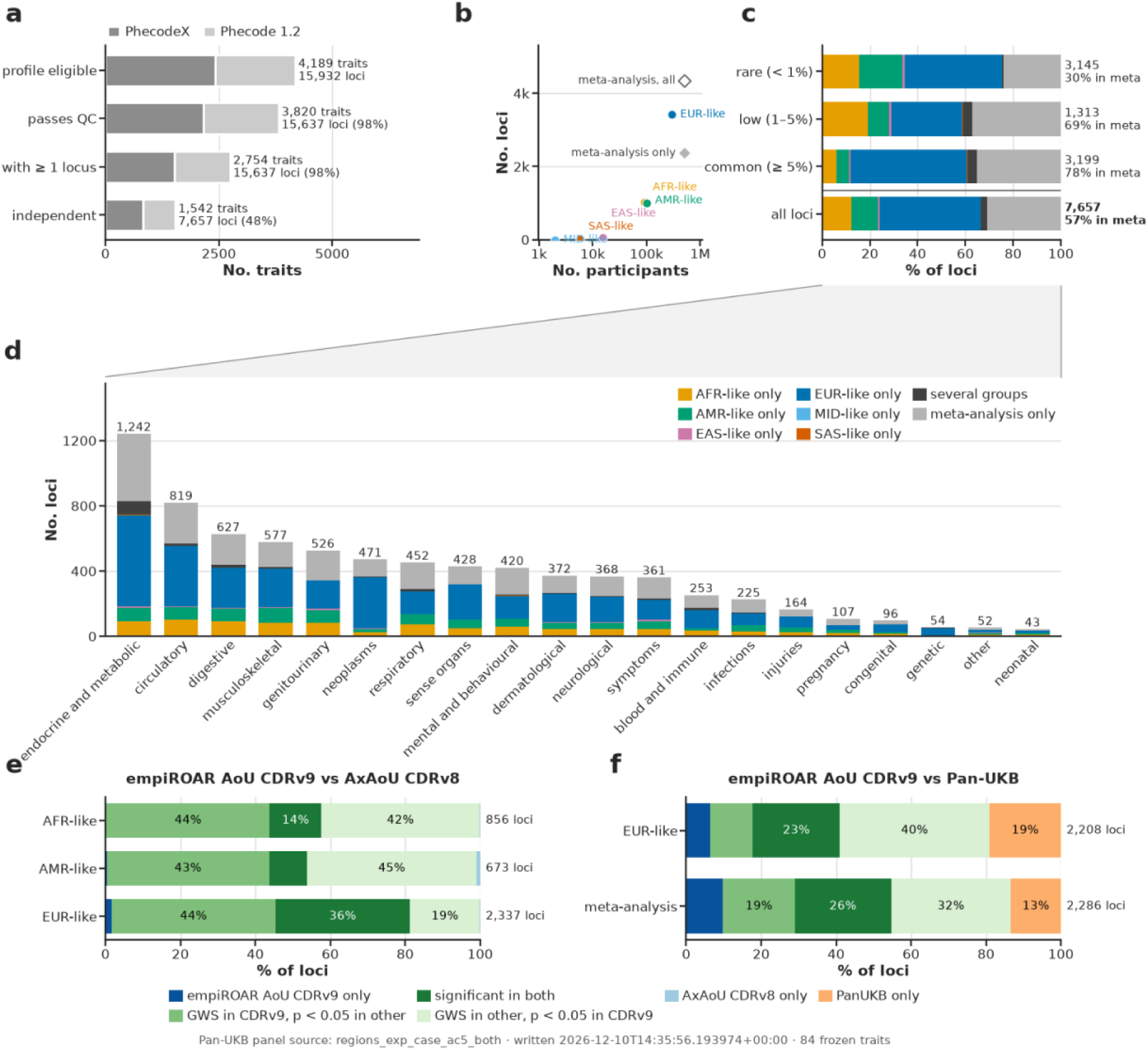
Phenome-wide association analysis in All of Us CDRv9 across six genetic similarity groups. **(a)** Selection of representative phecode v1.2 and phecodeX traits (Methods), starting with the 4,189 traits with more than 50 cases in at least one group. Bars show traits by vocabulary. Labels give the trait and locus counts at each step. **(b)** Loci by sample size. Diamonds show all loci significant in meta-analysis (open) and those significant only in meta-analysis (filled). **(c)** Discovery by group, overall and by lead-variant MAF. Colors identify loci significant in one group, several groups or only the meta-analysis. Percentages at right include all loci significant in meta-analysis. **(d)** Number of loci by phenotype category, using the same discovery categories as in (c). Labels above the bars give the total number of loci in each category. **(e)** Locus concordance for matched phecodeX traits in CDRv9 and AxAoU CDRv8 in the AFR-like, AMR-like and EUR-like groups. **(f)** Locus concordance for matched phecode v1.2 traits in CDRv9 and Pan-UK Biobank in the EUR-like comparison (84 traits, 2,208 regions) and the meta-analysis comparison (76 traits, 2,286 regions). For each genetic similarity group or meta-analysis shown in (e) or (f), bars give the percentage of loci that reached genome-wide significance in both studies, reached genome-wide significance in one study with nominal support (*P* < 0.05) and a consistent effect direction in the other, or were detected in only one study. Labels to the right give the number of loci compared. The CDRv8 and CDRv9 analyses include overlapping participants.

We compared 856 AFR-like, 673 AMR-like and 2,337 EUR-like loci between CDRv9 and AxAoU CDRv8 (Fig. 5e). In the EUR-like group, 36% of loci were genome-wide significant in both releases. A further 44% reached genome-wide significance only in CDRv9 with nominal support in CDRv8 (P < 0.05, same effect direction), and 19% showed the reciprocal pattern. Compared with a published Pan-UK Biobank^23^ analysis, 512 of 2,208 regions (23%) reached genome-wide significance in both studies in the EUR-like comparison, as did 589 of 2,286 regions (26%) in the meta-analysis comparison. Among the meta-analysis regions, a further 19% reached genome-wide significance only in CDRv9 with nominal support in Pan-UK Biobank, and 32% showed the reciprocal pattern (Fig. 5f).

## Discussion

We developed empiROAR to reduce the cost and complexity of biobank-scale genetic studies in cloud-based TREs. Currently, researchers must convert between formats, maintain intermediate datasets, and coordinate several tools across genotype QC, GWAS, meta-analysis, and follow-up of associated loci. When repeated across thousands of phenotypes and multiple groups, the substantial costs may lead researchers to restrict traits or analyze only the largest groups. By integrating the complete analysis workflow into a unified toolkit and data architecture, with performance that meets or substantially exceeds state-of-the-art methods, empiROAR makes biobank-scale analyses more accessible.

A key advantage of the ROAR format is that a single genetic dataset can serve many studies requiring different variants, phenotypes, and sample sets. By combining the regional access of a partitioned format with a sparse representation of genotype carriers, and with state-of-the-art performance even when streaming from cloud storage on a single machine, ROAR lets researchers query only relevant portions without creating separate copies. These capabilities also support methods that share information across groups; our implementation of SuSiEx^38^, for example, reads group-specific results and computes LD for each group from the same ROAR dataset used for GWAS.

In our AoU CDRv9 PheWAS, approximately 31% of loci reached genome-wide significance only in meta-analysis across genetic similarity groups, illustrating the value of including all available participants, especially in multi-ancestry biobanks. More cases and a lower case-count threshold also allowed us to test more traits across multiple groups than in the AxAoU CDRv8 analysis.^34^ Among the 2,337 loci compared in the EUR-like group, 44% reached genome-wide significance only in CDRv9, with nominal support in the same direction in CDRv8, consistent with increased power in the larger release. Differences in case counts and the number of variant carriers may likewise explain why some signals were detected in only one genetic similarity group (Supplementary Note 7). Supplementary Figs. 46–48 compare association strength and participant demographics across releases. Concordance with Pan-UK Biobank for matched binary traits suggests this resource will also be valuable for cross-biobank meta-analyses, particularly for associations underpowered within any one biobank.

Our standardized phecode v1.2 and phecodeX definitions and common set of covariates facilitate comparisons across studies, but capture only part of the phenotypic information available in AoU. We did not extensively analyze quantitative laboratory traits or systematically incorporate medication histories, participant surveys, and longitudinal measurements into disease definitions. Because participants differ in access to care and length of recorded medical history, repeated laboratory measurements or medication use may help refine case definitions, while information on healthcare utilization and social determinants of health may help assess whether controls had sufficient opportunity for diagnosis.^39^ By releasing workflows alongside association results, we aim to empower researchers to evaluate findings under alternative phenotype definitions or covariate models, and revisit analyses as additional data become available.

empiROAR currently focuses on biobank-scale GWAS, and researchers may still need capabilities available in Hail, PLINK, REGENIE, or other specialized tools, making interoperability with existing formats important. ROAR stores genotype hard calls and does not currently support phased genotypes, imputed dosages or multi-allelic variants, necessitating studies requiring other genotype-level information to retain the underlying VCF or MatrixTable. Our cloud workflows were developed and evaluated primarily on the AoU Researcher Workbench; we plan to extend them to other biobanks such as the UKB Research Analysis Platform, access to which was paused at the time of writing.^40^

Though rare-variant analysis is well suited to ROAR, current support for burden testing is limited. Direct access to carriers, combined with native storage of functional annotations, would allow joint testing of qualifying variants within a gene even when individual variants have too few carriers for informative tests.^41^ Other extensions under consideration include broader support for polygenic risk scores, time-to-event analyses, and methods that jointly analyze association results across groups.

## Methods

### empiROAR software design

empiROAR is a multi-crate Rust package with a command-line interface and a Python API that provides additional functionality, including workflow management for running jobs locally or on cloud platforms such as the Google Cloud environment of the AoU Researcher Workbench. A standalone Python package, gc-batch, launches, monitors and retrieves the outputs of Google Cloud jobs for arbitrary tools. empiROAR is installable with pip and is optimized for Intel systems, with builds also available for ARM systems. During pull requests, an oracle system runs an extensive test suite that automatically checks for accuracy and performance regressions. The software was implemented and tested with the help of multiple frontier models, including Claude Sonnet and Opus 4.8–5.5, and ChatGPT Sol and Astra. We hope that this package will serve as a launchpad for expansion by the research community, as there are numerous functions that could be accelerated by the ROAR representation and the various optimizations within empiROAR.

### Simulation of genetic and phenotypic data

#### Genetic data simulation

We used msprime version 1.3.4 and tskit version 1.0.3^42^ to simulate chromosome 22 genotypes with LD structure and rare variation (572,712 variants; .trees format) for 444,000 individuals across three genetic ancestries (N = 400,000, 40,000 and 4,000), modeled on UK Biobank WGS allele frequencies.^5^ Simulations used a mutation rate of 1 × 10^−8^, an effective population size of 10,000, and 5,000 generations, and the resulting tree sequences were converted to ROAR format (empiroar convert).

#### Phenotype simulation

We simulated eight binary and eight quantitative traits in the simulated chromosome 22 cohort of 444,000 individuals. Causal variants were drawn from the 434,113 variants with minor allele count (MAC) > 5, which were also the variants tested in every association analysis, and were binned by minor allele frequency (MAF) into four strata: rare (MAC > 5 and MAF < 0.001), low frequency (0.001–0.01), uncommon (0.01–0.05) and common (≥ 0.05). For six pairs of traits, we generated a binary liability and a quantitative phenotype using the same causal variants, allelic effects and population-structure term, with independent residuals for each trait. We designated participants with the highest liabilities as cases, with case fractions ranging from 1% to 30%. We also generated two null traits of each type that retained the population-structure term. To mimic biobank data, we set a different, nonoverlapping 1% of participants to missing for each quantitative trait. All association regressions included ten principal components computed with empiROAR (Supplementary Note 6 and Supplementary Table 6).

#### Association testing in the simulated cohort

We used empiROAR version 0.2.4.dev270+36d76fb39 for all benchmarks on the simulated chromosome 22 cohort, including association tests for binary and quantitative traits (Extended Data Fig. 2a,b). For quantitative traits, we compared empiROAR and PLINK2 on individual traits and in batches, using traits with complete observations and traits with missing observations. Only empiROAR could batch traits with different missingness patterns. The two tools had similar runtimes for individual traits and for batches of traits with complete observations.

### All of Us Research Program

The All of Us Research Program is a United States-based prospective cohort study with the goal of enrolling at least one million participants from diverse backgrounds, whose data are linked to rich phenotypic information.^43^ We used version 9 of the *All of Us* Research Program’s Controlled Tier Dataset (CDRv9, C2025Q4R6), released in June 2026. This release included approximately 747,000 participants, of whom 553,949 had genotype array data and 535,662 had both array and WGS data.^27^ After sample QC (Supplementary Table 1 and Supplementary Fig. 7), 504,425 participants with WGS data were eligible for GWAS. This procedure closely mirrors the AxAoU CDRv8 study.^34^

#### Genotype data

Generation, processing and variant calling of AoU genotype array and WGS data are described in the Genomics and Multi-Omics Quality Report,^27^ and multi-stage QC in the CDRv7 release.^4^ Briefly, participants were genotyped on the Illumina Global Diversity Array (GDA) using identical protocols at three AoU Genomic Centers (GCs), followed by QC. Short-read WGS was performed at a target mean coverage of 30× using uniform protocols for library construction (PCR-free Kapa HyperPrep) and sequencing on NovaSeq 6000 or NovaSeq X instruments at each GC, followed by alignment and joint variant calling with the Illumina DRAGEN (v3.7.8) pipeline, yielding 1.31 billion unique variants passing QC.

#### Genetic similarity groups

AoU provides curated genetic similarity group information, which we used to conduct genetic analyses that better control for population stratification. The reference panel included samples from the Human Genome Diversity Project and the 1000 Genomes Project, harmonized by gnomAD.^44,45,46^ The All of Us Genomics and Multi-omics Quality Report describes how the program assigned genetic similarity groups using these reference data.^27^ This analysis assigned each participant a label for one of six genetic similarity groups (AFR-like, AMR-like, EAS-like, EUR-like, MID-like, and SAS-like), along with probabilities. For benchmarks and PheWAS on CDRv9, we assigned all participants to the group of their predicted label, regardless of its probability; 40,029 (7.5%) participants had a label probability below 0.75, reflecting the extensive diversity and admixture in AoU.

#### Principal components within genetic similarity groups

To generate genetic similarity group-specific principal components (PCs) for analyses, we used empiROAR to implement a multi-stage PCA approach similar to that described in the AxAoU CDRv8 study.^34^ Briefly, we used AoU genotype array variants and performed variant filtering and LD pruning separately within each genetic similarity group (**Supplementary Fig. 7**). We mirrored the two-stage approach of performing PCA only on unrelated individuals, as defined by the provided AoU kinship estimation table (Hail pc_relate < 0.1),^47^ and then projecting PCs onto the held-out related individuals. We then performed centroid pruning, using a knee approach, to remove outliers within each genetic similarity group. PCs were then estimated again in the retained unrelated participants and projected to the remaining related participants, resulting in the genetic similarity group-specific PCs used in GWAS benchmarks and PheWAS. We share the code in an example notebook, which uses multiple tools integrated into empiROAR to perform variant filtering, LD pruning, approximate PCA and PCA projection.

#### Sample quality control

We excluded participants with missing age or age over 100 years, a DRAGEN genetic sex call other than XX or XY, or a failed AoU sample QC flag. We also excluded duplicate samples as described in **Supplementary Note 4**. We computed centroid distances within each genetic similarity group from the first three PCs (AMR-like, EAS-like, AFR-like, SAS-like) or five PCs (EUR-like, MID-like). We selected thresholds for each genetic similarity group using the knee method and visual inspection of the distributions, retaining most participants while removing the most extreme outliers (**Supplementary Figs. 8–13**).

Centroid pruning removed 19,894 participants, leaving 509,364 (Supplementary Fig. 7 and Supplementary Table 1). We then required self-reported sex at birth to be recorded as Male or Female. This final filter excluded 4,939 participants, leaving 504,425 participants eligible for analysis (Supplementary Table 1).

#### Variant preparation for whole-genome regression

We used empiROAR to prepare a separate marker panel for step 1 WGR in each of the six genetic similarity groups. Starting from the shared genotype array ROAR dataset, we included participants with array genotypes who passed sample QC and used the relatedness flag in the covariate table to identify the unrelated subset of each group. We retained biallelic variants on chromosomes 1–22 with a minor allele frequency (MAF) ≥1% and genotype missingness ≤1% across all retained participants in the group. We tested for Hardy–Weinberg equilibrium in unrelated participants only and retained variants with P ≥ 1 × 10⁻^15^. We then pruned for within-chromosome LD using all retained participants, applying a greedy pairwise *r*^2^ threshold of 0.90 in a sliding window of 1,000 variants advanced one variant at a time. Marker counts at each selection step are given by group (Supplementary Table 2).

To identify variants in interchromosomal LD (ICLD), we randomly selected up to 5,000 unrelated participants per group without replacement (seed 42), using all unrelated participants when fewer than 5,000 were available. Among the markers remaining after within-chromosome pruning, we restricted the ICLD scan to variants with MAF ≥5% and genotype missingness ≤5% in this subset. We ran `empiroar ld ––inter-chrom` through the Python API (`run_ld` with `inter_chrom=True`, `metrics=“r2”`, and `window_r2=0.10`) to report all pairs of eligible variants on different chromosomes with *r*^2^ ≥ 0.10. We removed both variants in every reported pair from the full within-chromosome-pruned marker panel for that group. The final WGR panels retained all participants who passed sample QC, including related participants (Supplementary Table 2). The 5% MAF threshold applied only to the ICLD scan. We found excess ICLD in the EAS-like and MID-like groups, which we investigated further (Supplementary Note 3) and found evidence that it reflects population stratification (Supplementary Table 10 and Supplementary Figs. 15 and 16).

#### Sparse genetic relationship matrix construction

We constructed a sparse GRM for each of the six AoU genetic similarity groups for use in SAIGE and fastGWA analyses. Following the same marker selection procedure used in the AxAoU CDRv8 study,^34^ we sampled autosomal WGS variants across minor allele count and frequency bins within each genetic similarity group (excluding the major histocompatibility complex and the common chromosome 8 inversion), and pruned variants for LD at *r*^2^ = 0.10 in 10-Mb windows. We excluded 36 AMR-like sample IDs with nearly identical genotypes. We ranked markers by their maximum r^2^ across the first 10 within-group PCs and removed the top 50% in the AMR-like group and the top 25% in the EAS-like group. We used `empiroar grm --compute-mode screen-refine` to screen sample pairs with 2,000 randomly selected markers and refine candidate pairs using the remaining eligible LD-pruned markers with MAF ≥1% and genotype missingness ≤15%. We retained off-diagonal GRM entries ≥0.125 and exported the same matrices in SAIGE and GCTA sparse formats (Supplementary Tables 3 and 5, Supplementary Note 4 and Supplementary Fig. 14). Supplementary Figs. 44 and 45 show null-model fit times and association results for height and BMI, respectively, with the full and marker-pruned GRMs.

#### Covariates

We derived covariates for sample characteristics, sequencing batch and genetic ancestry. Briefly, we used the genomic metrics and demographic tables to curate covariates for age, age^2^, sex (“dragen_sex_ploidy”), sample type (tissue type from sequencing, “sample_source”) and sequencing site (“site_id”). After group-specific PCA and sample pruning, we included ten group-specific PCs as covariates in the GWAS within each genetic similarity group.

#### Phenotype data: binary traits

We defined binary traits using International Classification of Diseases (ICD) codes contained within participant-linked EHR data. ICD codes were aggregated using two phecode definitions, phecode v1.2 and phecodeX,^28,29,30^ for which we fully reimplemented the PheWAS R package^48^ in Python. Phecode v1.2 traits were defined by first counting ICD code instances per participant, after which ICD codes were aggregated according to the defined hierarchy, with cases requiring two instances of a code on different dates. Controls were defined using the provided control exclusion ranges, and participants were additionally excluded from being a control for a trait if they had a single instance of a case-defining code. We followed a similar procedure for phecodeX, which unlike phecode v1.2 does not include control exclusion ranges; however, as with our phecode v1.2 definitions, participants with a single instance of a case-defining code were excluded from being controls for that trait (Supplementary Data 1, phecode_1.2 and phecodeX worksheets).

#### Phenotype data: quantitative traits

40 quantitative traits and 6 derived traits were curated from participant-linked EHR and Participant Provided Information (PPI) data. In the final GWAS sample, 44 of the 46 traits had measurements in more than 50,000 participants. Urate and prostate-specific antigen (PSA) were measured in 48,299 and 48,558 participants, respectively (Supplementary Data 1, Lab_traits worksheet). Using custom scripts, quantitative trait values were individually extracted, defined, and cleaned in several steps. First, PPI and EHR data were extracted from the Measurements table. Individual values were annotated with visit categories including “outpatient visit” (OP), “office visit” (OV), “laboratory visit” (LV), or “none” (PPI records were classified as OP). Distinct concept IDs were assigned to quantitative trait groups using an LLM-based script, and the (concept ID, measurement unit) pair with the largest sample size was used for each group, prioritizing the OP, OV and LV visit categories over none. 5 sex-specific quantitative traits (PSA in males only, and WHR and WHRadjBMI in males and females separately) were restricted to individuals of the corresponding genetic sex. Next, sentinel values (10 million and 100 million), zero, negative, and non-finite values were removed. Then, per-trait, extreme values were filtered, retaining values within 5 standard deviations of the mean. For individuals with data from both non-none and none visit categories, we retained only measurements from non-none sources; individuals with more than one value for a trait were assigned their median observation. Finally, values were rank-based inverse-normal transformed in a tie-aware manner: individuals with identical raw values remained tied after transformation.

### Benchmarking empiROAR’s performance

empiROAR’s performance across its capabilities was benchmarked against a range of state-of-the-art tools that are commonly used by researchers conducting genetic studies (tool versions can be found in Supplementary Table 4). Notably, we focused on tools that can be run on readily available CPU-based instances in the cloud, and have not compared performance against GWAS tools designed to use GPUs, including Quickdraws^49^ and SAIGE-GPU^50^. empiROAR was evaluated both by streaming data from the cloud and by first downloading cloud data locally. Consistent with their intended workflows, cloud data was first downloaded locally for comparator tool evaluation. Downloaded data was used immediately, and not evicted from cache (used warm), unless otherwise specified. Benchmarks were performed on the full AoU CDRv9 dataset and on a dataset split by genetic similarity group into independent files. SAIGE and fastGWA used the group-specific sparse GRMs described above. Benchmarks measure the following statistics: read/write speed (in/out, I/O, measured), maximum memory usage, total runtime (measured from total job time), and step runtime (partitioned using timing reported in tool and script logs). Unless otherwise specified, benchmarks were consistently performed on c4-highmem-8 machines on Google Cloud via the AoU Researcher Workbench. For benchmarks across multiple genetic similarity groups, the workflow was tailored to the capabilities of the comparator tool being evaluated: because SAIGE^18^ and fastGWA/fastGWA-GLMM^19,22^ process only a single phenotype at a time, their jobs were fanned out by chromosome and phenotype, whereas for REGENIE^20^ and empiROAR, batches of phenotypes were processed by chromosome for efficiency. Statistics were then aggregated from runs across chromosomes and phenotypes to estimate the performance metrics of comparator tools. For the binary trait scaling benchmark, we duplicated AoU EUR-like samples and subsampled the expanded cohort to 250,000, 500,000, 1,000,000, 1,500,000 and 2,000,000 samples. We measured WGR step 1 model fitting and chromosome 1 association testing separately. For association testing, we included variants with minor allele count >5. Across traits, we summed wall-clock times and reported the highest peak memory use of any job.

### empiROAR phenome-wide association analysis in All of Us CDRv9

We counted cases for each phecode v1.2 and phecodeX trait among participants in each of the six genetic similarity groups, and selected trait–group pairs for analysis if they met a threshold of more than 50 cases in that genetic similarity group. For WGR, we clustered phenotypes separately within each genetic similarity group according to overlap in the participants available for analysis. We clustered phecode v1.2 and phecodeX traits separately and grouped traits with the same sex-specific eligibility criteria. Phenotypes could share a WGR fit if no more than 5% of phenotype values required imputation for any trait in the cluster. Most traits met this criterion. For clusters containing at least four traits, we ran WGR in shared mode with up to 16 phenotypes per job. We fit the remaining traits independently, batching up to eight independent fits per job.

For binary trait GWAS, we used a score test with saddlepoint approximation (SPA)^36^ when the score-test P value was <0.05, reporting the score-test or SPA P value, as applicable. For variants with both MAC <100 and an expected minimum cell count <3 (calculated as MAF multiplied by the number of cases in the genetic similarity group), we reported the Fisher’s exact test P value. We performed fixed-effects inverse-variance-weighted meta-analysis when at least two genetic similarity groups contributed eligible results for a variant–trait pair. Each contributing group had to have at least five observations in every genotype-by-case-status cell. We excluded group-specific results for which Fisher’s exact test was the primary test from the meta-analysis.

On the AoU Researcher Workbench, we ran WGR on C4 and N4 high-memory spot instances and association testing with integrated meta-analysis on C4 and N4 high-CPU spot instances (Supplementary Fig. 42f). We divided association tests into jobs by chromosome and phenotype batch, adjusting the batch size for chromosome size and vCPU count to target similar runtimes. Before adjustment for chromosome size, we targeted approximately one phenotype per vCPU for phecodeX and two per vCPU for phecode v1.2 (Supplementary Fig. 42c–e).

#### Association filtering and locus discovery

For locus discovery and trait QC, we retained results with a non-missing P value and MAC > 20, using the total MAC across contributing groups for the meta-analysis. We retained results with an empiROAR error flag (error_kind) if they met these criteria. Because Fisher’s exact test does not adjust for covariates, we excluded results for which it was the primary test from both discovery and estimation of genomic inflation. For binary trait discoveries, we also required at least one observation in every genotype-by-case-status cell (min_cell_count ≥ 1).

We assessed each trait separately in each group and in the meta-analysis. A phecode analysis failed QC if it had fewer than 100 cases or if its genomic inflation factor (λ_GC_) was below 0.8 or above 2.0. We used the largest per-variant case count reported for that trait in the group, or the largest per-variant total across contributing groups for the meta-analysis. To calculate λ_GC_, we took the median P value across autosomal variants with MAF ≥ 5%, evaluated the χ^2^_1_ quantile at 1 − median P and divided by 0.4549. We used common variants because case–control imbalance can distort rare-variant statistics and the minimum cell count for contributing groups can inflate rare-variant λ_GC_ in the meta-analysis. As a further QC check, we examined genomic inflation across minor allele frequency bins and the number of genome-wide significant loci per trait in relation to effective sample size (Supplementary Fig. 49).

Within each trait and analysis, we ordered genome-wide significant variants (P < 5 × 10⁻^8^) by chromosome and position. We started a new locus when the gap between consecutive significant variants on the same chromosome exceeded 500 kb. We treated all significant variants in the major histocompatibility complex (chr6, 25–34 Mb, GRCh38) as one locus and selected the variant with the lowest P value in each locus as its lead. To compare groups, we pooled significant variants for each trait across the six groups and the meta-analysis, applied the same grouping rule, and recorded which analyses had a significant variant in each locus.

#### Selection of independent, high-quality binary traits for locus analysis

We pooled phecode v1.2 and phecodeX traits that passed QC in at least one group or in the meta-analysis. For each trait, we counted loci with a genome-wide significant association in at least one analysis that passed QC. Figure 5a reports the number of representative traits with at least one such locus.

We calculated the Pearson correlation (φ) between each pair of traits among participants on the final GWAS sample lists (including participants excluded from a trait’s controls), and then selected traits with pairwise |φ| < 0.707, prioritizing the summed number of loci with lead-variant MAF ≥1% and using the summed case count to break ties. Within groups of up to 200 correlated traits, we sought the combination with the largest summed number of these loci, requiring every selected pair to fall below the correlation cutoff.

#### Comparison with the All by All of Us CDRv8 Analysis

For the variant-level comparison in Extended Data Fig. 9, we matched traits from the independent CDRv9 phecodeX set described above to AxAoU CDRv8 summary statistics by phecodeX identifier.^34^ We compared the AFR-like, AMR-like and EUR-like groups and the cross-group meta-analysis. For variants with a usable result in both studies and P < 5 × 10⁻^8^ in either, we compared −log₁₀(P) values signed by the alternate-allele effect (Extended Data Fig. 9a). We also examined how often discoveries in our CDRv9 PheWAS met the same threshold or had P < 0.05 in AxAoU, accounting for effect direction and restricting the comparison to variants tested by AxAoU (Extended Data Fig. 9b).

For the locus comparison in Fig. 5e, we used the same trait-selection procedure, prioritizing traits by the number of loci in our CDRv9 PheWAS that met the expected allele-count criterion below and using case count to break ties. We compared the three genetic similarity groups separately. Within each group, we included traits with at least 100 cases in each study and a QC record with no genomic inflation flag in our analysis. Supplementary Data 2 (vs_AllbyAoU worksheet) lists the traits, groups, and case and control counts.

We combined the AxAoU exome and ACAF results, retaining the exome result when a variant appeared in both, and matched autosomal variants by chromosome, position, reference allele and alternate allele. Before forming loci, we required a result in both studies, CDRv9 MAC >100, a primary test in our CDRv9 PheWAS other than Fisher’s exact test, and MAF × case count ≥5 using each study’s own values. Within each trait and group, we pooled qualifying variants with P < 5 × 10⁻^8^ in either study. We started a new locus when consecutive discoveries on the same chromosome were more than 500 kb apart and treated the MHC (chr6:25–34 Mb, GRCh38) as one locus.

We counted a locus as shared when each study had a qualifying genome-wide significant variant in the region, regardless of which variant was significant or its effect direction. For a locus discovered by only one study, we looked up that study’s lowest-P variant in the other study. We counted the locus as nominally supported if the variant had P < 0.05 and the same alternate-allele effect direction. Otherwise, we counted it as specific to the discovering study. Because the AoU CDRv8 and CDRv9 releases share most of their participants, these comparisons measure agreement across releases.

#### Comparison with Pan-UK Biobank Analysis

To enable comparison of our CDRv9 PheWAS to loci discovered in the UKB, we used summary statistics provided by the Pan-UK Biobank study.^23^ We focused on phecode v1.2 traits for which multiple loci had been discovered in our CDRv9 PheWAS, or for which there was evidence of heritability in Pan-UK Biobank. Of the 1,326 phecode v1.2 traits in the Pan-UK Biobank manifest, 103 had an eligible EUR phenotype QC status (38 PASS and 65 not_EUR_plus_1). Of these, 102 had at least one genome-wide significant locus in either study in the EUR or meta-analysis comparison. For this initial screen, we counted loci separately for each trait, study and analysis. On each chromosome, we selected the variant with the lowest P value, grouped all genome-wide significant variants (P < 5 × 10⁻^8^) within 500 kb on either side of it, and repeated this procedure with the remaining significant variants. We selected 84 traits with at least 5 loci in our six-group CDRv9 meta-analysis, or a Pan-UK Biobank EUR liability-scale SNP heritability estimate ≥0.10. 19 traits met the locus criterion alone, 25 met the heritability criterion alone and 40 met both.

For all 84 traits, we compared associations between our empiROAR CDRv9 PheWAS and the Pan-UK Biobank analysis within the EUR-like genetic similarity group and European-ancestry (EUR) group, respectively. For 76 traits, we also compared our inverse-variance-weighted meta-analysis with the Pan-UK Biobank meta-analysis across ancestry groups passing QC. When the latter was unavailable, we used the Pan-UK Biobank all-ancestry estimate. Because the Pan-UK Biobank imputed panel contained fewer variants than our sequencing data, we restricted the comparison to autosomal variants with a P value and effect estimate in both studies. We lifted Pan-UK Biobank coordinates from GRCh37 to GRCh38 and matched variants by chromosome, position, reference allele and alternate allele. For otherwise unmatched non-palindromic SNPs with the alleles in reverse order, we aligned the Pan-UK Biobank result to the CDRv9 alternate allele by reversing the sign of the effect and replacing each allele frequency with 1 minus its value. For indels and palindromic SNPs, we required an exact allele match.

As in the AxAoU comparison, we applied the variant filters before defining regions. We required CDRv9 MAC >100 and excluded Fisher’s exact test results, results flagged with a test error in our CDRv9 PheWAS and Pan-UK Biobank results flagged low_confidence_EUR. For each variant, we required MAF × case count ≥5 in each study, calculated using that study’s own MAF and case count. We obtained CDRv9 MAF from allele counts and calculated Pan-UK Biobank MAF from case and control allele frequencies weighted by their respective sample counts. We excluded variants with insufficient information to evaluate this criterion.

For each trait, we pooled eligible variants that were genome-wide significant in either study, separately for the EUR and meta-analysis comparisons. We grouped these variants into regions using the same methods as for comparison to AxAoU. We counted a region as shared if each study identified a genome-wide significant variant within it, regardless of whether the variants or their effect directions agreed. For regions identified by only one study, we examined the lead variant (lowest P) in the other study. We counted the region as nominally supported if that variant had P < 0.05 and the same direction of effect, otherwise classifying the case as unique to one study. We counted each region once per trait and calculated percentages across all trait–region pairs in the corresponding comparison (Fig. 5f). These percentages describe regional co-discovery and nominal support for the exact lead variant.

## Extended Data

**Extended Data Table 1.**
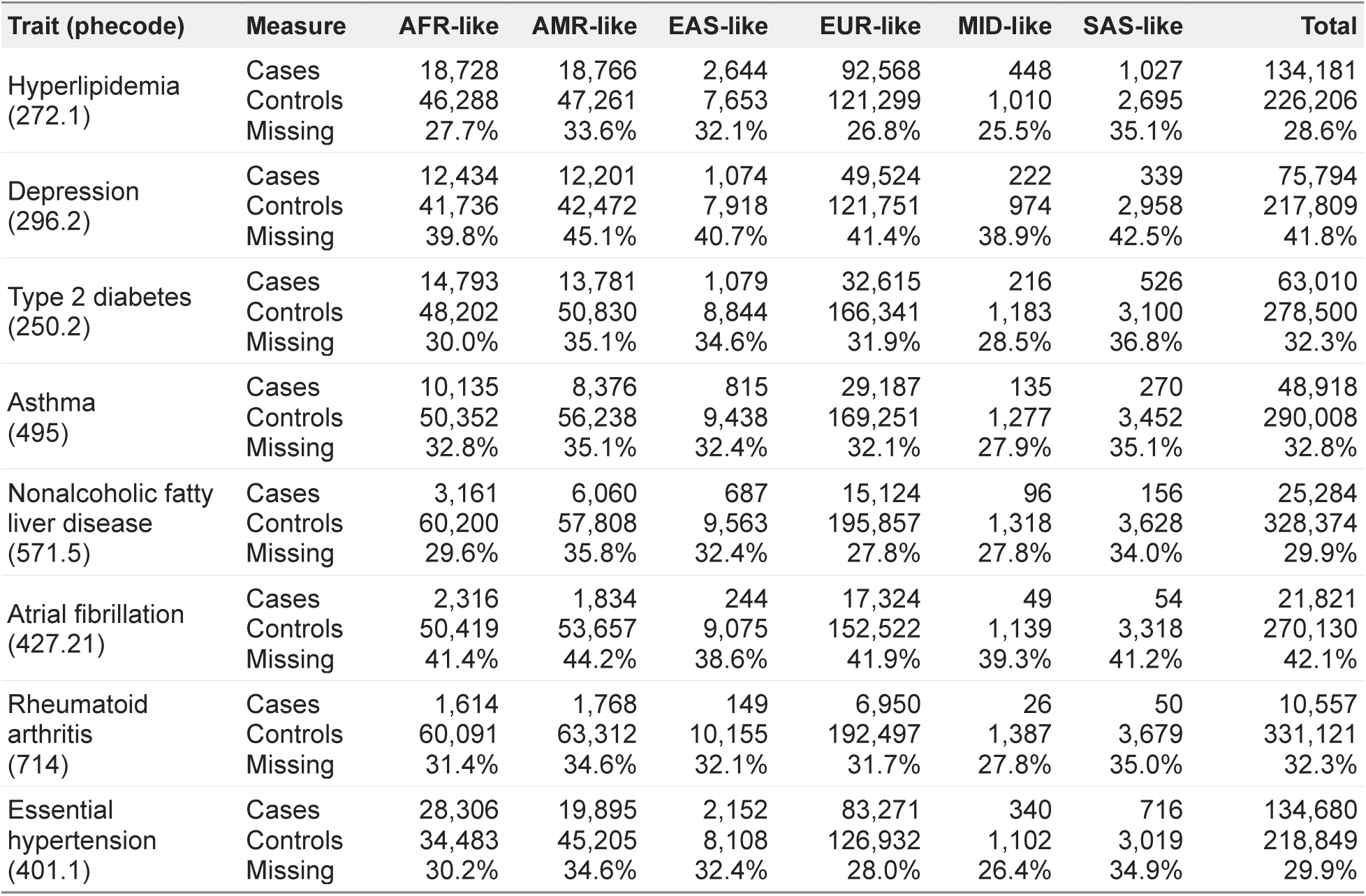
Binary traits used in the All of Us CDRv9 WGS benchmarks. Cases and controls are shown for each phecode v1.2 trait within each genetic similarity group and across all six groups. The “Missing” row gives the percentage of participants with a missing phenotype or a trait-specific exclusion.

| **Trait (phecode)** | **Measure** | **AFR-like** | **AMR-like** | **EAS-like** | **EUR-like** | **MID-like** | **SAS-like** | **Total** |
|---|---|---|---|---|---|---|---|---|
| Hyperlipidemia<br>(272.1) | Cases | 18,728 | 18,766 | 2,644 | 92,568 | 448 | 1,027 | 134,181 |
|  | Controls | 46,288 | 47,261 | 7,653 | 121,299 | 1,010 | 2,695 | 226,206 |
|  | Missing | 27.7% | 33.6% | 32.1% | 26.8% | 25.5% | 35.1% | 28.6% |
| Depression<br>(296.2) | Cases | 12,434 | 12,201 | 1,074 | 49,524 | 222 | 339 | 75,794 |
|  | Controls | 41,736 | 42,472 | 7,918 | 121,751 | 974 | 2,958 | 217,809 |
|  | Missing | 39.8% | 45.1% | 40.7% | 41.4% | 38.9% | 42.5% | 41.8% |
| Type 2 diabetes<br>(250.2) | Cases | 14,793 | 13,781 | 1,079 | 32,615 | 216 | 526 | 63,010 |
|  | Controls | 48,202 | 50,830 | 8,844 | 166,341 | 1,183 | 3,100 | 278,500 |
|  | Missing | 30.0% | 35.1% | 34.6% | 31.9% | 28.5% | 36.8% | 32.3% |
| Asthma<br>(495) | Cases | 10,135 | 8,376 | 815 | 29,187 | 135 | 270 | 48,918 |
|  | Controls | 50,352 | 56,238 | 9,438 | 169,251 | 1,277 | 3,452 | 290,008 |
|  | Missing | 32.8% | 35.1% | 32.4% | 32.1% | 27.9% | 35.1% | 32.8% |
| Nonalcoholic fatty liver disease<br>(571.5) | Cases | 3,161 | 6,060 | 687 | 15,124 | 96 | 156 | 25,284 |
|  | Controls | 60,200 | 57,808 | 9,563 | 195,857 | 1,318 | 3,628 | 328,374 |
|  | Missing | 29.6% | 35.8% | 32.4% | 27.8% | 27.8% | 34.0% | 29.9% |
| Atrial fibrillation<br>(427.21) | Cases | 2,316 | 1,834 | 244 | 17,324 | 49 | 54 | 21,821 |
|  | Controls | 50,419 | 53,657 | 9,075 | 152,522 | 1,139 | 3,318 | 270,130 |
|  | Missing | 41.4% | 44.2% | 38.6% | 41.9% | 39.3% | 41.2% | 42.1% |
| Rheumatoid arthritis<br>(714) | Cases | 1,614 | 1,768 | 149 | 6,950 | 26 | 50 | 10,557 |
|  | Controls | 60,091 | 63,312 | 10,155 | 192,497 | 1,387 | 3,679 | 331,121 |
|  | Missing | 31.4% | 34.6% | 32.1% | 31.7% | 27.8% | 35.0% | 32.3% |
| Essential hypertension<br>(401.1) | Cases | 28,306 | 19,895 | 2,152 | 83,271 | 340 | 716 | 134,680 |
|  | Controls | 34,483 | 45,205 | 8,108 | 126,932 | 1,102 | 3,019 | 218,849 |
|  | Missing | 30.2% | 34.6% | 32.4% | 28.0% | 26.4% | 34.9% | 29.9% |

**Extended Data Table 2.** Quantitative traits used in the All of Us CDRv9 GWAS benchmarks. For each of the eight traits, cells give the number of participants with a measurement and the percentage missing within each genetic similarity group and across all groups.

| **Trait** | **AFR-like** | **AMR-like** | **EAS-like** | **EUR-like** | **MID-like** | **SAS-like** | **Total** |
|---|---|---|---|---|---|---|---|
| Height | 89,094<br>(1.0%) | 95,980<br>(3.5%) | 14,618<br>(3.6%) | 284,970<br>(2.4%) | 1,919<br>(2.0%) | 5,536<br>(3.5%) | 492,117<br>(2.4%) |
| BMI | 88,095<br>(2.1%) | 92,252<br>(7.3%) | 14,372<br>(5.2%) | 277,255<br>(5.1%) | 1,888<br>(3.6%) | 5,482<br>(4.4%) | 479,344<br>(5.0%) |
| Creatinine | 35,469<br>(60.6%) | 44,945<br>(54.8%) | 6,625<br>(56.3%) | 172,583<br>(40.9%) | 999<br>(49.0%) | 2,363<br>(58.8%) | 262,984<br>(47.9%) |
| Mean corpuscular volume | 34,502<br>(61.7%) | 42,682<br>(57.1%) | 6,247<br>(58.8%) | 162,805<br>(44.3%) | 948<br>(51.6%) | 2,290<br>(60.1%) | 249,474<br>(50.5%) |
| HDL cholesterol | 26,683<br>(70.3%) | 28,704<br>(71.2%) | 5,620<br>(62.9%) | 137,019<br>(53.1%) | 811<br>(58.6%) | 2,099<br>(63.4%) | 200,936<br>(60.2%) |
| Total bilirubin | 32,588<br>(63.8%) | 41,764<br>(58.0%) | 5,876<br>(61.3%) | 160,176<br>(45.2%) | 892<br>(54.4%) | 2,176<br>(62.1%) | 243,472<br>(51.7%) |
| Triglycerides | 27,066<br>(69.9%) | 29,422<br>(70.4%) | 5,650<br>(62.8%) | 138,590<br>(52.6%) | 821<br>(58.1%) | 2,126<br>(62.9%) | 203,675<br>(59.6%) |
| Phosphate | 12,160<br>(86.5%) | 12,512<br>(87.4%) | 1,293<br>(91.5%) | 53,794<br>(81.6%) | 258<br>(86.8%) | 403<br>(93.0%) | 80,420<br>(84.1%) |

**Extended Data Table 3.** All of Us CDRv9 WGS benchmark variants. Counts are for variants with a minor allele count (MAC) greater than five and genotype missingness below 1% within each genetic similarity group. “Only in this group” counts variants that met both thresholds in that group alone. The sum over groups counts a variant once for each group in which it was tested. The union counts each variant once across all six groups. See Methods for construction of the whole-genome and exome variant sets.

|  | **Whole genome (MAC > 5)** |  | **Exome (MAC > 5)** |  |
| **Genetic similarity group** | **Variants** | **Only in this group** | **Variants** | **Only in this group** |
|---|---|---|---|---|
| EUR-like | 52,362,014 | 7,213,642 | 6,052,293 | 3,634,045 |
| AFR-like | 52,527,675 | 4,218,791 | 3,684,171 | 1,607,568 |
| AMR-like | 56,089,551 | 3,866,011 | 3,693,667 | 1,297,057 |
| EAS-like | 23,841,638 | 1,277,390 | 1,149,664 | 432,603 |
| SAS-like | 16,990,502 | 388,705 | 645,380 | 154,323 |
| MID-like | 20,041,978 | 36,566 | 502,150 | 6,470 |
| **Across groups** |  |  |  |  |
| Sum over groups (tests per trait) | 221,853,358 |  | 15,727,325 |  |
| In all six groups | 11,615,217 |  | 258,499 |  |
| Unique variants (union of the six) | 71,898,134 |  | 10,074,182 |  |

**Extended Data Figure 1.**
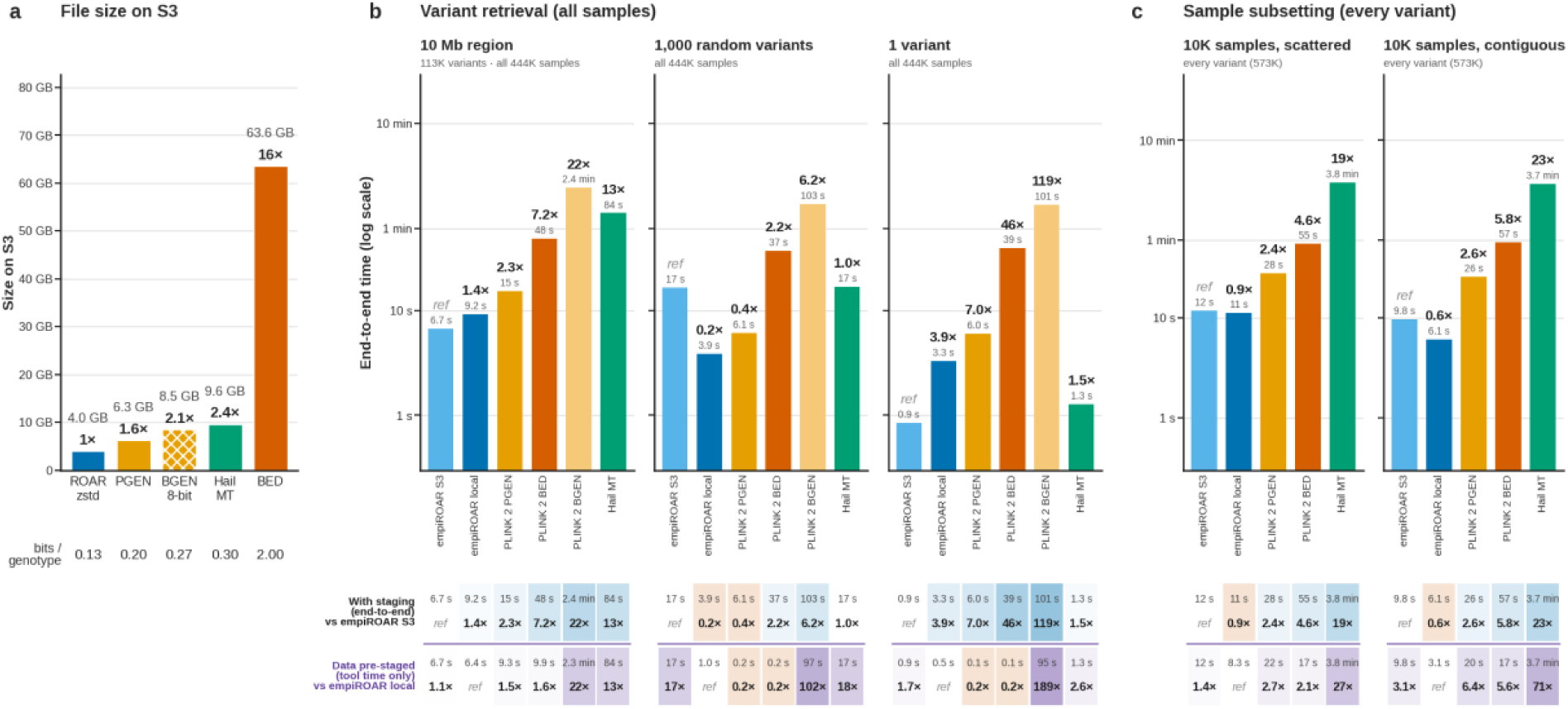
Storage and retrieval of biobank-scale genotypes from cloud storage. **(a)** Storage on S3 for 572,712 chromosome 22 variants in 444,000 simulated participants, in GB and bits per genotype. **(b)** Time to retrieve and write a 10-Mb region (113,000 variants), 1,000 random variants, or one variant across all samples. **(c)** Time to extract all variants for 10,000 scattered or contiguous samples. Bars include staging where required. Rows below compare end-to-end time with streaming empiROAR and tool runtime with local empiROAR.

**Extended Data Figure 2.**
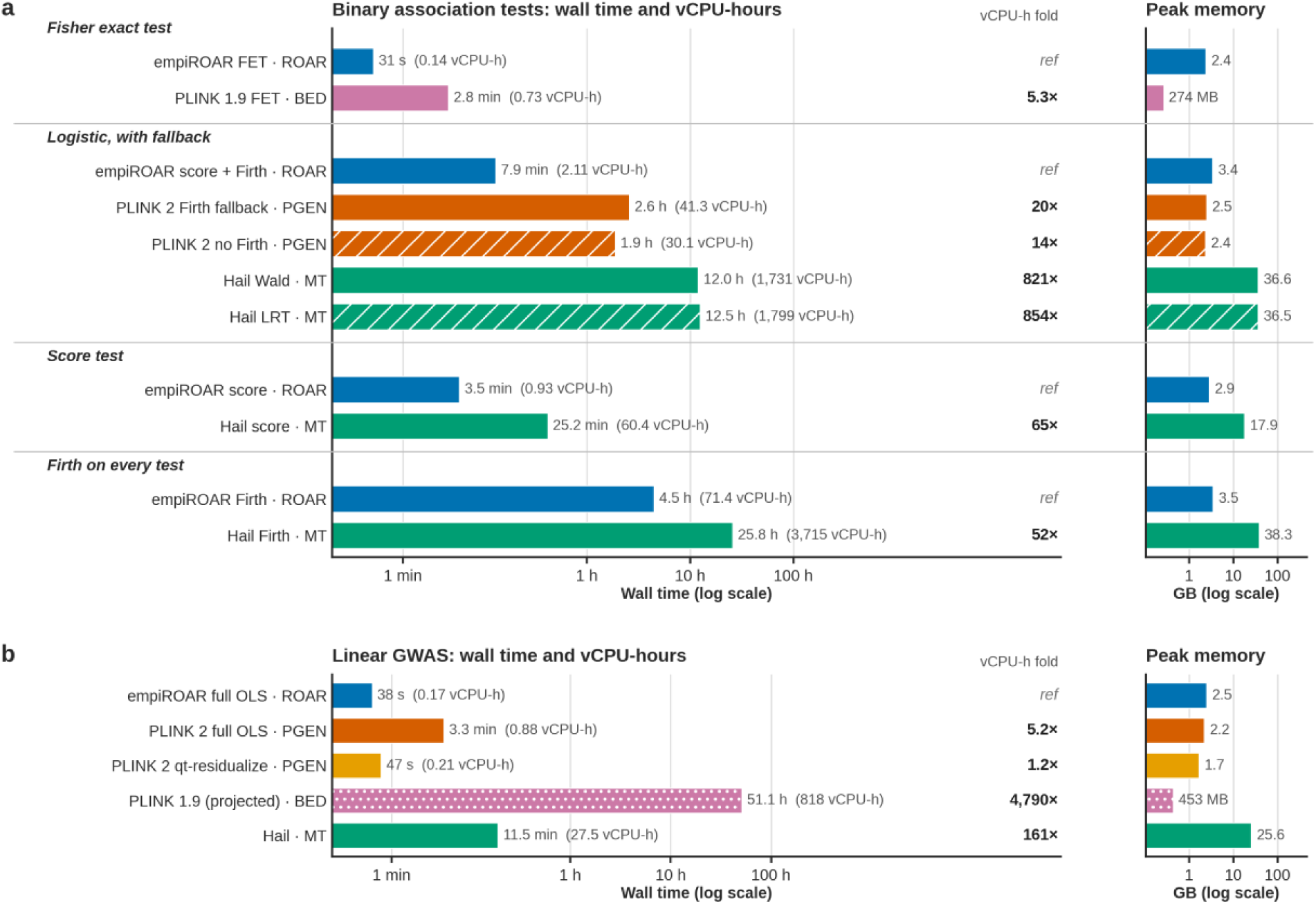
Runtime and resource use of association tests in a simulated cohort. We tested 434,113 chromosome 22 variants with minor allele count >5 in 444,000 participants, using eight binary and eight quantitative traits and adjusting for 10 principal components. **(a)** Wall time, vCPU-hours, and peak memory for binary trait tests in empiROAR, PLINK, and Hail. Rows distinguish Fisher’s exact tests, the empiROAR and PLINK 2 fallback workflows, score tests, and Firth regression applied to every variant. **(b)** Corresponding measures for quantitative-trait linear regression. Fold differences are based on vCPU-hours relative to the indicated empiROAR run. For full linear regression, empiROAR calculated P values using the normal distribution, whereas PLINK and Hail used Student’s t distribution. Hail used 144 vCPUs across nine nodes, with memory reported for the busiest worker. Other tools used one 16-vCPU node. The PLINK 1.9 linear-regression runtime was projected from 5,000 variants due to the long runtime.

**Extended Data Figure 3.**
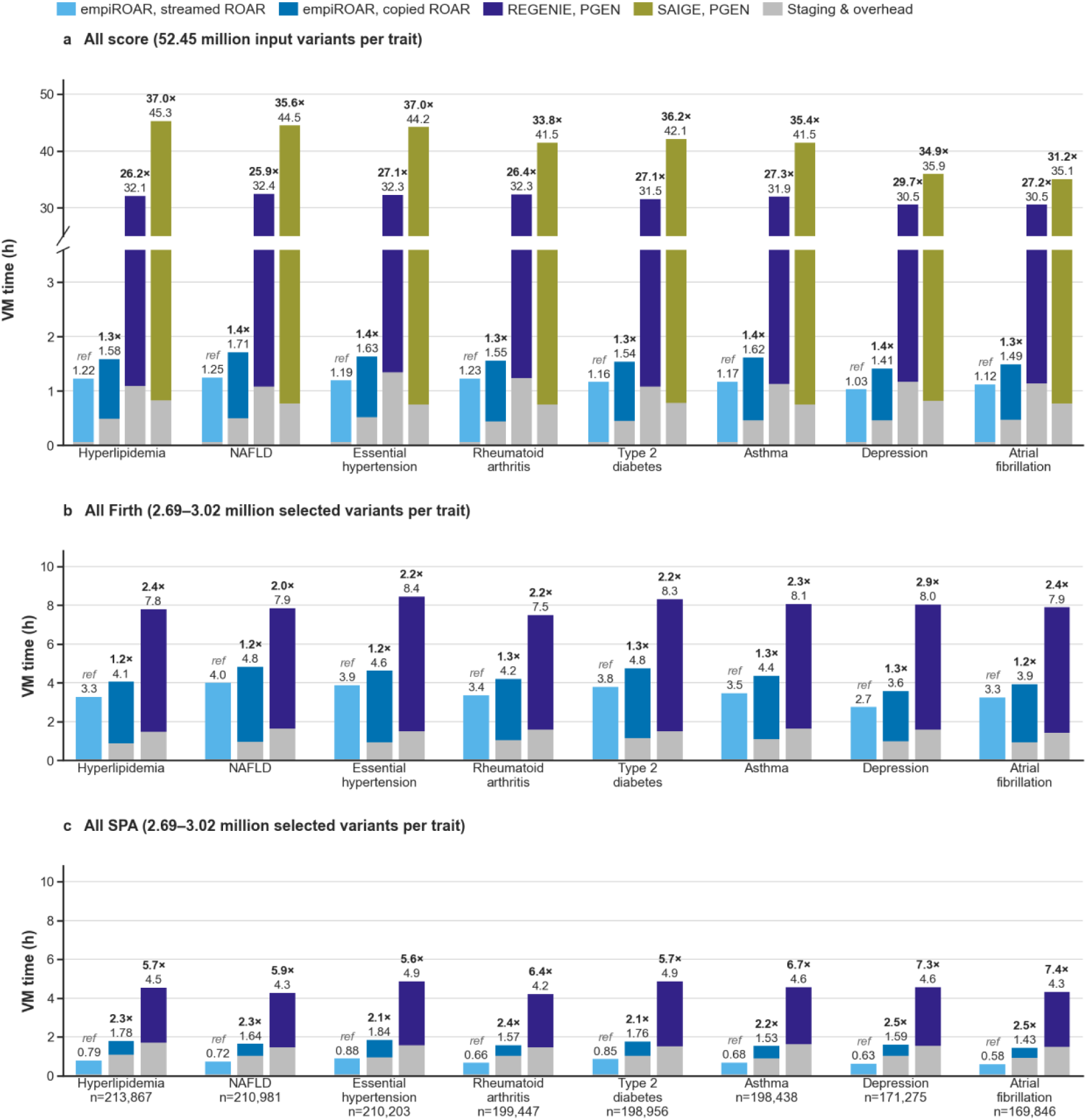
Genome-wide runtime of individual association tests in EUR-like participants. We analyzed eight binary traits separately across the 22 autosomes in EUR-like participants (MAC > 5). Panel c gives the total number of cases and controls for each trait (Extended Data Table 1). **(a)** Score testing across 52.45 million input variants per trait. **(b,c)** Firth regression and SPA, respectively, on the same 2.69–3.02 million selected variants within each trait. Bars show total VM-hours for empiROAR with streamed or copied ROAR input, REGENIE with PGEN input and, in panel a, SAIGE with PGEN input. Gray indicates staging and other job overhead. Multipliers are relative to streamed empiROAR for the same trait and test.

**Extended Data Figure 4.**
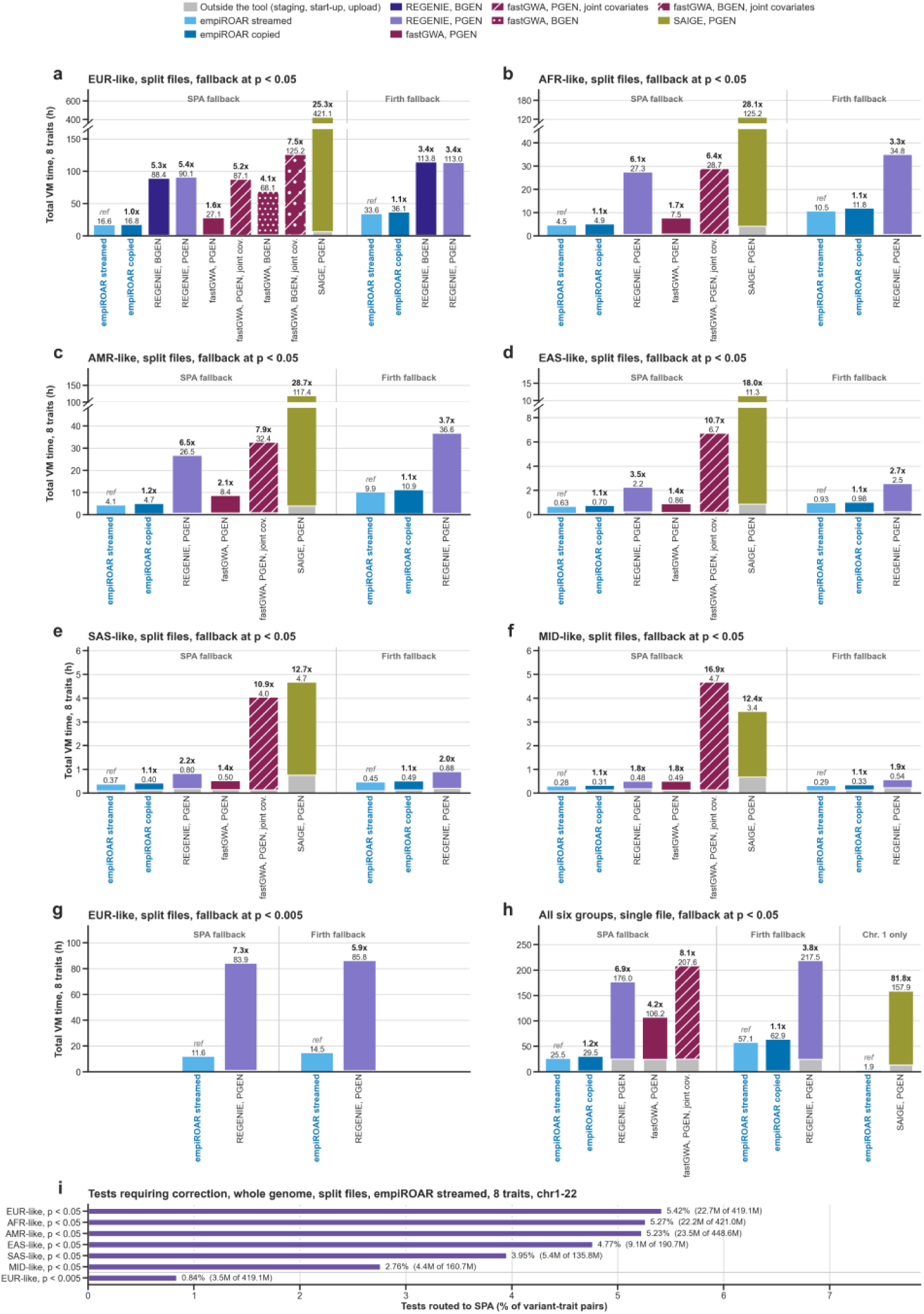
Runtime of genome-wide association testing across genetic similarity groups. We tested eight binary traits genome-wide. **(a–f)** Group-specific genotype files for EUR-like, AFR-like, AMR-like, EAS-like, SAS-like and MID-like participants, respectively, with SPA or Firth fallback at *P* < 0.05. **(g)** EUR-like participants with the lower fallback threshold (*P* < 0.005). **(h)** All six groups analyzed using a single cohort file at *P* < 0.05. Bars show total VM-hours, including staging and other job overhead in gray. Multipliers are relative to streamed empiROAR for the matched comparison. Comparisons labeled “Chr. 1 only” show chromosome 1 for both empiROAR and SAIGE. **(i)** Percentage of variant–trait pairs routed to SPA across 22 autosomes with streamed empiROAR and split files, by group at *P* < 0.05 and for EUR-like participants at *P* < 0.005.

**Extended Data Figure 5.**
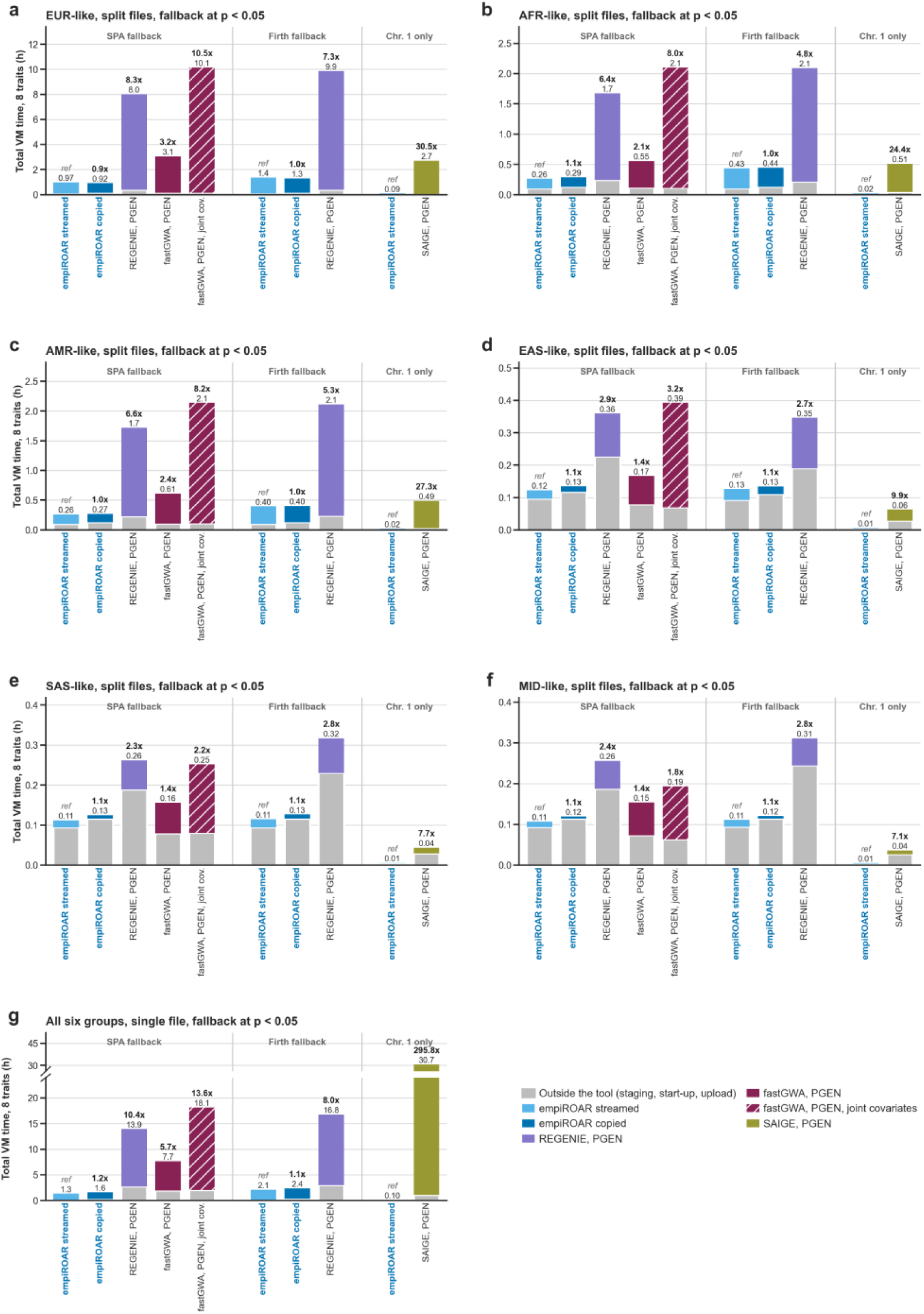
Runtime of exome-wide association testing across genetic similarity groups. We tested eight binary traits exome-wide. **(a–f)** Group-specific genotype files for EUR-like, AFR-like, AMR-like, EAS-like, SAS-like and MID-like participants, respectively, with SPA or Firth fallback at *P* < 0.05. **(g)** All six groups analyzed using a single cohort file at *P* < 0.05. Bars show total VM-hours, including staging and other job overhead in gray. Multipliers are relative to streamed empiROAR for the matched comparison. Comparisons labeled “Chr. 1 only” show chromosome 1 for both empiROAR and SAIGE.

**Extended Data Figure 6.**
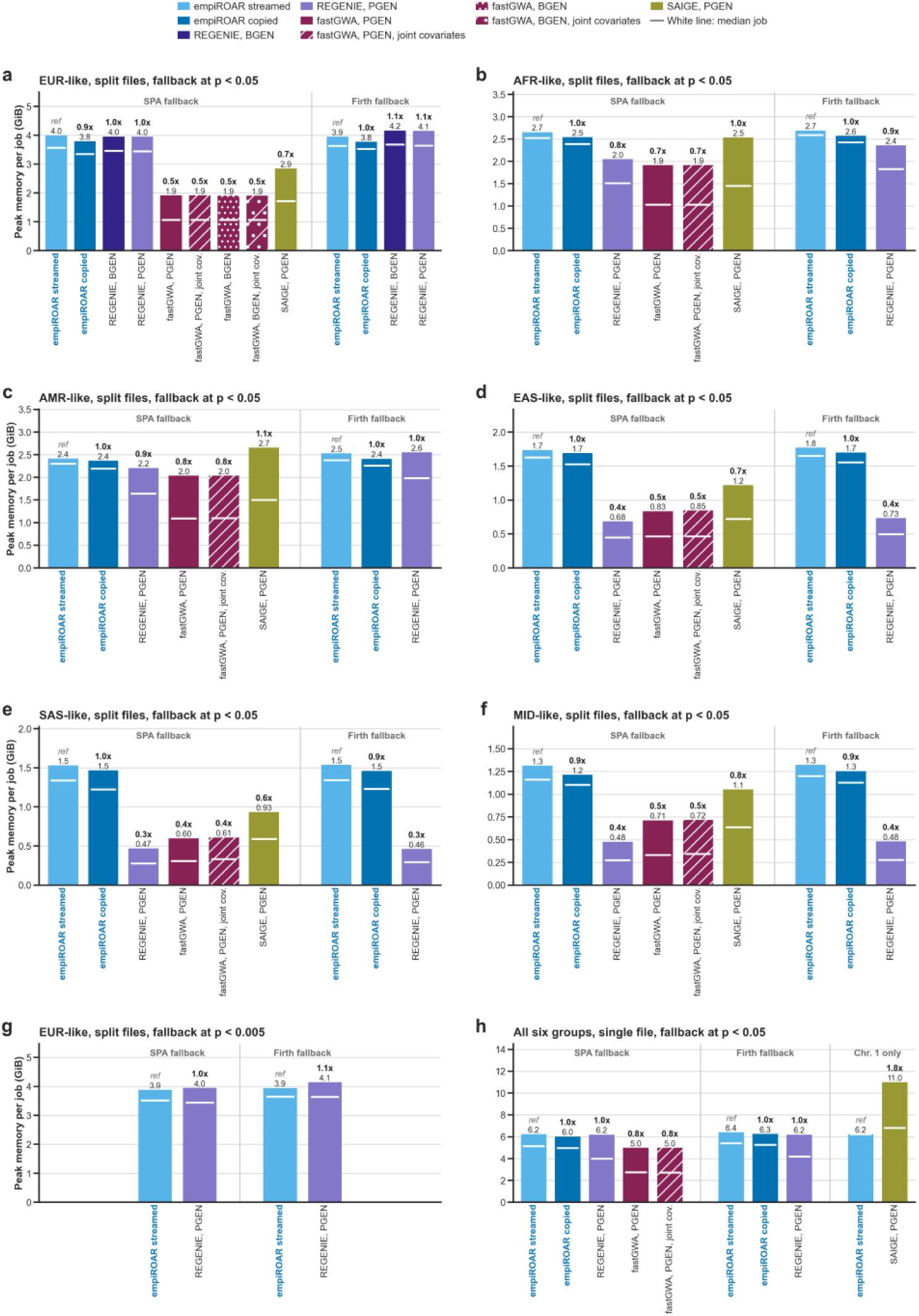
Memory use of genome-wide association testing across genetic similarity groups. We tested eight binary traits genome-wide. **(a–f)** Group-specific genotype files for EUR-like, AFR-like, AMR-like, EAS-like, SAS-like and MID-like participants, respectively, with SPA or Firth fallback at *P* < 0.05. **(g)** EUR-like participants with the lower fallback threshold (*P* < 0.005). **(h)** All six groups analyzed using a single cohort file at *P* < 0.05. Bars show the maximum per-job peak memory (GiB). White lines mark the median per-job peak. Multipliers are relative to streamed empiROAR for the matched comparison. Comparisons labeled “Chr. 1 only” show chromosome 1 for both empiROAR and SAIGE.

**Extended Data Figure 7.**
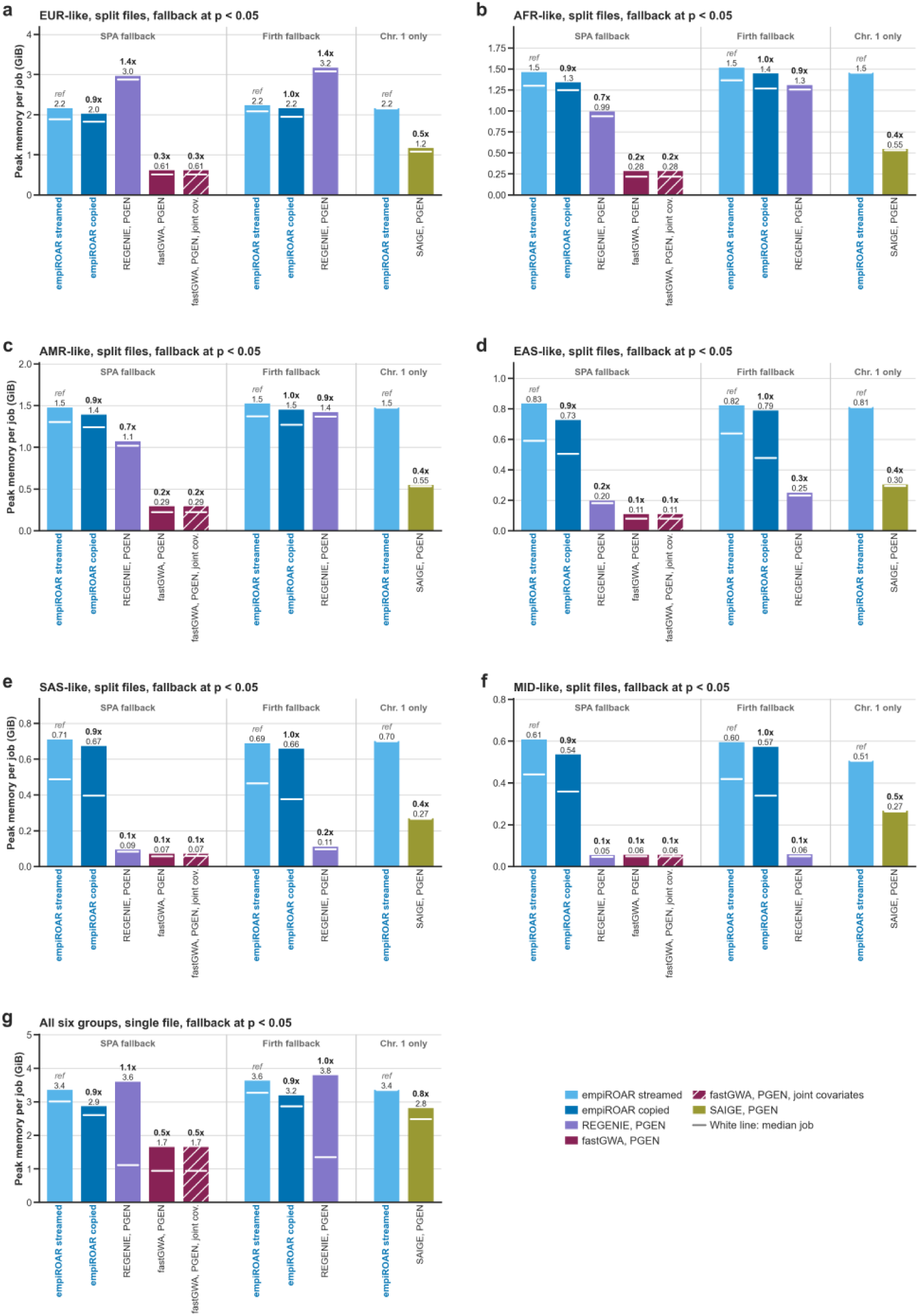
Memory use of exome-wide association testing across genetic similarity groups. We tested eight binary traits exome-wide. **(a–f)** Group-specific genotype files for EUR-like, AFR-like, AMR-like, EAS-like, SAS-like and MID-like participants, respectively, with SPA or Firth fallback at *P* < 0.05. **(g)** All six groups analyzed using a single cohort file at *P* < 0.05. Bars show the maximum per-job peak memory (GiB). White lines mark the median per-job peak. Multipliers are relative to streamed empiROAR for the matched comparison. Comparisons labeled “Chr. 1 only” show chromosome 1 for both empiROAR and SAIGE.

**Extended Data Figure 8.**
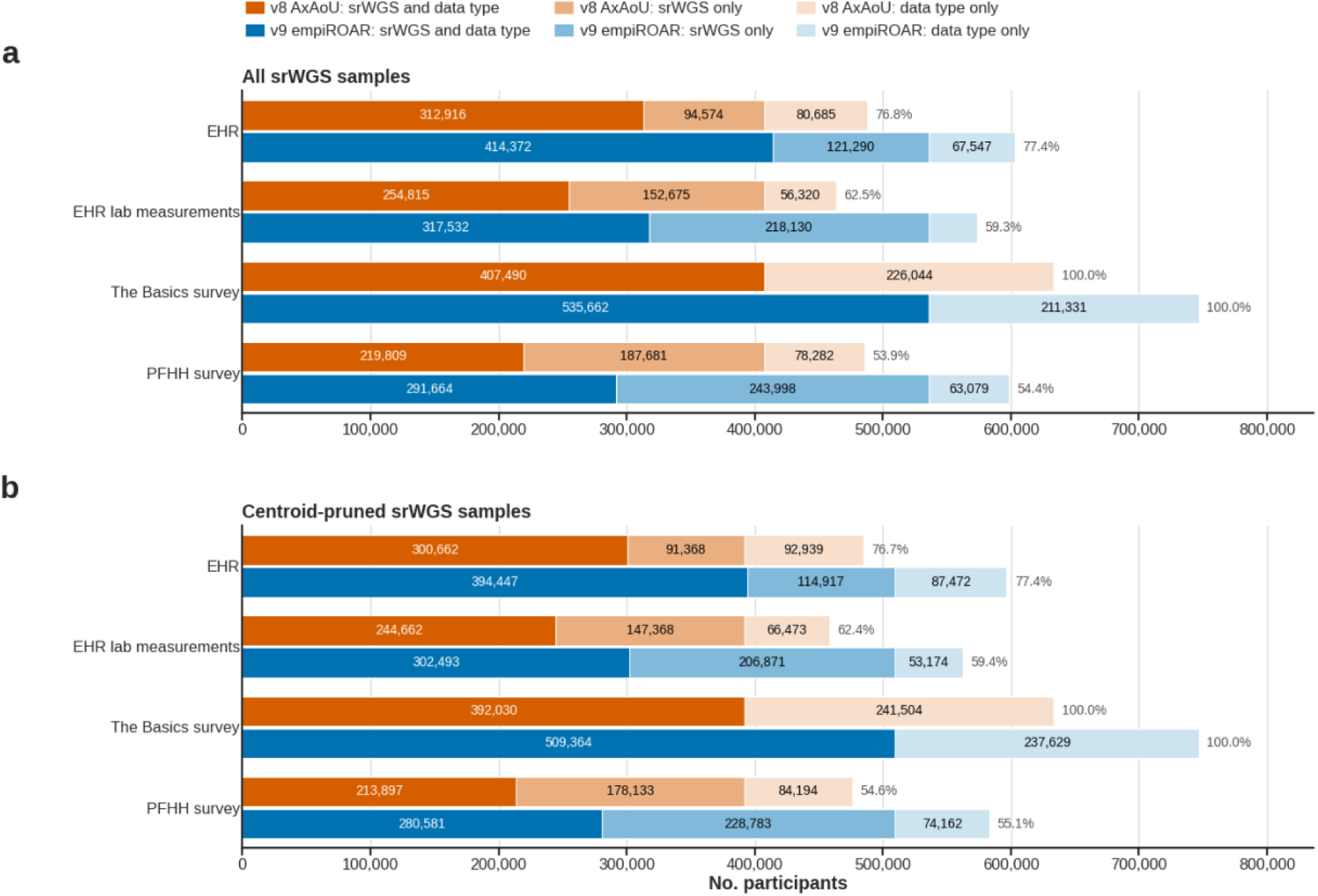
Availability of sequencing and phenotype data in All of Us CDRv8 and CDRv9. Overlap of short-read whole-genome sequencing (srWGS) with electronic health records (EHR), EHR laboratory measurements, The Basics survey, and the Personal and Family Health History survey. We show data from all participants with WGS (a) and participants retained after pruning (b).

**Extended Data Figure 9.**
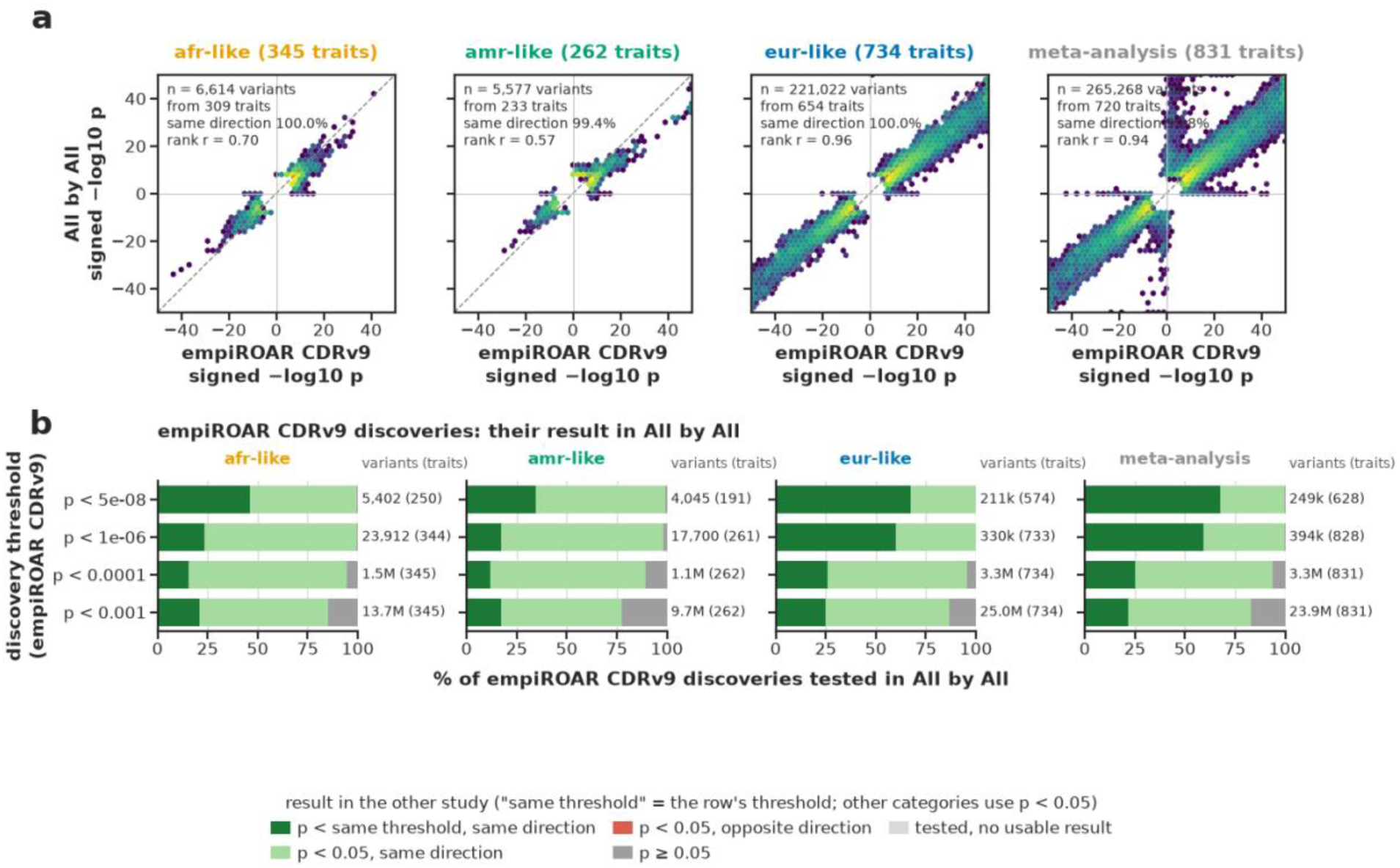
Concordance of phecodeX associations between empiROAR CDRv9 and All by All of Us CDRv8. We compared 345 traits in the AFR-like group, 262 in the AMR-like group, 734 in the EUR-like group and 831 in the cross-group meta-analysis. Most CDRv8 participants were also included in CDRv9. **a,** Signed −log₁₀(*P*) values for variant–trait pairs that reached genome-wide significance (*P* < 5 × 10⁻^8^) in either study and had a usable P value and effect estimate in both. The sign indicates the direction of the alternate-allele effect. Hexagon color indicates the number of pairs on a log scale. The dashed diagonal marks agreement between empiROAR CDRv9 (horizontal axis) and AxAoU CDRv8 (vertical axis). Values are capped at ±50 for display. Annotations give the number of pairs plotted, the number of contributing traits, the percentage of pairs with the same effect direction and Spearman’s rank correlation calculated before capping. **b,** AxAoU results for variant–trait pairs that met each indicated P value threshold in empiROAR and were also tested in AxAoU. empiROAR discoveries required a minor allele count >20 and excluded Fisher’s exact tests. Dark green indicates pairs that met the same threshold in AxAoU with the same effect direction. Light green indicates the remaining same-direction pairs with *P* < 0.05 in AxAoU. Other segments show opposite-direction effects with *P* < 0.05, results with *P* ≥ 0.05 and pairs tested without a usable result. Labels beside each bar give the number of variant–trait pairs and, in parentheses, the number of contributing traits.

**Extended Data Figure 10.**
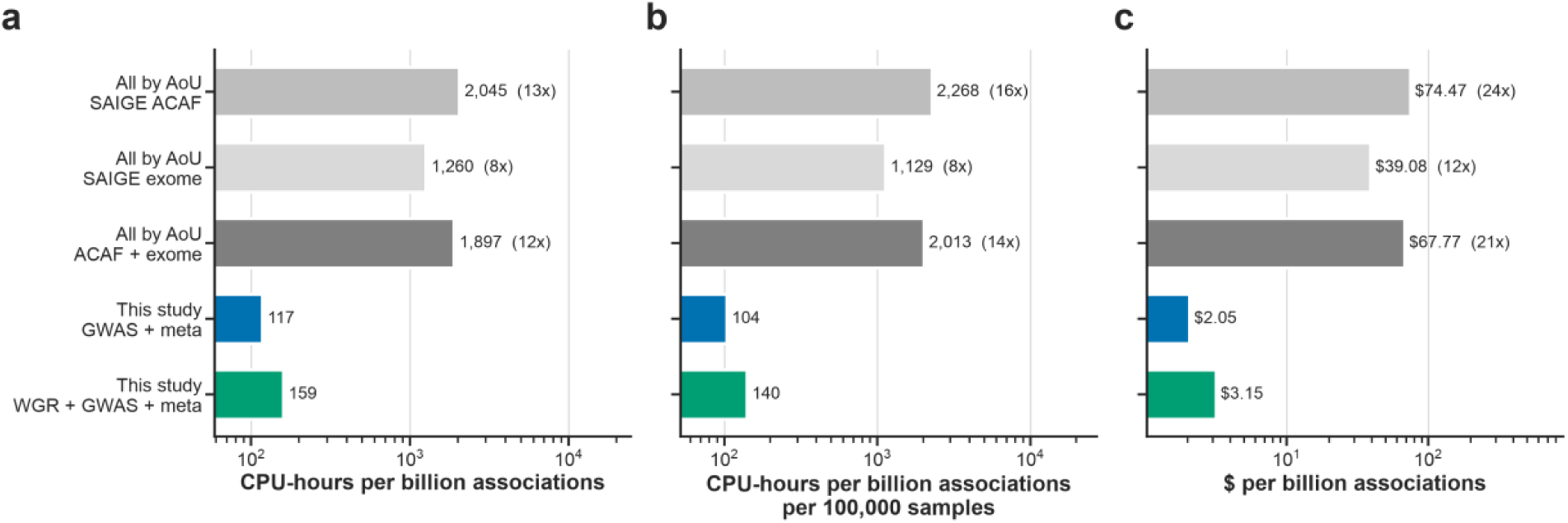
Compute use and cost per billion associations in the All of Us phenome-wide analyses. **(a)** CPU-hours per billion associations in the empiROAR CDRv9 analysis and the published All by All of Us CDRv8 Hail–SAIGE analysis. **(b)** CPU-hours per billion associations normalized to 100,000 participants. **(c)** US dollars per billion associations, using reported CDRv8 expenditure and CDRv9 job runtimes at spot prices. CDRv8 estimates are shown for the allele count/allele frequency (ACAF) and exome variant sets separately and combined. CDRv9 estimates are shown for GWAS with meta-analysis alone and with step 1 whole-genome regression included. CDRv9 rates use the 924.6 billion group-specific results recorded in the job logs as their denominator. Fold differences compare CDRv8 with the full CDRv9 workflow. Both studies used spot instances.

## Data Availability

The *All of Us* Research Program’s Controlled Tier Dataset v9 (C2025Q4R6) is available to authorized users through the [Researcher Workbench](https://workbench.researchallofus.org). Instructions for accessing the summary statistics from our All of Us CDRv9 phenome-wide association analysis are available at https://empiroar.io/data. Summary statistics from the All by All of Us CDRv8 analysis and the Pan-UK Biobank, used for comparison, were obtained from those studies’ public releases (Methods).

## Code Availability

empiROAR source code, documentation and example workflows are available at https://github.com/empirico-oss/empiroar under the MIT license.

## Acknowledgments

We gratefully acknowledge the *All of Us* participants whose contributions made this research possible. We also thank the National Institutes of Health’s [*All of Us* Research Program](https://allofus.nih.gov) for making the participant data used in this study available.

## Author Contributions

D.J. led the study design, conducted the *All of Us* analyses, contributed to benchmarking, performed software quality control and wrote the manuscript. B.C. conceived and implemented the ROAR genotype format and led the design of empiROAR’s software architecture with Z.R. B.C. and D.J. jointly developed and implemented empiROAR’s algorithms and statistical methods. R.A. led benchmarking across all tools, contributed to empiROAR development, performed software quality control, conducted the *All of Us* analyses and wrote the manuscript. E.B. assisted with benchmarking, performed quality control on the *All of Us* analyses and wrote the manuscript. Z.R. developed the Python API for running empiROAR workflows locally and in the cloud. Z.R. and G.S. implemented automated testing and engineered empiROAR for production use at scale on cloud platforms. N.K. processed the *All of Us* phenotypic data. G.M. contributed to study design and quality control analysis, interpreted the results and wrote the manuscript. S.B. wrote the manuscript. B.C. and O.G. jointly supervised the work and wrote the manuscript. All authors reviewed and approved the final manuscript.

## Ethics Statement

This study used data from the All of Us Research Program. All participants provided informed consent, and the program’s protocol is overseen by the All of Us Institutional Review Board. Analyses of de-identified data were performed on the Controlled Tier of the All of Us Researcher Workbench under the program’s Data Use and Registration Agreement.

## Correspondence

Correspondence and requests for materials should be addressed to David Jakubosky.

