## Supplemental Information for "empiROAR: a next-generation toolkit for biobank-scale genetic studies"

### Supplementary Information

#### Supplementary notes


Note 1. The empiROAR GWAS framework and comparison with REGENIE ... 3
Note 2. Linkage disequilibrium from hard-call genotypes ... 8
Note 3. Interchromosomal linkage disequilibrium in the EAS-like genetic similarity group ... 14
Note 4. Evaluation of excess relatedness in the AMR-like and EAS-like GRMs ... 15
Note 5. Comparison with AxAoU and computational projections ... 17
Note 6. Simulation of benchmark phenotypes ... 19
Note 7. Variation in association strength between CDRv8 and CDRv9 ... 20


#### Supplementary tables


Table 1. All of Us sample quality control by genetic similarity group ... 21
Table 2. Array marker selection for whole-genome regression ... 22
Table 3. Sparse genetic relationship matrices by genetic similarity group ... 23
Table 4. Software versions used in benchmarking ... 24
Table 5. Marker counts for polygenic prediction and sparse relationship matrices ... 25
Table 6. Parameters for simulated binary and quantitative traits ... 26
Table 7. Association test counts in the All of Us CDRv9 PheWAS ... 27
Table 8. Genome-wide runtime and memory use for eight binary traits ... 29
Table 9. Genome-wide runtime and memory use for eight quantitative traits ... 30
Table 10. Interchromosomal LD in the whole-genome regression marker panels ... 31
Table 11. Commands used to benchmark general genetic analyses ... 32
Table 12. Commands used to benchmark association tests in simulated data ... 34
Table 13. TCF7L2 association with type 2 diabetes across All of Us releases ... 38
Table 14. SLC2A9 association with gout across All of Us releases ... 39


#### Supplementary figures


Figure 1. Genetic analysis capabilities of empiROAR and other toolkits ... 40
Figure 2. Conventional workflow for multi-ancestry GWAS and meta-analysis ... 41
Figure 3. Effect of sample order on QC and genotype retrieval ... 42
Figure 4. Peak memory use during QC of contiguous and scattered samples ... 43
Figure 5. Variant QC across multiple sample sets in a single pass ... 44
Figure 6. Peak memory use during GWAS preparation ... 45
Figure 7. Sample quality control in the All of Us cohort ... 46
Figure 8. Centroid-based sample filtering in the AFR-like group ... 47
Figure 9. Centroid-based sample filtering in the AMR-like group ... 48
Figure 10. Centroid-based sample filtering in the EAS-like group ... 49
Figure 11. Centroid-based sample filtering in the EUR-like group ... 50
Figure 12. Centroid-based sample filtering in the MID-like group ... 51
Figure 13. Centroid-based sample filtering in the SAS-like group ... 52
Figure 14. Effect of PC-associated marker filtering on AMR-like and EAS-like relatedness estimates ... 53
Figure 15. Interchromosomal LD across six genetic similarity groups ... 54
Figure 16. Interchromosomal LD and genetic structure in the EAS-like group ... 55
Figure 17. Single-trait and batched whole-genome regression for binary traits ... 56

Figure 18. Step 1 runtime and peak memory for binary traits ... 57
Figure 19. Single-trait and batched whole-genome regression for quantitative traits ... 58
Figure 20. Step 1 runtime and peak memory for quantitative traits ... 59
Figure 21. Agreement of binary-trait WGR predictions across fitting modes and groups ... 60
Figure 22. Agreement of quantitative-trait WGR predictions across fitting modes and groups ... 62
Figure 23. Agreement of WGR predictions by phenotype missingness in EUR-like participants ... 64
Figure 24. Single-trait binary GWAS runtime with SPA fallback ... 65
Figure 25. Single-trait binary GWAS runtime with Firth fallback ... 66
Figure 26. Single-trait quantitative GWAS runtime ... 67
Figure 27. Genome-wide association results for eight binary traits ... 68
Figure 28. Exome-wide association results for eight binary traits ... 69
Figure 29. Agreement of binary-trait P values with empiROAR SPA fallback ... 70
Figure 30. Agreement of binary-trait P values with empiROAR Firth fallback ... 71
Figure 31. Agreement of binary-trait effect estimates with empiROAR SPA fallback ... 72
Figure 32. Agreement of binary-trait effect estimates with empiROAR Firth fallback ... 73
Figure 33. Agreement of binary-trait P values within genetic similarity groups ... 74
Figure 34. Agreement of binary-trait effect estimates within genetic similarity groups ... 75
Figure 35. Step 1 model fitting across cohort sizes for five binary traits and standing height ... 76
Figure 36. Chromosome 1 GWAS across cohort sizes for five binary traits and standing height ... 77
Figure 37. Trait-specific chromosome 1 GWAS runtime and memory for five binary traits and standing height ... 78
Figure 38. Single-trait quantitative GWAS P-value concordance ... 80
Figure 39. Single-trait quantitative GWAS quantile–quantile plots ... 81
Figure 40. Quantitative GWAS P-value concordance with batched and separate REGENIE fits ... 82
Figure 41. Quantitative GWAS quantile–quantile plots with batched and separate REGENIE fits ... 84
Figure 42. Compute use and cost of the All of Us CDRv9 PheWAS ... 85
Figure 43. Projected AxAoU compute requirements and measured empiROAR costs at CDRv9 scale ... 86
Figure 44. Null-model fitting time with full and marker-pruned GRMs ... 87
Figure 45. Height and BMI association results with full and marker-pruned GRMs ... 88
Figure 46. Association strength at established loci in CDRv8 and CDRv9 ... 89
Figure 47. Variant association P values in CDRv8 and CDRv9 for five selected phecodeX traits ... 90
Figure 48. Age and sex at birth by release membership and genetic similarity group ... 91
Figure 49. Genomic inflation and locus discovery in the All of Us CDRv9 PheWAS ... 92
Figure 50. Runtime of batched and sequential quantitative-trait association testing ... 93
Supplementary references ... 94

### Supplementary Note 1. The empiROAR GWAS framework and comparison with REGENIE

empiROAR implements the two-step whole-genome regression framework described by Mbatchou et al.[20], with several computational optimizations. The first step estimates a polygenic predictor in a leave-one-chromosome-out (LOCO) fashion for each trait, and the second tests each variant conditional on the predictor that excludes markers from its chromosome. For binary trait analyses, association testing uses a tiered fallback regime, first performing a fast score test and limiting more expensive Firth correction or saddlepoint approximation to variants that require better-calibrated methods. Our implementation uses a new storage format, the Roaring Optimized Allele Representation (ROAR), to access sparse genotype information directly in analyses, avoiding the computation of dense vectors. This approach benefits logistic score tests and linear regression. We demonstrate that substantial gains can be made by reducing the overhead of processing variants. Additionally, the ROAR format allows efficient cloud streaming, and pooled or multiple sample-set analyses of each block of variants held in memory in a single pass.

#### Genotype storage and sample ordering

A ROAR dataset stores genotypic hard calls as one row per variant in chromosome-partitioned Parquet files. A single sample list maps participant identifiers to 32-bit integer positions throughout the dataset, and each variant is represented by three Roaring bitmaps[26], which give the indices of heterozygotes, homozygotes for the minor allele, and missing calls. The remaining samples are implied to be homozygotes for the major allele, so compression improves as variants become rarer. We use an orientation flag to map counts back to the reference and alternate alleles during analyses. Each genotype field contains three little-endian 32-bit byte lengths followed by the three portable bitmaps in that order. By default, the writer applies Zstandard compression[S1] to genotype pages at level 3.

Within each bitmap, a container covers a range of 65,536 possible sample positions.[26] The upper 16 bits of a sample index identify the range and the lower 16 bits identify the position within it. The container type is chosen dynamically depending on how many samples need to be encoded and whether their indices are consecutive. For up to 4,096 samples, the indices can be stored in a sorted array of 16-bit integers, while denser sets use an 8,192-byte bitset. Regardless of density, long stretches of consecutive sample indices can be represented as a run container[31] if it saves space. If there are no sample indices to encode in a given range (for example, no heterozygous carriers), the bitmap omits that container entirely. Thus, each of the three genotype bitmaps can contain a mix of container types. For example, at a common variant, the heterozygote bitmap might consist mostly of bitset containers, while the bitmap for minor-allele homozygotes might use mostly array containers (Fig. 1).

Grouping participants by genetic similarity group during conversion to ROAR allows the samples in each group to occupy a contiguous range of indices spanning one or more containers.

During analyses restricted to a sample set, empiROAR can then skip decoding any container that falls entirely outside the range occupied by that group. This is especially important for analyses of small sample sets, since the same number of samples scattered across the cohort may occupy many more containers. We examined this by comparing genotype quality control and retrieval performance of contiguous or scattered sample subsets of varying sizes, measuring runtime and peak memory (Supplementary Figs. 3–4). Participants can optionally be ordered within groups by covariates such as genetic principal components, which may further improve compression if it brings carriers of the same variant into fewer containers or places their indices in consecutive runs.

#### Whole-genome regression

empiROAR and REGENIE fit linear ridge regressions to blocks of markers at level 0, then combine the block predictions in a trait-specific linear or logistic ridge model at level 1. empiROAR uses K-fold cross-validation at both levels. At level 0, empiROAR uses a Cholesky solver for each trait, while REGENIE can reuse a blockwise eigendecomposition across traits. Given the same covariate-adjusted genotypes, outcomes, folds and penalties, the two solvers fit the same ridge model. We compared LOCO predictions from empiROAR, which fitted eight traits in one job with an independent Gram matrix for each trait, with predictions from separate REGENIE fits. In EUR-like participants, Pearson correlations rounded to 1.000 and slopes to 1.00 for all eight binary and all eight quantitative traits (Supplementary Figs. 21–22). To reduce runtime, empiROAR can fit level 1 models in parallel across traits and, for binary traits, across folds, at the cost of higher peak memory use. We benchmarked batches of up to eight traits in each genetic similarity group (Supplementary Figs. 17–20). For binary traits in the EUR-like group, peak memory was 39 GiB for empiROAR and 12 GiB for REGENIE when fitting one trait per job. When fitting all eight traits together, peak memory was 80 GiB for empiROAR in shared-corrected mode and 59 GiB for REGENIE. When memory is limited, smaller batches reduce peak memory use. For very large sample sizes, low-memory mode writes level 0 predictions to disk and disables level 1 parallelization. We used empiROAR’s low-memory mode for the larger cohorts in our synthetic scaling benchmark and observed memory use similar to that of REGENIE (Supplementary Fig. 35).

empiROAR implements two modes for multi-trait WGR, independent and shared-corrected, both of which allow traits to be batched without imputing missing phenotype values. By default, REGENIE mean-imputes missing quantitative phenotype values in step 1 or can use a strict mode that instead restricts the batch to participants with observed values for every trait.[20] For binary traits, it mean-imputes missing outcomes at level 0 and excludes those participants from the trait-specific logistic fit at level 1.[S2] Sample overlap can vary considerably in biobanks, particularly for laboratory measurements or binary traits with trait-specific control exclusions. In our EUR-like quantitative-trait benchmark, 97.6% of participants had a height measurement, compared with approximately 47% for HDL cholesterol and triglycerides and 18.5% for phosphate (Extended Data Table 2). When we fitted each trait separately, empiROAR and

REGENIE produced nearly identical association P values (Supplementary Fig. 38). When we fitted the eight traits together, agreement remained high for height and BMI, but several of the strongest laboratory-trait associations had larger P values with REGENIE’s mean imputation than with empiROAR’s batched independent fits (Supplementary Figs. 40 and 41). For traits with limited sample overlap, these results support fitting traits separately in REGENIE or using batched independent fits in empiROAR.

In independent mode, empiROAR adjusts genotypes for covariates and assigns cross-validation folds using the observed participants for each trait. In shared-corrected mode, empiROAR computes the genotype cross-products (the Gram matrix) once per marker block across the batch, then subtracts the contribution of participants missing each trait and rescales the markers for that trait. The covariate adjustment and default fold boundaries are shared across the batch, so when sample availability differs between traits, both the adjusted genotypes and the composition of the folds can differ from an independent fit. We compared the resulting predictions with those from independent empiROAR fits and separate REGENIE fits in the same participants (Supplementary Figs. 21 and 22). In the CDRv9 phecode GWAS, we therefore reserved shared-corrected fits for clusters of at least four traits in which each trait was observed in at least 95% of participants represented in the cluster. This enabled sharing the most expensive part of the level 0 calculation while limiting how much each trait’s analysis sample differed from the sample used to adjust genotypes and assign folds.

In EUR-like participants, the effect of batching was clearest for phosphate, for which 82% of measurements were missing. With separate REGENIE fits as the reference, the eight-trait REGENIE fit had a correlation of 0.796 and a slope of 0.44. The predictions remained correlated, but their fitted change was less than half as large for a given change in the reference prediction. For shared-corrected versus independent empiROAR fits, the corresponding correlation was 0.896 and the slope was 0.89 (Supplementary Fig. 23). Across all six groups, independent empiROAR and per-trait REGENIE fits agreed closely for quantitative traits. For binary traits, agreement was lower in the SAS-like and MID-like groups, where the programs used different cross-validation schemes. For several laboratory traits, batched REGENIE predictions also had shallower slopes than separate fits across groups (Supplementary Figs. 21 and 22).

#### Single-variant association testing

For binary-trait association testing, empiROAR and REGENIE use a tiered approach. Both programs first compute a logistic score test for every variant, accounting for covariates and the leave-one-chromosome-out polygenic predictor. Variants with a score-test $P$ value below a specified threshold then undergo saddlepoint approximation (SPA)[36] or Firth correction[37]. The programs differ in how they handle genotypes during score testing. REGENIE supports sparse genotype vectors but uses a dense representation for some operations that match genotypes to participants with an observed phenotype. empiROAR performs this matching directly on the ROAR indices for heterozygotes, homozygotes for the encoded allele and participants with missing genotypes. It uses these indices to sum the residual and variance terms for each trait’s score test, avoiding the need to construct a dense genotype vector for either common or rare variants. For quantitative traits, empiROAR similarly computes the genotype cross-products needed for covariate-adjusted linear regression directly from carrier indices.

To understand how each test contributes to runtime, we first benchmarked score testing, SPA and Firth correction separately across eight binary traits analyzed individually in EUR-like participants. We ran the score test on all input variants and compared SPA and Firth on the same set of selected variants within each trait. Across the eight traits, REGENIE used approximately 27× as many VM-hours as streamed empiROAR for score testing, 6.3× as many for SPA and 2.3× as many for Firth regression (Extended Data Fig. 3a–c). Streamed empiROAR used 9.37 VM-hours for score testing across all 52.45 million input variants per trait, and 5.79 and 27.9 VM-hours for SPA and Firth regression, respectively, on the 2.69–3.02 million variants selected per trait. A block with many variants requiring correction can take substantially longer to finish. empiROAR schedules variants with many carriers as individual tasks and batches variants with fewer carriers, allowing other threads to continue testing variants while a longer-running correction finishes. A separate pool of threads reads and decodes upcoming genotype blocks while the current block is tested, and a bounded queue limits the memory used for prefetching.

We then benchmarked the full fallback regimes, in which every variant receives a score test and only those passing the threshold receive a correction. At a threshold of $P < 0.05$, streamed empiROAR was 17–21 times faster than REGENIE with SPA fallback and 7.2–9.9 times faster with Firth fallback across the eight traits (Supplementary Figs. 24 and 25). Across eight quantitative traits analyzed individually, streamed empiROAR used approximately 9.2 VM-hours for linear regression. Summing over the same eight scans, REGENIE used 16.2 times as many VM-hours and fastGWA used 10.0 times as many for its mixed-model test (Supplementary Fig. 26).

At matched variants, we compared $-\log_{10}(\mathrm{P})$ and effect estimates ($\beta$) across tools for each binary trait, first pooling results across the four largest genetic similarity groups (Supplementary Figs. 29–32) and then assessing agreement within each of the six groups (Supplementary Figs. 33 and 34). With matched SPA or Firth settings, correlations between empiROAR and REGENIE rounded to 1.000 for both measures in the four largest groups. Correlations were lower in the SAS-like and MID-like groups, where REGENIE used leave-one-out cross-validation in step 1 and empiROAR used K-fold cross-validation. For quantitative traits, we compared $-\log_{10}(P)$ across tools and examined quantile–quantile plots for traits analyzed individually and in batches of eight (Supplementary Figs. 38–41).

#### Multi-group association analysis and execution

A GWAS scan can read a genotype block once and test the requested phenotypes in several sample sets. Each group uses its own eligible participants, null model, allele counts and inclusion thresholds. Group estimates can be combined during the scan or from previously written summary statistics using fixed-effect or DerSimonian–Laird random-effects inverse-variance weighting[S3]. Eligibility for inclusion in the meta-analysis can depend on allele and contingency table cell counts, test type, a usable effect estimate and standard error, and the minimum number of contributing groups. When computing the meta-analysis in a single pass, empiROAR can also require every group to use the test type applied in the group with the most significant result, even where the variant was below the correction threshold. The meta-analysis then records whether the contributing tests were consistent (for example all SPA corrected or all Firth corrected).

#### Job launching and management

The empiROAR Python API runs analysis steps locally or on the *All of Us* Researcher Workbench, where Google Cloud Batch jobs parallelize the workload. Running jobs can be divided by chromosome and phenotype batch, assigned from a pool of machine types, and monitored individually. empiROAR is designed for large PheWAS runs with jobs writing separate Parquet partitions concurrently under a shared results directory keyed by sample set, chromosome and phenotype. After job interruption or failure, a relaunched batch can skip completed partitions and run the remaining work, allowing spot-instance retries without repeating completed analyses.

### Supplementary Note 2. Linkage disequilibrium from hard-call genotypes

#### Sparse intersections and packed bitplanes

We calculate unphased genotypic $r^2$ as the squared Pearson correlation between allele counts (0, 1 or 2) among participants with nonmissing calls at both variants. For two rare variants, intersecting their short carrier lists gives the joint counts of heterozygotes and homozygotes directly. The same computation becomes expensive when both variants are common because several intersections revisit the same sample ranges. In that case, empiROAR packs genotype indicators into bitplanes in memory. A fused pass over machine words combines bitwise operations with population counts to obtain the joint counts. This uses the same principle as packed-genotype calculations in PLINK.[14] Carrier counts guide packing, and the number of missing calls guides the choice of kernel for each pair. Both paths yield the same correlation over jointly called samples.

#### Bounding $r^2$ before computing a correlation

Windowed reporting, pruning and clumping often require only pairs exceeding a specified $r^2$. The marginal genotype counts can rule out many pairs before either genotype vector is scanned.

empiROAR computes LD as the squared Pearson correlation, $r^2$, between two variants’ dosages. Let $S$ be the set of individuals with genotype calls at both variants. For each individual i in $S$, $x_i$ and $y_i$ count copies of the alternate allele at the first and second variant, respectively. Each dosage is 0, 1, or 2. If fewer than two individuals are in $S$, or either variant’s dosage is constant across $S$, empiROAR returns $r^2 = 0$.

With $n$ individuals in $S$, the squared Pearson correlation is

$$r^2 = \frac{\left(nS_{xy} - S_x S_y\right)^2}{\left(nS_{xx} - S_x^2\right)\left(nS_{yy} - S_y^2\right)}.$$

Here $S_x$ and $S_y$ are the dosage sums, $S_{xx}$ and $S_{yy}$ are the sums of squared dosages, and $S_{xy}$ is the sum of the paired dosage products:

$$S_{xy} = \sum_{i \in S} x_i \, y_i.$$

Let $c_{11}$, $c_{12}$, $c_{21}$, and $c_{22}$ count individuals with the corresponding pair of dosages. Any pair with a dosage of 0 contributes zero. The four remaining dosage pairs give

$$S_{xy} = c_{11} + 2c_{12} + 2c_{21} + 4c_{22}.$$

For threshold-based scans, pruning, and clumping, empiROAR can first compute a cheap upper bound $U$. It skips the variant pair when $U < t(1 - 10^{-9})$, where $t$ is the $r^2$ threshold and the small margin accounts for rounding. Every other pair proceeds to the exact calculation. In *exact* mode, any pair with a missing call goes straight to the exact $r^2$ calculation.

#### Case 1: no missing calls (*exact* and *fast*)

With no missing calls, S contains all N individuals. Sort both variants’ dosages from low to high and align them to get the largest signed correlation; reverse one variant’s order to get the smallest signed correlation. Either correlation can have the larger magnitude, so the upper bound is

$$U_1 = \max\left(r^2_{\text{aligned}},\ r^2_{\text{reversed}}\right).$$

The per-variant dosage counts give $S_x$, $S_y$, $S_{xx}$, and $S_{yy}$ directly. Only $S_{xy}$ changes between the two alignments; its four components are the sizes of the overlaps between the sorted dosage blocks and are easy to calculate. Let $d_{v,k}$ count individuals with dosage k at variant v, where $v \in \{x, y\}$ and $k \in \{0,1,2\}$. For example, $d_{x,1}$ counts individuals with exactly one copy of the alternate allele at the first variant.

| Same order | Reversed order |
| --- | --- |
| $c_{11} = \max(0, N - \max(d_{x,2}, d_{y,2}) - \max(d_{x,0}, d_{y,0}))$ | $c_{11} = \max(0, N - \max(d_{x,2}, d_{y,0}) - \max(d_{x,0}, d_{y,2}))$ |
| $c_{12} = \max(0, \min(d_{x,1}, d_{y,2} - d_{x,2}))$ | $c_{12} = \max(0, \min(d_{x,1}, d_{y,2} - d_{x,0}))$ |
| $c_{21} = \max(0, \min(d_{y,1}, d_{x,2} - d_{y,2}))$ | $c_{21} = \max(0, \min(d_{y,1}, d_{x,2} - d_{y,0}))$ |
| $c_{22} = \min(d_{x,2}, d_{y,2})$ | $c_{22} = \max(0, d_{x,2} + d_{y,2} - N)$ |

#### Case 2: missing calls, both variants rare (*fast* mode only)

Missing calls make the problem harder because which individuals belong to $S$ now depends on where the calls are missing. When both variants have few alternate-allele carriers, it is still cheap to calculate $S_x$, $S_y$, $S_{xx}$, $S_{yy}$, and $S_{xy}$ exactly over $S$ ($S_{xy}$ is cheap to calculate when both variants are rare). The remaining input to $r^2$ is n, the number of individuals called at both variants.

Let $m_1$ and $m_2$ be the two variants’ missing-call counts and $m_{12}$ be the count missing at both. Subtract both missing-call counts from N, then add back the overlap to get the number called at both variants.

$$n = N - m_1 - m_2 + m_{12}.$$

Computing $m_{12}$ exactly can require scanning both missing-call bitsets. Instead, we bound it using the two missing-call totals. The overlap is at most the smaller total, and at least the number of missing calls that cannot fit into disjoint groups of N individuals.

$$\max(0, m_1 + m_2 - N) \leq m_{12} \leq \min(m_1, m_2).$$

Substituting those in gives the range for n.

$$n_{\text{low}} = \max(0, N - m_1 - m_2) \ \leq \ n \ \leq \ n_{\text{high}} = N - \max(m_1, m_2).$$

We have already calculated $S_x$, $S_y$, $S_{xx}$, $S_{yy}$, and $S_{xy}$, so $r^2$ now depends only on n. To obtain $U_2$, a theoretical upper bound on $r^2$, we take the larger of the numerator values at $n_{\text{low}}$ and $n_{\text{high}}$ and divide by the denominator evaluated at $n_{\text{low}}$.

$$r^2 \leq U_2 = \frac{\max\left(\left(n_{\text{low}}S_{xy} - S_xS_y\right)^2, \left(n_{\text{high}}S_{xy} - S_xS_y\right)^2\right)}{\left(n_{\text{low}}S_{xx} - S_x^2\right)\left(n_{\text{low}}S_{yy} - S_y^2\right)}.$$

If the lower bound on n is less than 2 or either denominator factor is nonpositive there, empiROAR tries Case 3.

Case 2 is used when both variants are rare, defined here as fewer than 4,096 alternate-allele carriers each, because the cost of computing the bound grows with carrier count and can approach the cost of computing $r^2$ directly.

Case 3: missing calls, other pairs (*fast* mode only)

Case 3 is used when either variant has at least 4,096 alternate-allele carriers or when Case 2 cannot form a bound. Calculating $S_{xy}$ over the jointly called individuals is no longer cheap when the carrier sets are large. Case 3 uses the per-variant counts to bound the dosage frequencies among jointly called individuals, then reuses the alignment logic from Case 1 to establish a looser $U_3$.

The allowed dosage frequencies initially include every combination that satisfies the bounds derived below and sums to 1 for each variant. If $U_3$ cannot rule out the pair over the full ranges, empiROAR splits one variant’s frequency range at a time and recalculates $U_3$ over each smaller range.

As in Case 1, $d_{v,k}$ counts all individuals with dosage k at variant v; as in Case 2, n is the number of individuals with nonmissing calls at both variants.

Let $p_{v,k}$ be the fraction of individuals in S with dosage k at variant v. The three frequencies sum to 1 for each variant.

$$\begin{aligned} p_{v,k} &= \frac{\#\{\text{individuals in } S \text{ with dosage } k \text{ at variant } v\}}{n} \\ &\leq \frac{\#\{\text{all individuals with dosage } k \text{ at variant } v\}}{n} = \frac{d_{v,k}}{n}. \end{aligned}$$

We need at least one individual with a different dosage for the variance to be nonzero, so

$$p_{v,k} \leq 1 - \frac{1}{n}.$$

Therefore, for a given n and a variant with nonzero variance in S,

$$0 \le p_{v,k} \le \min\left(\frac{d_{v,k}}{n},\ 1 - \frac{1}{n}\right), \qquad k = 0,1,2.$$

To bound $p_{v,k}$ without knowing n, use the bounds $n_{\text{low}}$ and $n_{\text{high}}$ from Case 2:

$$0 \le p_{v,k} \le \min\left(\frac{d_{v,k}}{n_{\text{low}}},\ 1 - \frac{1}{n_{\text{high}}}\right), \qquad k = 0,1,2.$$

Once the dosage frequencies are fixed, the Case 1 alignment table applies with $np_{v,k}$ in place of $d_{v,k}$ and n in place of N. For example, the same-order count $c_{22}$ is

$$c_{22} = \min\left(np_{x,2}, np_{y,2}\right) = n \min\left(p_{x,2}, p_{y,2}\right).$$

Similarly, the mean product and dosage variances can be defined in terms of $p_{v,k}$:

$$\begin{aligned}
\frac{S_x S_y}{n^2} &= \left(p_{x,1} + 2p_{x,2}\right)\left(p_{y,1} + 2p_{y,2}\right), \\
\frac{S_{vv}}{n} - \frac{S_v^2}{n^2} &= p_{v,1} + 4p_{v,2} - \left(p_{v,1} + 2p_{v,2}\right)^2, \qquad v \in \{x, y\}.
\end{aligned}$$

The resulting genotype-pair counts give $S_{xy}$ for each alignment. The dosage sums and squared-dosage sums come from the same counts $np_{v,k}$.

The covariance splits into four terms:

$$\begin{aligned}
\frac{S_{xy}}{n} - \frac{S_x S_y}{n^2} = &\left[\frac{c_{11} + c_{12} + c_{21} + c_{22}}{n} - \left(p_{x,1} + p_{x,2}\right)\left(p_{y,1} + p_{y,2}\right)\right] \\
&+ \left[\frac{c_{12} + c_{22}}{n} - \left(p_{x,1} + p_{x,2}\right) p_{y,2}\right] \\
&+ \left[\frac{c_{21} + c_{22}}{n} - p_{x,2} \left(p_{y,1} + p_{y,2}\right)\right] \\
&+ \left[\frac{c_{22}}{n} - p_{x,2}\, p_{y,2}\right].
\end{aligned}$$

To bound the covariance's magnitude, empiROAR bounds each bracket separately over the allowed dosage frequencies. Same-order counts maximize every overlap, so the *aligned* covariance sums each bracket's high bound using those counts. Reversed-order counts minimize every overlap, so the *reversed* covariance sums each bracket's low bound using those counts.

$U_3$ can therefore be defined as:

$$r^2 \le U_3 = \frac{\max\left\{\left[\frac{S_{xy}}{n} - \frac{S_x S_y}{n^2}\right]^2_{\text{aligned}},\ \left[\frac{S_{xy}}{n} - \frac{S_x S_y}{n^2}\right]^2_{\text{reversed}}\right\}}{\left[\frac{S_{xx}}{n} - \frac{S_x^2}{n^2}\right]_{\text{low}} \left[\frac{S_{yy}}{n} - \frac{S_y^2}{n^2}\right]_{\text{low}}}.$$

If the denominator is 0, $U_3 = \infty$.

If $U_3$ cannot immediately rule out the pair, empiROAR splits the possible dosage frequencies one variant at a time and recalculates $U_3$ over each smaller range, using the following algorithm:

1. **Check each variant’s own called individuals.** If $U_1$ at those dosage frequencies reaches the cutoff used for skipping, compute $r^2$ exactly.

2. **Check the full frequency ranges.** If $U_3$ is below the cutoff, skip the pair.

3. **Check smaller ranges.** Split the remaining range with the highest $U_3$. For each smaller range:

   3.1. If $U_1$ (evaluated at the center of the range) reaches the cutoff, compute $r^2$ exactly.

   3.2. If $U_3$ falls below the cutoff, discard that range.

   3.3. Repeat step 3 until every range is ruled out, the range cannot be split further, or 16 frequency ranges have been checked (including step 2). Unless every range is ruled out, compute $r^2$ exactly.

For each split, empiROAR compares the widths of the carrier-frequency interval $p_{v,1} + p_{v,2}$ and the dosage-2 frequency interval $p_{v,2}$ at each variant on a log-odds scale. If the selected dosage-2 interval includes zero, the split separates zero from the positive values (positive values must be at least $1/n_{\text{high}}$); otherwise splits are at the midpoint on the log-odds scale.

If a variant has no calls or $n_{\text{low}} < 2$, empiROAR goes directly to the exact calculation.

#### Effect of R2 skipping on thresholded LD scan

In a 16-thread benchmark of approximately 466,000 chromosome 21 variants in 294,000 EUR-like *All of Us* participants, with a variant-count window and an $r^2$ threshold of 0.5, fast skip mode reduced wall time approximately fourfold, from 14.6 to 3.8 minutes. At lower $r^2$ thresholds, where fewer pairs can be skipped, performance approaches that of PLINK 2 with PGEN files.

#### Parallelized LD Pruning Algorithm

LD pruning retains a set of variants with pairwise genotype $\boldsymbol{r^2}$ below or equal to a specified threshold within a genomic window. PLINK 2[14] scans overlapping windows and preferentially retains the variant with higher minor allele frequency (MAF). The retained set can depend on the order in which pairs are examined, and a discarded variant can lose the neighbor that caused its removal. In empiROAR, we use fixed priorities to prune variants in parallel within a chromosome, drawing on the parallel priority scheme of Jones and Plassmann[S4] and the parallel greedy maximal independent set algorithm of Blelloch et al.[S5] This approach is related to Luby’s randomized algorithm for finding a maximal independent set.[S6] We connect two variants on the same chromosome if they are within $W$ variants and $K$ kb of one another and their genotype $\boldsymbol{r^2} > \boldsymbol{t}$, where $t$ is the pruning threshold. We give higher priority to variants with higher MAF, breaking ties by genomic order. The retained variants form the same maximal independent set as a sequential scan in that priority order, regardless of the number of threads. By skipping pairs whose genotype counts rule out an above-threshold $\boldsymbol{r^2}$ and parallelizing the remaining work, empiROAR completed LD pruning in 1/51 of the time required by PLINK 2 with PGEN input (Fig. 2d). We also provide a single-threaded greedy scan for runs with few available threads.

### Supplementary Note 3. Interchromosomal linkage disequilibrium in the EAS-like genetic similarity group

During preparation of the whole-genome regression (WGR) marker panels, we observed substantially more interchromosomal linkage disequilibrium (ICLD) in the EAS-like group than in the other five genetic similarity groups. After within-chromosome LD pruning, we tested pairs of common array variants (MAF $\geq 5\%$) on different chromosomes using up to 5,000 unrelated participants per group. In the EAS-like group, 256,329 pairs involving 5,202 distinct variants had $r^2 \geq 0.10$, compared with 5 to 644 pairs in each of the other groups (Supplementary Table 10). We therefore investigated whether variation in allele frequencies within the EAS-like group contributed to this excess. If alleles on different chromosomes vary in frequency along the same axis of genetic variation, their genotypes can be correlated when participants are analyzed together.

We tested the association of each variant in the EAS-like detection panel with each of the first ten within-group principal components (PCs) by linear regression of PC score on genotype dosage. For each PC, we compared the proportion of variants reaching Bonferroni significance among the 5,202 variants involved in ICLD with the corresponding proportion among the remaining variants. Because the ICLD variants could themselves influence the PCs, we repeated PCA in the same participants after excluding all 5,202 variants and tested their association with the resulting PCs. We also calculated PCs using only the ICLD variants and compared the participant scores with those obtained from the remaining markers (Supplementary Fig. 16). The ICLD variants remained associated with the leading within-group PC after their exclusion from PCA, consistent with population structure contributing to the excess of cross-chromosome correlations in the EAS-like group.

For WGR, we excluded both variants in every interchromosomal pair meeting the $r^2$ threshold, applying the same rule across all six genetic similarity groups. In the EAS-like group, this reduced the marker panel from 582,422 to 577,220 variants (Supplementary Table 2). All 15,676 EAS-like participants who passed sample QC were retained in the final panel.

### Supplementary Note 4. Evaluation of excess relatedness in the AMR-like and EAS-like GRMs

We followed the AxAoU CDRv8 procedure for selecting GRM markers, which included LD pruning and selection of specific markers. However, this did not produce a well-calibrated GRM in every genetic similarity group. In the initial AMR-like GRM, 364,856 of the 380,948 pairs at or above the relatedness cutoff (96%) fell in the range expected for third-degree relatives ($0.125 \leq \text{GRM} < 0.177$). In the smaller EAS-like group, 11,892 pairs fell in the same range (Supplementary Table 3). Although the markers used to construct both GRMs had passed standard quality control, some null models, including the model for height, failed to converge. To assess whether the excess pairs represented familial relationships, we calculated KING-robust kinship[S7] in PLINK 2 using the same samples and markers. We also compared our estimates with the All of Us PC-Relate[47] release[27], accounting for its higher reporting threshold (kinship > 0.10). KING-robust classified most pairs in the third-degree GRM range as unrelated, suggesting that residual population structure contributed to the excess.

#### Duplicate genotypes in the AMR-like group

Separately, we identified 36 AMR-like sample IDs with nearly identical WGS genotypes. Across all 630 pairs, KING-robust kinship was approximately 0.499, with essentially no sites at which the two samples carried opposite homozygous genotypes. These pairs were absent from the All of Us relatedness release and passed the initial duplicate filter. The IDs had different recorded ages or three-digit ZIP codes, yet the same duplicate signal was present in both array and WGS data. This pattern suggests that genetic material from one individual may have been assigned to multiple participant IDs. We excluded all 36 IDs from the final AMR-like GRM (Supplementary Table 3) and from PCA. Before exclusion, the cluster was apparent on PC4 or PC5.

#### Filtering markers associated with population structure

Within each of the AMR-like and EAS-like groups, we ranked GRM markers by their maximum $r^2$ with any of the first 10 within-group principal components. We compared removing the top 10%, 25%, 50% or 75% of markers with removing the same fractions at random, and evaluated each matrix against KING-robust estimates. Supplementary Fig.14 shows that removing the top-ranked markers reduced the number of pairs in the third-degree GRM range and the proportion of GRM pairs classified as unrelated by KING-robust in both groups. Random removal of the same fractions did not produce comparable reductions. For GWAS, we removed the top 50% of PC-associated markers in the AMR-like group and the top 25% in the EAS-like group. Both groups retained the 2,000-marker screen and final GRM cutoff of 0.125.

Marker pruning had its largest effect on null-model fitting time for AMR-like binary traits. Fit time fell from 31.4 to 2.3 minutes with fastGWA and from 41.1 to 9.8 minutes with SAIGE. Differences were smaller for EAS-like binary traits and for quantitative traits in both groups (Supplementary Fig. 44). In EAS-like participants, pruning reduced genomic inflation for height and BMI with both tools. For example, with fastGWA, $\lambda$ fell from 1.196 to 1.077 for height and from 1.159 to 1.098 for BMI. In AMR-like participants, the height and BMI QQ plots were similar when we used the pruned GRM at a cutoff of 0.125 or the full GRM at the higher cutoff of 0.16 (Supplementary Fig. 45).

### Supplementary Note 5. Comparison with AxAoU and computational projections

We compared empiROAR production analyses of binary phecodeX[30] and phecode 1.2[29] phenotypes in All of Us CDRv9 with the ACAF and exome single-variant analyses reported by AxAoU in CDRv8.[34] We took AxAoU’s phenotype and variant counts for each genetic similarity group from Lu et al.[34] Its CPU-hours and costs for SAIGE Steps 1 and 2 came from that paper’s Supplementary Fig. 11. Mean sample sizes were calculated from the “Analyzed_phenotypes” worksheet of All_by_All_phenotypes_v8_public.xlsx[S8], using cases plus controls for binary traits and participants with observed values for quantitative traits. Projections are shown in Supplementary Fig. 43.

We estimated CDRv9 compute costs from 1,709 successful WGR jobs and 6,666 GWAS jobs with retained output, using spot VM and boot-disk prices. The total of $2,916.75 excludes preemptions, failed jobs and deleted runs. Cost per billion associations uses the 924.6 billion group-specific results recorded in the job logs. The jobs also produced 79.5 billion meta-analysis results, whose compute is included in the numerator. Supplementary Table 7 reports counts of association tests by trait family and genetic similarity group. Across phecodes, the association dataset contained 927.6 billion group-specific tests and 79.7 billion meta-analysis tests. For AxAoU, association counts were estimated by multiplying phenotype and variant counts within each genetic similarity group and pipeline, then summing across groups and pipelines. Costs and CPU-hours by machine type are shown in Supplementary Fig. 42f.

The raw projection multiplied AxAoU’s combined CPU-hours per association by empiROAR’s association count, adjusting for test volume alone. Sample-size-adjusted projections additionally assumed that computational time per association scales as $N^k$:

$$\hat{H}_k = H_{AxAoU} \times \frac{\sum_{v,g} \hat{A}_{vg} \, \bar{N}_{vg}^{k}}{\sum_{p,g} A_{pg} \, \bar{N}_{pg}^{k}}$$

where $A$ denotes association counts, $\bar{N}$ denotes mean sample size, $g$ indexes genetic similarity groups, $p$ indexes AxAoU pipelines and $v$ indexes empiROAR phenotype vocabularies. This formulation calibrates the computational rate to reproduce AxAoU’s published total before applying it to the empiROAR workload. For the projection, we allocated the 924.6 billion group-specific results in the job logs across phenotype vocabularies and genetic similarity groups. We weighted each vocabulary–group pair by its number of eligible phenotypes multiplied by the combined AxAoU ACAF and exome variant count for that group.

We evaluated $k = 0$, which reproduces the raw projection; $k = 0.86$, an empirical adjustment; and $k = 1$, representing linear scaling with sample size. The empirical exponent was estimated by regressing approximate ACAF per-phenotype CPU-time medians read from AxAoU Supplementary Figure 11, divided by group-specific variant counts, against mean sample size on logarithmic axes for AFR, AMR and EUR. Smaller groups were excluded to limit the influence of fixed overhead. The analogous exome estimate was $k = 0.89$. Projected costs used AxAoU’s aggregate effective price of approximately $0.0357 per CPU-hour; alternative estimates used empiROAR’s effective rate to separate computational requirements from pricing differences.

At AxAoU’s price per CPU-hour, the projected Hail–SAIGE cost was $62,666 with no sample-size adjustment, $73,411 with the fitted exponent and $75,401 with linear scaling (Supplementary Fig. 43). The fitted model projected 2,054,288 CPU-hours, compared with 147,231 CPU-hours recorded for empiROAR. These estimates depend on scaling inferred from published figures and on differences in phenotype composition, variant sets, data releases and computing environments.

### Supplementary Note 6. Simulation of benchmark phenotypes

*Genetic values.* We simulated eight binary and eight quantitative traits in 444,000 participants using the 434,113 chromosome 22 variants with minor allele count >5. We identified these variants with PLINK 2[14] and used their allele frequencies to sample causal variants. For each of six genetic traits, we drew $M$ causal variants without replacement ($M = 20$–1,000), targeting 40% with minor allele frequency (MAF) <0.001, 30% with MAF 0.001 to <0.01, 15% with MAF 0.01 to <0.05 and 15% with MAF ≥0.05. Each causal variant received an effect of $+1/\sqrt{M}$ or $-1/\sqrt{M}$, with the sign drawn at random, on the variance-standardized genotype. We used PLINK 2 to sum these weighted genotypes and standardized each trait’s score to obtain its genetic value, $g$. The six pairs of traits and their simulation parameters are listed in Supplementary Table 6.

*Population-structure confounding.* We used empiROAR to prune markers for linkage disequilibrium and to compute ten principal components (PCs) across all participants by randomized PCA[S9]. For participant $i$, we formed a single term $s_i = \text{std}(\sum_{j=1}^{10} w_j Z_{ij})$, where $Z_{ij}$ is the standardized score for PC $j$ and the weights $w_j \sim N(0,1)$ were drawn independently once and shared by all traits. Here, std denotes centering and scaling to unit variance across participants. We used the same ten PCs as covariates in all association regressions.

*Binary and quantitative traits.* For each binary trait, we generated a liability $L_i = \sqrt{h^2}\, g_i + \sqrt{c}\, s_i + \sqrt{1 - h^2 - c}\, \varepsilon_i$ and designated the fraction $K$ of participants with the highest liabilities as cases. Here, $h^2$ is the target chromosome 22 genetic contribution (0.002–0.01 for genetic traits), $c$ is the target contribution of the PC term (0.01–0.05), and $K$ ranges from 1% to 30%. For each of the six genetic binary traits, we used the same causal variants, effects and variance parameters to generate a quantitative trait, $y_i = \text{std}(\sqrt{h^2}\, g_i + \sqrt{c}\, s_i + \sqrt{1 - h^2 - c}\, \varepsilon'_i)$. Residuals were independent standard normal draws for each participant and trait. We also generated two binary and two quantitative null traits with $h^2 = 0$ and $c = 0.05$. The null binary traits had case fractions of 1% and 20%.

*Missing phenotypes.* We analyzed the quantitative traits with complete measurements and with trait-specific missingness. For the latter, we randomly permuted the sample order and set a different block of 4,440 participants (1%) to missing for each trait. This gave every trait 439,560 observed participants, with a different set of participants in each regression (Extended Data Fig. 2b).

### Supplementary Note 7. Variation in association strength between CDRv8 and CDRv9

Several well-established associations had larger P values in the AFR-like group in CDRv9 than in AxAoU CDRv8[34], despite more cases (Supplementary Fig. 46). Examples include *TCF7L2* with type 2 diabetes, *PNPLA3* and *TM6SF2* with fatty liver disease, and *PCSK9* p.Cys679Ter[9] with hyperlipidemia. The largest change was at *APOL1* G1[S10], whose AFR-like association with end-stage renal disease weakened from $P = 3.6 \times 10^{-25}$ to $4.8 \times 10^{-20}$ as cases increased from 1,359 to 1,552. In the EUR-like group, most of these associations strengthened roughly as expected from sample growth. Supplementary Fig. 47 compares P values for selected variants for five traits. Points on either side of the diagonal compare variants tested in both releases. The marginal strips show variants tested in only one release.

To identify the source of the change, we refit the same logistic model in a series of samples (Supplementary Tables 13 and 14). In the AxAoU CDRv8 sample, the refit closely reproduced the published estimates, so differences between the AxAoU and empiROAR pipelines did not explain the change. Most of the change appeared when we updated the phenotype records of these same participants to CDRv9. For *TCF7L2* and type 2 diabetes in the AFR-like group, cases increased from 12,710 to 13,400 and the odds ratio fell from 1.25 to 1.22. For *SLC2A9* and gout in the AMR-like group, the updated records identified more cases in the same sample, and the odds ratio fell from 1.48 to 1.35. Expanding to the full CDRv9 sample changed the odds ratios little, and restoring participants removed by centroid pruning had little effect. The empiROAR estimates were close to the logistic refits in the full CDRv9 sample. Finally, participants added in CDRv9 had a lower median age in 2024 than those in AxAoU CDRv8 in every group (Supplementary Fig. 48), so some controls may not yet have developed or been diagnosed with late-onset conditions such as end-stage renal disease.

Such shifts are expected when analyzing large, diverse biobanks that continue to enroll and follow participants between releases. Further work could examine whether age, duration of follow-up, health care utilization[39] or social determinants of health influence which cases are captured in the electronic health record.

**Supplementary Table 1. All of Us sample quality control by genetic similarity group**

| QC step | AFR-like | AMR-like | EAS-like | EUR-like | MID-like | SAS-like | Total |
|---|---:|---:|---:|---:|---:|---:|---:|
| Starting srWGS cohort | 100,800 | 107,928 | 15,893 | 302,714 | 2,151 | 6,176 | 535,662 |
| Missing or unsupported ancestry | 0 | 0 | 0 | 0 | 0 | 0 | 0 |
| Age missing or >100 | <20 | <20 | <20 | 160 | <20 | 0 | 203 |
| WGS genetic sex not XX or XY | — | — | — | 1,561 | <20 | <20 | 1,933 |
| Failed sample QC | 322 | 277 | — | 292 | <20 | 60 | 1,011 |
| Exact duplicate (kinship >0.375) | 915 | 532* | 52 | 1,738 | <20 | <20 | 3,257 |
| Removed by centroid pruning | 7,791 | 6,558 | 486 | 4,600 | 133 | 326 | 19,894 |
| Self-reported sex at birth not Male or Female | 1,620 | 872 | 115 | 2,268 | 28 | 36 | 4,939 |
| **Final GWAS sample** | **89,972** | **99,497** | **15,168** | **292,095** | **1,958** | **5,735** | **504,425** |
| Removed, total | 10,828 | 8,431 | 725 | 10,619 | 193 | 441 | 31,237 |
| % retained | 89.26% | 92.19% | 95.44% | 96.49% | 91.03% | 92.86% | 94.17% |

Counts follow participants from the All of Us CDRv9 short-read whole-genome sequencing cohort to the final GWAS sample. Each participant removed is counted at the first QC step they failed, in the order shown. Percentages give the proportion of the starting cohort retained in each group. Counts from 1 to 19 are shown as <20. A dash marks a count withheld so that a count shown as <20 cannot be derived from row or column totals. We also removed 36 AMR-like sample IDs identified as genetic duplicates that were absent from the All of Us relatedness release (Supplementary Note 4).

**Supplementary Table 2. Array marker selection for whole-genome regression**

| Step | Applied in | AFR-like | AMR-like | EAS-like | EUR-like | MID-like | SAS-like |
|---|---|---|---|---|---|---|---|
| **Samples** | | | | | | | |
| Array-genotyped samples passing sample QC | | 97,799 | 106,198 | 15,676 | 298,168 | 2,093 | 6,065 |
| Unrelated | | 86,676 | 94,228 | 15,002 | 281,841 | 1,980 | 5,827 |
| Related | | 11,123 | 11,970 | 674 | 16,327 | 113 | 238 |
| **Variant QC** | | | | | | | |
| Array variants (input) | | 1,664,815 | 1,664,815 | 1,664,815 | 1,664,815 | 1,664,815 | 1,664,815 |
| Removed: MAF < 1% | All samples | 636,211 | 794,300 | 917,737 | 879,660 | 805,735 | 866,182 |
| Removed: missingness > 1% | All samples | 50,780 | 32,485 | 29,916 | 28,703 | 34,588 | 31,251 |
| Variants after MAF and call rate filters | | 977,824 | 838,030 | 717,162 | 756,452 | 824,492 | 767,382 |
| Removed: HWE P < 1e−15 | Unrelated samples | 45,733 | 154,979 | 24,170 | 32,643 | 27,614 | 25,467 |
| Variants after HWE filter | | 932,091 | 683,051 | 692,992 | 723,809 | 796,878 | 741,915 |
| Removed: non-autosomal | | 3,336 | 2,085 | 1,938 | 1,910 | 2,730 | 2,080 |
| Autosomal variants (chr1–22) | | 928,755 | 680,966 | 691,054 | 721,899 | 794,148 | 739,835 |
| **Within-chromosome LD** | | | | | | | |
| Removed: LD pruning ($r^2 \geq 0.9$, 1,000-variant window) | All samples | 59,950 | 67,492 | 108,632 | 124,422 | 82,790 | 106,651 |
| Variants after LD pruning | | 868,805 | 613,474 | 582,422 | 597,477 | 711,358 | 633,184 |
| **Interchromosomal LD** | | | | | | | |
| Detection samples (random unrelated) | | 5,000 | 5,000 | 5,000 | 5,000 | 1,980 | 5,000 |
| Detection variants (MAF ≥ 5%, missingness ≤ 5%) | Detection samples | 572,245 | 395,948 | 410,075 | 447,511 | 500,168 | 459,984 |
| Cross-chromosome variant pairs with $r^2 \geq 0.1$ | Detection samples | 24 | 6 | 256,329 | 5 | 644 | 11 |
| Removed: variants in any cross-chromosome pair | | 30 | 7 | 5,202 | 6 | 323 | 15 |
| **Final WGR panel** | | | | | | | |
| Variants | | 868,775 | 613,467 | 577,220 | 597,471 | 711,035 | 633,169 |

Sample and variant counts are reported for each genetic similarity group as array markers pass allele-frequency, call-rate, Hardy–Weinberg equilibrium, and autosomal filters. The final steps show the effects of within-chromosome LD pruning and exclusion of markers involved in interchromosomal LD.

### Supplementary Table 3. Sparse genetic relationship matrices by genetic similarity group

#### *Marker sets and related pairs by genetic similarity group*

| Genetic similarity group | AFR-like | AMR-like | | EAS-like | | EUR-like | MID-like | SAS-like |
|---|---|---|---|---|---|---|---|---|
| **GRM marker set** | **All** | **All** | **Pruned** | **All** | **Pruned** | **All** | **All** | **All** |
| Samples | 91,592 | 100,342 | 100,342 | 15,283 | 15,283 | 294,363 | 1,986 | 5,771 |
| Duplicate-cluster samples removed | 0 | 36 | 36 | 0 | 0 | 0 | 0 | 0 |
| GRM markers | 40,741 | 33,849 | 16,925 | 32,150 | 24,112 | 32,154 | 35,305 | 33,663 |
| Diagonal mean (1 + F) | 0.997 | 1.0064 | 1.0005 | 1.0014 | 1.0012 | 0.998 | 1.016 | 1.005 |
| Diagonal SD | 0.026 | 0.1835 | 0.1197 | 0.1127 | 0.0418 | 0.024 | 0.192 | 0.025 |
| Related pairs (GRM ≥ 0.125) | 17,763 | 380,948 | — | — | 1,073 | 21,022 | 1,598 | — |
| Third-degree pairs | 4,063 | 364,856 | 2,519 | 11,892 | 312 | 3,018 | 1,475 | <20 |
| Second-degree pairs | 7,055 | 6,043 | 5,134 | 4,199 | 153 | 5,492 | <20 | 34 |
| First-degree pairs | 6,645 | 9,514 | 9,599 | 604 | 608 | 12,512 | 100 | 255 |
| Duplicate / MZ pairs | 0 | 535 | <20 | <20 | 0 | 0 | <20 | 0 |

Counts of 1–19 are shown as <20. A dash marks a second count withheld to protect a small cell. MZ, monozygotic.

Within each of the AMR-like and EAS-like groups, the baseline and pruned GRMs used the same participants. We removed the markers most strongly associated with the first 10 within-group PCs (50% in AMR-like and 25% in EAS-like participants). Related pairs had GRM ≥ 0.125. We show the number of markers used in the GRM, and the number of related individuals after constructing the GRM.

**Supplementary Table 4. Software versions used in benchmarking**

| Method | Version | Usage notes |
| --- | --- | --- |
| PLINK1.9 | Build 2025-08-19 | |
| PLINK2 | Build 2026-02-28 | |
| Hail | 0.2.45 | |
| empiROAR | 0.2.4.dev279+c0ef83896 | Step 1 WGR with an independent or shared-corrected Gram matrix.<br>Step 2 score tests with SPA or Firth fallback for binary traits and linear regression for quantitative traits |
| GCTA[S11] | 1.94.4<br><br>https://hub.docker.com/r/empirico/gcta<br>empirico/gcta | fastGWA null models on sparse GRMs (0.125 cutoff). Association scans on BGEN and PGEN with and without --joint-covar.<br>The Docker image adds procps for memory sampling |
| SAIGE | 1.5.2<br><br>https://hub.docker.com/r/empirico/saige<br>empirico/saige:1.5.2-procps | Null model on sparse GRM (0.125 cutoff), and GWAS associations on PGEN variants<br><br>Parameters matched to the All by All of Us study[34] where possible<br><br>The Docker image is built on wzhou88/saige and adds procps for memory sampling |
| REGENIE | 4.1<br><br>https://hub.docker.com/r/empirico/regenie<br>empirico/regenie:4.1-procps1 | The Docker image adds procps for memory sampling |
| SuSiEx | v1.1.2-3-g1db2f58 | |

Reported versions and usage notes are listed for the software included in the study.

**Supplementary Table 5. Marker counts for polygenic prediction and sparse relationship matrices**

| Genetic similarity group | Array variants for LOCO offsets | Sparse GRM input |
| --- | --- | --- |
| AFR-like | 868,775 | 89,627 (40,741) |
| AMR-like | 613,467 | 82,402 (16,925)* |
| EAS-like | 577,220 | 76,906 (24,112)* |
| EUR-like | 597,471 | 80,573 (32,154) |
| MID-like | 711,035 | 69,178 (35,305) |
| SAS-like | 633,169 | 70,388 (33,663) |

The table gives the number of array variants used to generate leave-one-chromosome-out (LOCO) predictions and the number of whole-genome sequencing variants used to construct the sparse genetic relationship matrix (GRM) in each group before and after pruning (pruned counts in parentheses). An asterisk marks groups from which ancestry-informative variants were removed.

**Supplementary Table 6. Parameters for simulated binary and quantitative traits**

| Binary trait | Quantitative trait | Causal variants (M) | Genetic share ($h^2$) | PC share (c) | Binary cases, n (%) | Binary-trait scenario |
|---|---|---:|---:|---:|---:|---|
| rare_K01_h05_M50 | qt_h05_M50 | 50 | 0.005 | 0.02 | 4,440 (1%) | small cells, few causal variants |
| rare_K01_h10_M500 | qt_h10_M500 | 500 | 0.01 | 0.02 | 4,440 (1%) | small cells, polygenic |
| mid_K05_h05_M200 | qt_h05_M200 | 200 | 0.005 | 0.03 | 22,200 (5%) | intermediate |
| com_K10_h10_M1000 | qt_h10_M1000 | 1,000 | 0.01 | 0.05 | 44,400 (10%) | polygenic, common-dominated power |
| com_K30_h02_M20 | qt_h02_M20 | 20 | 0.002 | 0.01 | 133,200 (30%) | oligogenic, balanced |
| com_K30_h10_M200 | qt_h10_M200 | 200 | 0.01 | 0.05 | 133,200 (30%) | balanced, strong |
| null_K01_c05 | — | 0 | 0 | 0.05 | 4,440 (1%) | calibration with small cells |
| null_K20_c05 | — | 0 | 0 | 0.05 | 88,800 (20%) | calibration with common variants |
| — | qt_null_a, qt_null_b | 0 | 0 | 0.05 | — | — |

Each of the first six rows pairs a binary and a quantitative trait with the same causal variants, allelic effects and simulation parameters. The two traits had independent residuals. The parameters $h^2$ and c give the target contributions of the chromosome 22 genetic score and the shared principal-component (PC) term to the binary liability or quantitative phenotype. Case counts refer to the full simulated cohort of 444,000 participants. The four null traits retained the PC term but had no causal variants. Dashes indicate that a column does not apply.

**Supplementary Table 7. Association test counts in the All of Us CDRv9 PheWAS**

Across the six group-specific GWAS and the meta-analysis, we performed **1,007,374,225,841 phecode association tests** (1,018,887,139,793 tests including lab traits).

| Group | Trait family | Traits | With a hit, n (%) | Total tests | Variants tested per trait | | |
| --- | --- | --- | --- | --- | --- | --- | --- |
| | | | | | **Minimum** | **Median** | **Maximum** |
| **All groups** | phecodeX | 7,480 | 3,586 (47.94%) | 520,907,308,662 | 23,263,195 | 73,428,932 | 88,292,404 |
| | phecode 1.2 | 6,097 | 3,056 (50.12%) | 406,727,981,414 | 22,408,934 | 70,108,157 | 88,121,302 |
| | All phecodes | 13,577 | 6,642 (48.92%) | 927,635,290,076 | 22,408,934 | 71,527,125 | 88,292,404 |
| | Lab traits | 276 | 207 (75.00%) | 10,982,260,251 | 12,853,386 | 38,179,002 | 70,180,523 |
| | **All traits** | **13,853** | **6,849 (49.44%)** | **938,617,550,327** | **12,853,386** | **70,952,986** | **88,292,404** |
| **AFR-like** | phecodeX | 1,772 | 786 (44.36%) | 123,169,973,414 | 61,542,842 | 70,080,868 | 70,187,893 |
| | phecode 1.2 | 1,497 | 680 (45.42%) | 102,051,678,468 | 59,158,906 | 68,712,240 | 70,154,686 |
| | All phecodes | 3,269 | 1,466 (44.85%) | 225,221,651,882 | 59,158,906 | 69,732,739 | 70,187,893 |
| | Lab traits | 46 | 44 (95.65%) | 2,515,644,530 | 42,393,425 | 55,281,384 | 62,953,423 |
| | **All traits** | **3,315** | **1,510 (45.55%)** | **227,737,296,412** | **42,393,425** | **69,717,737** | **70,187,893** |
| **AMR-like** | phecodeX | 1,775 | 1,156 (65.13%) | 129,693,875,011 | 63,205,155 | 73,652,892 | 73,732,750 |
| | phecode 1.2 | 1,503 | 1,027 (68.33%) | 107,940,167,255 | 60,460,494 | 72,418,532 | 73,722,642 |
| | All phecodes | 3,278 | 2,183 (66.60%) | 237,634,042,266 | 60,460,494 | 73,322,916 | 73,732,750 |
| | Lab traits | 46 | 45 (97.83%) | 2,647,826,245 | 39,997,253 | 59,716,374 | 66,008,841 |
| | **All traits** | **3,324** | **2,228 (67.03%)** | **240,281,868,511** | **39,997,253** | **73,287,515** | **73,732,750** |
| **EAS-like** | phecodeX | 836 | 196 (23.44%) | 37,853,908,719 | 33,535,808 | 45,889,258 | 46,069,839 |
| | phecode 1.2 | 748 | 186 (24.87%) | 32,966,498,395 | 31,841,318 | 44,706,716 | 46,059,061 |
| | All phecodes | 1,584 | 382 (24.12%) | 70,820,407,114 | 31,841,318 | 45,530,851 | 46,069,839 |
| | Lab traits | 46 | 31 (67.39%) | 1,235,359,959 | 15,478,770 | 27,799,024 | 36,360,750 |
| | **All traits** | **1,630** | **413 (25.34%)** | **72,055,767,073** | **15,478,770** | **45,462,421** | **46,069,839** |
| **EUR-like** | phecodeX | 2,418 | 1,403 (58.02%) | 209,858,843,464 | 69,717,066 | 88,030,275 | 88,292,404 |
| | phecode 1.2 | 1,760 | 1,124 (63.86%) | 146,550,890,066 | 62,610,482 | 84,495,728 | 88,121,302 |
| | All phecodes | 4,178 | 2,527 (60.48%) | 356,409,733,530 | 62,610,482 | 87,366,038 | 88,292,404 |
| | Lab traits | 46 | 46 (100.00%) | 2,713,089,661 | 43,386,852 | 60,817,370 | 70,180,523 |
| | **All traits** | **4,224** | **2,573 (60.91%)** | **359,122,823,191** | **43,386,852** | **87,332,076** | **88,292,404** |
| **MID-like** | phecodeX | 269 | 6 (2.23%) | 8,789,690,677 | 28,081,005 | 33,014,917 | 33,305,508 |
| | phecode 1.2 | 226 | 7 (3.10%) | 7,250,517,700 | 26,554,064 | 32,441,642 | 33,177,395 |
| | All phecodes | 495 | 13 (2.63%) | 16,040,208,377 | 26,554,064 | 32,838,044 | 33,305,508 |
| | Lab traits | 46 | 22 (47.83%) | 1,022,005,286 | 13,960,101 | 22,714,900 | 27,724,098 |
| | **All traits** | **541** | **35 (6.47%)** | **17,062,213,663** | **13,960,101** | **32,756,099** | **33,305,508** |
| **SAS-like** | phecodeX | 410 | 39 (9.51%) | 11,541,017,377 | 23,263,195 | 28,530,576 | 28,788,965 |
| | phecode 1.2 | 363 | 32 (8.82%) | 9,968,229,530 | 22,408,934 | 27,869,555 | 28,692,250 |
| | All phecodes | 773 | 71 (9.18%) | 21,509,246,907 | 22,408,934 | 28,313,788 | 28,788,965 |
| | Lab traits | 46 | 19 (41.30%) | 848,334,570 | 12,853,386 | 18,756,406 | 22,770,378 |
| | **All traits** | **819** | **90 (10.99%)** | **22,357,581,477** | **12,853,386** | **28,274,632** | **28,788,965** |
| **Meta-analysis** | phecodeX | 1,856 | 1,086 (58.51%) | 44,125,342,278 | 11,314,347 | 24,859,066 | 25,365,792 |
| | phecode 1.2 | 1,553 | 933 (60.08%) | 35,613,593,487 | 5,682,057 | 23,799,785 | 25,318,885 |
| | All phecodes | 3,409 | 2,019 (59.23%) | 79,738,935,765 | 5,682,057 | 24,666,908 | 25,365,792 |
| | Lab traits | 46 | 46 (100.00%) | 530,653,701 | 8,629,560 | 11,811,246 | 13,659,700 |
| | **All traits** | **3,455** | **2,065 (59.77%)** | **80,269,589,466** | **5,682,057** | **24,634,559** | **25,365,792** |

A hit is a retained association with $P < 5 \times 10^{-8}$ and minor allele count > 20. Percentages use the number of traits analyzed in each row. “All groups” counts a trait once for each group in which it was analyzed. The meta-analysis counts each trait once. Total phecode test counts are reported in Supplementary Note 5. For genomic inflation by allele frequency and locus counts after trait QC, see Supplementary Fig. 49.

**Supplementary Table 8. Genome-wide runtime and memory use for eight binary traits**

| **EUR-like genomes, MAC > 5, fallback P < 0.05** | | | | | | | | | |
|---|---|---|---|---|---|---|---|---|---|
| | | | **Runtime (h)** | | | | | **Peak memory (GiB)** | |
| **Test** | **Input** | **Mode** | **Step 1** | **Step 2** | **Other** | **Total** | **Per trait** | **Step 1** | **Step 2** |
| **empiROAR** | | | | | | | | | |
| SPA | ROAR stream | 8 × 1 | 3.92 | 13.29 | 0.72 | **17.92** | 2.24 | 39.15 | 3.69 |
| SPA | ROAR stream | Batch | 2.93 | 16.44 | 0.21 | **19.58** | 2.45 | 73.06 | 3.99 |
| SPA | ROAR copy | 8 × 1 | 3.92 | 13.24 | 3.87 | **21.02** | 2.63 | 39.15 | 3.44 |
| SPA | ROAR copy | Batch | 2.93 | 16.22 | 0.62 | **19.77** | 2.47 | 73.06 | 3.79 |
| Firth | ROAR stream | 8 × 1 | 3.92 | 35.29 | 0.71 | **39.92** | 4.99 | 39.15 | 3.71 |
| Firth | ROAR stream | Batch | 2.93 | 33.40 | 0.21 | **36.54** | 4.57 | 73.06 | 3.95 |
| Firth | ROAR copy | 8 × 1 | 3.92 | 34.67 | 3.99 | **42.58** | 5.32 | 39.15 | 3.45 |
| Firth | ROAR copy | Batch | 2.93 | 35.51 | 0.59 | **39.03** | 4.88 | 73.06 | 3.77 |
| **REGENIE** | | | | | | | | | |
| SPA | BGEN | Batch | 3.25 | 86.43 | 2.00 | **91.68** | 11.46 | 58.50 | 3.96 |
| SPA | PGEN | 8 × 1 | 10.51 | 252.26 | 9.63 | **272.40** | 34.05 | 11.57 | 4.04 |
| SPA | PGEN | Batch | 3.25 | 88.86 | 1.33 | **93.44** | 11.68 | 58.50 | 3.95 |
| Firth | BGEN | Batch | 3.25 | 111.86 | 1.98 | **117.09** | 14.64 | 58.50 | 4.16 |
| Firth | PGEN | 8 × 1 | 10.51 | 278.77 | 10.05 | **299.33** | 37.42 | 11.57 | 4.19 |
| Firth | PGEN | Batch | 3.25 | 111.74 | 1.30 | **116.30** | 14.54 | 58.50 | 4.15 |
| **fastGWA** | | | | | | | | | |
| SPA default | BGEN | 8 sequential | 0.25 | 65.74 | 2.37 | **68.36** | 8.54 | 1.20 | 1.90 |
| SPA default | PGEN | 8 sequential | 0.25 | 25.18 | 1.98 | **27.41** | 3.43 | 1.20 | 1.91 |
| SPA joint | PGEN | 8 sequential | 0.16 | 85.50 | 1.60 | **87.26** | 10.91 | 1.19 | 1.91 |
| **SAIGE** | | | | | | | | | |
| SPA | PGEN | 8 × 1 | 0.48 | 413.69 | 7.47 | **421.64** | 52.70 | 3.35 | 2.85 |

Benchmarks used EUR-like participants. Whole-genome regression (Step 1 for empiROAR and REGENIE) ran on 16-vCPU instances (c4-highmem-16). Null-model fitting (Step 1 for fastGWA and SAIGE) and association testing (Step 2) ran on 8-vCPU instances (c4-highmem-8). Rows identify the tool, trait-processing mode, and association test. Timings separate model fitting, association testing, and other job time. Peak memory and total runtime are reported for the configurations shown.

**Supplementary Table 9. Genome-wide runtime and memory use for eight quantitative traits**

| **EUR-like split genomes, MAC > 5** | | | | | | | | | |
| --- | --- | --- | --- | --- | --- | --- | --- | --- | --- |
| | | | **Runtime (h)** | | | | | **Peak memory (GiB)** | |
| **Input** | **Mode** | **Null fit** | **Step 1** | **Step 2** | **Other** | **Total** | **Per trait** | **Step 1** | **Step 2** |
| **empiROAR** | | | | | | | | | |
| ROAR stream | 8 × 1 | — | 2.83 | 8.70 | 0.72 | **12.25** | 1.53 | 47.25 | 3.67 |
| ROAR stream | Batch | — | 2.25 | 4.03 | 0.10 | **6.39** | 0.80 | 70.65 | 3.84 |
| ROAR copy | 8 × 1 | — | 2.83 | 8.57 | 3.53 | **14.92** | 1.87 | 47.25 | 3.35 |
| ROAR copy | Batch | — | 2.25 | 3.73 | 0.46 | **6.44** | 0.81 | 70.65 | 3.40 |
| **REGENIE** | | | | | | | | | |
| PGEN | 8 sequential | — | 8.36 | 135.44 | 1.51 | **145.32** | 18.16 | 11.56 | 3.47 |
| **fastGWA** | | | | | | | | | |
| PGEN | 8 sequential | Per trait per chromosome | — | 79.30 | 0.99 | **80.29** | 10.04 | — | 1.91 |
| **SAIGE** | | | | | | | | | |
| PGEN | 8 × 1 | Once per trait | 0.45 | 257.67 | 10.46 | **268.58** | 33.57 | 4.41 | 3.68 |

Benchmarks used EUR-like participants. Whole-genome regression (Step 1 for empiROAR and REGENIE) ran on 16-vCPU instances (c4-highmem-16). Null-model fitting and association testing (Step 2) ran on 8-vCPU instances (c4-highmem-8). The table compares the cost of analyzing the same eight traits under the indicated single-trait and multi-trait configurations, with separate timings for model fitting, association testing, and other job time. Memory is reported as peak usage. fastGWA fit the null model for quantitative traits within each association job, because reloading a separately fitted null model produced incorrect P values for quantitative traits in this version of fastGWA (1.94.4). Its Step 2 time therefore includes model fitting.

**Supplementary Table 10. Interchromosomal LD in the whole-genome regression marker panels**

| Genetic similarity group | AFR-like | AMR-like | EAS-like | EUR-like | MID-like | SAS-like |
| --- | --- | --- | --- | --- | --- | --- |
| Detection samples (random unrelated) | 5,000 | 5,000 | 5,000 | 5,000 | 1,980 | 5,000 |
| Detection variants (MAF ≥5%, missingness ≤5%) | 572,245 | 395,948 | 410,075 | 447,511 | 500,168 | 459,984 |
| Cross-chromosome pairs ($r^2$ ≥0.1) | 24 | 6 | 256,329 | 5 | 644 | 11 |
| Variants in any pair (removed) | 30 | 7 | 5,202 | 6 | 323 | 15 |
| Percentage of detection variants | 0.005 | 0.002 | 1.269 | 0.001 | 0.065 | 0.003 |
| Chromosome pairs with ≥1 pair (of 231) | 6 | 1 | 231 | 1 | 148 | 4 |
| Chromosomes with ≥1 pair (of 22) | 10 | 2 | 22 | 2 | 22 | 8 |
| Median $r^2$ | 0.177 | 0.178 | 0.117 | 0.149 | 0.106 | 0.161 |
| Maximum $r^2$ | 0.995 | 0.282 | 0.695 | 0.333 | 0.920 | 0.936 |
| Maximum partners per variant | 10 | 6 | 4,768 | 5 | 103 | 5 |

Within each genetic similarity group, we tested common array variants (minor allele frequency ≥5%) in up to 5,000 unrelated participants after within-chromosome LD pruning. For pairs on different chromosomes with $r^2$ ≥0.10, we report the number of pairs, distinct variants and chromosome pairs represented, and the distribution of $r^2$ and partner counts.

### Supplementary Table 11. Commands used to benchmark general genetic analyses

#### *Quality control and principal component analysis (Fig. 2a,b,e)*

Variant and sample QC used EUR-like chromosome 21 genotypes with minor allele count >50 and missingness <1%. PCA used the LD-pruned AMR-like array panel and estimated 20 components.

| Tool and input | Command or Hail Python call |
| --- | --- |
| **Variant quality control** | |
| empiROAR · ROAR | empiroar --threads 16 variant-qc --genetic-data ROAR --output OUT --all-samples --hwe |
| PLINK 2 · PGEN | plink2 --pfile PGEN --freq --missing --hardy midp --allow-extra-chr --out PREFIX --threads 16 |
| PLINK 2 · BED | plink2 --bfile BED --freq --missing --hardy midp --allow-extra-chr --out PREFIX --threads 16 |
| PLINK 1.9 · BED | plink --bfile BED --freq --missing --hardy midp --allow-extra-chr --out PREFIX --threads 16 |
| Hail · MatrixTable | hl.variant_qc(mt) |
| **Sample quality control** | |
| empiROAR · ROAR | empiroar --threads 16 sample-qc --genetic-data ROAR --output OUT --all-samples --write-mode overwrite --run-id ARM |
| PLINK 2 · PGEN | plink2 --pfile PGEN --sample-counts cols=maybefid,homref,homalt,het,hetsnp,homaltsnp,dipnonsnpsymb --missing sample-only --allow-extra-chr --out PREFIX --threads 16 |
| Hail · MatrixTable | hl.sample_qc(mt) |
| **Principal component analysis** | |
| empiROAR · ROAR | empiroar --threads 16 pca --genetic-data ROAR --output OUT --k 20 --solver randomized --oversampling 20 --power-iterations 15 --block-size 5000 --max-gram-gb 8.0 --missingness mean-impute --score-scaling scaled --seed 0 --write-mode overwrite --gram-free |
| PLINK 2 · PGEN | plink2 --pfile PGEN --pca 20 approx --allow-extra-chr --out PREFIX --threads 16 |
| PLINK 2 · BED | plink2 --bfile BED --pca 20 approx --allow-extra-chr --out PREFIX --threads 16 |
| Hail · MatrixTable | _, scores, _ = hl.hwe_normalized_pca(mt.GT, k=20, compute_loadings=False) |

ROAR denotes the local dataset or its Google Cloud Storage URI. ARM is emp_local or emp_gcs, respectively. BED and PGEN are input file prefixes, OUT is the output directory and PREFIX is the PLINK output prefix. For Hail, mt = hl.read_matrix_table(MT), where MT is the MatrixTable URI. The timed calls collected the selected QC fields or PC scores with to_pandas().

#### Supplementary Table 11 (continued)

##### *Windowed LD and LD pruning (Fig. 2c,d)*

The LD benchmarks used 250-kb windows and an $r^2$ threshold of 0.5. The empiROAR commands use the fast bound for both analyses and approximate maximal independent set pruning for panel d.

| Tool and input | Command or Hail Python call |
| --- | --- |
| **Windowed LD** | |
| empiROAR · ROAR | empiroar --threads 16 ld --genetic-data ROAR --output OUT/ld_pairs.parquet --window-kb 250 --window-variants 99999 --window-r2 0.5 --metrics r2 --target-chromosomes chr21 --r2-bound-skip fast --ld-pack-mode all |
| PLINK 2 · PGEN | plink2 --pfile PGEN --r2-unphased cols=id --ld-window-kb 250 --ld-window 99999 --ld-window-r2 0.5 --chr CHR --allow-extra-chr --out PREFIX --threads 16 |
| PLINK 2 · BED | plink2 --bfile BED --r2-unphased cols=id --ld-window-kb 250 --ld-window 99999 --ld-window-r2 0.5 --chr CHR --allow-extra-chr --out PREFIX --threads 16 |
| PLINK 1.9 · BED | plink --bfile BED --r2 --ld-window-kb 250 --ld-window 99999 --ld-window-r2 0.5 --chr CHR --allow-extra-chr --out PREFIX --threads 16 |
| Hail · MatrixTable | bm = hl.ld_matrix(mt.GT.n_alt_alleles(), mt.locus, radius=250000) ** 2<br>et = bm.entries()<br>et = et.filter((et.i < et.j) & (et.entry >= 0.5)) |
| **LD pruning** | |
| empiROAR · ROAR | empiroar --threads 16 ld-prune --genetic-data ROAR --output OUT --window-kb 250 --window-variants 99999 --r2 0.5 --prune-mode approx-mis --target-chromosomes chr21 --r2-bound-skip fast --ld-pack-mode all |
| PLINK 2 · PGEN | plink2 --pfile PGEN --indep-pairwise 250kb 0.5 --chr CHR --allow-extra-chr --out PREFIX --threads 16 |
| PLINK 2 · BED | plink2 --bfile BED --indep-pairwise 250kb 0.5 --chr CHR --allow-extra-chr --out PREFIX --threads 16 |
| PLINK 1.9 · BED | plink --bfile BED --indep-pairwise 250kb 1 0.5 --chr CHR --allow-extra-chr --out PREFIX --threads 16 |
| Hail · MatrixTable | hl.ld_prune(mt.GT, r2=0.5, bp_window_size=250000) |

CHR is the chromosome 21 label from the PLINK input. Hail restricted both LD analyses to biallelic variants. For windowed LD it collected upper-triangle variant pairs and squared correlations, and for pruning it collected the retained variant IDs. Both Hail runs reached the eight-hour time limit, so the plotted times are lower bounds.

#### Supplementary Table 12. Commands used to benchmark association test

##### *Allelic Fisher exact tests*

We compared two-sided Fisher exact tests for eight binary traits without covariates. empiROAR tested all traits in one pass. Setting the minimum cell count above the largest possible count routed every variant to the exact test.

| Tool and input | Command or Hail Python call |
| --- | --- |
| **Fisher exact test** | |
| empiROAR · ROAR | empiroar --threads 16 gwas --genetic-data in/data.roar --phenotype-data in/pheno.tsv --sample-id-column person_id --trait-type binary --min-mac-filter 6 --min-effective-mac-filter 0 --working-dir emp_work --output out/gwas --write-mode overwrite --min-cell-count 2000000000 --firth-threshold 0 |
| PLINK 1.9 · BED | plink --bfile in/bed/data --pheno in/pheno_plink19.txt --all-pheno --assoc fisher counts --mac 6 --allow-no-sex --allow-extra-chr --threads 16 --out out/fet |
| **Independent case and control allele counts** | |
| PLINK 2 · PGEN | plink2 --pfile in/pgen/data --allow-extra-chr --threads 16 --extract in/mac_gt5.txt --keep in/keep/{trait}_cases.txt --freq counts --out out/{trait}.cases<br>plink2 --pfile in/pgen/data --allow-extra-chr --threads 16 --extract in/mac_gt5.txt --keep in/keep/{trait}_controls.txt --freq counts --out out/{trait}.controls |

For each trait, we ran PLINK 2 separately in cases and controls (16 calls total) to obtain the allele counts used to reconstruct the reference $2 \times 2$ tables. These calls returned counts only. Binary phenotypes were coded 0/1 for empiROAR and Hail and 1/2 for PLINK. Braces around trait indicate the phenotype name substituted for each run.

#### Supplementary Table 12 (continued)

##### *Logistic regression for binary traits*

Logistic models included ten PCs. We compared each tool’s fallback configuration and separately benchmarked score testing and Firth regression.

| Tool and input | Command or Hail Python call |
| --- | --- |
| **Score testing with Firth fallback** | |
| empiROAR · ROAR | empiroar --threads 16 gwas --genetic-data in/data.roar --phenotype-data in/pheno.tsv --sample-id-column person_id --trait-type binary --min-mac-filter 6 --min-effective-mac-filter 0 --working-dir emp_work --output out/gwas --write-mode overwrite --covariate-data in/pcs.tsv --min-cell-count 0 --firth-threshold 0.005 --firth-se wald |
| **Case–control residualization with and without Firth fallback** | |
| PLINK 2 · PGEN | plink2 --pfile in/pgen/data --allow-extra-chr --threads 16 --extract in/mac_gt5.txt --pheno in/pheno_plink2.txt --covar in/pcs_plink.txt --covar-variance-standardize --glm cc-residualize hide-covar cols=+a1count,+a1countcc,+totallelecc,+beta,+firth,+err --out out/cc |
| PLINK 2 · PGEN | plink2 --pfile in/pgen/data --allow-extra-chr --threads 16 --extract in/mac_gt5.txt --pheno in/pheno_plink2.txt --covar in/pcs_plink.txt --covar-variance-standardize --glm no-firth cc-residualize hide-covar cols=+a1count,+a1countcc,+totallelecc,+beta,+firth,+err --out out/cc |
| **Score testing alone** | |
| empiROAR · ROAR | empiroar --threads 16 gwas --genetic-data in/data.roar --phenotype-data in/pheno.tsv --sample-id-column person_id --trait-type binary --min-mac-filter 6 --min-effective-mac-filter 0 --working-dir emp_work --output out/gwas --write-mode overwrite --covariate-data in/pcs.tsv --min-cell-count 0 --firth-threshold 0 |
| **Firth regression for every variant** | |
| empiROAR · ROAR | empiroar --threads 16 gwas --genetic-data in/data.roar --phenotype-data in/pheno.tsv --sample-id-column person_id --trait-type binary --min-mac-filter 6 --min-effective-mac-filter 0 --working-dir emp_work --output out/gwas --write-mode overwrite --covariate-data in/pcs.tsv --min-cell-count 0 --firth-threshold 2 --firth-se wald |

empiROAR applied Firth regression when the score-test P value was $<0.005$ in the fallback benchmark. Thresholds of 0 and 2 selected score testing alone and Firth testing for all variants, respectively. PLINK 2 used its own fallback rule.

#### Supplementary Table 12 (continued)

##### *Linear regression for quantitative traits*

We analyzed eight quantitative traits with ten PC covariates. For plotted runs, each trait was missing in a different 1% of the cohort (4,440 participants), leaving 439,560 observations per trait. The complete-trait runs used the corresponding phenotype files without the _miss suffix for empiROAR and PLINK 2.

| Tool and input | Command or Hail Python call |
| --- | --- |
| **Ordinary least squares** | |
| empiROAR · ROAR | empiroar --threads 16 gwas --genetic-data in/data.roar --phenotype-data in/pheno_qt_miss.tsv --sample-id-column person_id --trait-type quantitative --min-mac 6 --min-effective-mac-filter 0 --working-dir emp_work --output out/gwas --write-mode overwrite --covariate-data in/pcs.tsv |
| PLINK 2 · PGEN | plink2 --pfile in/pgen/data --allow-extra-chr --threads 16 --extract in/mac_gt5.txt --pheno in/pheno_qt_miss_plink2.txt --covar in/pcs_plink.txt --covar-variance-standardize --glm hide-covar cols=+a1count,+beta,+err --out out/lin |
| **Quantitative-trait residualization** | |
| PLINK 2 · PGEN | plink2 --pfile in/pgen/data --allow-extra-chr --threads 16 --extract in/mac_gt5.txt --pheno in/pheno_qt_miss_plink2.txt --covar in/pcs_plink.txt --covar-variance-standardize --glm qt-residualize hide-covar cols=+a1count,+beta,+err --out out/lin |
| **PLINK 1.9 linear regression** | |
| PLINK 1.9 · BED | plink --bfile in/bed/data --pheno in/pheno_qt_plink19.txt --all-pheno --covar in/pcs_plink19.txt --linear hide-covar --ci 0.95 --extract in/mac_limited.txt --allow-no-sex --allow-extra-chr --threads 16 --out out/lin |

empiROAR used a normal reference distribution for ordinary least-squares P values, and PLINK 2 used Student’s t. For PLINK 1.9, we timed all eight traits on 5,000 evenly spaced variants and projected runtime to the full panel by multiplying by 434,113/5,000.

#### Supplementary Table 12 (continued)

##### *Hail association tests and software versions*

Each timed Hail run began with reading the MatrixTable and ended with writing the selected result. The logistic call was run once for each test setting across all eight binary traits. For linear regression, the grouping of traits determined which samples contributed to each fit.

| Tool and input | Command or Hail Python call |
| --- | --- |
| **Read genotypes, restrict variants, and attach phenotypes and PCs** | |
| Hail · MatrixTable | mt = hl.read_matrix_table("chr22_T4_seed42.mt")<br>mt = mt.filter_rows(hl.literal(set(mac_gt5_ids)).contains(mt.rsid))<br>mt = mt.annotate_cols(ph=pheno_ht[mt.s], pc=pcs_ht[mt.s])<br>x = mt.GT.n_alt_alleles()<br>covariates = [1.0] + [mt.pc[f"PC{i}"] for i in range(1, 11)] |
| **Logistic regression** | |
| Hail · MatrixTable | res = hl.logistic_regression_rows(test=test, y=[mt.ph[t] for t in traits], x=x, covariates=covariates, pass_through=["rsid"]) |
| **Linear regression with complete traits** | |
| Hail · MatrixTable | res = hl.linear_regression_rows(y=[mt.ph[t] for t in traits], x=x, covariates=covariates, pass_through=["rsid"]) |
| **Linear regression with disjoint missingness** | |
| Hail · MatrixTable | res = hl.linear_regression_rows(y=[[mt.ph[t]] for t in traits], x=x, covariates=covariates, pass_through=["rsid"]) |
| **Write results for the selected test** | |
| Hail · MatrixTable | res.write("result.ht", overwrite=True) |

For logistic regression, test took the values "wald", "lrt", "score", and "firth". Phenotype and PC tables were keyed by participant ID. The Databricks benchmarks used Hail 0.2.134-952ae203dbbe on Runtime 14.3, PLINK 2 v2.0.0-a.7.11LM AVX2 Intel (1 October 2026), and PLINK 1.9 v1.9.0 (27 September 2026). empiROAR used 0.2.4.dev22+863c420d for binary traits and 0.2.4.dev218+c3edf952a for full ordinary least squares.

**Supplementary Table 13. *TCF7L2* association with type 2 diabetes across All of Us releases**

phecodeX EM_202.2. Variant chr10:112998590:C:T (effect allele T, ALT). The association reached genome-wide significance in the AFR-like group in AxAoU CDRv8.

| Group | Analysis and sample | CDR | Cases | Controls | OR | P (SPA) |
|---|---|---|---|---|---|---|
| **AFR-like** | Published AxAoU GWAS | v8 | 12,769 | 45,110 | 1.25 | $2.0 \times 10^{-43}$ |
| | AxAoU v8 sample, rebuilt | v8 | 12,710 | 44,570 | 1.25 | $3.2 \times 10^{-43}$ |
| | AxAoU v8 sample, updated records | v9 | 13,400 | 44,324 | 1.22 | $1.3 \times 10^{-37}$ |
| | Overlap of v8 and v9 GWAS samples | v9 | — | 41,898 | 1.22 | $2.0 \times 10^{-35}$ |
| | Full v9 GWAS sample | v9 | 14,814 | 51,379 | 1.22 | $7.9 \times 10^{-40}$ |
| | Full v9 set plus pruned v8 participants | v9 | 15,227 | 52,876 | 1.22 | $1.6 \times 10^{-41}$ |
| | Full v9 GWAS sample, empiROAR | v9 | 14,814 | 51,379 | 1.23 | $4.0 \times 10^{-41}$ |
| **AMR-like** | Published AxAoU GWAS | v8 | 10,260 | 40,524 | 1.23 | $3.2 \times 10^{-25}$ |
| | AxAoU v8 sample, rebuilt | v8 | 10,142 | 40,143 | 1.25 | $5.0 \times 10^{-30}$ |
| | AxAoU v8 sample, updated records | v9 | 10,788 | 40,754 | 1.23 | $5.0 \times 10^{-27}$ |
| | Overlap of v8 and v9 GWAS samples | v9 | 10,707 | 40,469 | 1.22 | $3.2 \times 10^{-24}$ |
| | Full v9 GWAS sample | v9 | 13,808 | 54,453 | 1.20 | $2.0 \times 10^{-28}$ |
| | Full v9 set plus pruned v8 participants | v9 | — | 54,485 | 1.20 | $2.5 \times 10^{-28}$ |
| | Full v9 GWAS sample, empiROAR | v9 | 13,808 | 54,453 | 1.21 | $1.6 \times 10^{-28}$ |
| **EUR-like** | Published AxAoU GWAS | v8 | 24,702 | 146,744 | 1.24 | $6.3 \times 10^{-85}$ |
| | AxAoU v8 sample, rebuilt | v8 | 24,426 | 145,130 | 1.24 | $4.0 \times 10^{-87}$ |
| | AxAoU v8 sample, updated records | v9 | 26,429 | 150,748 | 1.24 | $1.6 \times 10^{-91}$ |
| | Overlap of v8 and v9 GWAS samples | v9 | 26,144 | 149,632 | 1.23 | $4.0 \times 10^{-87}$ |
| | Full v9 GWAS sample | v9 | 32,629 | 194,009 | 1.23 | $2.5 \times 10^{-105}$ |
| | Full v9 set plus pruned v8 participants | v9 | — | 194,116 | 1.23 | $4.0 \times 10^{-105}$ |
| | Full v9 GWAS sample, empiROAR | v9 | 32,629 | 194,009 | 1.24 | $1.3 \times 10^{-111}$ |

**OR, odds ratio per effect allele.** P values use the saddlepoint approximation (SPA) and are approximate because they were converted from rounded $-\log_{10}$ P values. The published AxAoU v8 odds ratio uses the SAIGE score approximation. The five logistic refits in each group use the same phecodeX definition, age, sex and 10 principal components (PCs). Refits in the AxAoU v8 sample use v8 PCs. Refits involving the v9 GWAS sample use first-round PCs. The add-back analysis restores v8 participants excluded by v9 centroid pruning. The empiROAR GWAS used whole-genome regression and adjusted for age, $age^2$, sex, sample source, sequencing site and 10 group-specific PCs. A dash marks a case count withheld because its difference from another row would reveal a count of 1–19 participants.

#### Supplementary Table 14. *SLC2A9* association with gout across All of Us releases

phecodeX MS_703.1. Variant chr4:10000237:G:A (effect allele A, ALT). The association reached genome-wide significance in the AFR-like group in AxAoU CDRv8.

| Group | Analysis and sample | CDR | Cases | Controls | OR | P (SPA) |
|---|---|---|---|---|---|---|
| **AFR-like** | Published AxAoU GWAS | v8 | 1,802 | 57,795 | 1.36 | $1.3 \times 10^{-15}$ |
| | AxAoU v8 sample, rebuilt | v8 | — | — | 1.38 | $3.2 \times 10^{-15}$ |
| | AxAoU v8 sample, updated records | v9 | 1,931 | 57,639 | 1.36 | $5.0 \times 10^{-15}$ |
| | Overlap of v8 and v9 GWAS samples | v9 | 1,849 | 54,493 | 1.36 | $7.9 \times 10^{-15}$ |
| | Full v9 GWAS sample | v9 | 2,151 | 66,149 | 1.34 | $1.0 \times 10^{-15}$ |
| | Full v9 set plus pruned v8 participants | v9 | 2,210 | 68,060 | 1.34 | $3.2 \times 10^{-16}$ |
| | Full v9 GWAS sample, empiROAR | v9 | 2,151 | 66,149 | 1.33 | $4.0 \times 10^{-16}$ |
| **AMR-like** | Published AxAoU GWAS | v8 | 562 | 51,730 | 1.43 | $7.9 \times 10^{-8}$ |
| | AxAoU v8 sample, rebuilt | v8 | — | — | 1.48 | $5.0 \times 10^{-8}$ |
| | AxAoU v8 sample, updated records | v9 | 674 | 52,416 | 1.35 | $2.5 \times 10^{-6}$ |
| | Overlap of v8 and v9 GWAS samples | v9 | — | — | 1.35 | $2.5 \times 10^{-6}$ |
| | Full v9 GWAS sample | v9 | 891 | 69,387 | 1.37 | $2.5 \times 10^{-8}$ |
| | Full v9 set plus pruned v8 participants | v9 | — | — | 1.37 | $2.5 \times 10^{-8}$ |
| | Full v9 GWAS sample, empiROAR | v9 | 891 | 69,387 | 1.35 | $2.0 \times 10^{-8}$ |
| **EUR-like** | Published AxAoU GWAS | v8 | 5,028 | 169,555 | 1.40 | $3.2 \times 10^{-43}$ |
| | AxAoU v8 sample, rebuilt | v8 | 4,961 | 167,716 | 1.45 | $7.9 \times 10^{-44}$ |
| | AxAoU v8 sample, updated records | v9 | 5,552 | 175,059 | 1.47 | $1.0 \times 10^{-51}$ |
| | Overlap of v8 and v9 GWAS samples | v9 | 5,464 | 173,708 | 1.47 | $5.0 \times 10^{-51}$ |
| | Full v9 GWAS sample | v9 | 6,745 | 224,371 | 1.47 | $4.0 \times 10^{-63}$ |
| | Full v9 set plus pruned v8 participants | v9 | — | — | 1.47 | $3.2 \times 10^{-63}$ |
| | Full v9 GWAS sample, empiROAR | v9 | 6,745 | 224,371 | 1.42 | $6.3 \times 10^{-63}$ |

**OR, odds ratio per effect allele.** P values use the saddlepoint approximation (SPA) and are approximate because they were converted from rounded $-\log_{10}$ P values. The published AxAoU v8 odds ratio uses the SAIGE score approximation. The five logistic refits in each group use the same phecodeX definition, age, sex and 10 principal components (PCs). Refits in the AxAoU v8 sample use v8 PCs. Refits involving the v9 GWAS sample use first-round PCs. The add-back analysis restores v8 participants excluded by v9 centroid pruning. The empiROAR GWAS used whole-genome regression and adjusted for age, $age^2$, sex, sample source, sequencing site and 10 group-specific PCs. The first two AMR-like logistic refits used Firth penalization for effect estimation. Dashes indicate that case and control counts were withheld together to prevent small participant counts from being inferred across sample sets.

**Supplementary Figure 1. Genetic analysis capabilities of empiROAR and other toolkits**

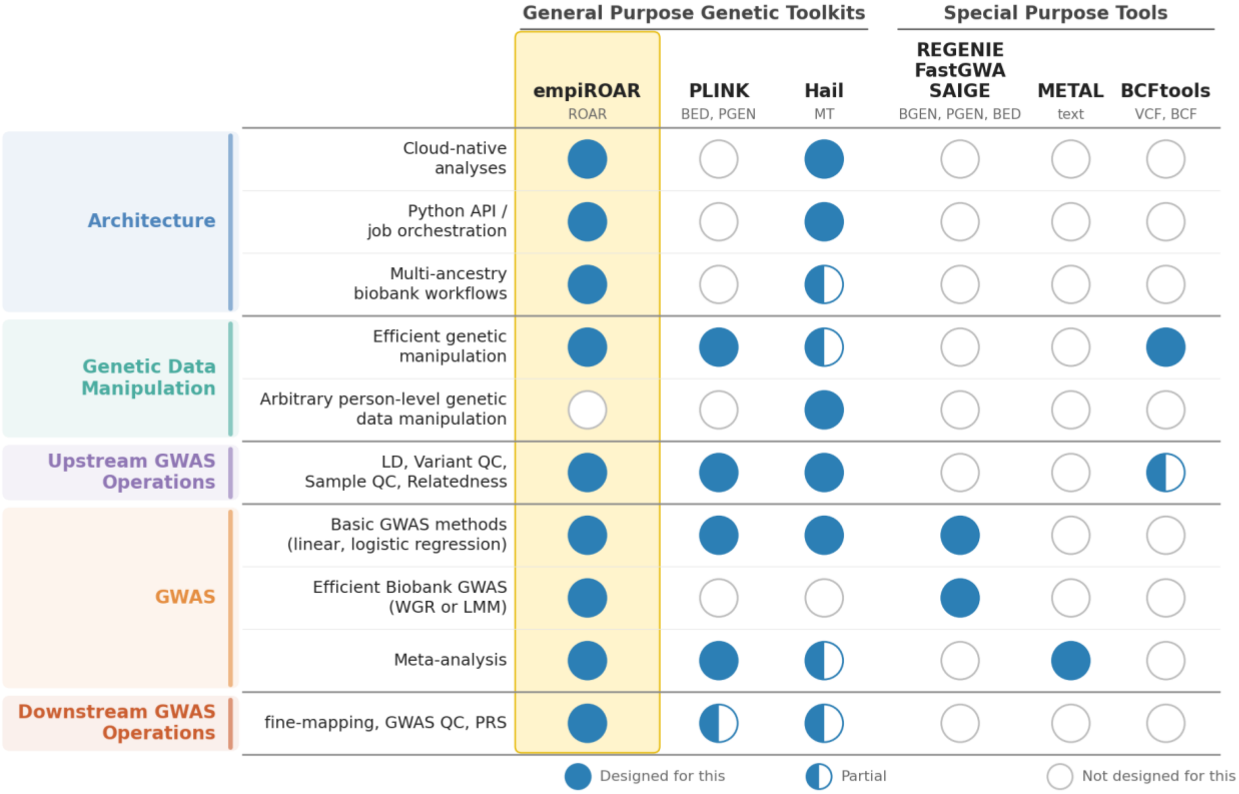

| | | General Purpose Genetic Toolkits | | | Special Purpose Tools | | |
|---|---|---|---|---|---|---|---|
| | | **empiROAR**<br>ROAR | **PLINK**<br>BED, PGEN | **Hail**<br>MT | **REGENIE<br>FastGWA<br>SAIGE**<br>BGEN, PGEN, BED | **METAL**<br>text | **BCFtools**<br>VCF, BCF |
| **Architecture** | Cloud-native analyses | ● | ○ | ● | ○ | ○ | ○ |
| | Python API / job orchestration | ● | ○ | ● | ○ | ○ | ○ |
| | Multi-ancestry biobank workflows | ● | ○ | ◐ | ○ | ○ | ○ |
| **Genetic Data Manipulation** | Efficient genetic manipulation | ● | ● | ◐ | ○ | ○ | ● |
| | Arbitrary person-level genetic data manipulation | ○ | ○ | ● | ○ | ○ | ○ |
| **Upstream GWAS Operations** | LD, Variant QC, Sample QC, Relatedness | ● | ● | ● | ○ | ○ | ◐ |
| **GWAS** | Basic GWAS methods (linear, logistic regression) | ● | ● | ● | ● | ○ | ○ |
| | Efficient Biobank GWAS (WGR or LMM) | ● | ○ | ○ | ● | ○ | ○ |
| | Meta-analysis | ● | ● | ◐ | ○ | ● | ○ |
| **Downstream GWAS Operations** | fine-mapping, GWAS QC, PRS | ● | ◐ | ◐ | ○ | ○ | ○ |

● Designed for this ◐ Partial ○ Not designed for this

Rows group operations by workflow stage, from cloud access and genotype manipulation through GWAS and downstream analysis. Filled, half-filled, and open circles indicate that a tool was designed for the operation, provides partial support, or was not designed for the operation, respectively.

**Supplementary Figure 2. Conventional workflow for multi-ancestry GWAS and meta-analysis**

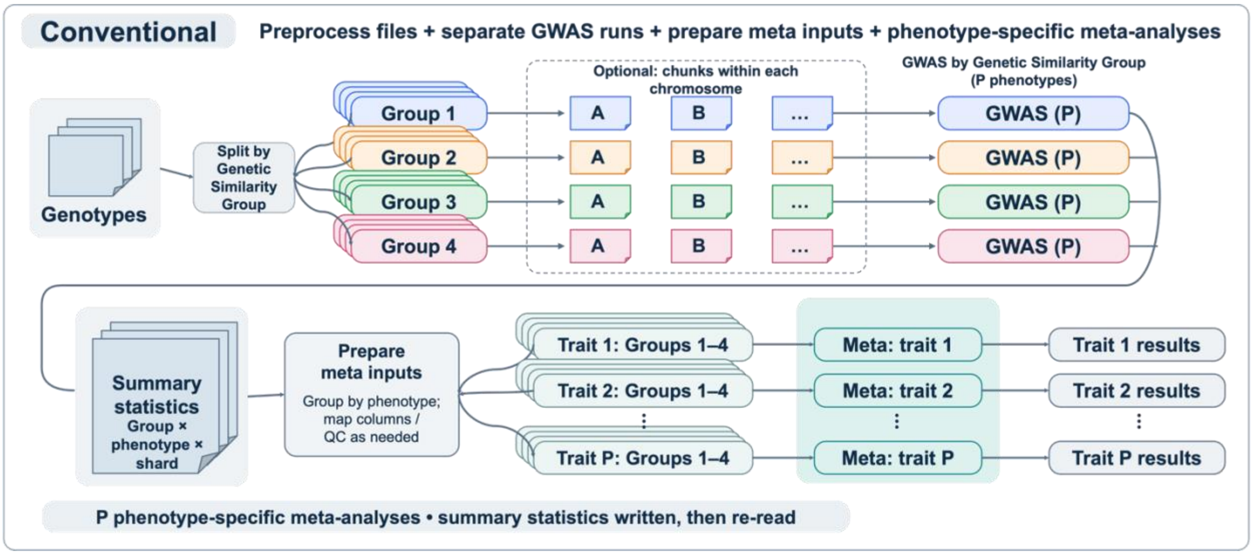


Conventionally, genotypes are split by genetic similarity group and chromosome or region before association testing. Group-specific GWAS jobs produce summary statistics that are subsequently combined by phenotype in a separate meta-analysis.

### Supplementary Figure 3. Effect of sample order on QC and genotype retrieval

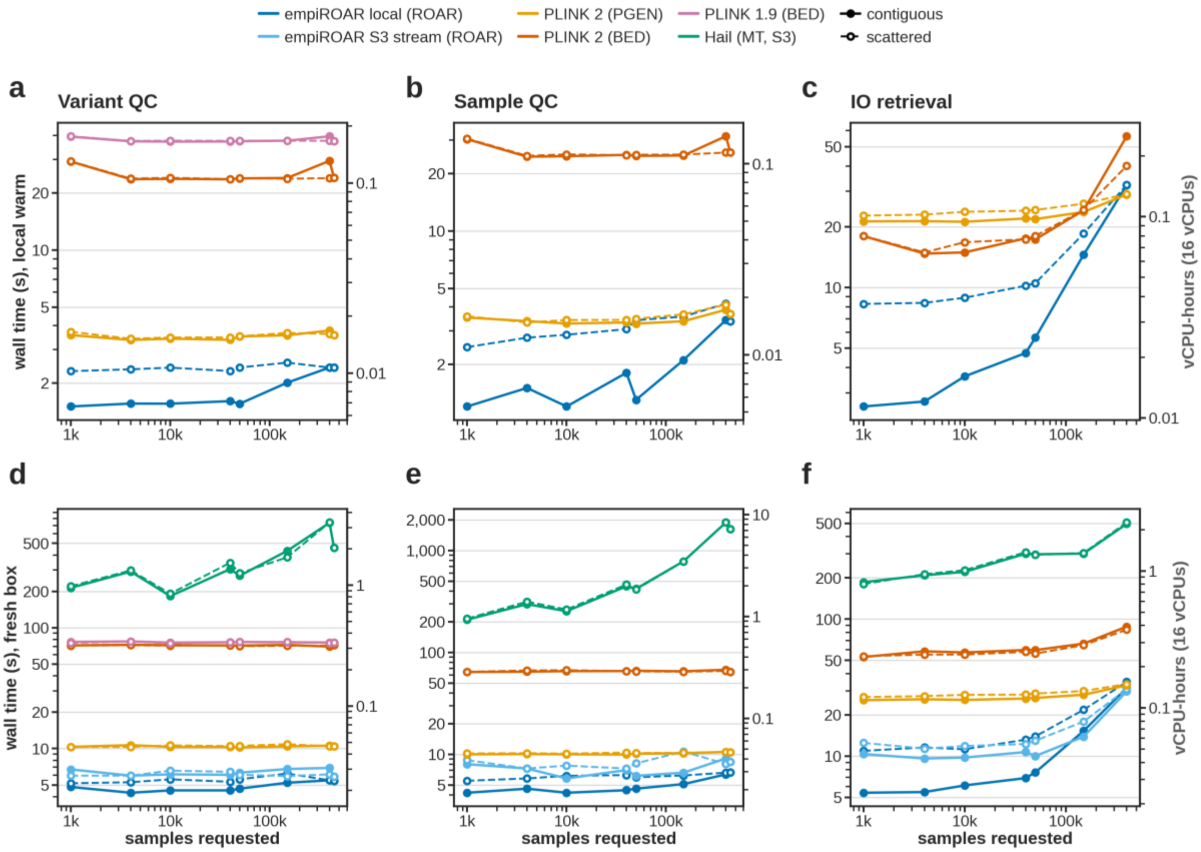


We selected either contiguous or scattered samples from simulated chromosome 22 data (444,000 participants and 572,712 variants). **(a–c)** Runtime for variant QC, sample QC, and retrieval of all variants for the selected samples with input already staged locally. **(d–f)** End-to-end times for the same queries on a fresh instance, including staging for tools that require local input. Solid lines with filled symbols indicate contiguous samples and dashed lines with open symbols indicate scattered samples.

**Supplementary Figure 4. Peak memory use during QC of contiguous and scattered samples**

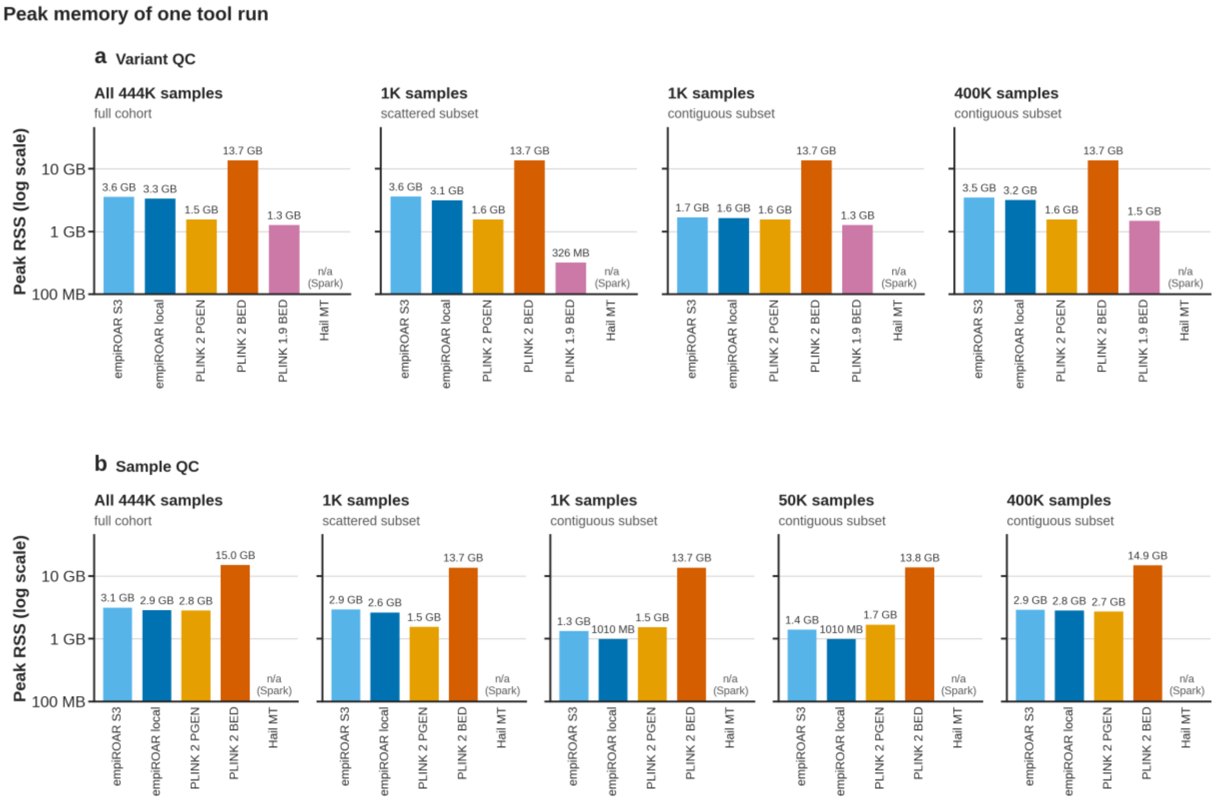



Peak resident memory is shown for **(a)** variant QC and **(b)** sample QC as the number of selected samples increases. Contiguous and scattered subsets are compared with the full cohort. The process-level monitor did not capture memory used by Hail’s Spark JVM.

#### Supplementary Figure 5. Variant QC across multiple sample sets in a single pass

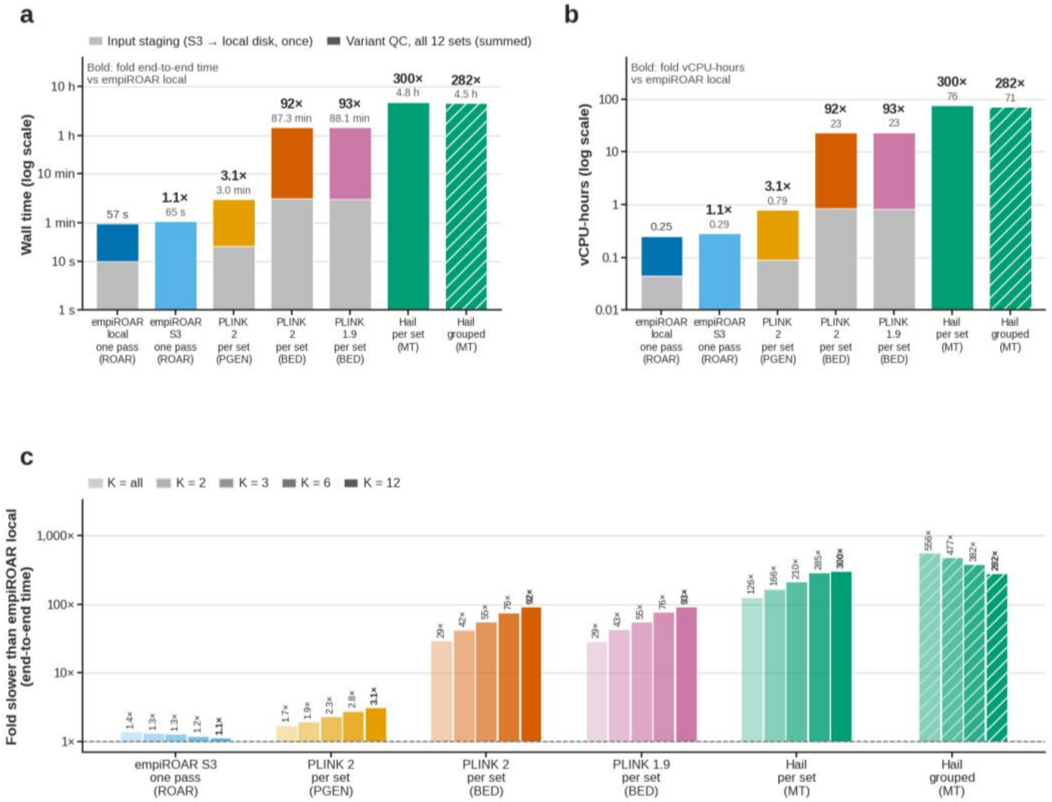


We computed allele frequencies, missingness, and Hardy–Weinberg equilibrium statistics using 2,798,216 simulated chromosome 1 variants in 444,000 participants. **(a,b)** Wall time and vCPU-hours for 12 disjoint sample sets, comparing empiROAR’s single pass with per-set runs and Hail’s grouped analysis. Gray segments indicate staging. **(c)** End-to-end runtime relative to local empiROAR as the number of sample sets varies.

### Supplementary Figure 6. Peak memory use during GWAS preparation

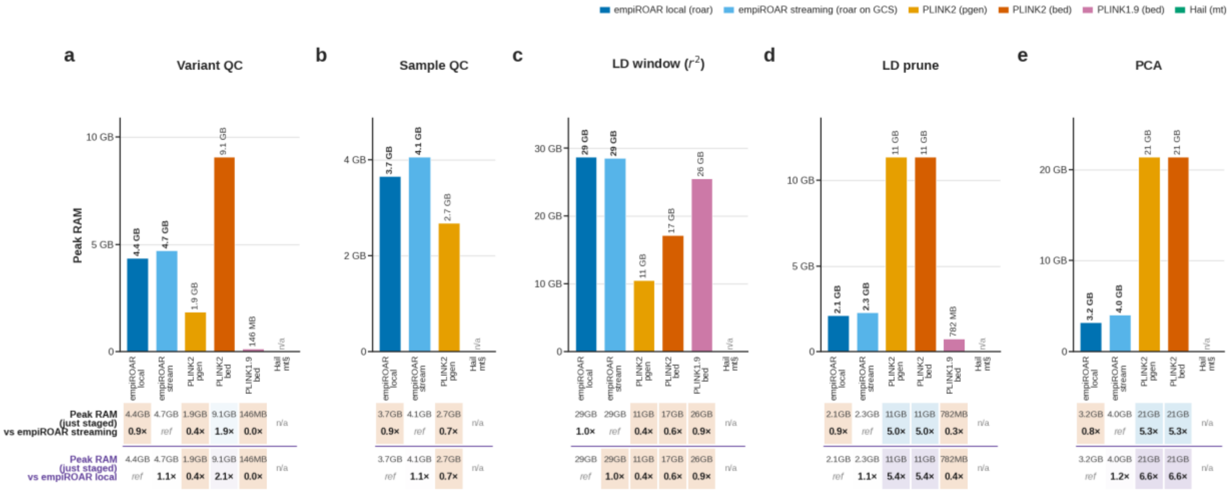



Peak resident memory is shown for **(a)** variant QC, **(b)** sample QC, **(c)** windowed LD estimation, **(d)** LD pruning, and **(e)** principal component analysis. Bars identify the tool, input format, and access mode. Process-level measurements exclude memory used by Hail’s Spark JVM.

**Supplementary Figure 7. Sample quality control in the All of Us cohort**

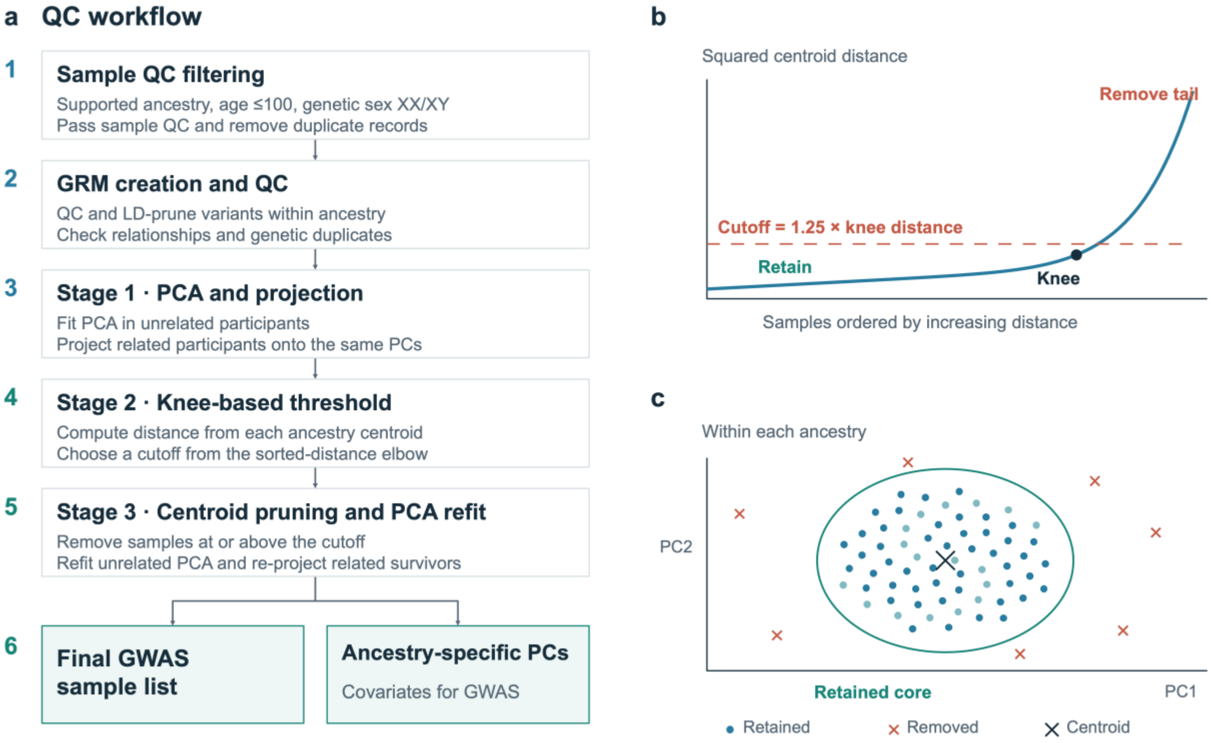


(a) The workflow shows initial participant exclusions and subsequent filtering within each genetic similarity group. Principal components (PCs) are fitted in unrelated participants and projected into related participants. (b,c) Distance from the group centroid is used to identify outliers before PCs are refitted in the retained sample set.

#### Supplementary Figure 8. Centroid-based sample filtering in the AFR-like group

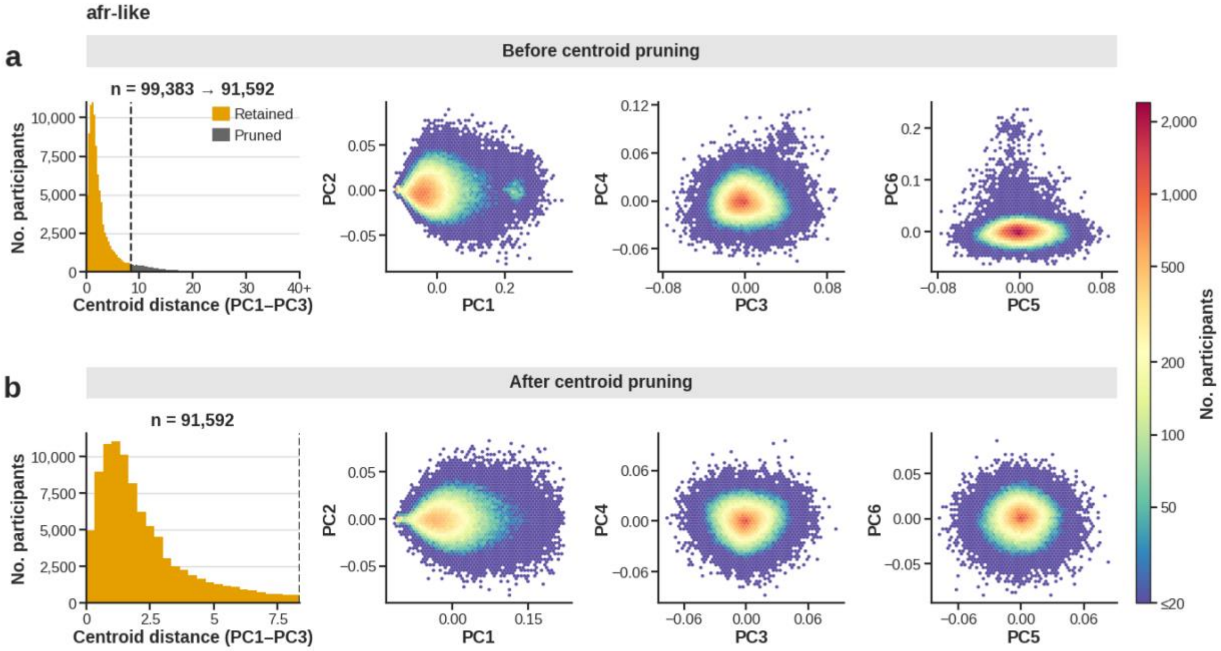



Principal component (PC) distributions are shown for AFR-like All of Us participants **(a)** before and **(b)** after excluding outliers. Histograms show distance from the within-group centroid, with the cutoff marked in the unfiltered distribution. Paired PC projections show the distribution of participants before and after filtering.

### Supplementary Figure 9. Centroid-based sample filtering in the AMR-like group

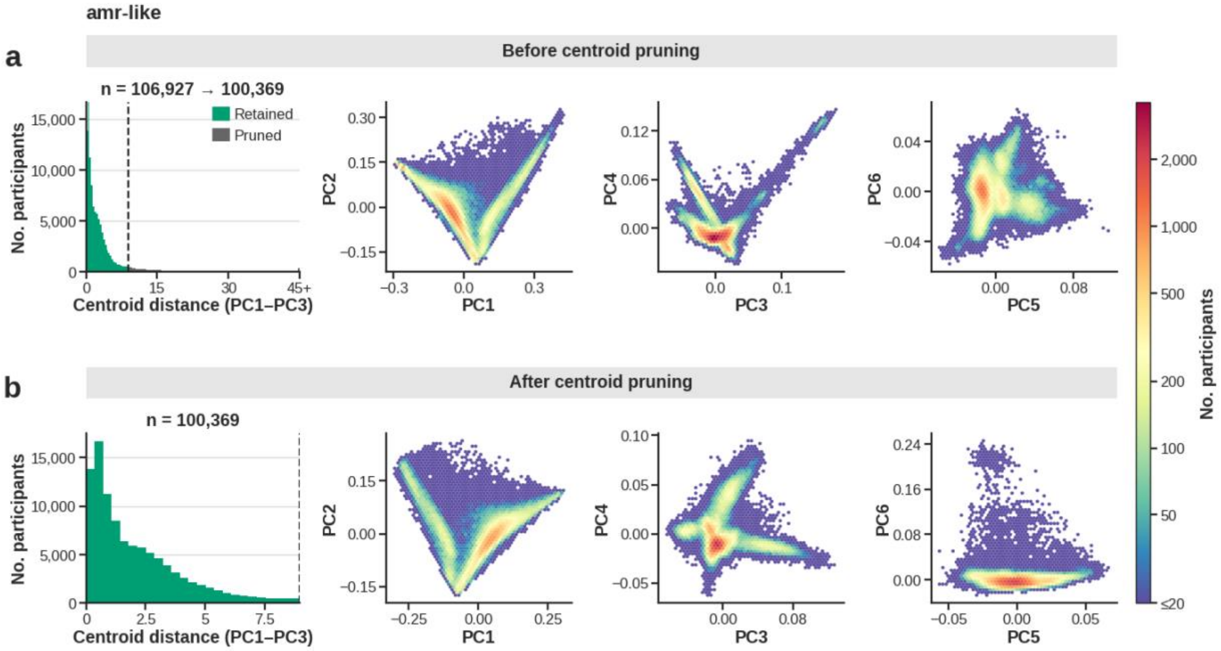


Principal component (PC) distributions are shown for AMR-like All of Us participants **(a)** before and **(b)** after excluding outliers. Histograms show distance from the within-group centroid, with the cutoff marked in the unfiltered distribution. Paired PC projections show the distribution of participants before and after filtering.

**Supplementary Figure 10. Centroid-based sample filtering in the EAS-like group**

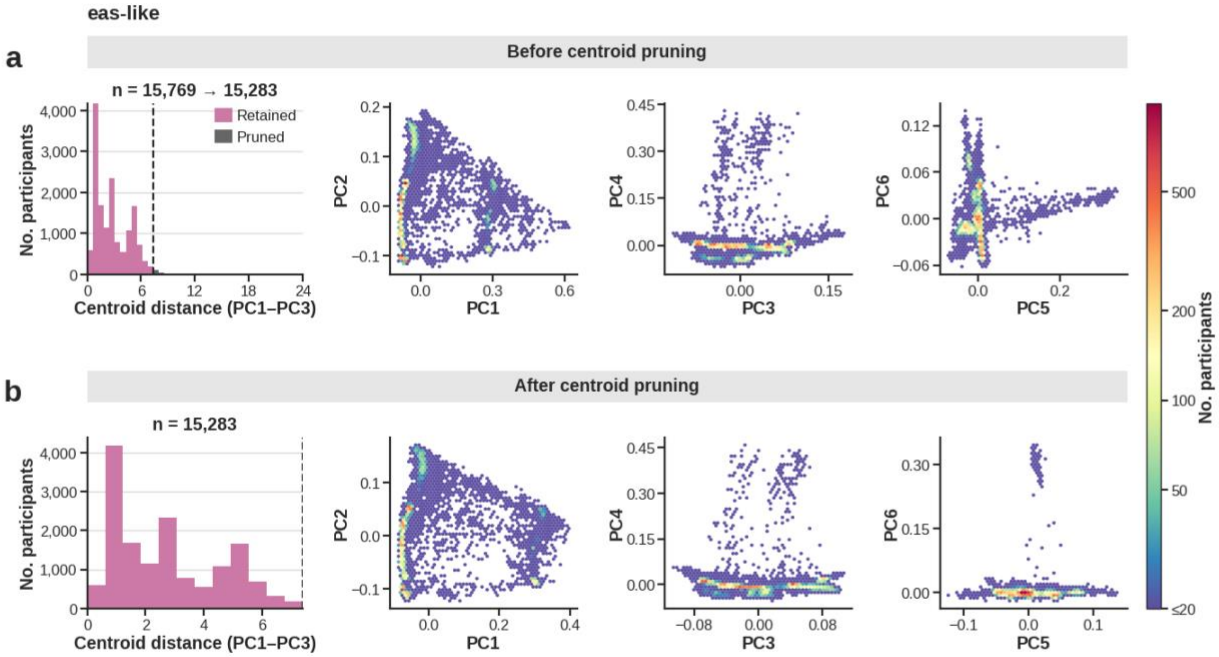


Principal component (PC) distributions are shown for EAS-like All of Us participants **(a)** before and **(b)** after excluding outliers. Histograms show distance from the within-group centroid, with the cutoff marked in the unfiltered distribution. Paired PC projections show the distribution of participants before and after filtering.

**Supplementary Figure 11. Centroid-based sample filtering in the EUR-like group**

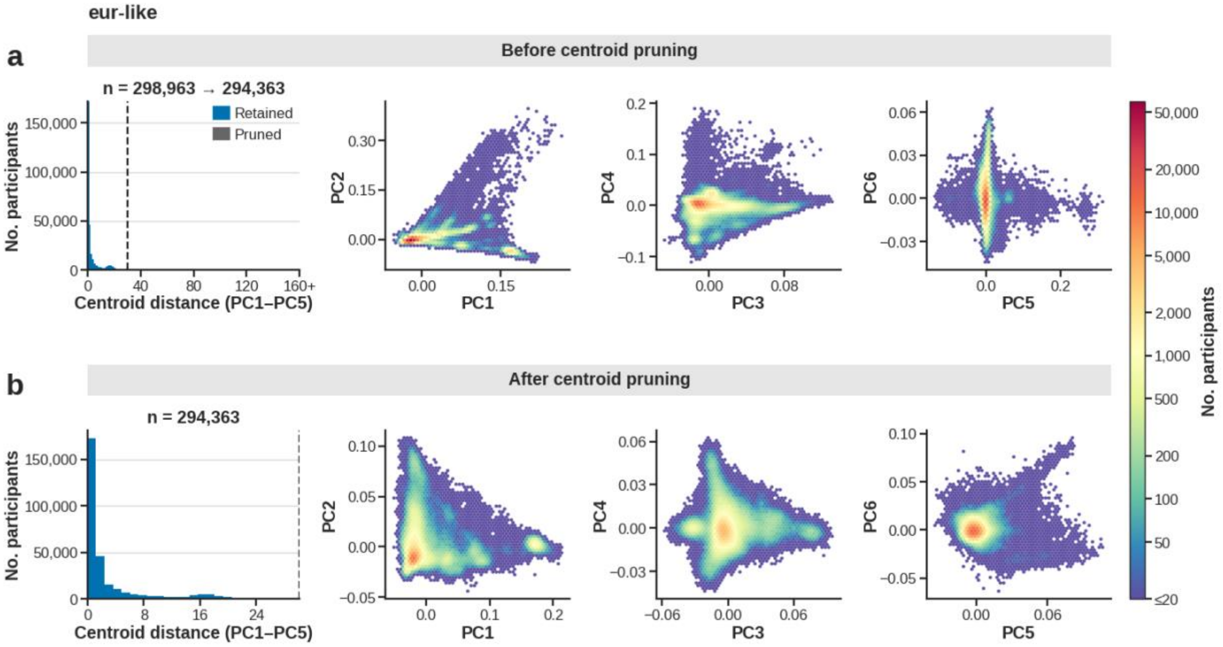


Principal component (PC) distributions are shown for EUR-like All of Us participants **(a)** before and **(b)** after excluding outliers. Histograms show distance from the within-group centroid, with the cutoff marked in the unfiltered distribution. Paired PC projections show the distribution of participants before and after filtering.

**Supplementary Figure 12. Centroid-based sample filtering in the MID-like group**

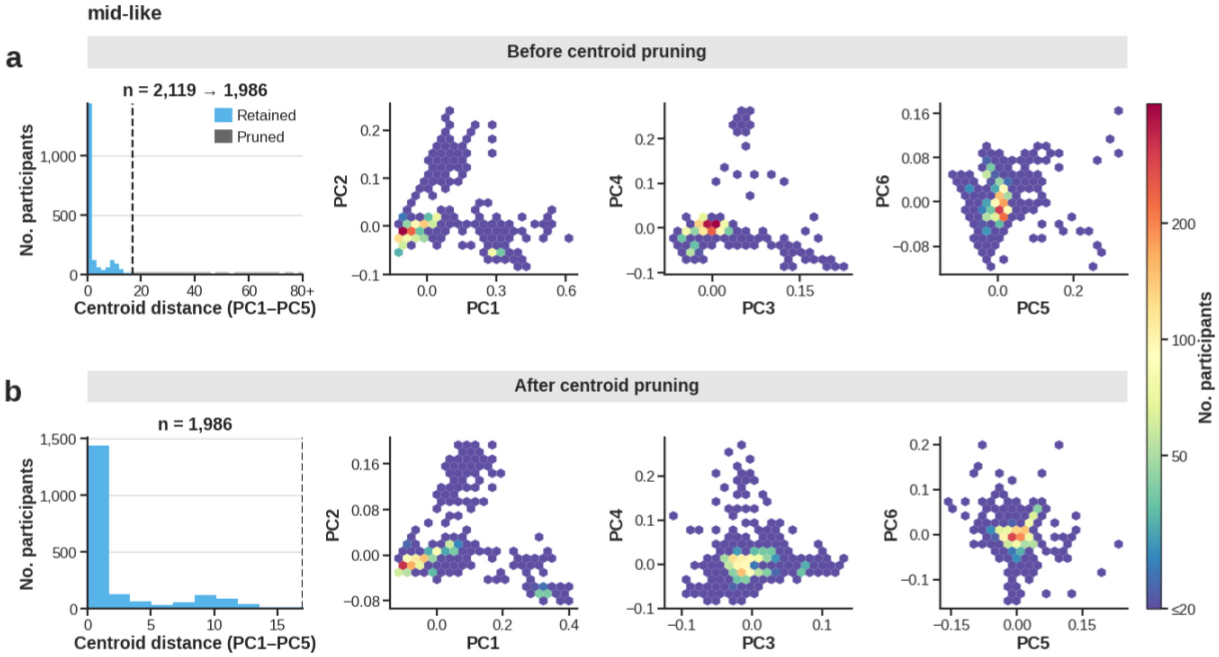


Principal component (PC) distributions are shown for MID-like All of Us participants **(a)** before and **(b)** after excluding outliers. Histograms show distance from the within-group centroid, with the cutoff marked in the unfiltered distribution. Paired PC projections show the distribution of participants before and after filtering.

**Supplementary Figure 13. Centroid-based sample filtering in the SAS-like group**

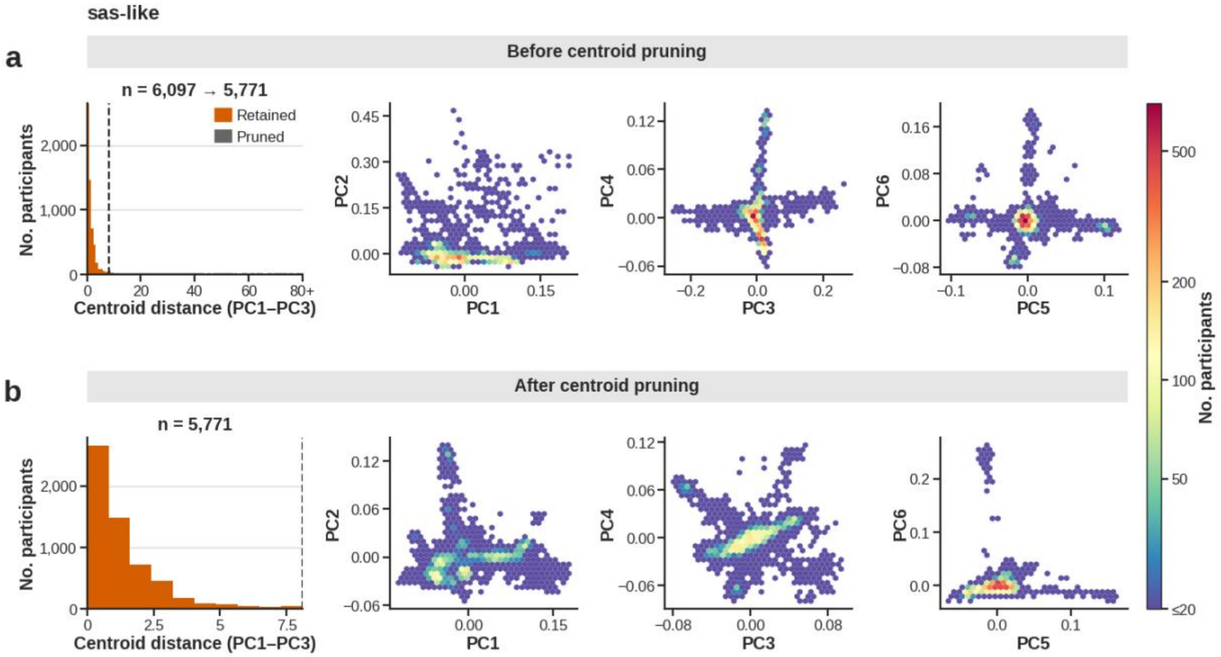



Principal component (PC) distributions are shown for SAS-like All of Us participants **(a)** before and **(b)** after excluding outliers. Histograms show distance from the within-group centroid, with the cutoff marked in the unfiltered distribution. Paired PC projections show the distribution of participants before and after filtering.

**Supplementary Figure 14. Effect of PC-associated marker filtering on AMR-like and EAS-like relatedness estimates**

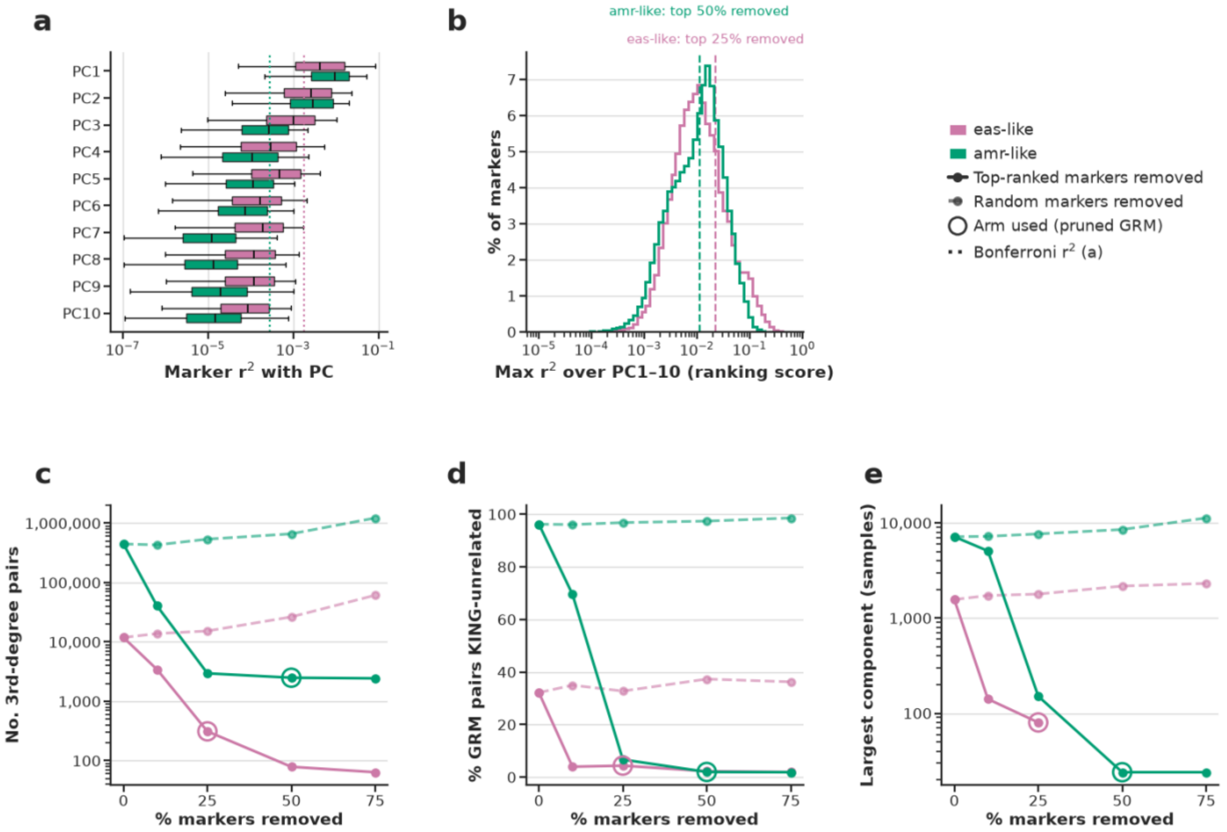



**(a)** Distribution of marker $r^2$ with each of the first 10 within-group principal components (PCs). Dotted lines mark the group-specific Bonferroni thresholds. **(b)** Distribution of each marker’s maximum $r^2$ across the 10 PCs. Dashed lines mark the cutoffs for removing the top 50% of markers in AMR-like participants (green) and the top 25% in EAS-like participants (pink). Panels c–e compare removal of the top-ranked markers (solid lines) with random removal of the same fractions (dashed lines). Outcomes are the number of pairs in the third-degree GRM range **(c)**, the percentage of GRM pairs classified as unrelated by KING-robust **(d)** and the number of participants in the largest connected component of the relatedness graph **(e)**. Open circles mark the pruned GRM used for each group.

#### Supplementary Figure 15. Interchromosomal LD across six genetic similarity groups

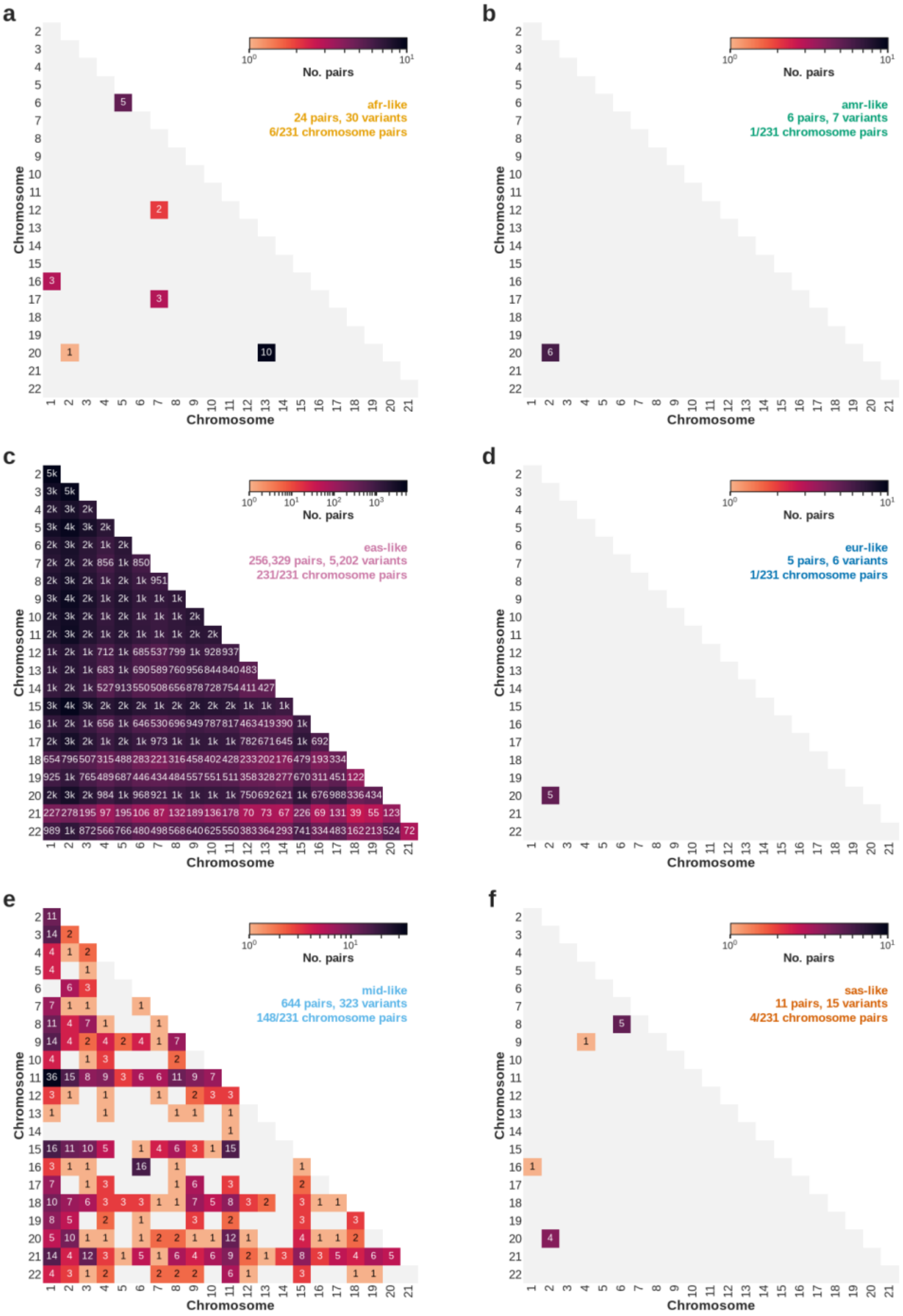



Heatmaps show the number of common array variant pairs with $r^2 \geq 0.10$ for each pair of autosomes in the **(a)** AFR-like, **(b)** AMR-like, **(c)** EAS-like, **(d)** EUR-like, **(e)** MID-like, and **(f)** SAS-like groups. Counts are based on the unrelated participants and marker panels described in Supplementary Table 10. Color scales are shown for each group.

### Supplementary Figure 16. Interchromosomal LD and genetic structure in the EAS-like group

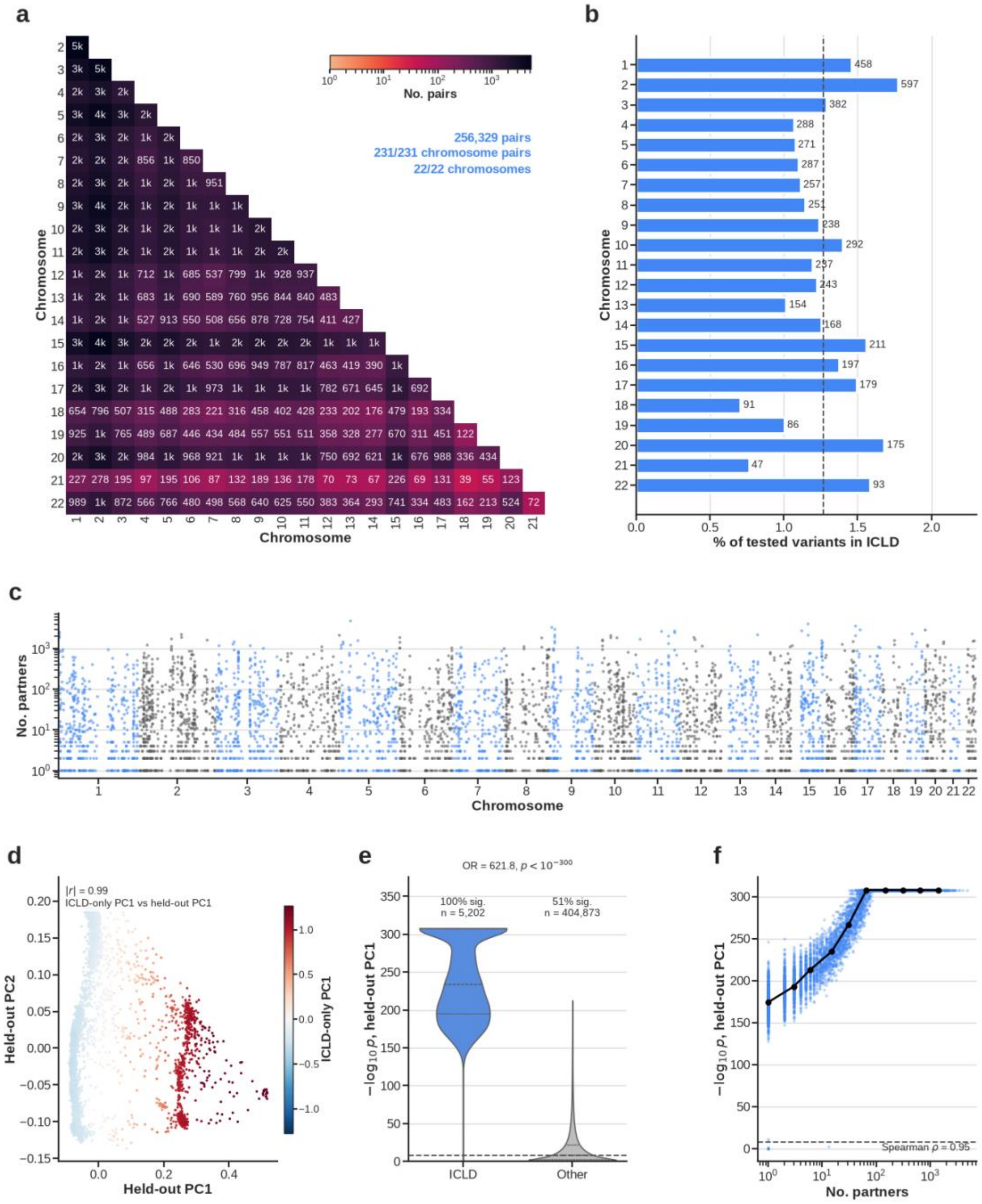


**(a)** Counts of interchromosomal LD (ICLD) pairs with $r^2 \geq 0.10$ by chromosome pair. **(b)** Percentage of tested variants involved in ICLD by chromosome and **(c)** number of partners by genomic position. **(d)** PCs from a marker panel excluding ICLD variants, colored by PC1 calculated using only ICLD variants. Association with PC1 from the held-out panel, shown by **(e)** ICLD status and by **(f)** number of interchromosomal partners.

### Supplementary Figure 17. Single-trait and batched whole-genome regression for binary traits

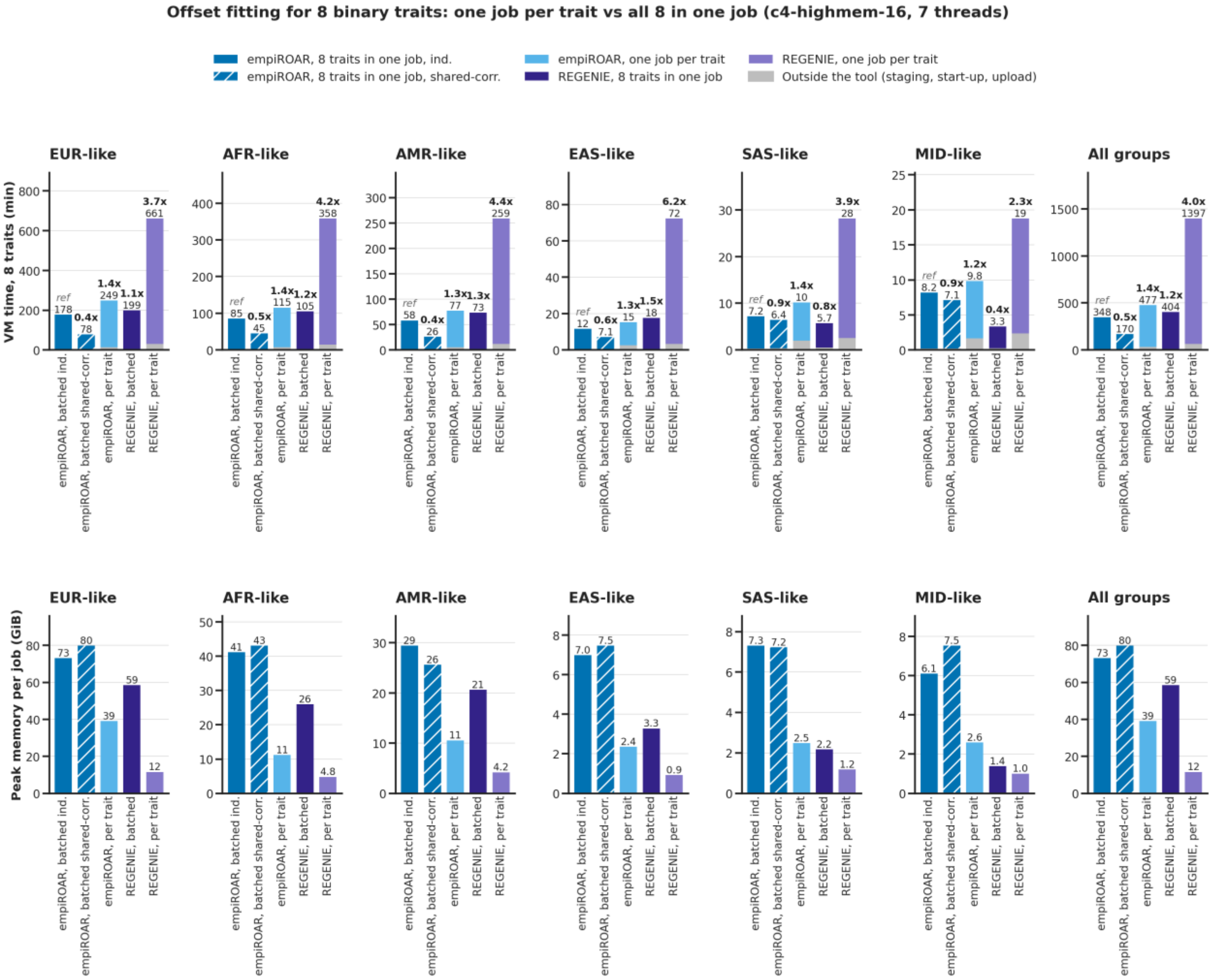



We fitted whole-genome regression models for eight binary traits with empiROAR and REGENIE, either in one job or in a separate job for each trait. The batched empiROAR runs used independent or shared-corrected fits. Upper panels show total VM time for the eight traits in each genetic similarity group and across all groups. Gray indicates time spent staging data, starting jobs and uploading results. Lower panels show peak memory per job (GiB).

#### Supplementary Figure 18. Step 1 runtime and peak memory for binary traits

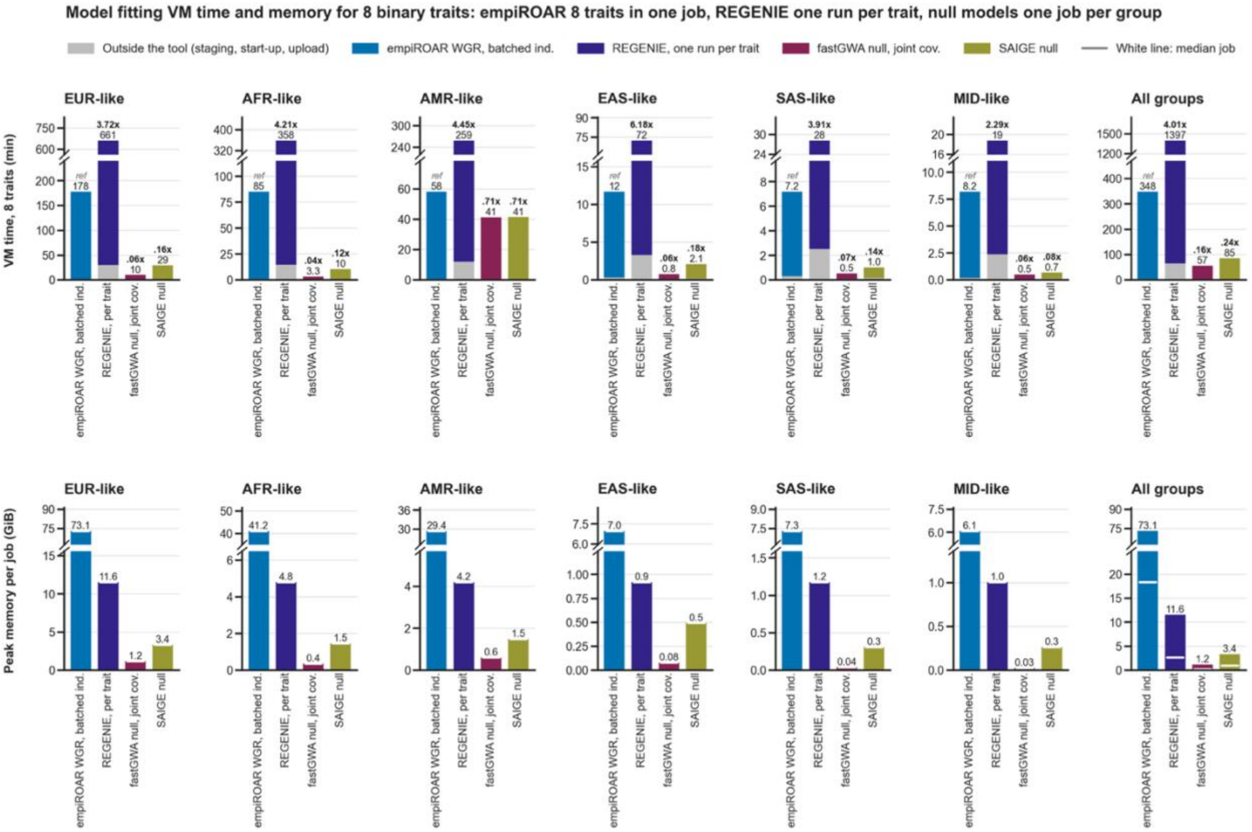


For each genetic similarity group, empiROAR fitted whole-genome regression models for all eight binary traits in one job using independent fits. REGENIE fitted each trait in a separate job. fastGWA-GLMM (joint covariate adjustment) and SAIGE fitted trait-specific null models, with one job per group for each tool. Upper panels show total VM time for the eight traits, including job overhead in gray. Lower panels show peak memory per job (GiB).

#### Supplementary Figure 19. Single-trait and batched whole-genome regression for quantitative traits

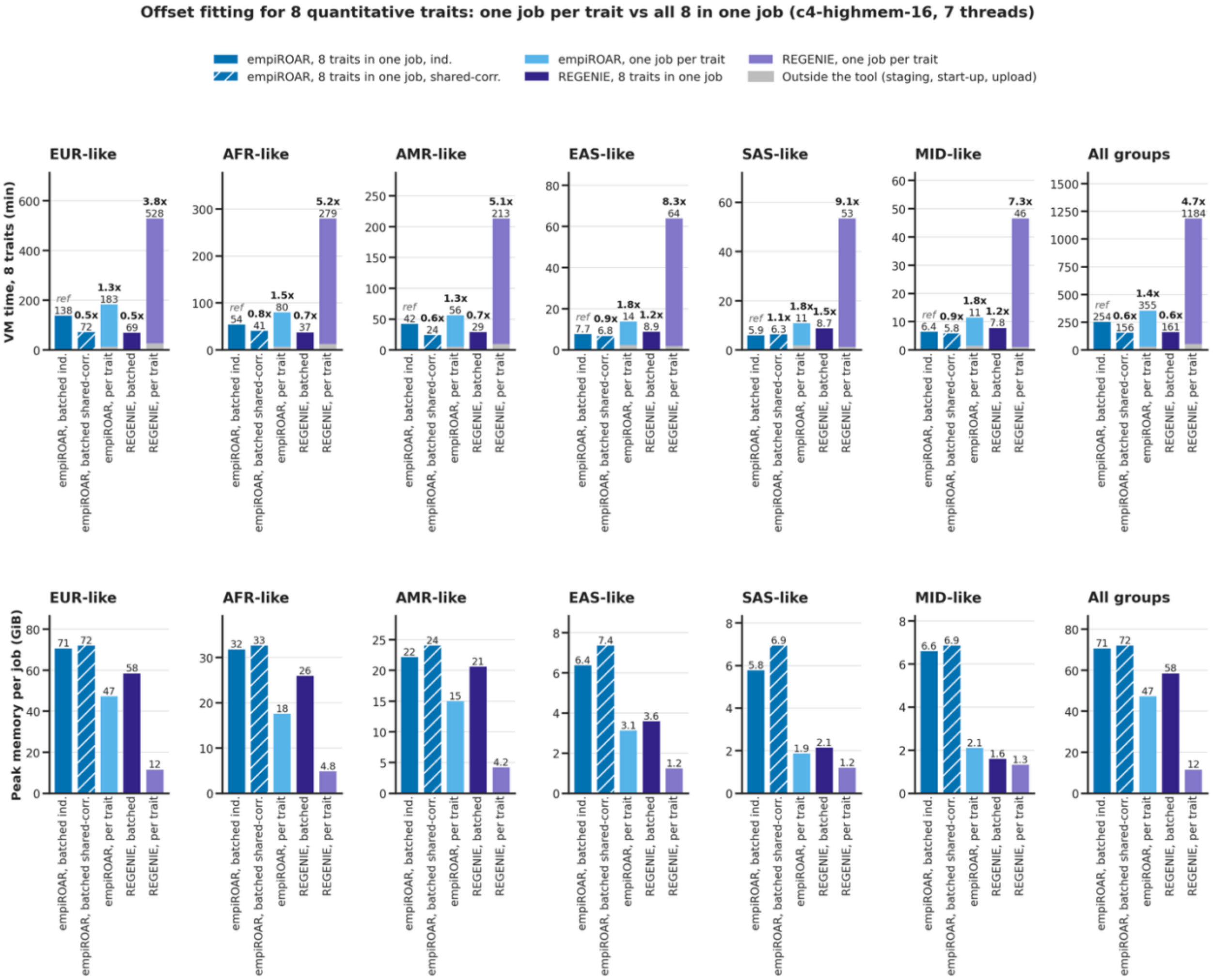


We fitted whole-genome regression models for eight quantitative traits with empiROAR and REGENIE, either in one job or in a separate job for each trait. The batched empiROAR runs used independent or shared-corrected fits. Upper panels show total VM time for the eight traits in each genetic similarity group and across all groups. Gray indicates time spent staging data, starting jobs and uploading results. Lower panels show peak memory per job (GiB).

#### Supplementary Figure 20. Step 1 runtime and peak memory for quantitative traits

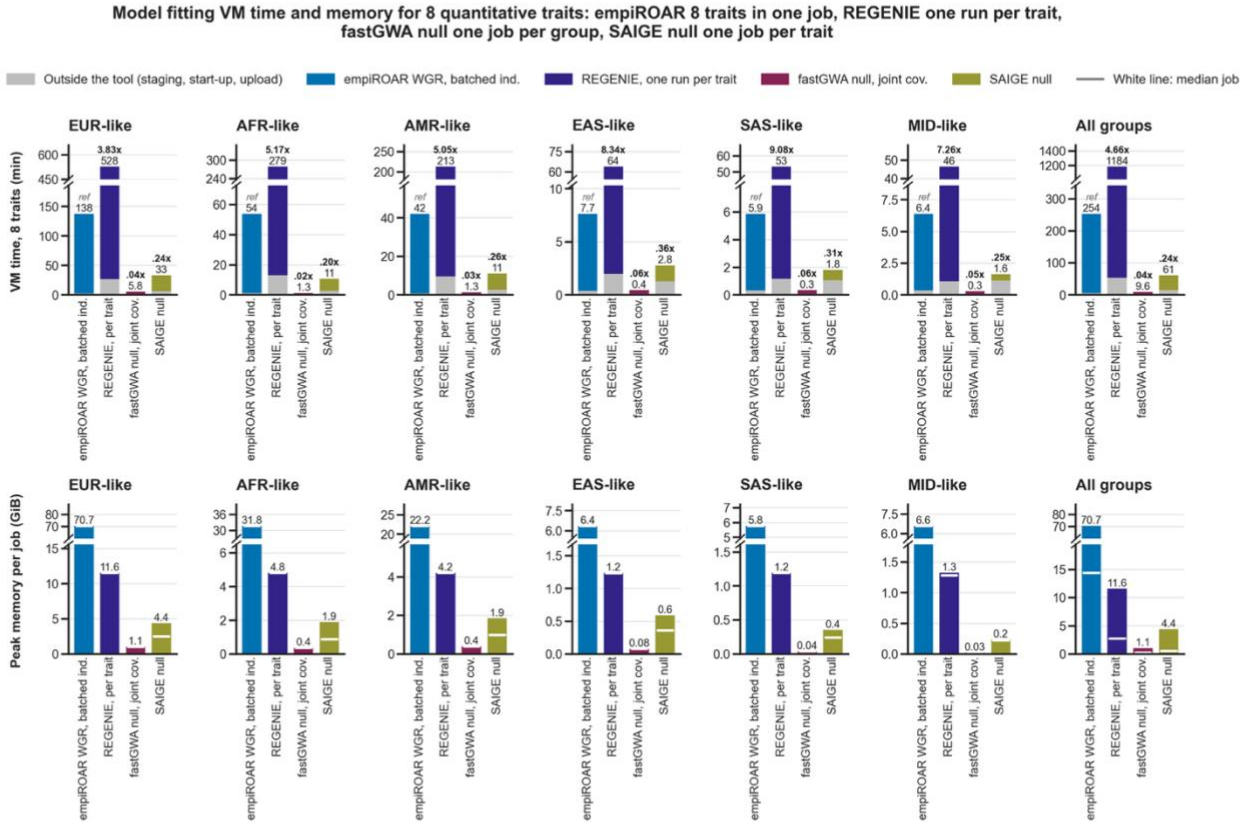


For each genetic similarity group, empiROAR fitted whole-genome regression models for all eight quantitative traits in one job using independent fits. REGENIE fitted a separate whole-genome regression model and SAIGE fitted a separate null model for each trait, with one job per trait. fastGWA-GLMM fitted null models with joint covariate adjustment in one job per group. Upper panels show total VM time for the eight traits, including job overhead in gray. Lower panels show peak memory per job (GiB); white lines mark the median job.

**Supplementary Figure 21. Agreement of binary-trait WGR predictions across fitting modes and groups**

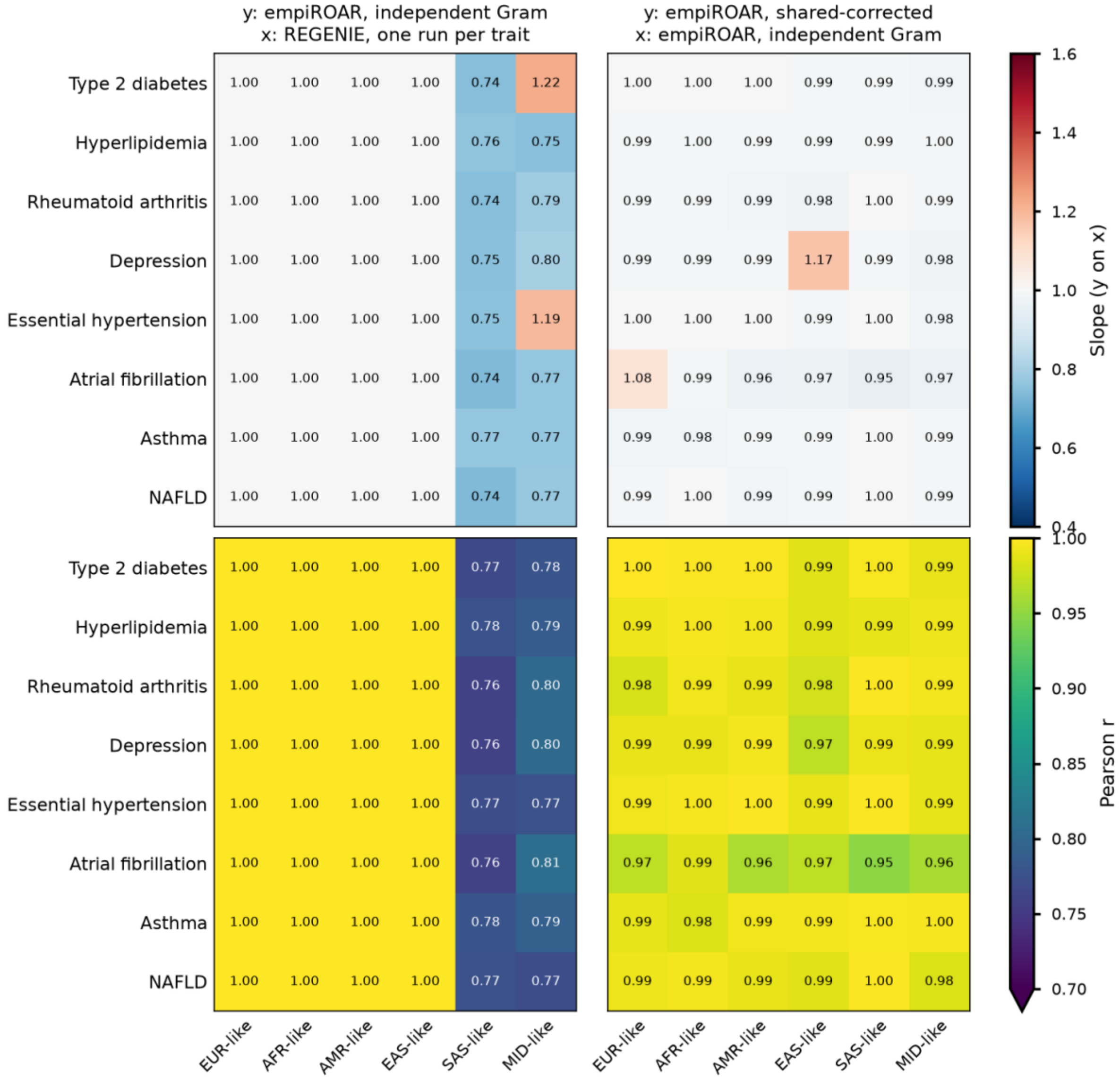


Independent empiROAR versus per-trait REGENIE (left), and shared-corrected versus independent empiROAR (right). Rows within each heatmap show eight binary traits and columns show six genetic similarity groups. The upper heatmaps give the slope of y on x for paired LOCO predictions and the lower heatmaps give Pearson’s r.

**Supplementary Figure 21 (continued). Agreement of binary-trait WGR predictions across fitting modes and groups**

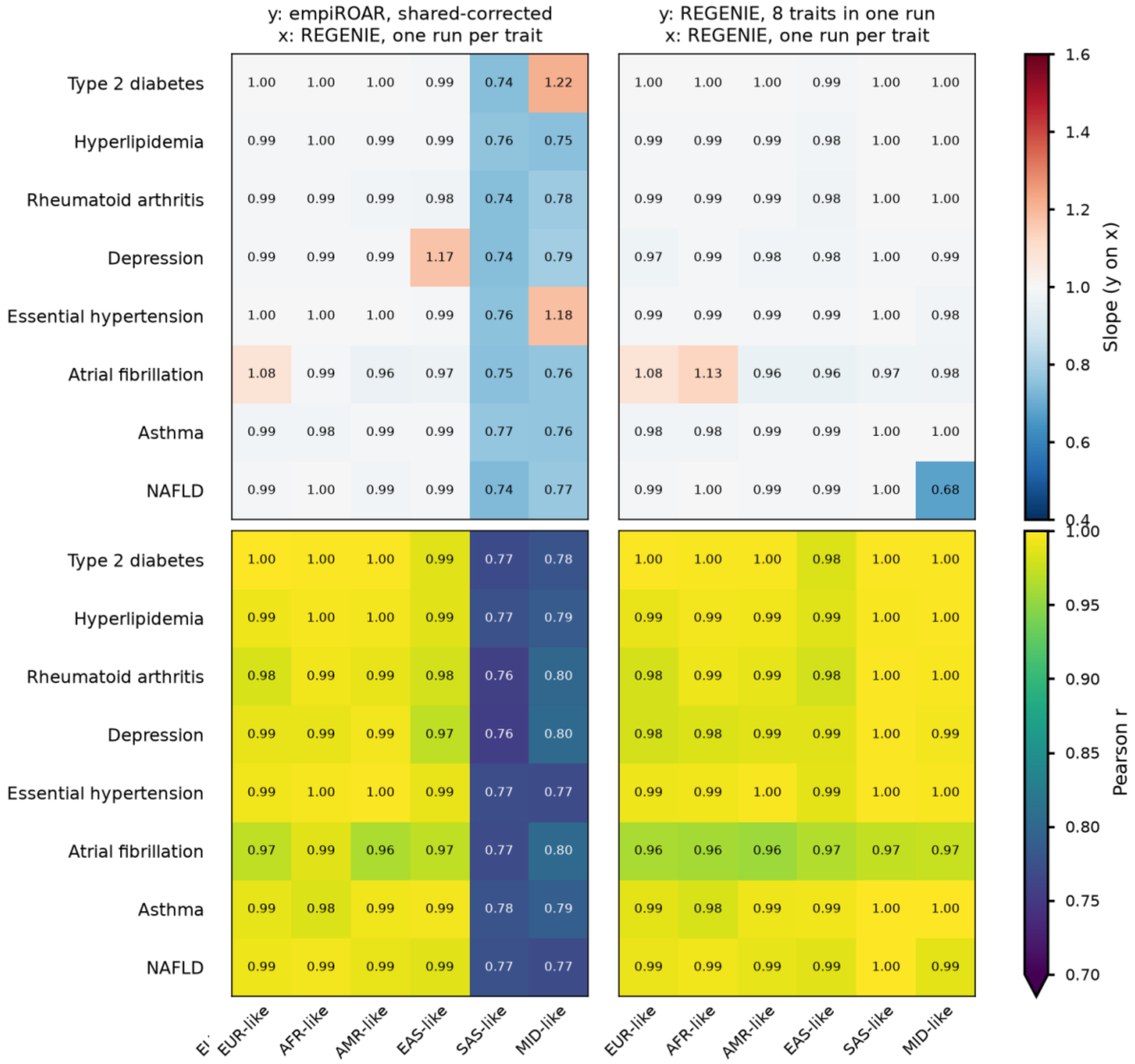



Shared-corrected empiROAR versus per-trait REGENIE (left), and batched versus per-trait REGENIE (right). Rows within each heatmap show eight binary traits and columns show six genetic similarity groups. The upper heatmaps give the slope of y on x for paired LOCO predictions and the lower heatmaps give Pearson’s r.

**Supplementary Figure 22. Agreement of quantitative-trait WGR predictions across fitting modes and groups**

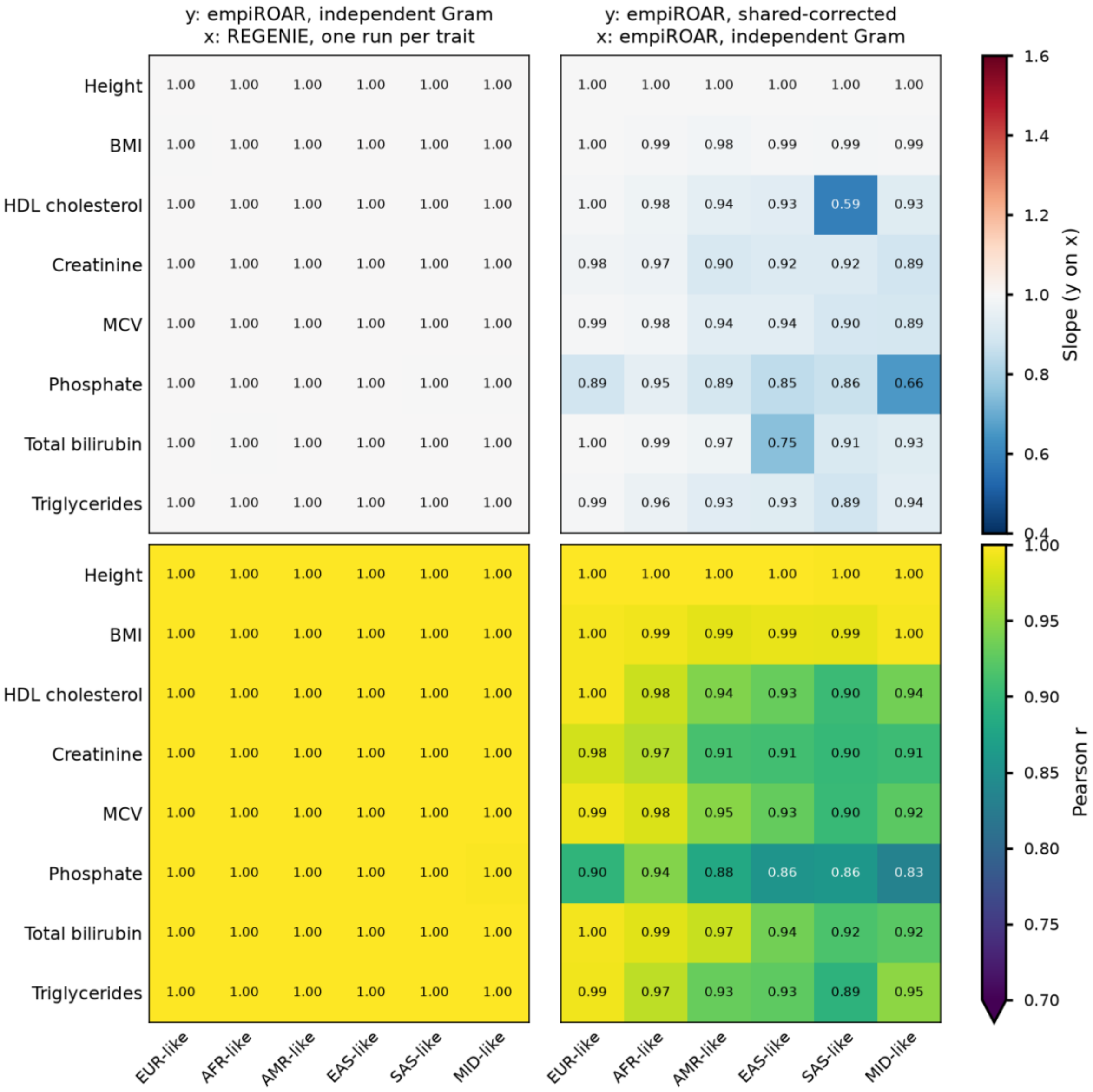


Independent empiROAR versus per-trait REGENIE (left), and shared-corrected versus independent empiROAR (right). Rows within each heatmap show eight quantitative traits and columns show six genetic similarity groups. The upper heatmaps give the slope of y on x for paired LOCO predictions and the lower heatmaps give Pearson’s r.

**Supplementary Figure 22 (continued). Agreement of quantitative-trait WGR predictions across fitting modes and groups**

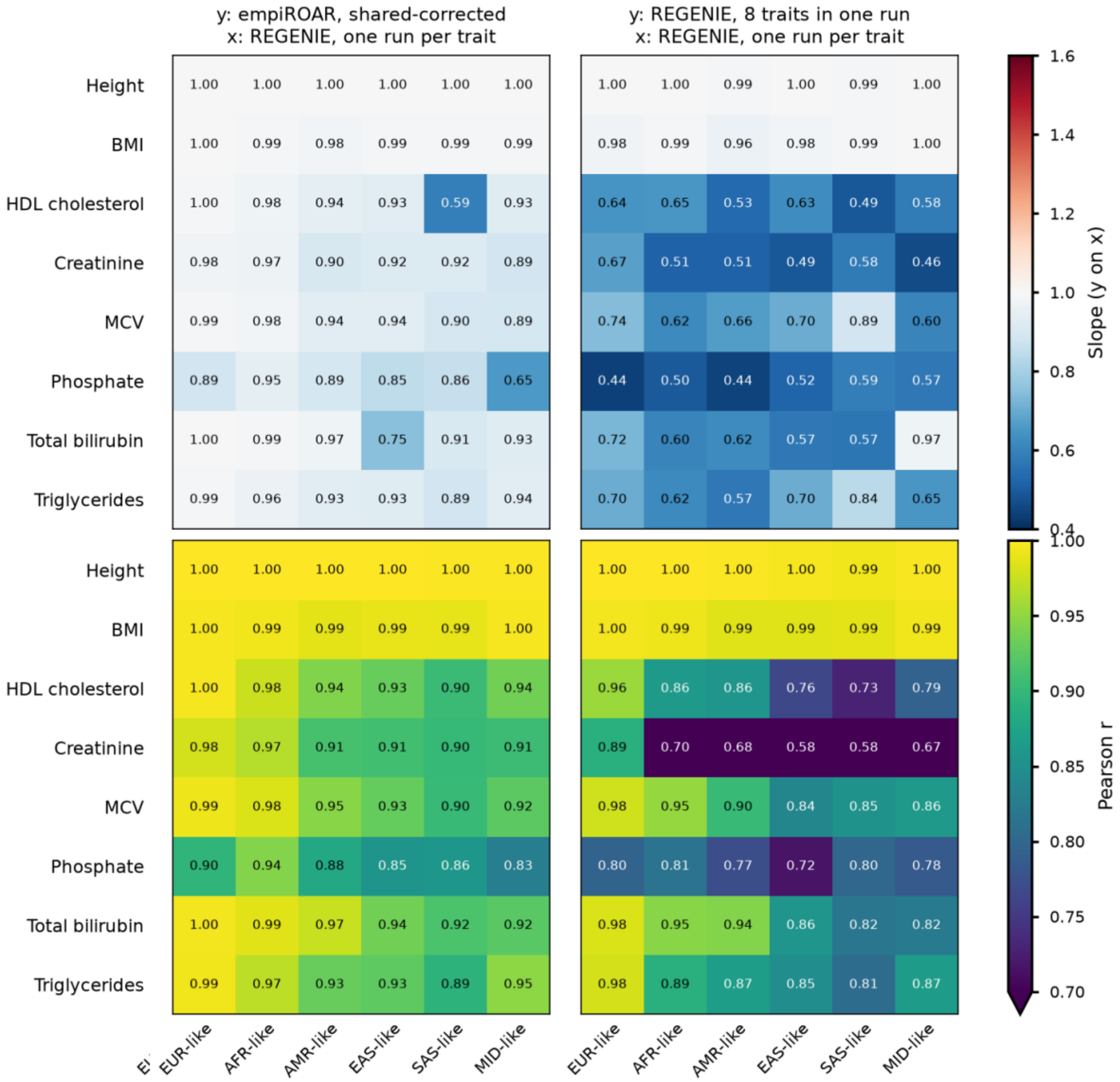


Shared-corrected empiROAR versus per-trait REGENIE (left), and batched versus per-trait REGENIE (right). Rows within each heatmap show eight quantitative traits and columns show six genetic similarity groups. The upper heatmaps give the slope of y on x for paired LOCO predictions and the lower heatmaps give Pearson’s r.

**Supplementary Figure 23. Agreement of WGR predictions by phenotype missingness in EUR-like participants**

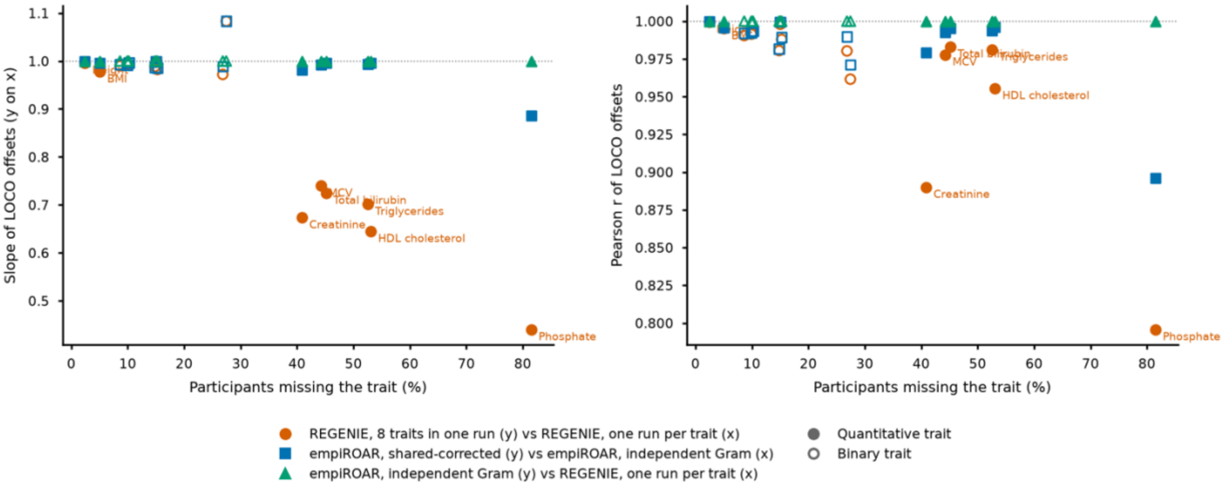



For each trait, the slope of y on x (left) and Pearson’s r (right) summarize agreement between paired LOCO predictions. Circles compare batched with per-trait REGENIE, squares compare shared-corrected with independent empiROAR, and triangles compare independent empiROAR with per-trait REGENIE. Filled symbols denote quantitative traits and open symbols denote binary traits. The horizontal axis uses the missingness reported in the WGR comparison. For example, hyperlipidemia is plotted at 9% missing here, whereas Extended Data Table 1 reports 26.8% missing or excluded among EUR-like participants.

### Supplementary Figure 24. Single-trait binary GWAS runtime with SPA fallback

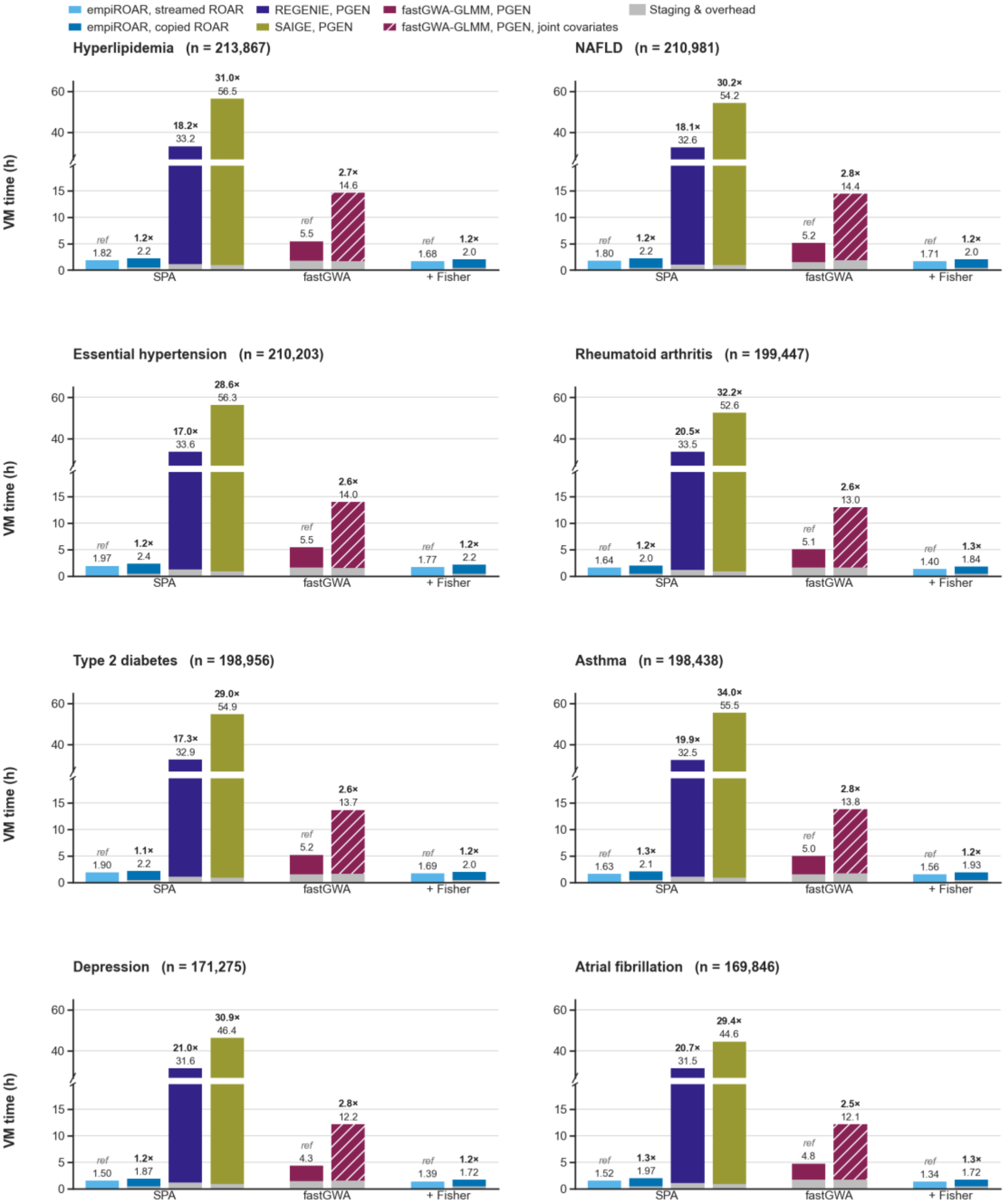



We tested each binary trait separately across the 22 autosomes in EUR-like participants (MAC > 5). Panel labels give the total number of cases and controls for each trait (Extended Data Table 1). Bars show VM-hours for empiROAR with streamed or copied ROAR input and for REGENIE, SAIGE and fastGWA-GLMM with PGEN input. The fastGWA-GLMM bars compare default and joint covariate adjustment. In the + Fisher runs, empiROAR also computed a contingency table and Fisher’s exact test for every variant. Gray indicates staging and other job overhead. Multipliers are relative to the bar labeled ref within each set.

**Supplementary Figure 25. Single-trait binary GWAS runtime with Firth fallback**

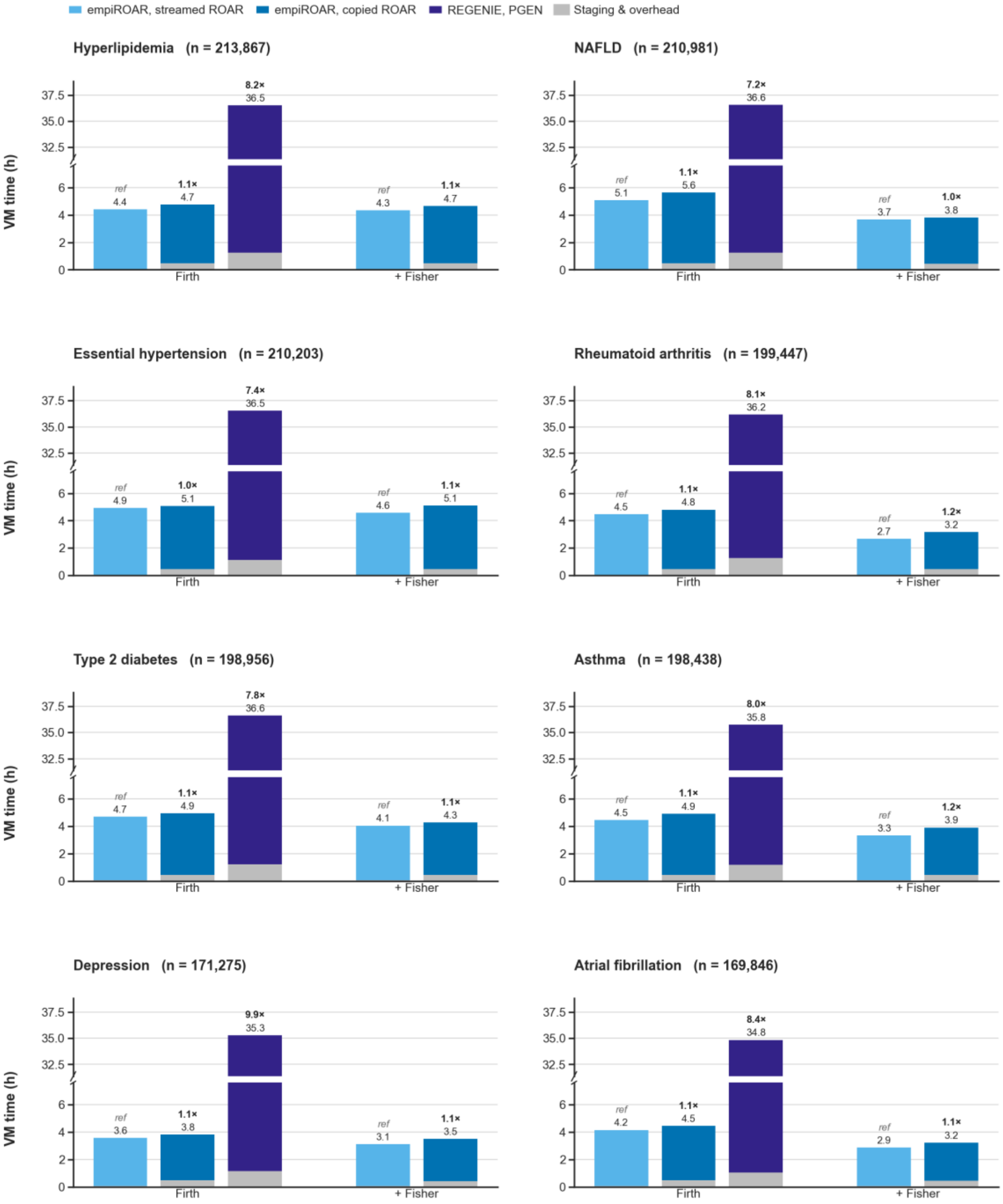


We tested each binary trait separately across the 22 autosomes in EUR-like participants (MAC > 5). Panel labels give the total number of cases and controls for each trait (Extended Data Table 1). Bars show VM-hours for Firth fallback with streamed or copied ROAR input in empiROAR and PGEN input in REGENIE. In the + Fisher runs, empiROAR also computed a contingency table and Fisher’s exact test for every variant. Gray indicates staging and other job overhead. Multipliers are relative to streamed empiROAR within each set.

### Supplementary Figure 26. Single-trait quantitative GWAS runtime

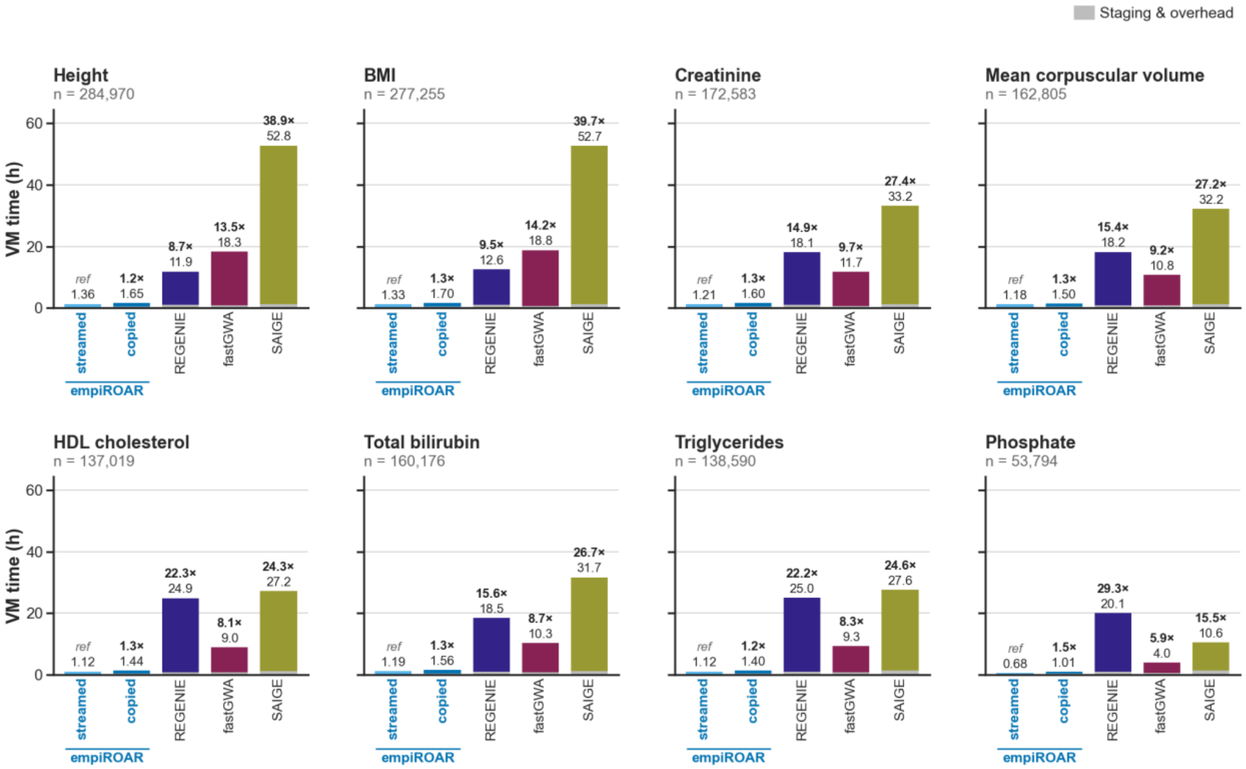


Genome-wide association testing was run separately for eight quantitative traits in EUR-like participants. VM time is summed across chromosome jobs. Panel labels give the number of EUR-like participants with a measurement for each trait (Extended Data Table 2). The streamed empiROAR configuration is the reference for the relative times shown. Gray indicates staging and other job overhead.

#### Supplementary Figure 27. Genome-wide association results for eight binary traits

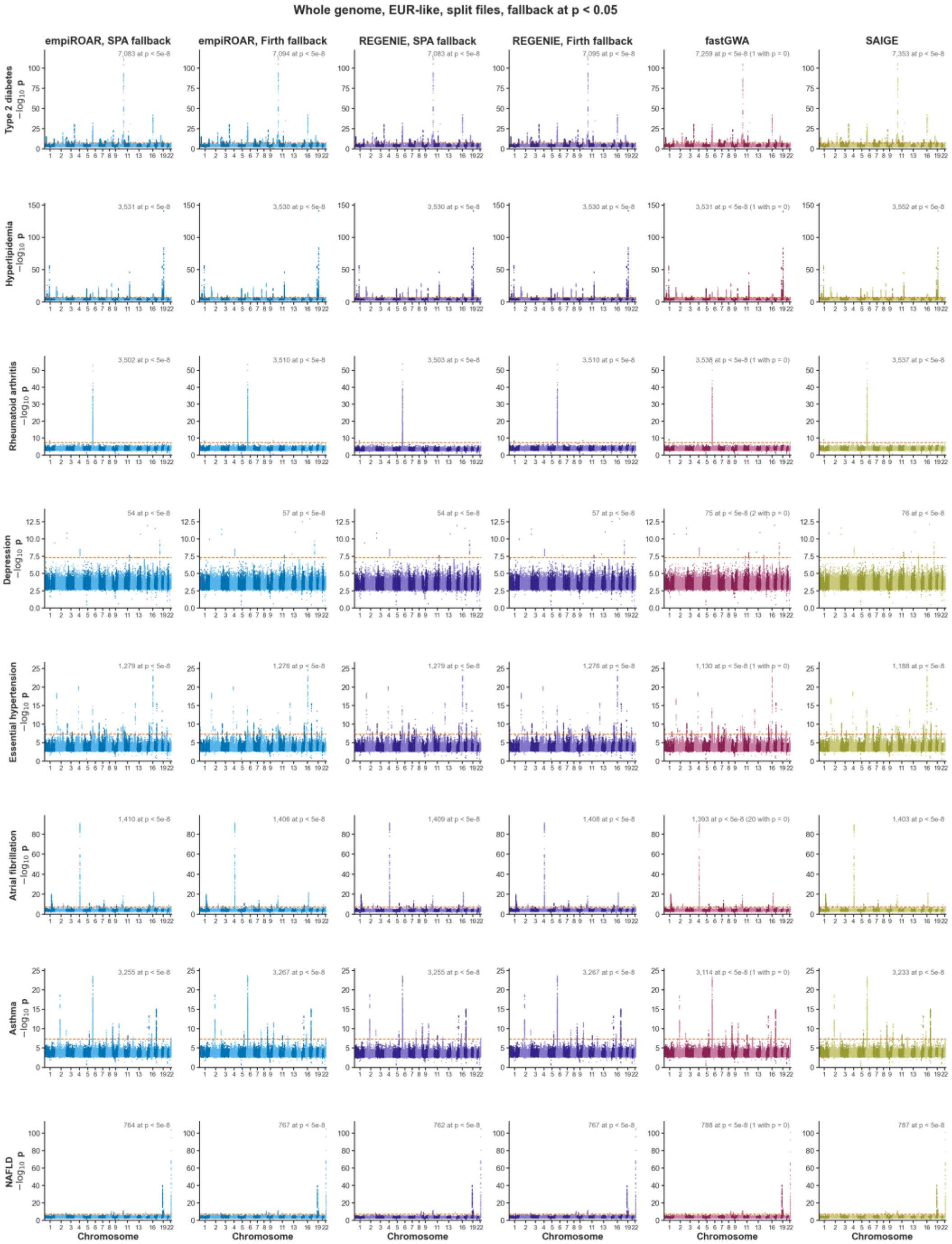


Manhattan plots show genome-wide association results for eight binary traits (rows) in EUR-like participants using group-specific genotype files. Columns show empiROAR and REGENIE with SPA or Firth fallback at a score-test threshold of $P < 0.05$, followed by fastGWA-GLMM and SAIGE. Variants are ordered by autosome and position. The vertical axis shows $-\log_{10}(P)$, and counts above the plots give the number of variants with $P < 5 \times 10^{-8}$.

### Supplementary Figure 28. Exome-wide association results for eight binary traits

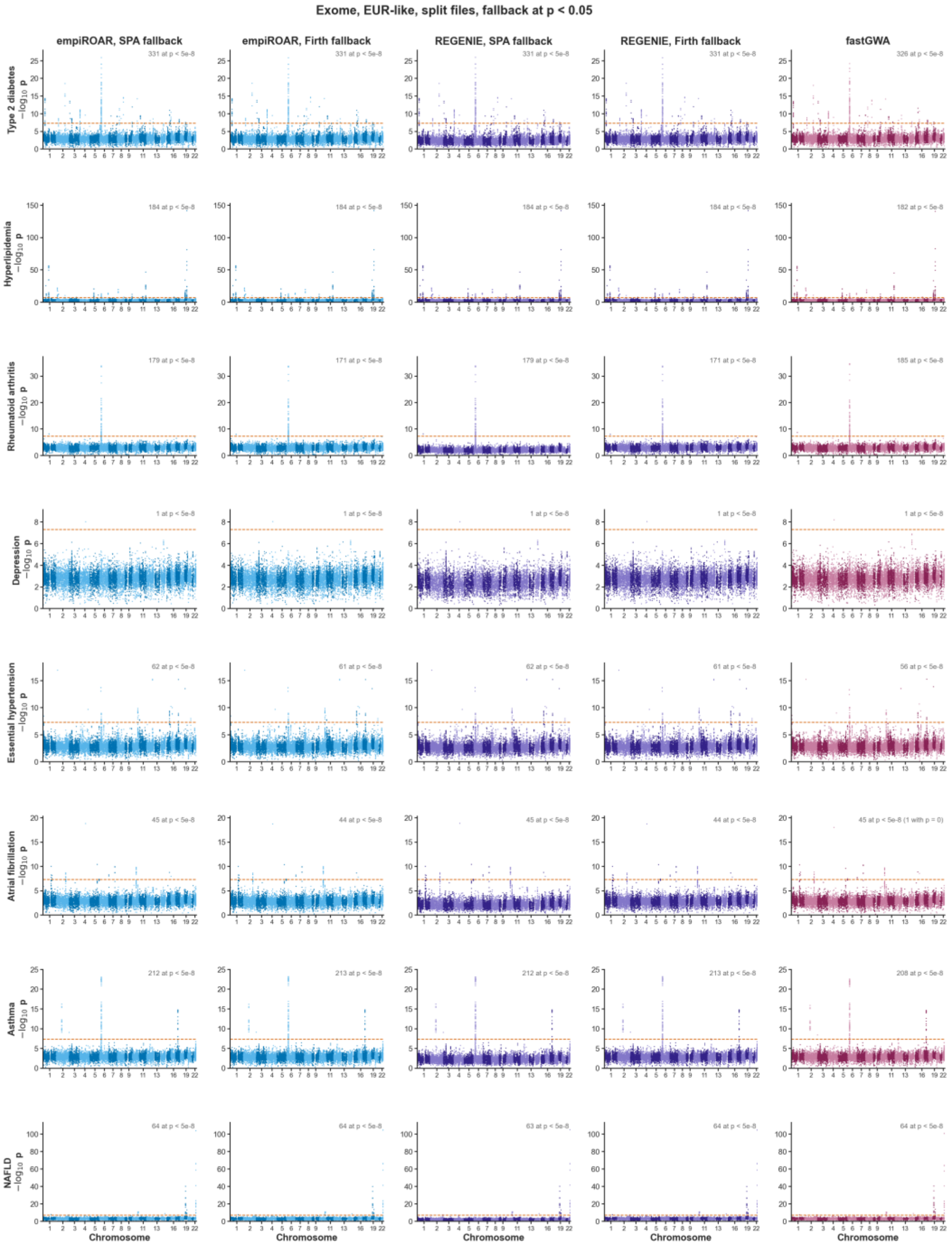


Manhattan plots show exome-wide association results for eight binary traits (rows) in EUR-like participants using group-specific genotype files. Columns show empiROAR and REGENIE with SPA or Firth fallback at a score-test threshold of $P < 0.05$, followed by fastGWA-GLMM. Variants are ordered by autosome and position. The vertical axis shows $-\log_{10}(P)$, and counts above the plots give the number of variants with $P < 5 \times 10^{-8}$.

**Supplementary Figure 29. Agreement of binary-trait P values with empiROAR SPA fallback**

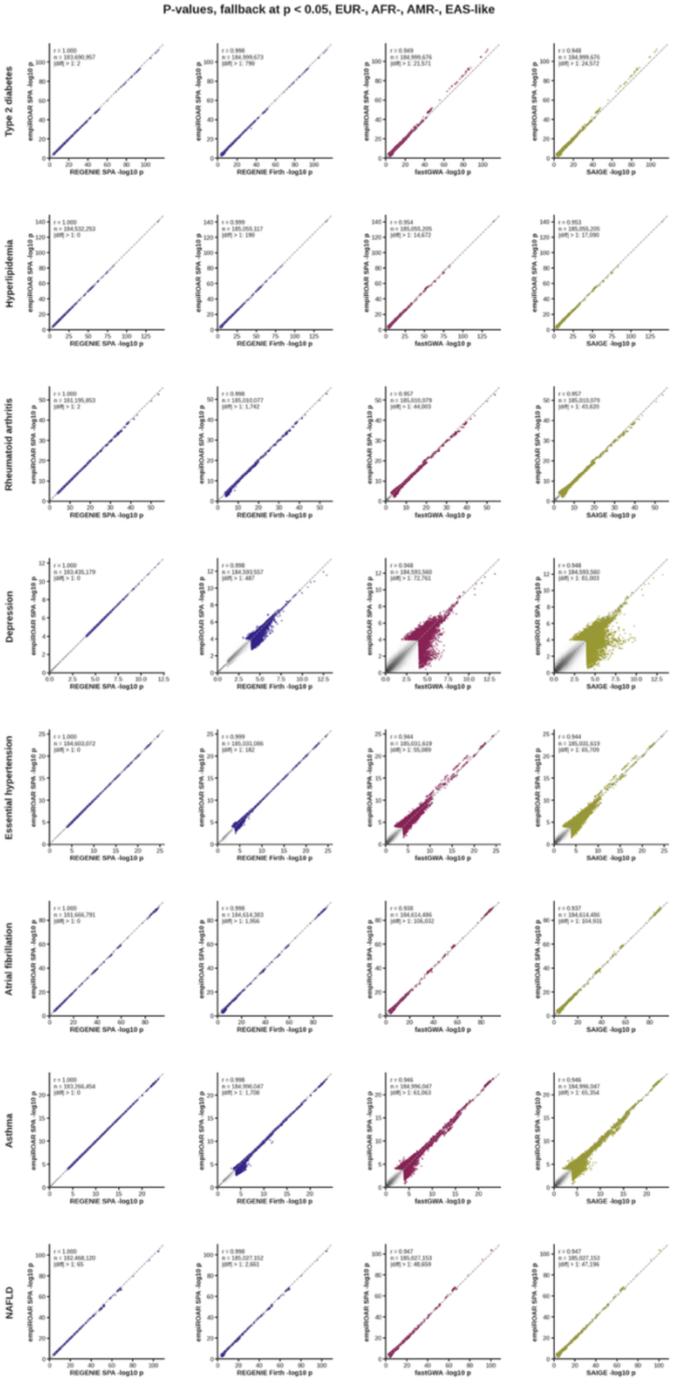



Each scatterplot compares $-\log_{10}(P)$ for matched variant–trait results from the EUR-like, AFR-like, AMR-like, and EAS-like groups. Rows identify traits and columns compare empiROAR with SPA fallback against REGENIE (SPA or Firth), fastGWA-GLMM, and SAIGE. The fallback threshold was $P < 0.05$. The identity line indicates agreement. Annotations give the number of paired results, Pearson correlation, and number with an absolute difference greater than one.

### Supplementary Figure 30. Agreement of binary-trait P values with empiROAR Firth fallback

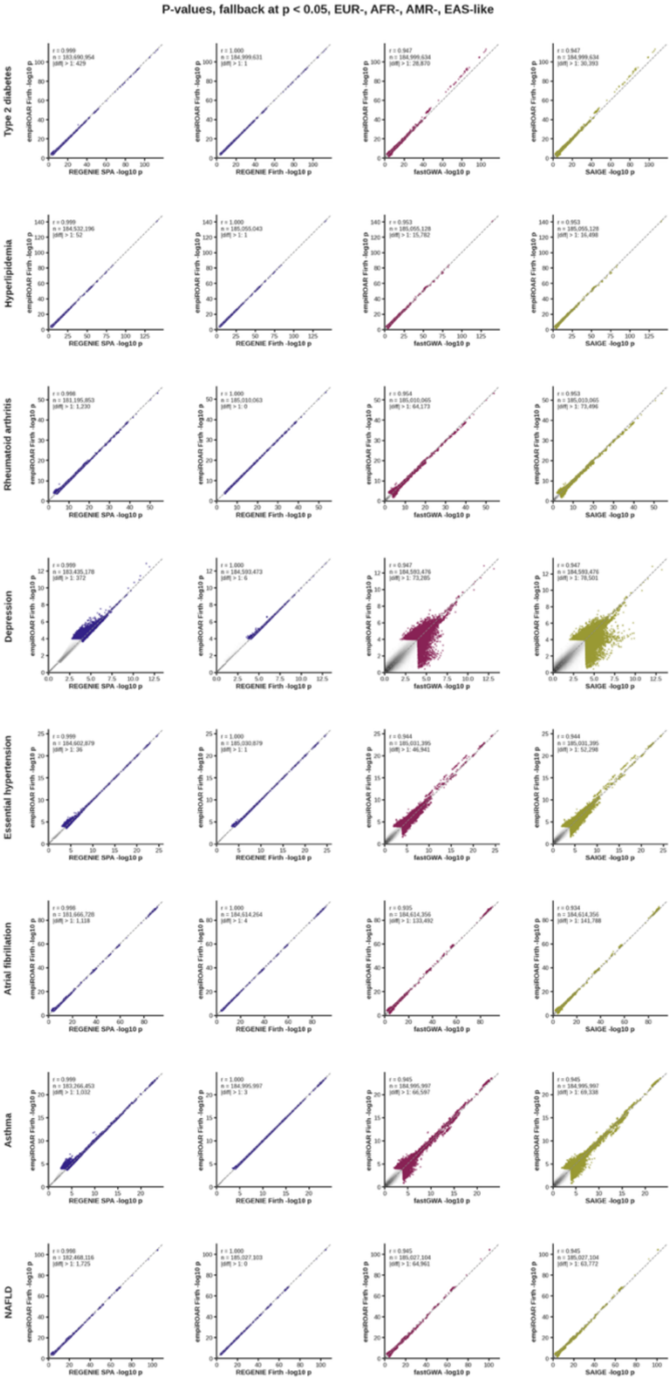


Each scatterplot compares $-\log_{10}(P)$ for matched variant–trait results from the EUR-like, AFR-like, AMR-like, and EAS-like groups. Rows identify traits and columns compare empiROAR with Firth fallback against REGENIE (SPA or Firth), fastGWA-GLMM, and SAIGE. The fallback threshold was $P < 0.05$. The identity line indicates agreement. Annotations give the number of paired results, Pearson correlation, and number with an absolute difference greater than one.

**Supplementary Figure 31. Agreement of binary-trait effect estimates with empiROAR SPA fallback**

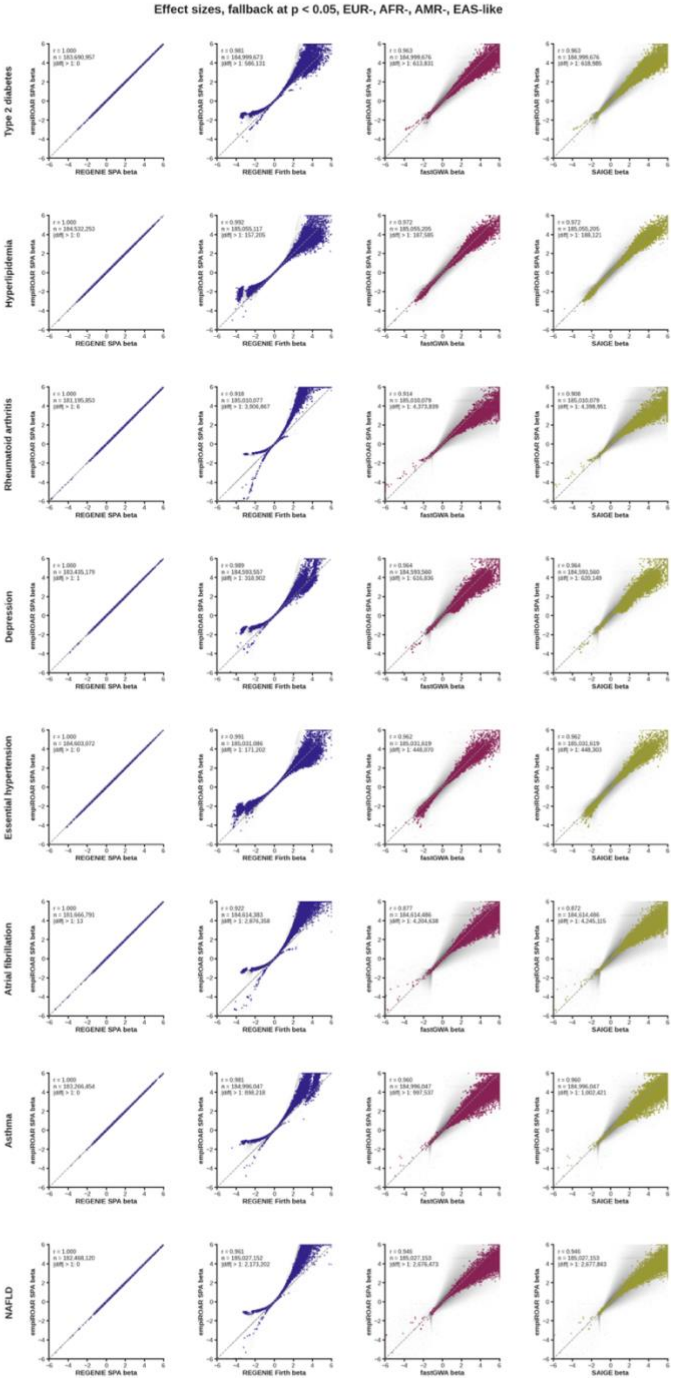


Each scatterplot compares estimated allelic effects for matched variant–trait results from the EUR-like, AFR-like, AMR-like, and EAS-like groups. Rows identify traits and columns compare empiROAR with SPA fallback against REGENIE (SPA or Firth), fastGWA-GLMM, and SAIGE. The fallback threshold was $P < 0.05$. The identity line indicates agreement. Annotations give the number of paired results, Pearson correlation, and number with an absolute difference greater than one.

**Supplementary Figure 32. Agreement of binary-trait effect estimates with empiROAR Firth fallback**

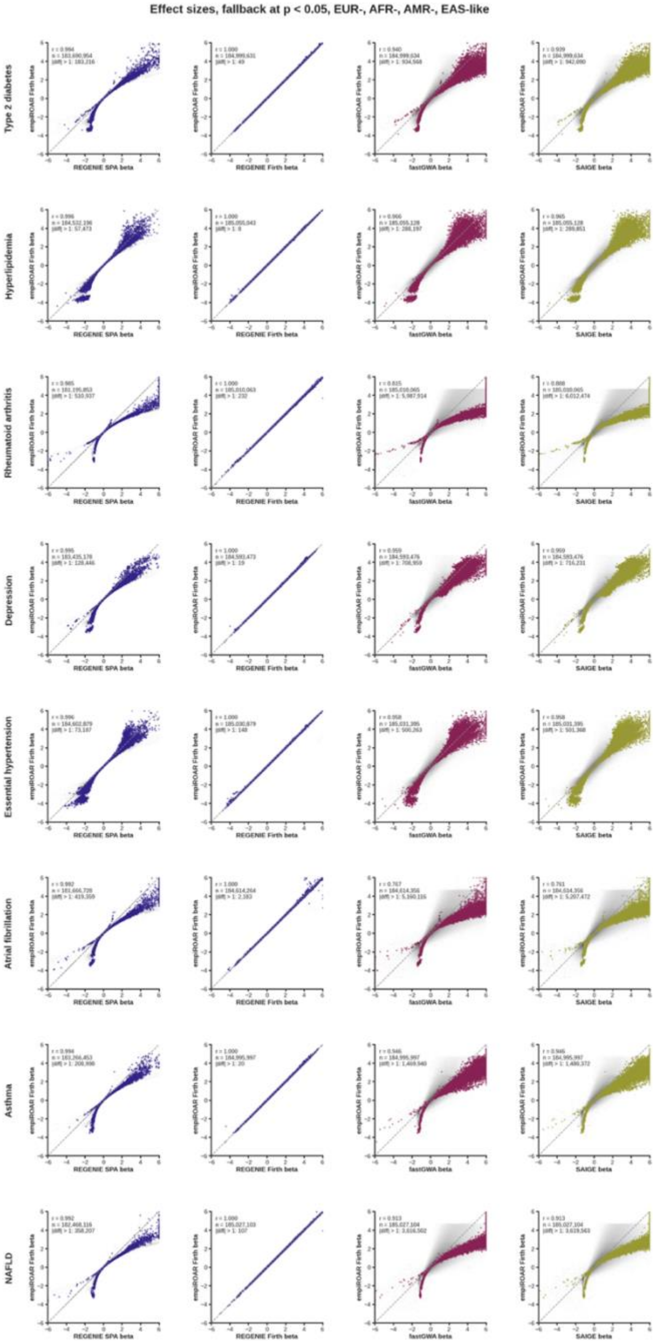


Each scatterplot compares estimated allelic effects for matched variant–trait results from the EUR-like, AFR-like, AMR-like, and EAS-like groups. Rows identify traits and columns compare empiROAR with Firth fallback against REGENIE (SPA or Firth), fastGWA-GLMM, and SAIGE. The fallback threshold was $P < 0.05$. The identity line indicates agreement. Annotations give the number of paired results, Pearson correlation, and number with an absolute difference greater than one.

**Supplementary Figure 33. Agreement of binary-trait P values within genetic similarity groups**

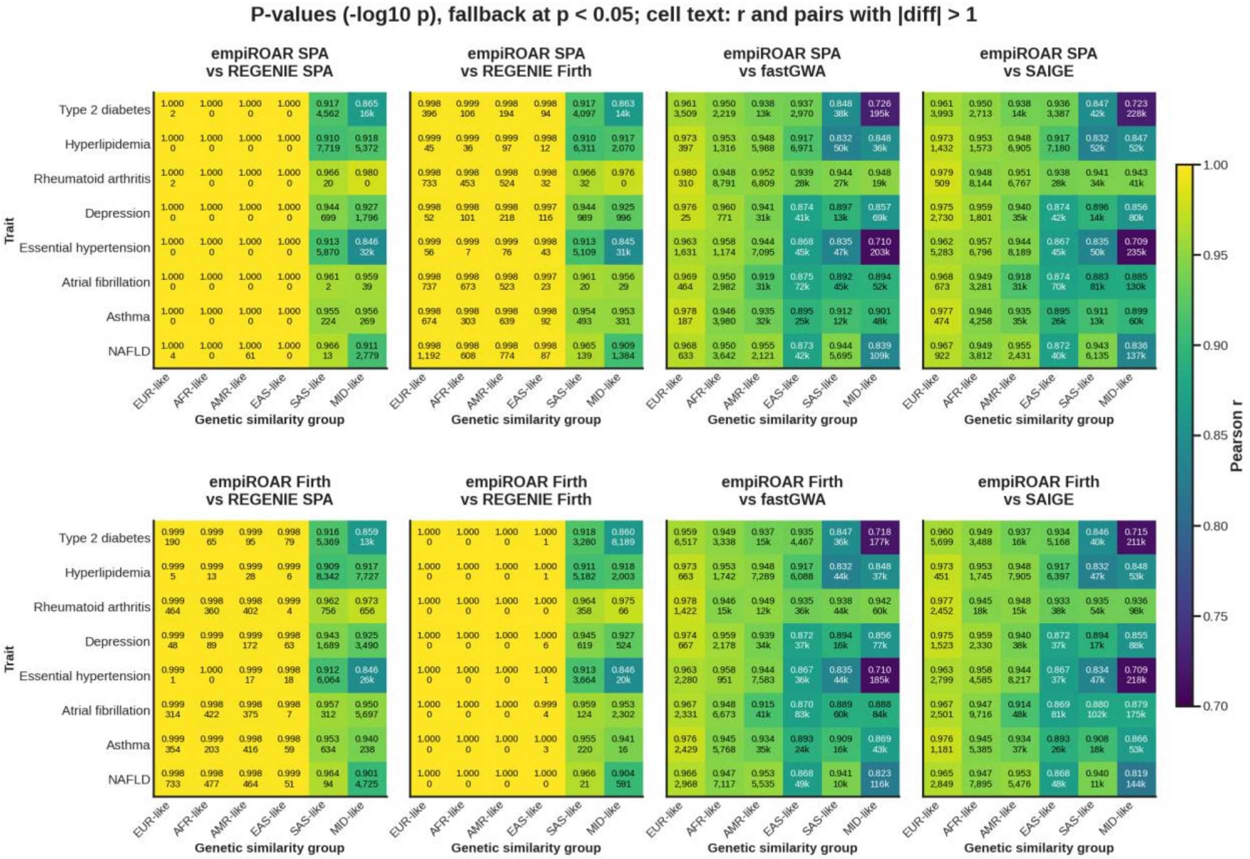



Heatmaps summarize agreement in $-\log_{10}(P)$ between empiROAR and the indicated comparator for each phenotype and genetic similarity group. The upper and lower rows of heatmaps show empiROAR with SPA and Firth fallback, respectively, at $P < 0.05$. Color denotes Pearson correlation. Each cell reports the correlation and the number of matched results with an absolute difference greater than one.

**Supplementary Figure 34. Agreement of binary-trait effect estimates within genetic similarity groups**

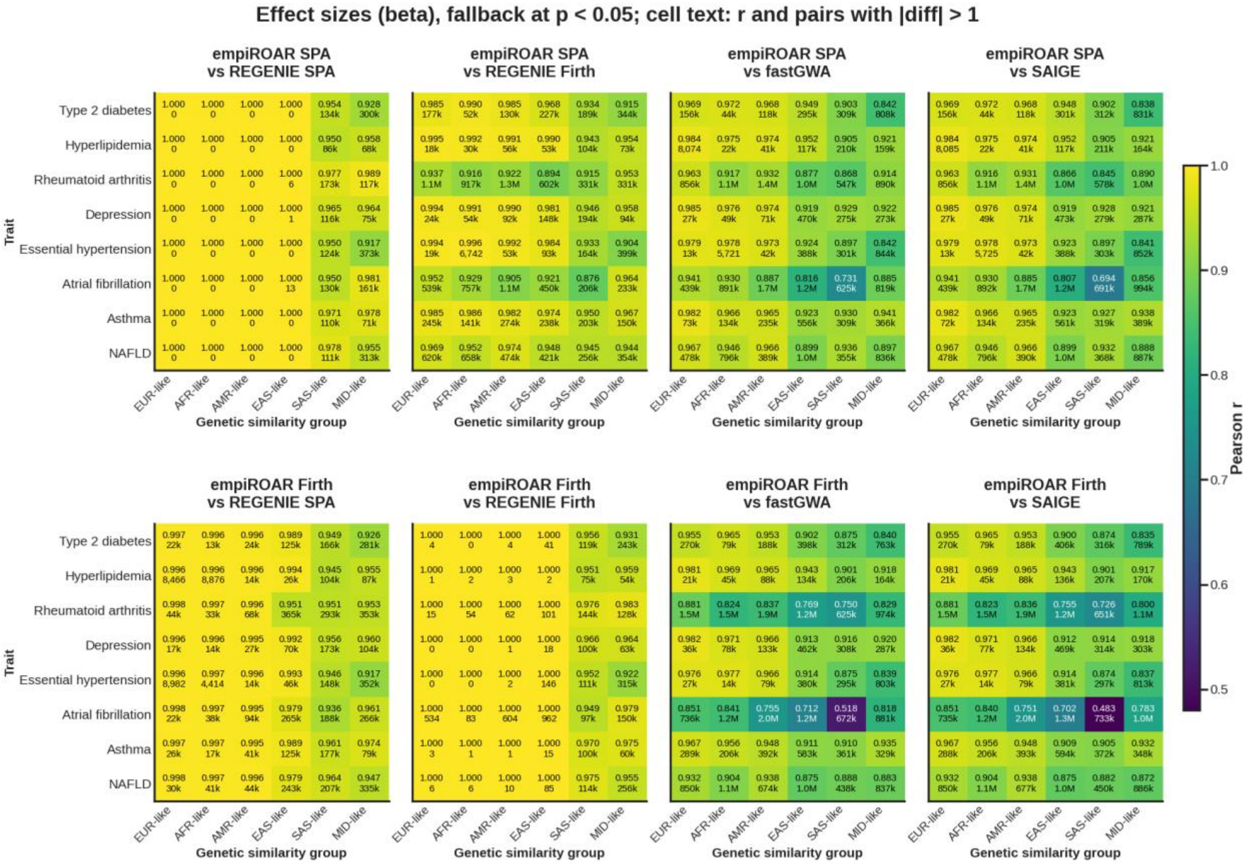


Heatmaps summarize agreement in estimated allelic effects between empiROAR and the indicated comparator for each phenotype and genetic similarity group. The upper and lower rows of heatmaps show empiROAR with SPA and Firth fallback, respectively, at $P < 0.05$. Color denotes Pearson correlation. Each cell reports the correlation and the number of matched results with an absolute difference greater than one.

**Supplementary Figure 35. Step 1 model fitting across cohort sizes for five binary traits and standing height**

Step 1: whole-genome regression and null models, 5 BT phecodes, 250k-2M EUR-like

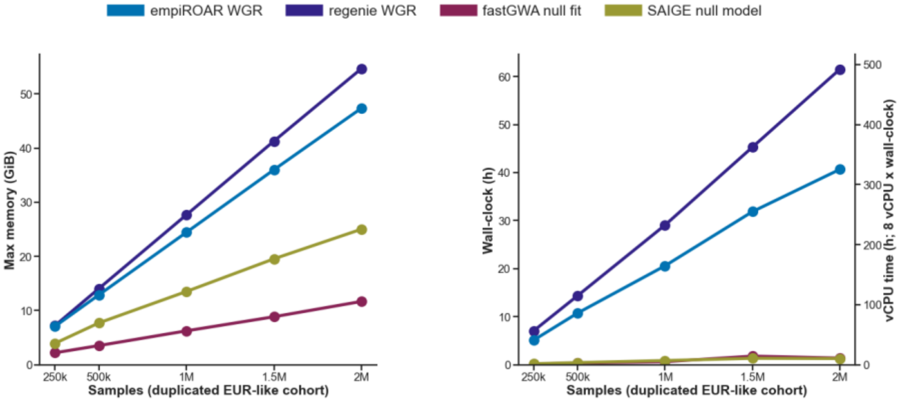


**Max memory vs empiROAR**

| | 250k | 500k | 1M | 1.5M | 2M |
|---|---|---|---|---|---|
| **empiROAR WGR** | ref | ref | ref | ref | ref |
| **regenie WGR** | 1.02x | 1.09x | 1.13x | 1.15x | 1.15x |
| **fastGWA null fit** | 0.31x | 0.27x | 0.26x | 0.25x | 0.25x |
| **SAIGE null model** | 0.56x | 0.60x | 0.55x | 0.54x | 0.53x |

**Wall-clock vs empiROAR**

| | 250k | 500k | 1M | 1.5M | 2M |
|---|---|---|---|---|---|
| **empiROAR WGR** | ref | ref | ref | ref | ref |
| **regenie WGR** | 1.38x | 1.34x | 1.41x | 1.42x | 1.51x |
| **fastGWA null fit** | 0.02x | 0.03x | 0.03x | 0.06x | 0.03x |
| **SAIGE null model** | 0.04x | 0.04x | 0.04x | 0.04x | 0.03x |

Step 1: whole-genome regression and null models, 1 QT (height), 250k-2M EUR-like

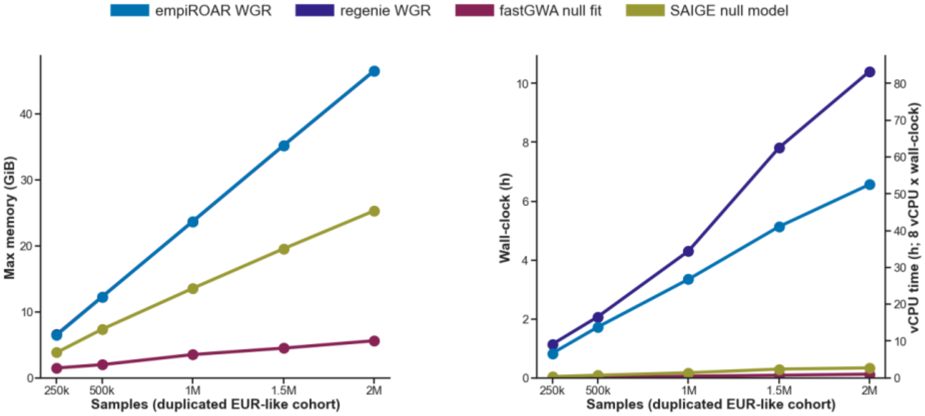


**Max memory vs empiROAR**

| | 250k | 500k | 1M | 1.5M | 2M |
|---|---|---|---|---|---|
| **empiROAR WGR** | ref | ref | ref | ref | ref |
| **regenie WGR** | 1.01x | 1x | 1x | 1x | 1x |
| **fastGWA null fit** | 0.23x | 0.16x | 0.15x | 0.13x | 0.12x |
| **SAIGE null model** | 0.59x | 0.60x | 0.57x | 0.56x | 0.54x |

**Wall-clock vs empiROAR**

| | 250k | 500k | 1M | 1.5M | 2M |
|---|---|---|---|---|---|
| **empiROAR WGR** | ref | ref | ref | ref | ref |
| **regenie WGR** | 1.37x | 1.20x | 1.29x | 1.52x | 1.59x |
| **fastGWA null fit** | 0.01x | 0.01x | 0.02x | 0.02x | 0.02x |
| **SAIGE null model** | 0.05x | 0.05x | 0.05x | 0.06x | 0.05x |

Peak memory (GiB, left) and wall-clock time (hours, right) for five binary traits (top) and one quantitative trait (bottom) in synthetic cohorts of 250,000 to 2 million samples generated by duplicating and subsampling All of Us EUR-like participants. empiROAR and REGENIE fitted whole-genome regression models. SAIGE and fastGWA fitted null mixed models. Runtime is summed across traits, and memory is the highest peak resident set size of any job. The right-hand vCPU-hour scale assumes eight vCPUs; SAIGE null models ran on 16-vCPU machines, so their vCPU-hours are twice the axis value. For fastGWA, the null fit is taken from each trait’s chromosome 1 association job. Tables give ratios relative to empiROAR at the same sample size.

#### Supplementary Figure 36. Chromosome 1 GWAS across cohort sizes for five binary traits and standing height

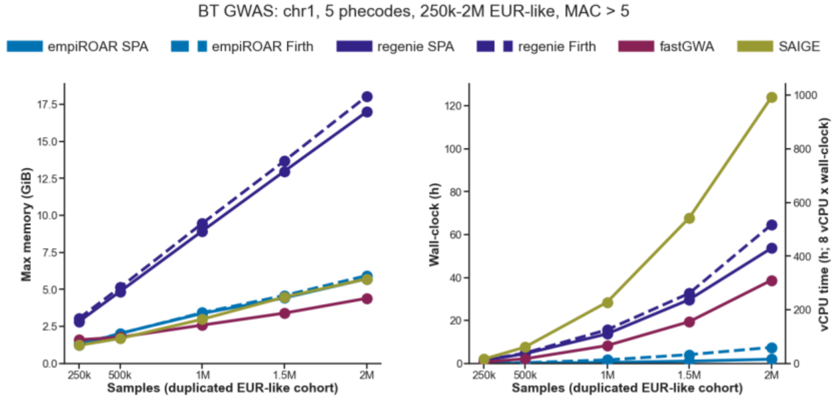


**Max memory vs empiROAR SPA**

| | 250k | 500k | 1M | 1.5M | 2M |
|---|---|---|---|---|---|
| **empiROAR SPA** | ref | ref | ref | ref | ref |
| **empiROAR Firth** | 1.07× | 0.99× | 1.02× | 1.04× | 1.04× |
| **regenie SPA** | 2.30× | 2.39× | 2.65× | 2.93× | 2.97× |
| **regenie Firth** | 2.48× | 2.53× | 2.80× | 3.09× | 3.16× |
| **fastGWA** | 1.30× | 0.87× | 0.77× | 0.77× | 0.77× |
| **SAIGE** | 1.00× | 0.83× | 0.88× | 1.01× | 1.00× |

**Wall-clock vs empiROAR SPA**

| | 250k | 500k | 1M | 1.5M | 2M |
|---|---|---|---|---|---|
| **empiROAR SPA** | ref | ref | ref | ref | ref |
| **empiROAR Firth** | 1.42× | 2.58× | 3.25× | 3.82× | 3.81× |
| **regenie SPA** | 20× | 33× | 27× | 28× | 27× |
| **regenie Firth** | 22× | 35× | 31× | 30× | 33× |
| **fastGWA** | 9.06× | 16× | 16× | 18× | 20× |
| **SAIGE** | 29× | 56× | 56× | 63× | 63× |

Hollow marker / *: incomplete cell (fewer than 5 phenotypes collected; summed wall-clock reads low); a gap or - is a size with no data.
Ratio: the arm's value over empiROAR SPA at the same size; blue above 1, orange below, darker further from 1. SAIGE: trim + top pad allocator flags; fastGWA: full PGEN + variant list, --joint-covar, association scan only (its null fit is in step 1).

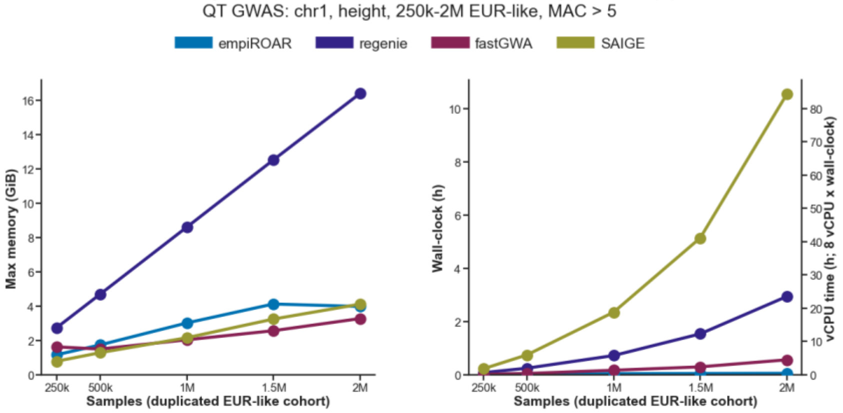


**Max memory vs empiROAR**

| | 250k | 500k | 1M | 1.5M | 2M |
|---|---|---|---|---|---|
| **empiROAR** | ref | ref | ref | ref | ref |
| **regenie** | 2.36× | 2.70× | 2.85× | 3.04× | 4.12× |
| **fastGWA** | 1.39× | 0.86× | 0.67× | 0.62× | 0.82× |
| **SAIGE** | 0.68× | 0.74× | 0.71× | 0.79× | 1.03× |

**Wall-clock vs empiROAR**

| | 250k | 500k | 1M | 1.5M | 2M |
|---|---|---|---|---|---|
| **empiROAR** | ref | ref | ref | ref | ref |
| **regenie** | 4.49× | 11× | 20× | 35× | 58× |
| **fastGWA** | 0.94× | 1.96× | 4.54× | 6.64× | 11× |
| **SAIGE** | 13× | 33× | 64× | 116× | 206× |

One job per cell; a gap or - is a size not yet collected.
Ratio: the arm's value over empiROAR at the same size; blue above 1, orange below, darker further from 1. empiROAR and regenie linear; fastGWA: full PGEN + variant list, association scan only (its null fit is in step 1).
empiROAR 2M: Dec 7 rerun on the latest empiROAR image (sha-5202ee07); 250k-1.5M from the November runs.

Five binary traits (top) and one quantitative trait (bottom) were analyzed individually on chromosome 1 at each cohort size, using variants with minor allele count >5. Curves show peak memory (GiB, left) and summed wall-clock time (hours, right). Tables give the corresponding ratios relative to empiROAR at the same sample size (empiROAR with saddlepoint approximation (SPA) for binary traits). Solid and dashed lines distinguish SPA and Firth correction for empiROAR and REGENIE. The fastGWA time covers the association scan. Its null-model fit is included in the step 1 benchmark.

**Supplementary Figure 37. Trait-specific chromosome 1 GWAS runtime and memory for five binary traits and standing height**

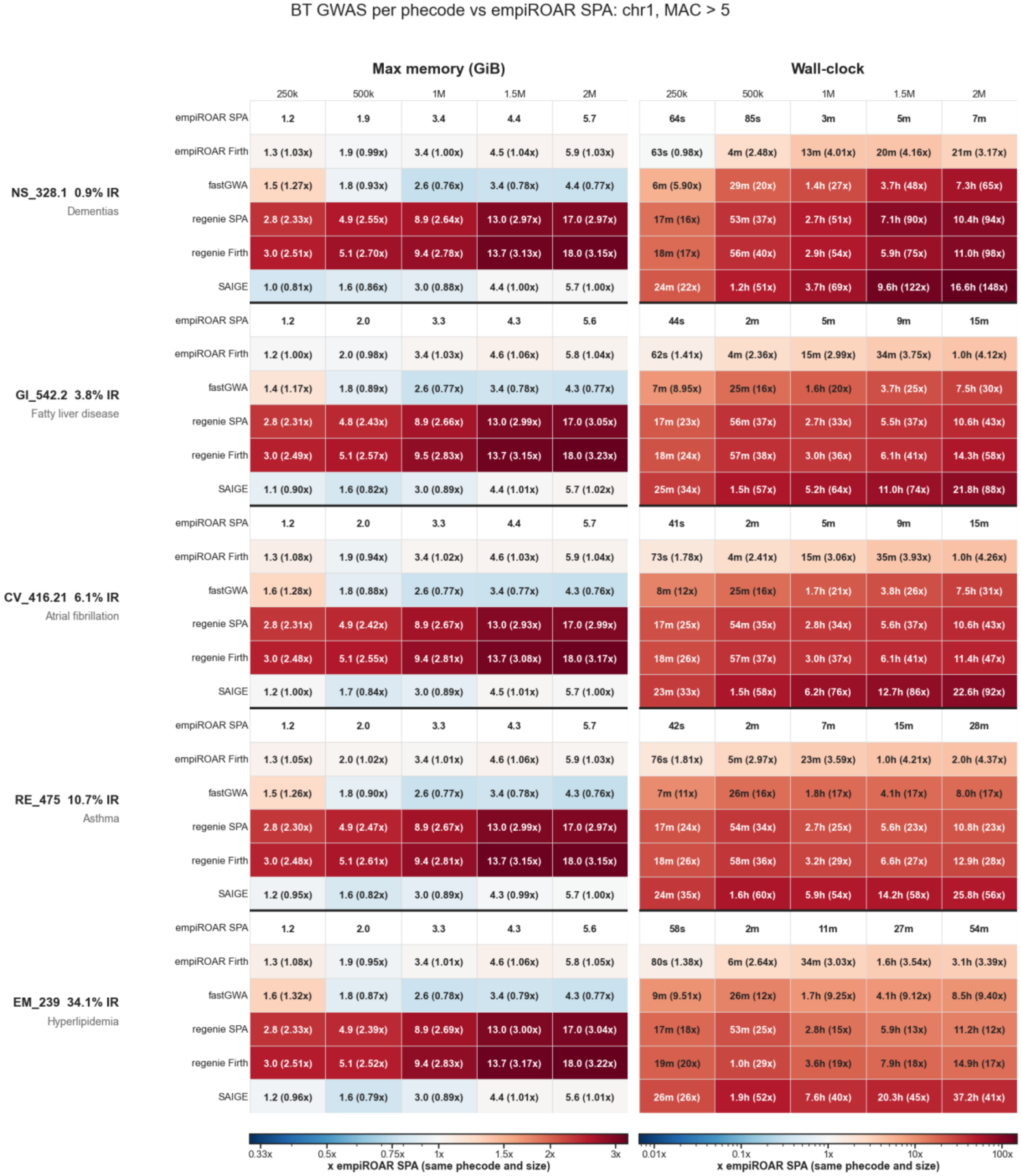

BT GWAS per phecode vs empiROAR SPA: chr1, MAC > 5

| | | Max memory (GiB) | | | | | Wall-clock | | | | |
|---|---|---|---|---|---|---|---|---|---|---|---|
| | | 250k | 500k | 1M | 1.5M | 2M | 250k | 500k | 1M | 1.5M | 2M |
| **NS_328.1 0.9% IR** Dementias | empiROAR SPA | 1.2 | 1.9 | 3.4 | 4.4 | 5.7 | 64s | 85s | 3m | 5m | 7m |
| | empiROAR Firth | 1.3 (1.03x) | 1.9 (0.99x) | 3.4 (1.00x) | 4.5 (1.04x) | 5.9 (1.03x) | 63s (0.98x) | 4m (2.48x) | 13m (4.01x) | 20m (4.16x) | 21m (3.17x) |
| | fastGWA | 1.5 (1.27x) | 1.8 (0.93x) | 2.6 (0.76x) | 3.4 (0.78x) | 4.4 (0.77x) | 6m (5.90x) | 29m (20x) | 1.4h (27x) | 3.7h (48x) | 7.3h (65x) |
| | regenie SPA | 2.8 (2.33x) | 4.9 (2.55x) | 8.9 (2.64x) | 13.0 (2.97x) | 17.0 (2.97x) | 17m (16x) | 53m (37x) | 2.7h (51x) | 7.1h (90x) | 10.4h (94x) |
| | regenie Firth | 3.0 (2.51x) | 5.1 (2.70x) | 9.4 (2.78x) | 13.7 (3.13x) | 18.0 (3.15x) | 18m (17x) | 56m (40x) | 2.9h (54x) | 5.9h (75x) | 11.0h (98x) |
| | SAIGE | 1.0 (0.81x) | 1.6 (0.86x) | 3.0 (0.88x) | 4.4 (1.00x) | 5.7 (1.00x) | 24m (22x) | 1.2h (51x) | 3.7h (69x) | 9.6h (122x) | 16.6h (148x) |
| **GI_542.2 3.8% IR** Fatty liver disease | empiROAR SPA | 1.2 | 2.0 | 3.3 | 4.3 | 5.6 | 44s | 2m | 5m | 9m | 15m |
| | empiROAR Firth | 1.2 (1.00x) | 2.0 (0.98x) | 3.4 (1.03x) | 4.6 (1.06x) | 5.8 (1.04x) | 62s (1.41x) | 4m (2.36x) | 15m (2.99x) | 34m (3.75x) | 1.0h (4.12x) |
| | fastGWA | 1.4 (1.17x) | 1.8 (0.89x) | 2.6 (0.77x) | 3.4 (0.78x) | 4.3 (0.77x) | 7m (8.95x) | 25m (16x) | 1.6h (20x) | 3.7h (25x) | 7.5h (30x) |
| | regenie SPA | 2.8 (2.31x) | 4.8 (2.43x) | 8.9 (2.66x) | 13.0 (2.99x) | 17.0 (3.05x) | 17m (23x) | 56m (37x) | 2.7h (33x) | 5.5h (37x) | 10.6h (43x) |
| | regenie Firth | 3.0 (2.49x) | 5.1 (2.57x) | 9.5 (2.83x) | 13.7 (3.15x) | 18.0 (3.23x) | 18m (24x) | 57m (38x) | 3.0h (36x) | 6.1h (41x) | 14.3h (58x) |
| | SAIGE | 1.1 (0.90x) | 1.6 (0.82x) | 3.0 (0.89x) | 4.4 (1.01x) | 5.7 (1.02x) | 25m (34x) | 1.5h (57x) | 5.2h (64x) | 11.0h (74x) | 21.8h (88x) |
| **CV_416.21 6.1% IR** Atrial fibrillation | empiROAR SPA | 1.2 | 2.0 | 3.3 | 4.4 | 5.7 | 41s | 2m | 5m | 9m | 15m |
| | empiROAR Firth | 1.3 (1.08x) | 1.9 (0.94x) | 3.4 (1.02x) | 4.6 (1.03x) | 5.9 (1.04x) | 73s (1.78x) | 4m (2.41x) | 15m (3.06x) | 35m (3.93x) | 1.0h (4.26x) |
| | fastGWA | 1.6 (1.28x) | 1.8 (0.88x) | 2.6 (0.77x) | 3.4 (0.77x) | 4.3 (0.76x) | 8m (12x) | 25m (16x) | 1.7h (21x) | 3.8h (26x) | 7.5h (31x) |
| | regenie SPA | 2.8 (2.31x) | 4.9 (2.42x) | 8.9 (2.67x) | 13.0 (2.93x) | 17.0 (2.99x) | 17m (25x) | 54m (35x) | 2.8h (34x) | 5.6h (37x) | 10.6h (43x) |
| | regenie Firth | 3.0 (2.48x) | 5.1 (2.55x) | 9.4 (2.81x) | 13.7 (3.08x) | 18.0 (3.17x) | 18m (26x) | 57m (37x) | 3.0h (37x) | 6.1h (41x) | 11.4h (47x) |
| | SAIGE | 1.2 (1.00x) | 1.7 (0.84x) | 3.0 (0.89x) | 4.5 (1.01x) | 5.7 (1.00x) | 23m (33x) | 1.5h (58x) | 6.2h (76x) | 12.7h (86x) | 22.6h (92x) |
| **RE_475 10.7% IR** Asthma | empiROAR SPA | 1.2 | 2.0 | 3.3 | 4.3 | 5.7 | 42s | 2m | 7m | 15m | 28m |
| | empiROAR Firth | 1.3 (1.05x) | 2.0 (1.02x) | 3.4 (1.01x) | 4.6 (1.06x) | 5.9 (1.03x) | 76s (1.81x) | 5m (2.97x) | 23m (3.59x) | 1.0h (4.21x) | 2.0h (4.37x) |
| | fastGWA | 1.5 (1.26x) | 1.8 (0.90x) | 2.6 (0.77x) | 3.4 (0.78x) | 4.3 (0.76x) | 7m (11x) | 26m (16x) | 1.8h (17x) | 4.1h (17x) | 8.0h (17x) |
| | regenie SPA | 2.8 (2.30x) | 4.9 (2.47x) | 8.9 (2.67x) | 13.0 (2.99x) | 17.0 (2.97x) | 17m (24x) | 54m (34x) | 2.7h (25x) | 5.6h (23x) | 10.8h (23x) |
| | regenie Firth | 3.0 (2.48x) | 5.1 (2.61x) | 9.4 (2.81x) | 13.7 (3.15x) | 18.0 (3.15x) | 18m (26x) | 58m (36x) | 3.2h (29x) | 6.6h (27x) | 12.9h (28x) |
| | SAIGE | 1.2 (0.95x) | 1.6 (0.82x) | 3.0 (0.89x) | 4.3 (0.99x) | 5.7 (1.00x) | 24m (35x) | 1.6h (60x) | 5.9h (54x) | 14.2h (58x) | 25.8h (56x) |
| **EM_239 34.1% IR** Hyperlipidemia | empiROAR SPA | 1.2 | 2.0 | 3.3 | 4.3 | 5.6 | 58s | 2m | 11m | 27m | 54m |
| | empiROAR Firth | 1.3 (1.08x) | 1.9 (0.95x) | 3.4 (1.01x) | 4.6 (1.06x) | 5.8 (1.05x) | 80s (1.38x) | 6m (2.64x) | 34m (3.03x) | 1.6h (3.54x) | 3.1h (3.39x) |
| | fastGWA | 1.6 (1.32x) | 1.8 (0.87x) | 2.6 (0.78x) | 3.4 (0.79x) | 4.3 (0.77x) | 9m (9.51x) | 26m (12x) | 1.7h (9.25x) | 4.1h (9.12x) | 8.5h (9.40x) |
| | regenie SPA | 2.8 (2.33x) | 4.9 (2.39x) | 8.9 (2.69x) | 13.0 (3.00x) | 17.0 (3.04x) | 17m (18x) | 53m (25x) | 2.8h (15x) | 5.9h (13x) | 11.2h (12x) |
| | regenie Firth | 3.0 (2.51x) | 5.1 (2.52x) | 9.4 (2.83x) | 13.7 (3.17x) | 18.0 (3.22x) | 19m (20x) | 1.0h (29x) | 3.6h (19x) | 7.9h (18x) | 14.9h (17x) |
| | SAIGE | 1.2 (0.96x) | 1.6 (0.79x) | 3.0 (0.89x) | 4.4 (1.01x) | 5.6 (1.01x) | 26m (26x) | 1.9h (52x) | 7.6h (40x) | 20.3h (45x) | 37.2h (41x) |

**Supplementary Figure 37 (continued)**

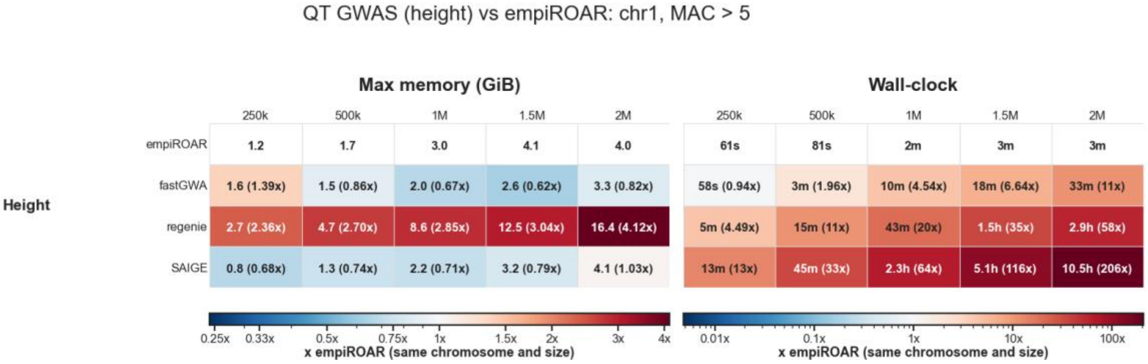

QT GWAS (height) vs empiROAR: chr1, MAC > 5

| | | Max memory (GiB) | | | | | Wall-clock | | | | |
|---|---|---|---|---|---|---|---|---|---|---|---|
| | | 250k | 500k | 1M | 1.5M | 2M | 250k | 500k | 1M | 1.5M | 2M |
| **Height** | empiROAR | 1.2 | 1.7 | 3.0 | 4.1 | 4.0 | 61s | 81s | 2m | 3m | 3m |
| | fastGWA | 1.6 (1.39x) | 1.5 (0.86x) | 2.0 (0.67x) | 2.6 (0.62x) | 3.3 (0.82x) | 58s (0.94x) | 3m (1.96x) | 10m (4.54x) | 18m (6.64x) | 33m (11x) |
| | regenie | 2.7 (2.36x) | 4.7 (2.70x) | 8.6 (2.85x) | 12.5 (3.04x) | 16.4 (4.12x) | 5m (4.49x) | 15m (11x) | 43m (20x) | 1.5h (35x) | 2.9h (58x) |
| | SAIGE | 0.8 (0.68x) | 1.3 (0.74x) | 2.2 (0.71x) | 3.2 (0.79x) | 4.1 (1.03x) | 13m (13x) | 45m (33x) | 2.3h (64x) | 5.1h (116x) | 10.5h (206x) |



Peak memory (GiB, left) and wall-clock time (right) for dementia, fatty liver disease, atrial fibrillation, asthma and hyperlipidemia (top) and for standing height (bottom). Each column represents a synthetic cohort size. Each row within a trait represents a tool and correction method. Each cell gives the absolute measurement followed, in parentheses, by the ratio to empiROAR (with saddlepoint approximation (SPA) for binary traits) for the same trait and cohort size; cell colors show this ratio. Red denotes greater memory use or longer runtime and blue denotes lower values. IR denotes the incidence rate shown for each trait. All scans used chromosome 1 variants with minor allele count >5.

#### Supplementary Figure 38. Single-trait quantitative GWAS P-value concordance

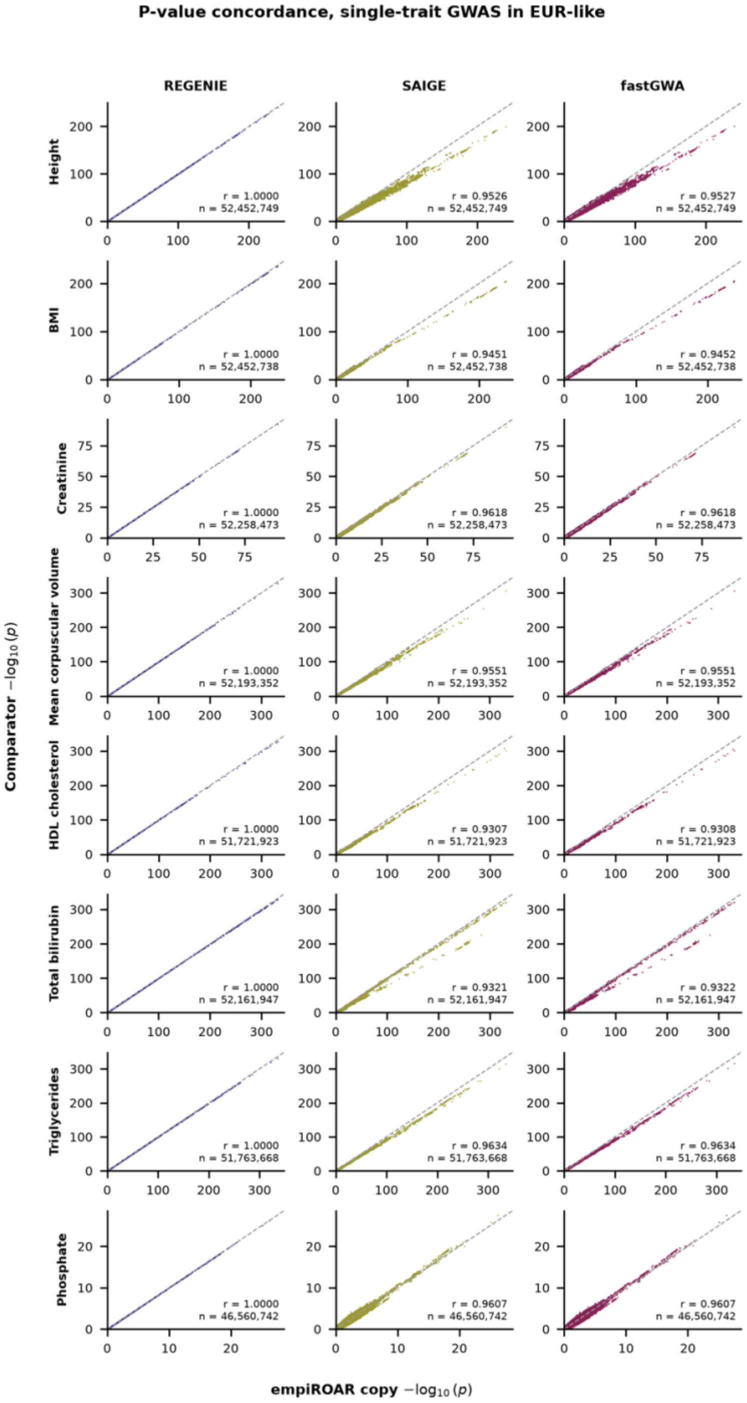


We analyzed the eight quantitative traits separately in EUR-like participants. Each scatterplot compares $-\log_{10}(P)$ from empiROAR using copied ROAR input (horizontal axis) with the indicated tool (vertical axis) for variants with finite P values in all four tools across the autosomes. Annotations give the correlation and the number of matched variants.

### Supplementary Figure 39. Single-trait quantitative GWAS quantile–quantile plots

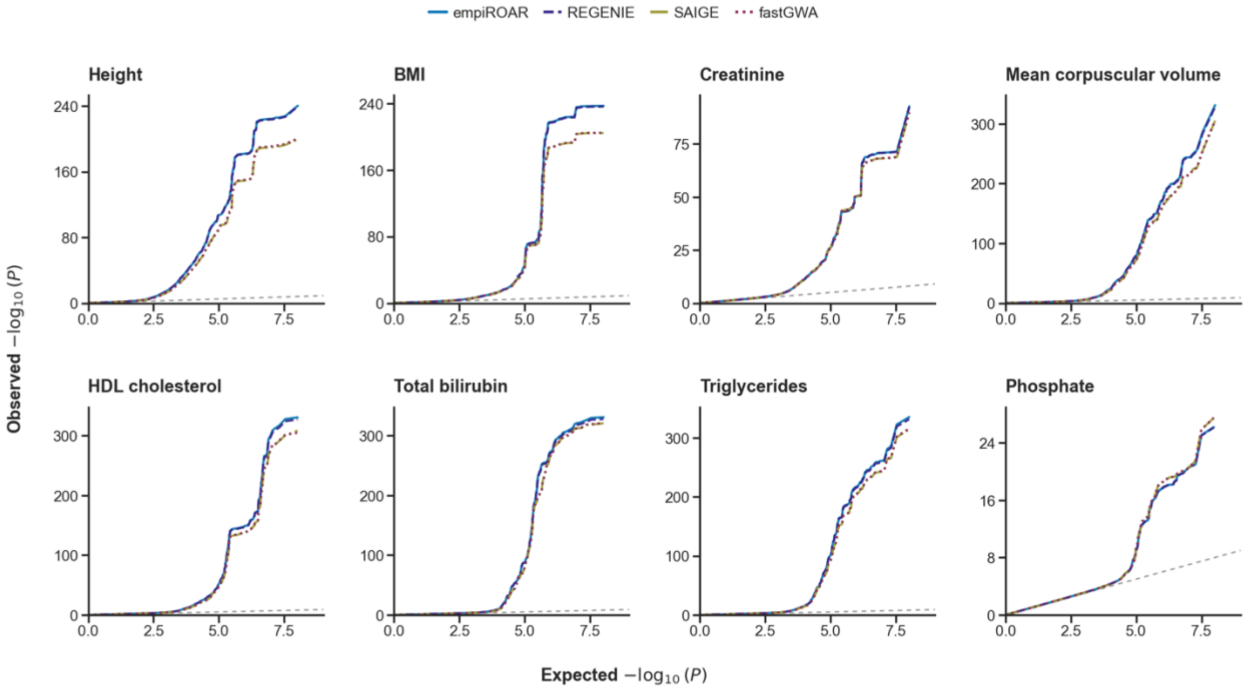



We analyzed each quantitative trait separately in EUR-like participants. Each panel compares observed and expected $-\log_{10}(P)$ for the same variants across empiROAR, REGENIE, SAIGE and fastGWA. The diagonal shows the expectation under the null.

### Supplementary Figure 40. Quantitative GWAS P-value concordance with batched and separate REGENIE fits

#### *a REGENIE fitted all eight traits together*

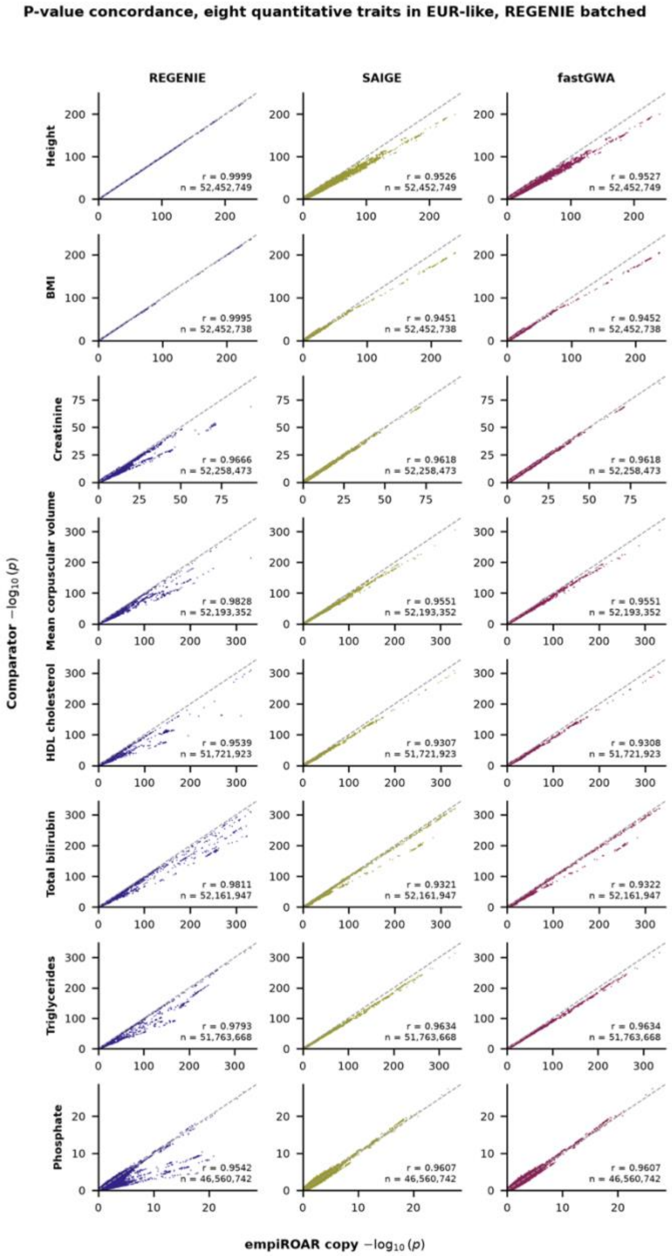


We compared association $-\log_{10}(P)$ for eight quantitative traits in EUR-like participants. empiROAR used copied ROAR input and batched independent fits, retaining each trait’s observed participants. In panel a, REGENIE fitted all eight traits together in step 1 and mean-imputed missing measurements. Agreement was high for height ($r = 0.9999$), but several laboratory traits had weaker signals with batched REGENIE. For phosphate, $r = 0.9542$.

**Supplementary Figure 40 (continued)  b  REGENIE fitted each trait separately**

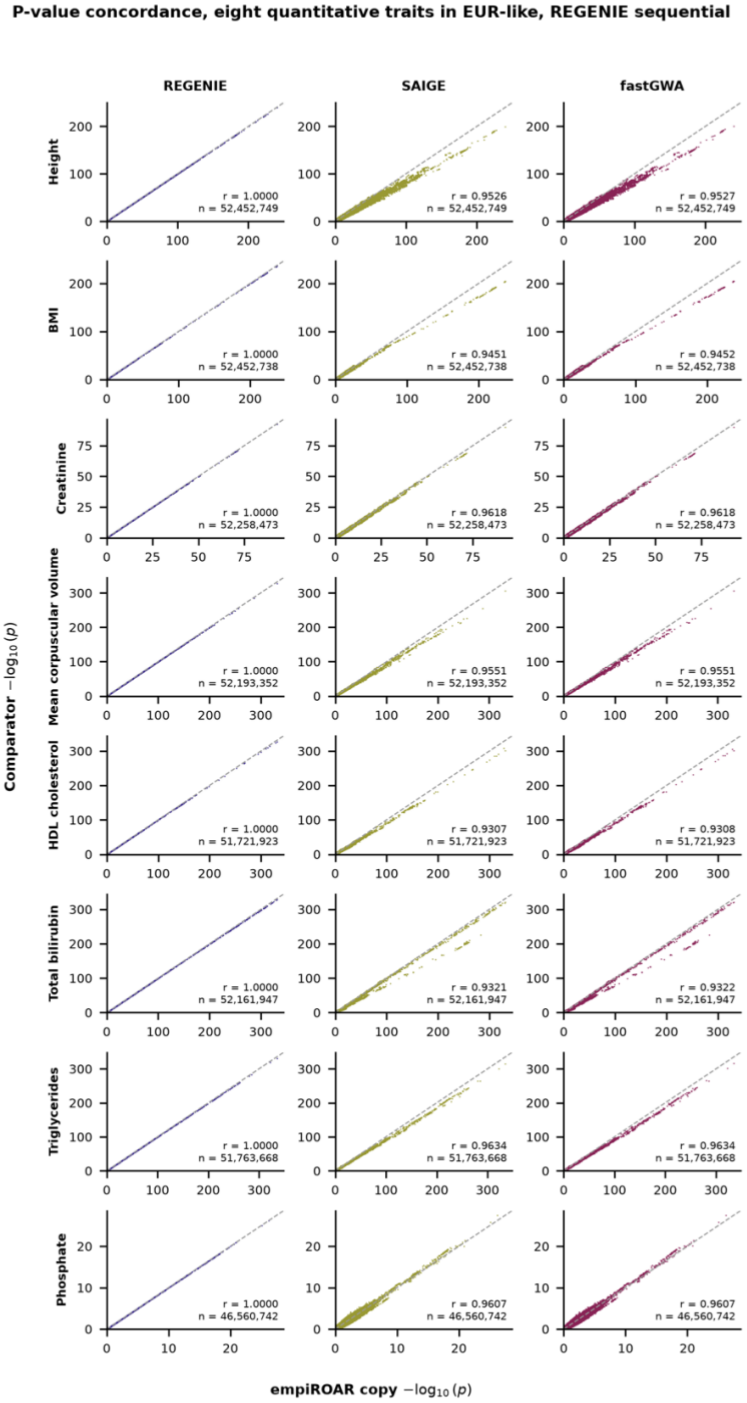


In panel b, REGENIE fitted each trait separately in step 1 using participants with an observed measurement. The empiROAR–REGENIE correlations in $-\log_{10}(P)$ rounded to 1.0000 for all eight traits. In both panels, columns identify the comparator and annotations give the correlation and number of matched variants.

### Supplementary Figure 41. Quantitative GWAS quantile–quantile plots with batched and separate REGENIE fits

#### *a REGENIE fitted all eight traits together*

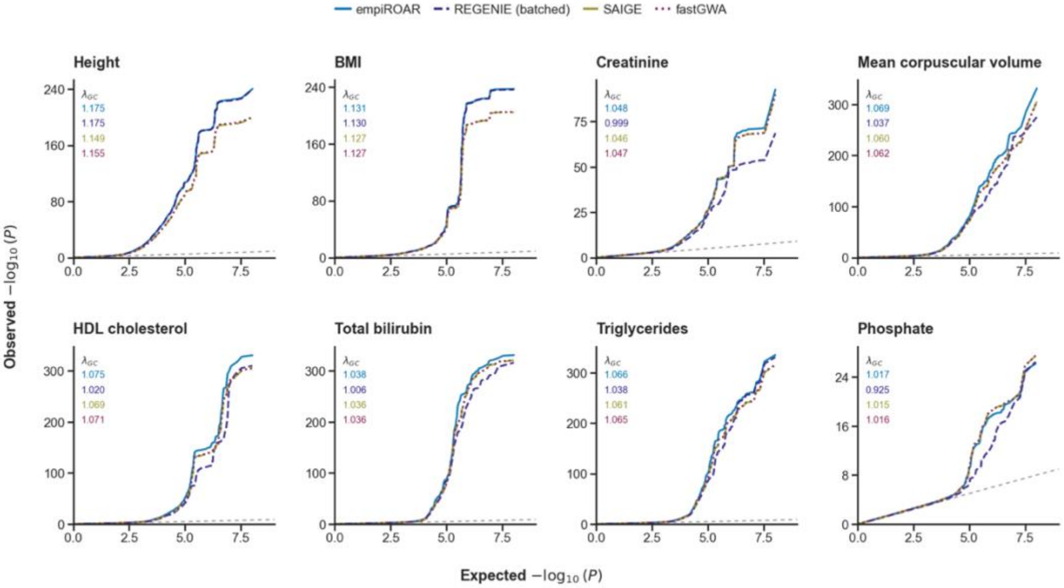


#### *b REGENIE fitted each trait separately*

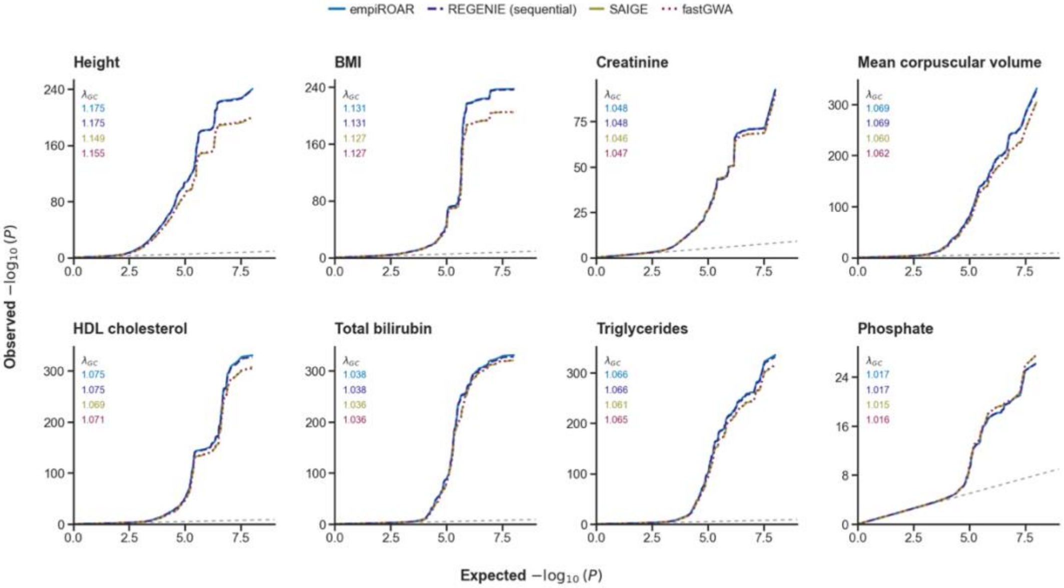


Observed and expected $-\log_{10}(P)$ are shown for eight quantitative traits in EUR-like participants. empiROAR used batched independent fits in both panels. REGENIE fitted the traits together with mean imputation in step 1 (a) or separately using observed measurements (b). For phosphate, REGENIE’s genomic inflation factor (λGC) was 0.925 with batched fitting and 1.017 with separate fits. Values in each plot give λGC by tool.

### Supplementary Figure 42. Compute use and cost of the All of Us CDRv9 PheWAS

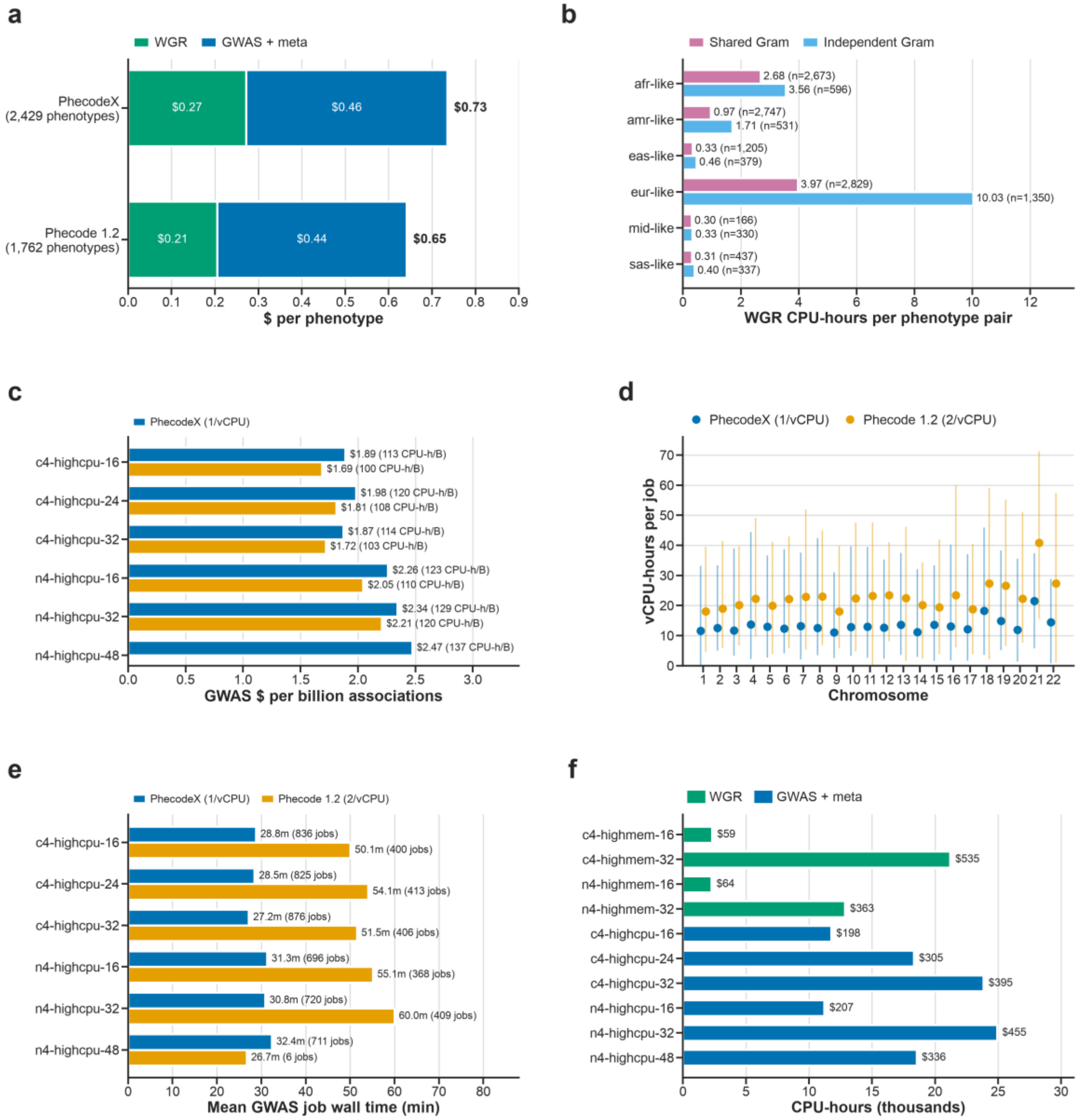



**(a)** Cost per phenotype for WGR and for GWAS with meta-analysis. The two stages together cost $0.73 per phecodeX phenotype and $0.65 per phecode v1.2 phenotype. **(b)** WGR CPU-hours per group–phenotype pair by genetic similarity group and Gram matrix mode (n, number of pairs). **(c)** GWAS cost per billion group-specific associations by machine type. Labels show cost and CPU-hours per billion. phecodeX jobs used one phenotype per vCPU and phecode v1.2 jobs used two. **(d)** Median vCPU-hours per GWAS job by chromosome and phenotype vocabulary. Lines span the minimum and maximum. **(e)** Mean GWAS job wall time in minutes by machine type and vocabulary, with job counts in parentheses. **(f)** Total CPU-hours by machine type and analysis step. Labels show estimated cost in US dollars.

**Supplementary Figure 43. Projected AxAoU compute requirements and measured empiROAR costs at CDRv9 scale**

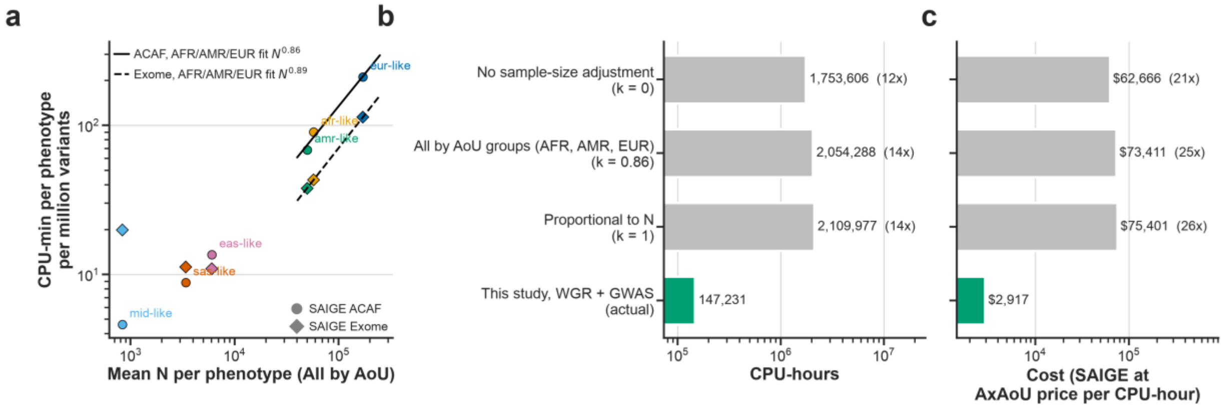


**(a)** All by All of Us (AxAoU) CDRv8 CPU-minutes per phenotype per million variants as a function of sample size for the ACAF and exome variant sets. Lines show power-law fits to the AFR-like, AMR-like and EUR-like groups (exponents of 0.86 for ACAF and 0.89 for exome). **(b)** Projected AxAoU CPU-hours at CDRv9 scale with no sample-size adjustment (k = 0), the fitted ACAF exponent (k = 0.86) or linear scaling (k = 1), alongside observed empiROAR use. **(c)** Projected AxAoU costs using its reported compute pricing and the cost of the observed empiROAR jobs at Researcher Workbench spot prices. Multipliers in panels b and c are relative to empiROAR, including WGR.

**Supplementary Figure 44. Null-model fitting time with full and marker-pruned GRMs**

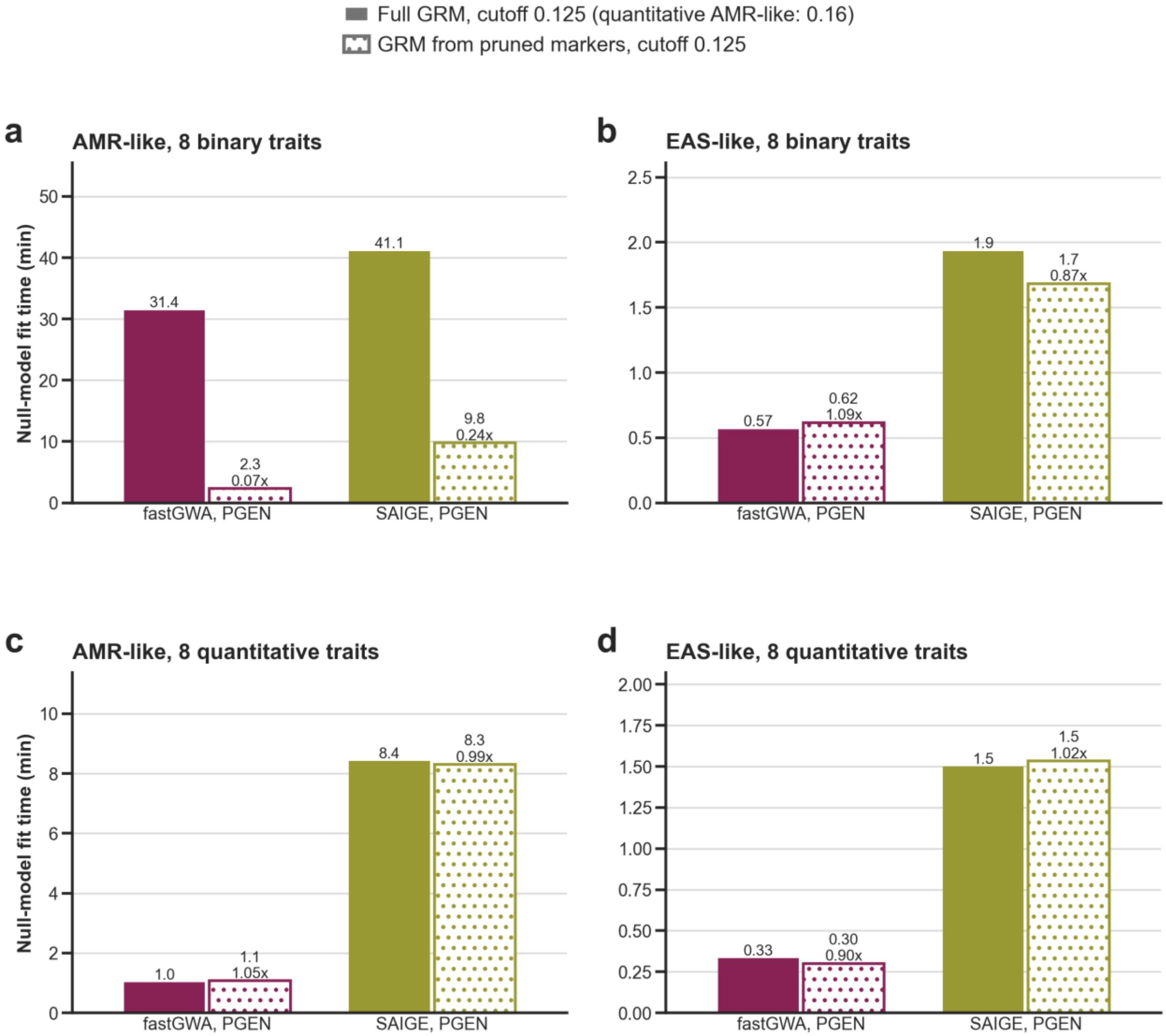


Time in minutes to fit fastGWA and SAIGE null models using PGEN input for eight binary traits (a, b) and eight quantitative traits (c, d) in AMR-like (a, c) and EAS-like (b, d) participants. Solid bars show the full GRM and dotted bars show the GRM after removing the markers most strongly associated with within-group PCs (top 50% in AMR-like participants and top 25% in EAS-like participants). The relatedness cutoff was 0.125 for all analyses except the full GRM for AMR-like quantitative traits, which used 0.16. Ratios above the dotted bars give pruned divided by full GRM fit time.

**Supplementary Figure 45. Height and BMI association results with full and marker-pruned GRMs**

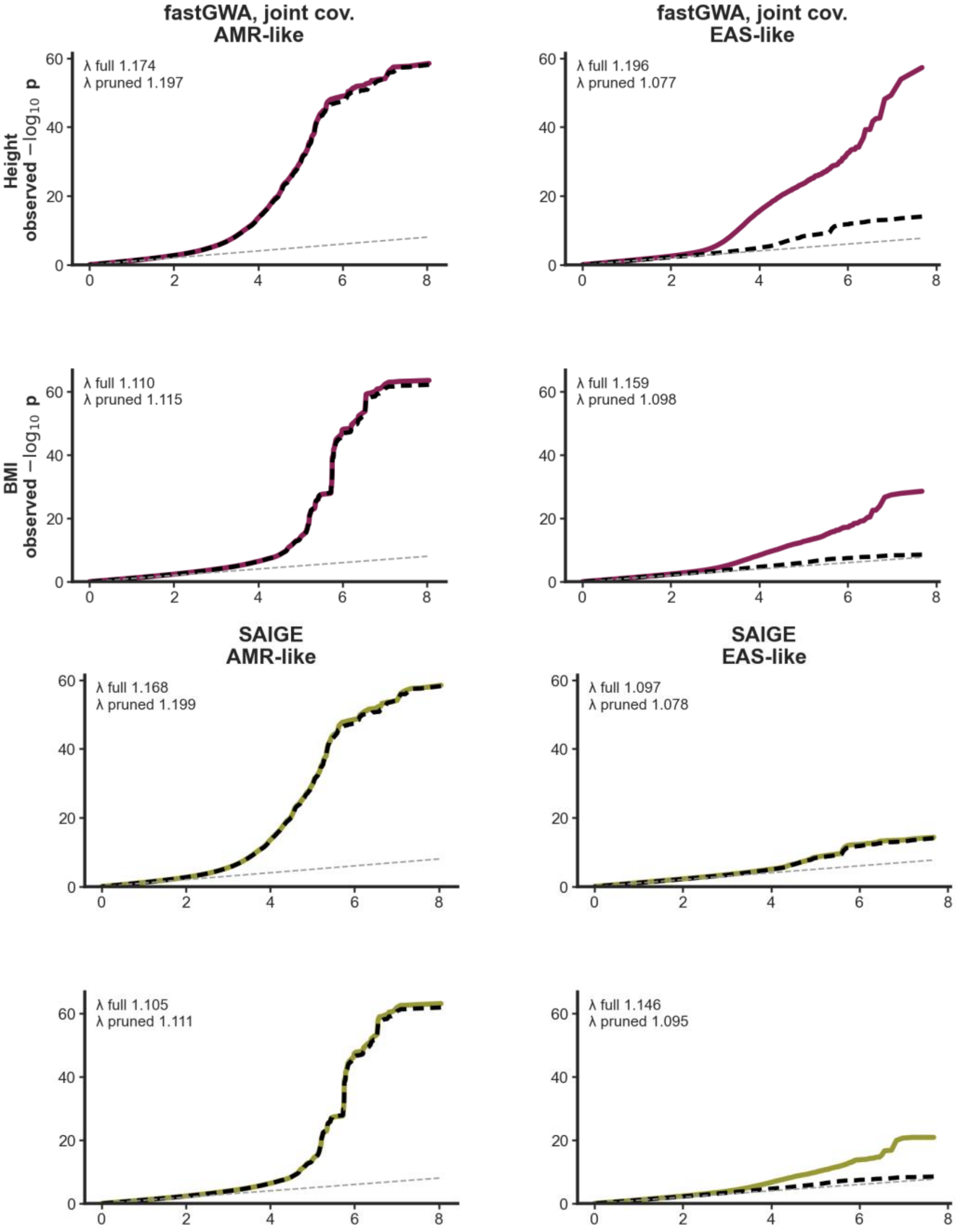



Genome-wide QQ plots for height (upper row within each tool) and BMI (lower row), using group-specific genotype files. Columns show AMR-like and EAS-like participants. The horizontal and vertical axes give expected and observed $-\log_{10} P$, respectively. Solid colored curves show the full GRM and dashed black curves show the marker-pruned GRM. Both used a cutoff of 0.125 in EAS-like participants. In AMR-like participants, the cutoffs were 0.16 for the full GRM and 0.125 for the pruned GRM. Each panel reports the genomic inflation factor (λ) for both analyses.

**Supplementary Figure 46. Association strength at established loci in CDRv8 and CDRv9**

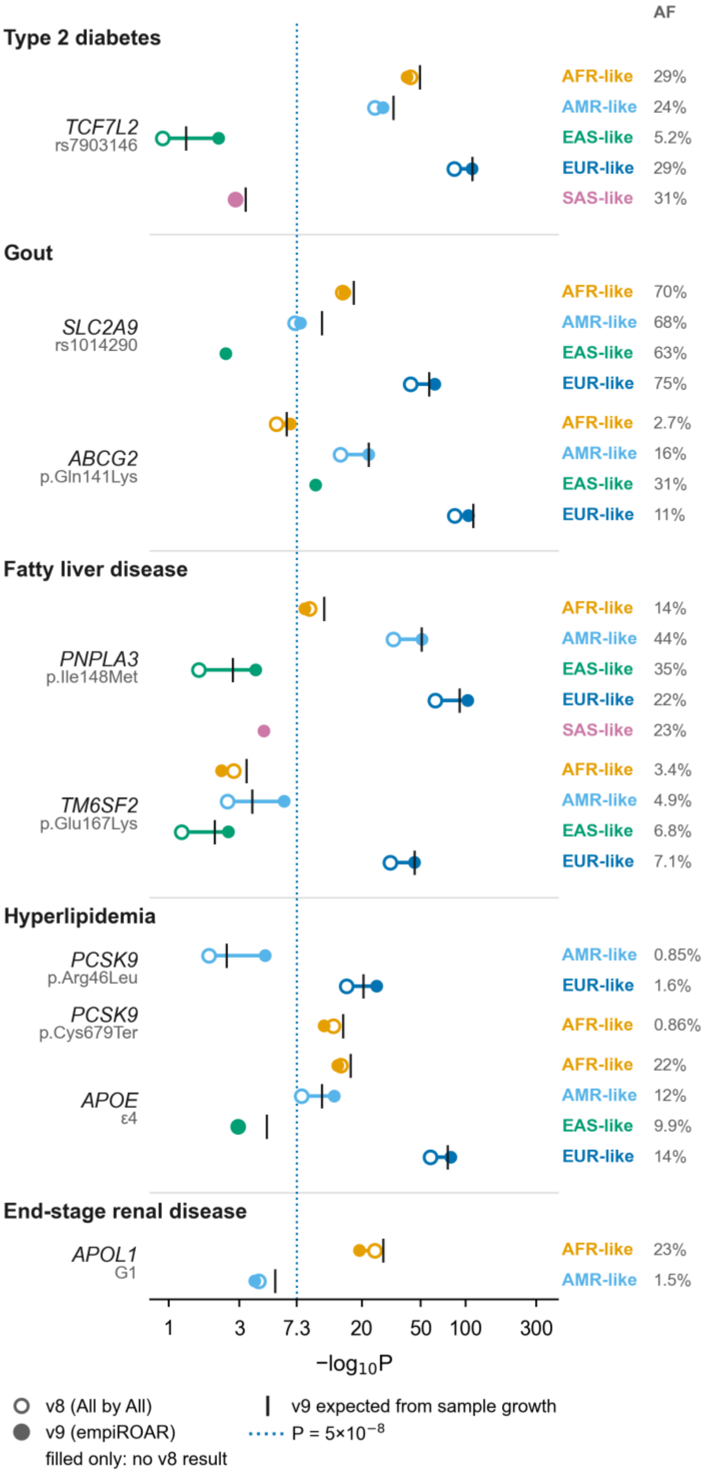


Association strength ($-\log_{10}$ P) for selected established variants and phecodeX traits in each genetic similarity group. Open circles show AxAoU CDRv8 and filled circles show empiROAR CDRv9; a filled circle alone indicates no CDRv8 result. Black ticks mark the CDRv9 signal expected from sample growth, and the dotted line marks genome-wide significance ($P = 5 \times 10^{-8}$). AF, allele frequency in each group.

#### Supplementary Figure 47. Variant association P values in CDRv8 and CDRv9 for five selected phecodeX traits

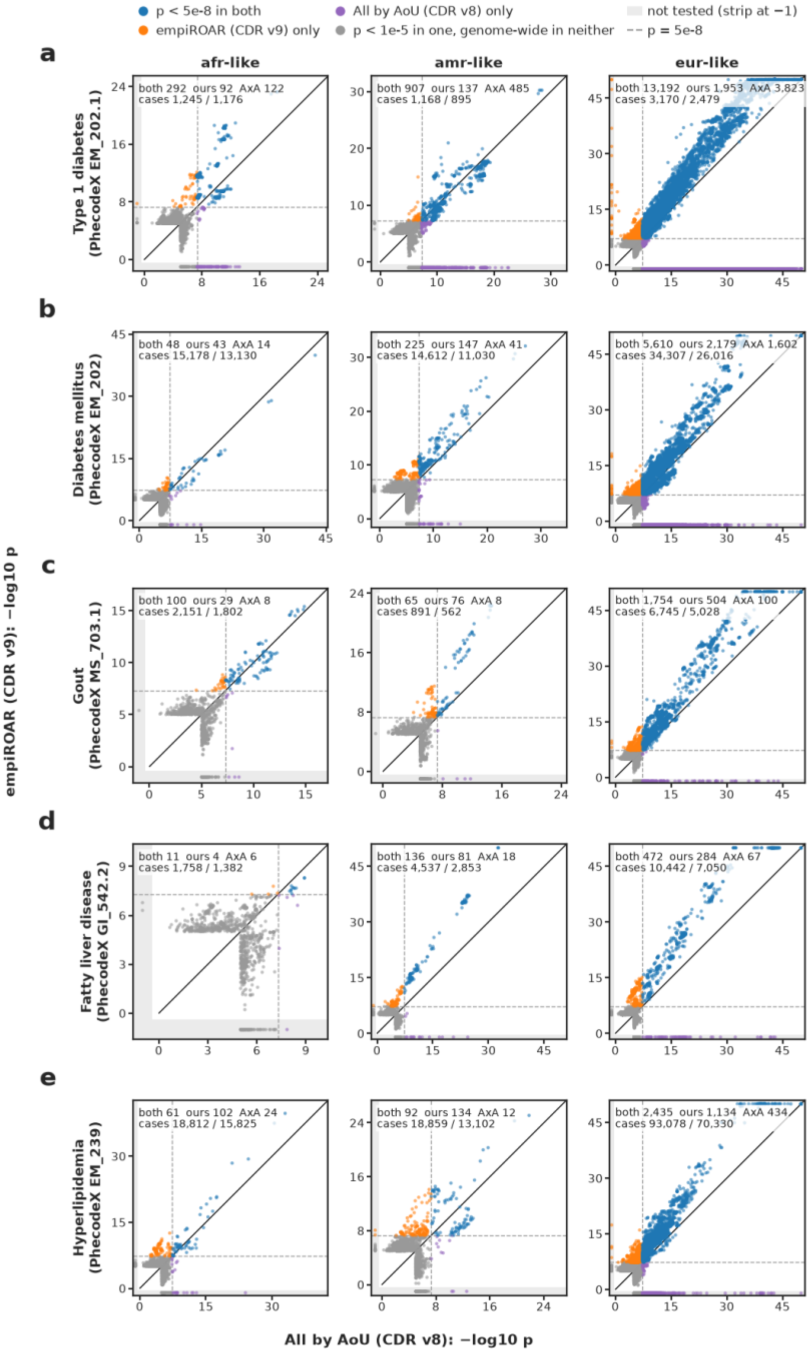


For paired tests, points above the diagonal have smaller P values in empiROAR CDRv9 (score or SPA), and those below have smaller P values in AxAoU CDRv8. Strips at −1 indicate untested variants. CDRv8-only counts include variants excluded from CDRv9 for high genotype missingness. Case counts are shown as CDRv9 / CDRv8.

#### Supplementary Figure 48. Age and sex at birth by release membership and genetic similarity group

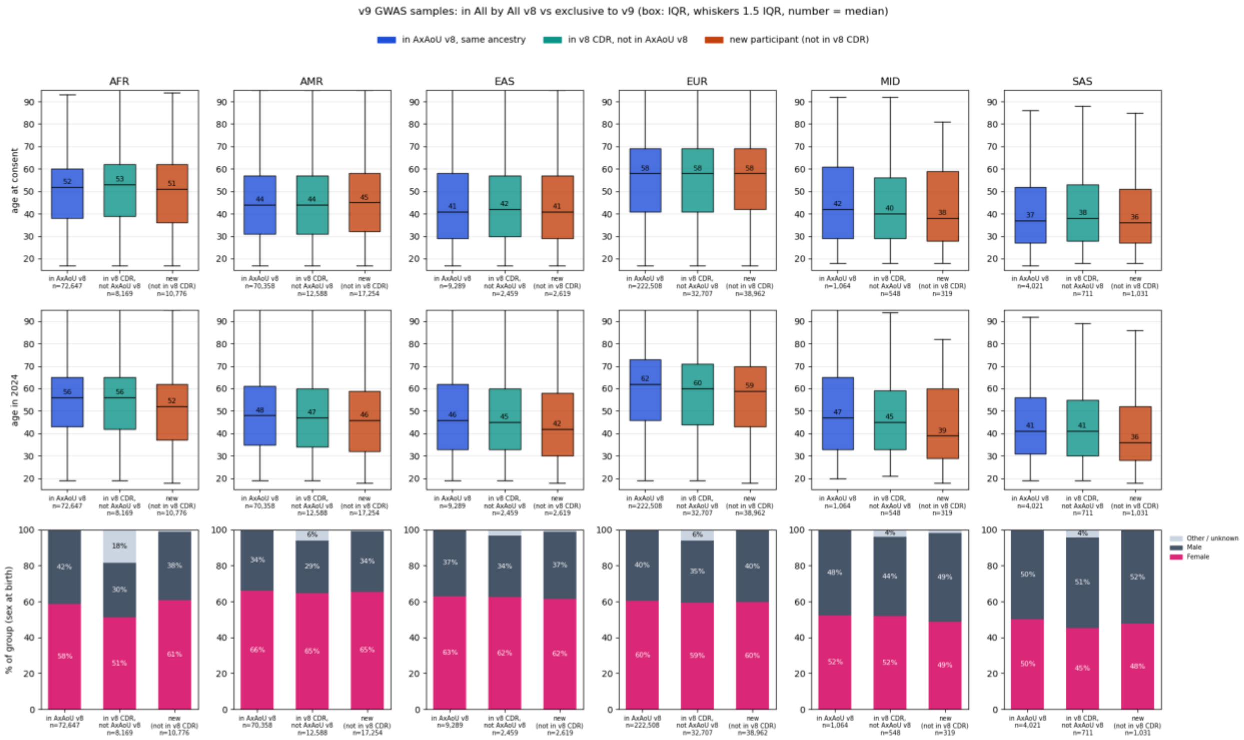


Within each genetic similarity group, CDRv9 participants are shown in three sets: participants included in AxAoU CDRv8 in the same group, participants present in CDRv8 but outside the AxAoU CDRv8 sample, and participants first appearing in CDRv9. The top and middle rows show age at consent and age in 2024, respectively. Boxes span the interquartile range (IQR), whiskers extend to observations within 1.5 × IQR of the box, and numbers inside the boxes give median age in years. The bottom row shows recorded sex at birth as a percentage of each set. Counts beneath the plots give the number of participants.

### Supplementary Figure 49. Genomic inflation and locus discovery in the All of Us CDRv9 PheWAS

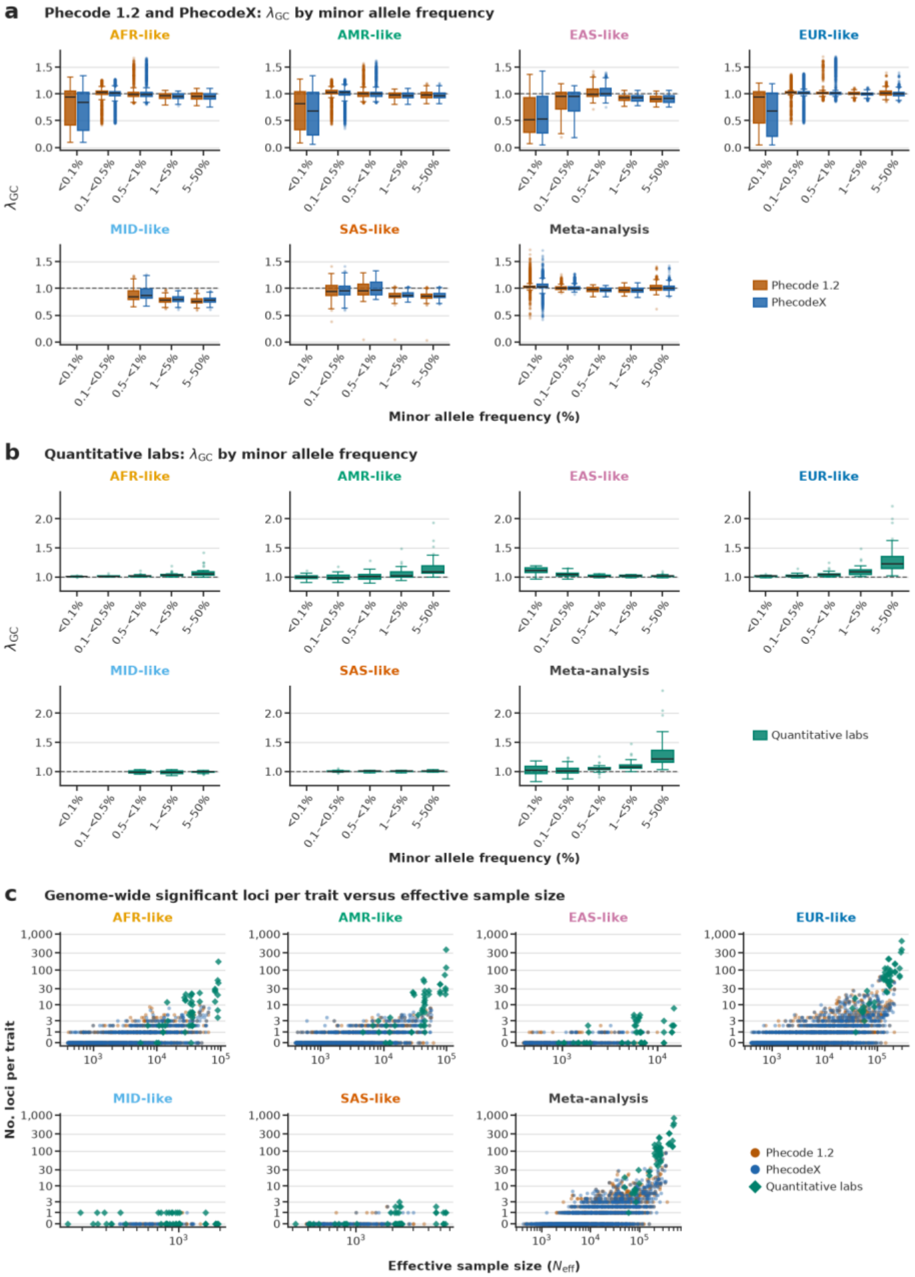


**(a, b)** Genomic inflation ($\lambda_{GC}$) by minor allele frequency (MAF) for 1,748 phecode 1.2 traits, 2,427 phecodeX traits (a) and 46 laboratory traits (b) across six genetic similarity groups and their meta-analysis. Trait counts include phenotypes with a finite estimate in at least one panel. Each estimate used at least two variants with MAC >20 and a reported *P* value. We excluded Fisher’s exact tests and retained otherwise eligible results with an error flag. Boxes show the median and interquartile range (IQR), whiskers extend to the furthest estimate within 1.5 IQR of the box, and points show outliers. The dashed line marks $\lambda_{GC} = 1$. **(c)** Genome-wide significant loci per trait by effective sample size (4/[1/cases + 1/controls] for phecodes and sample count for laboratory traits). Of 14,580 trait–run pairs passing QC, 9,572 had no locus. Runs required all 22 autosomes. Phecodes also required ≥100 cases and common-variant $\lambda_{GC}$ of 0.8–2.0. Loci required $P < 5 \times 10^{-8}$, MAC >100, a valid effect and standard error, and no error flag. Binary associations required a score or SPA test and nonempty genotype-by-case-status cells. We required MAF × cases (MAF × samples for labs) ≥5 and, for meta-analysis, at least two QC-passing groups with MAC ≥100 at that allele. The vertical axis shows log(loci + 1). All panels exclude eight phecode–group pairs with rank-deficient null models and the corresponding phecode meta-analyses. Panel c uses stricter variant filters than Fig. 5a–d.

**Supplementary Figure 50. Runtime of batched and sequential quantitative-trait association testing**

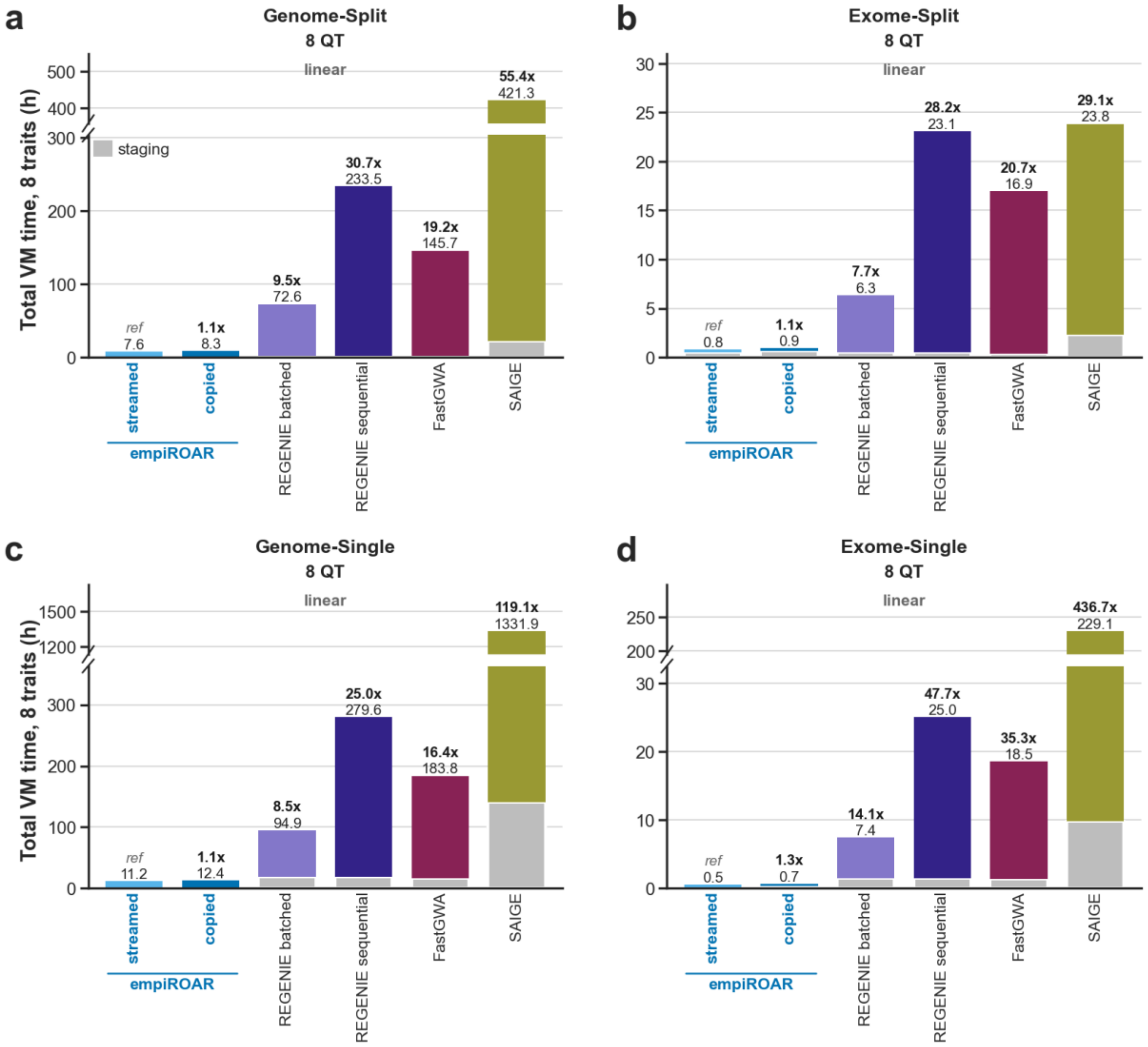



Total VM-hours for association testing across eight quantitative traits and six genetic similarity groups. Genome-wide and exome-wide scans used separate genotype files for each group (a, b) or a single file containing all groups (c, d). REGENIE tested the traits together or sequentially. Gray denotes staging time. Fold differences are relative to streamed empiROAR within each panel. SAIGE time was measured in panel a and projected from chromosome 1 in panels b–d.
